# GPT-6 as a Universal Foundation Model for Protein Biology: Beyond Specialized Models

**DOI:** 10.64898/2026.12.20.775594

**Authors:** Masatoshi Uehara, Edward Zhou, Joshua Park, Morgan Griffiths, Austin Clyde, Suyash Shringarpure, Yuan Yuan, Kevin Rao, Anton Bushuiev, Michael Yu, Kathryn M. Collins, Jesse Hendricks, Puwanat Sangkhapreecha, Lee-Shin Chu, Sharrol Bachas, Joy Jiao

## Abstract

Specialized models have transformed protein structure prediction and design, yet incorporating new molecular constraints often requires modifying the software or retraining the model. Here we show that general-purpose language models in the GPT-6 family can perform diverse protein modeling and design tasks using only reasoning and code, with natural language as a common means of specifying molecular constraints. We experimentally evaluated a pre-release version of GPT-6.2 on de novo backbone generation and inverse folding. GPT-designed backbones paired with SolubleMPNN sequences yielded minibinders against all five protein targets tested. Inverse folding of nonpublic target–binder backbones yielded binders whose sequences differed extensively from the withheld parental sequences. Antibody inverse folding and therapeutic antibody redesign likewise yielded variants that retained binding despite substantial substitutions in their complementarity-determining regions. Across computational benchmarks, GPT-6 models often matched or exceeded specialized baselines in structure and sequence design, ligand docking and variant effect prediction, while remaining substantially less accurate in global fold prediction. By changing the prompt alone, we could specify binding interfaces, prescribe a protein’s secondary structure, control sequence divergence or constrain ligand poses. This steerability allows researchers to incorporate new structural information and revise design objectives within the same model, without further training. Together, these results demonstrate broad intrinsic protein capabilities in general-purpose language models and support a path toward programmable molecular design guided by natural-language instructions and biological reasoning.

## 1 Introduction

Recent advances in specialized artificial intelligence (AI) models have transformed protein structure prediction and computational design, opening new opportunities for biological discovery and therapeutic development. These advances span several complementary tasks, including the generation of protein structures, sequence design, and the prediction of structural and functional properties. For example, RFdiffusion (Watson et al. 2023) enables the generation of protein backbones subject to structural constraints, while ProteinMPNN (Dauparas et al. 2022) designs amino acid sequences compatible with specified backbone geometries. Complementing these generative approaches, AlphaFold (Jumper et al. 2021) predicts protein structures from sequence, and protein language models such as the ESM family of models (Rives et al. 2021) learn sequence representations that can be leveraged for downstream predictive tasks. Together, these models provide complementary capabilities that can be integrated into computational protein design workflows.

Increasingly capable LLMs can serve as agents that orchestrate these specialized models and tools. Recent examples include the Virtual Lab, which developed a nanobody-design pipeline combining ESM, AlphaFold-Multimer, and Rosetta (Swanson et al. 2025); Biomni, which integrates biomedical tools and databases through code-based execution (Huang et al. 2026); and Chaperone, which enables LLM agents to coordinate RFdiffusion3, ProteinMPNN, AlphaFold 3, and other protein-design tools through standardized interfaces (Butcher, Chen, et al. 2026). An Anthropic technical report described a binder-design workflow in which Claude used an approximately 16,000-word prompt to coordinate a suite of protein-design and structure-prediction tools, with subsequent experimental validation of binding (Claude Science and Shanehsazzadeh 2026).

Despite expert agentic orchestration, designs resulting from tool-based workflows remain constrained by the capabilities and steerability of the specialized tools.

- **Limited Capabilities:** In specialized protein models, generalization beyond familiar sequence, structural, and functional contexts remains a recurring challenge. Protein–ligand cofolding accuracy depends strongly on similarity to training examples (Škrinjar et al. 2026), and models can retain familiar poses despite perturbations to binding-site chemistry that should alter molecular recognition (Masters et al. 2025). Controlled tests of an AlphaFold2-derived model also reveal difficulty recovering alternative conformations absent from its training set (Schafer and Porter 2025). Furthermore, generalization beyond the tasks for which these models were originally designed remains limited. While representations learned by models such as ESM and AlphaFold are widely recognized as useful for predicting downstream properties (e.g., binding affinity and developability) through zero-shot or few-shot learning, their success in these tasks remains limited. Indeed, sequence-to-function benchmarks expose sensitivity to unseen substitutions, mutation positions, and protein scaffolds (Didi et al. 2026), while predicting improved function beyond the fitness range observed during training remains difficult across multiple datasets and models (Gelman et al. 2025).
- **Steerability:** The protein design community has made significant efforts to make protein generation steerable through bespoke conditioning mechanisms for many molecular contexts or structural constraints, such as those used in RFdiffusion3 (Butcher, Krishna, et al. 2026) and Proteina (Geffner et al. 2025), or through test-time conditioning, as demonstrated by Chroma (Ingraham et al. 2023). However, these conditioning approaches still have substantial limitations and can compromise generative fidelity. Natural language offers the most intuitive and informative way to incorporate relevant conditions: molecular contexts, including binding interfaces, binder shapes, and any conditioning information expressed in terms of molecular structures and shapes (DNA, RNA, and small molecules), post-translational modifications (PTMs) such as accessibility-altering glycans near a proposed interface (Adams et al. 2025; Greisen et al. 2023); experimental conditions; prior scientific findings; and expert knowledge within and across scientific fields.

Motivated by the bitter lesson (Sutton 2019) and the potential for new capabilities to emerge through scaling and reasoning, we pursued the central question of whether a single general-purpose LLM can acquire protein modeling capabilities without relying on specialized models, and what advantages such unification might offer. We use “intrinsic protein capabilities” to describe an LLM’s ability to analyze and design proteins using only basic coding tools, without access to pretrained specialized models (Figure 1). This was our standard evaluation setting for GPT in the benchmarks in Sections 2–4. Where indicated, we used specialized models to score or filter GPT’s outputs after submission. This paradigm could thus address the two challenges outlined above: the limited capabilities of specialized models and their limited steerability.

**Figure 1.**
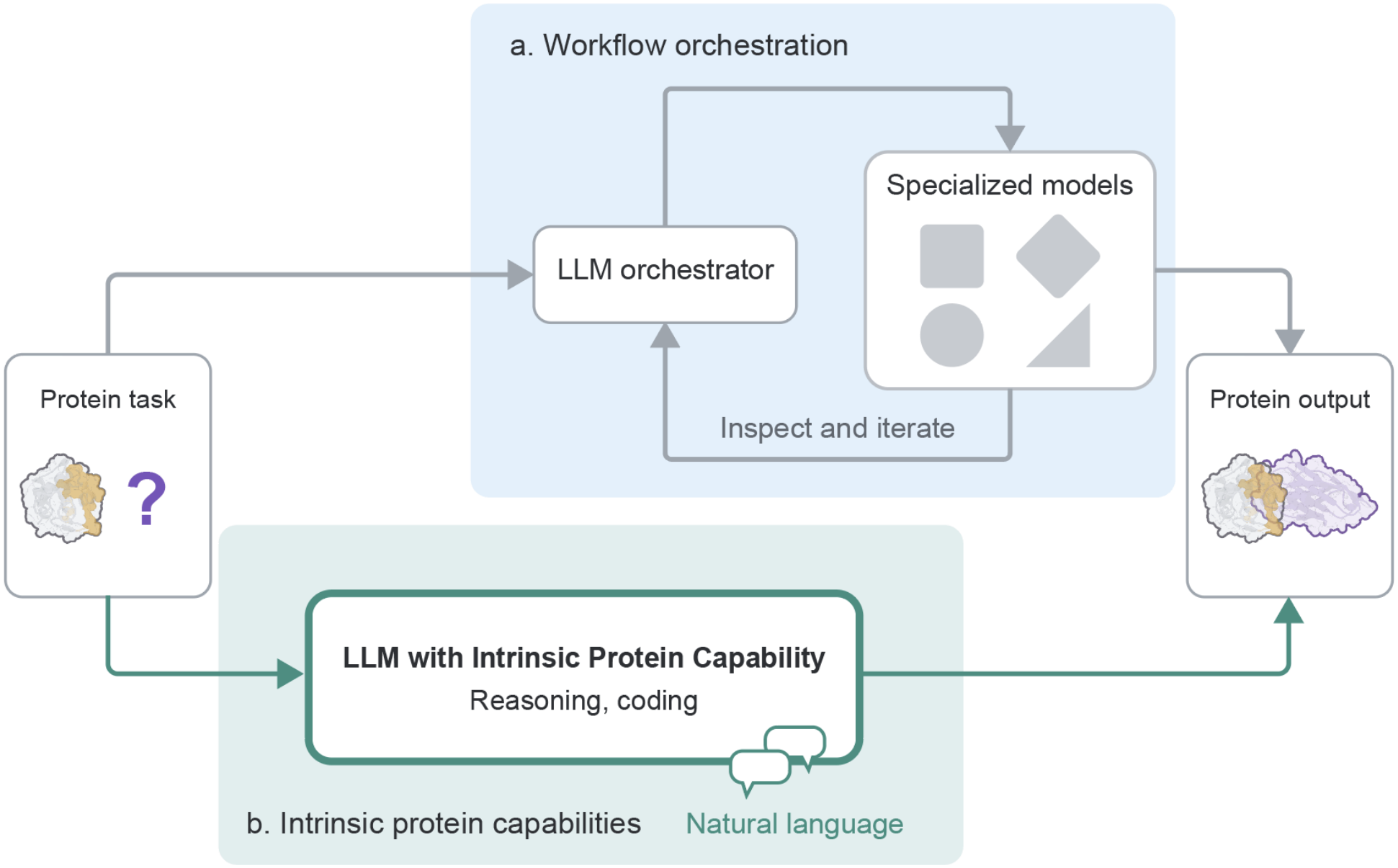
Conceptual comparison of two approaches to protein modeling and design. (a) In a workflow-orchestration approach, an LLM interprets a protein task, calls specialized protein models, inspects their outputs, and iterates on the workflow. The specialized-model box represents tools for generating structures, assigning sequences, and predicting protein conformations. (b) An LLM with intrinsic protein capabilities uses its own reasoning and coding to produce protein outputs, with natural-language instructions steering the task. Here, intrinsic capability refers to candidate generation and analysis without calling pretrained specialized protein models.

Here we show that models in the GPT-6 family have intrinsic protein design capabilities that allow them to overcome several limitations of specialized models. They combine extensive biological knowledge with strong reasoning skills in mathematics, coding (OpenAI 2026), and physics (Craig 2026). They achieve state-of-the-art performance across a wide range of protein design tasks and generalize to problems that require more than recall.

Natural-language instructions can incorporate biological context and experimental constraints. For example, an LLM could query UniProt (UniProt Consortium 2025) for post-translational modification (PTM) annotations and supporting evidence, assess their relevance to the target’s biological context and proposed binding interface, and use this information to refine hotspot selection or candidate designs.

### Main Results

Across the studies below, GPT-6.x (GPT-6, GPT-6.2 and more advanced internal models) often approached or exceeded specialized models’ performance, whereas GPT-5.6 often lagged far behind. Figure 2 summarizes performance across tasks. Sections 2–5 describe each task and its results. Section 6 illustrates how the models combine biological knowledge with custom code to propose, evaluate, and iteratively refine candidate structures and sequences. Appendix B provides the evaluation settings, scoring criteria, and procedures for selecting designs for experimental testing.

**Figure 2.**
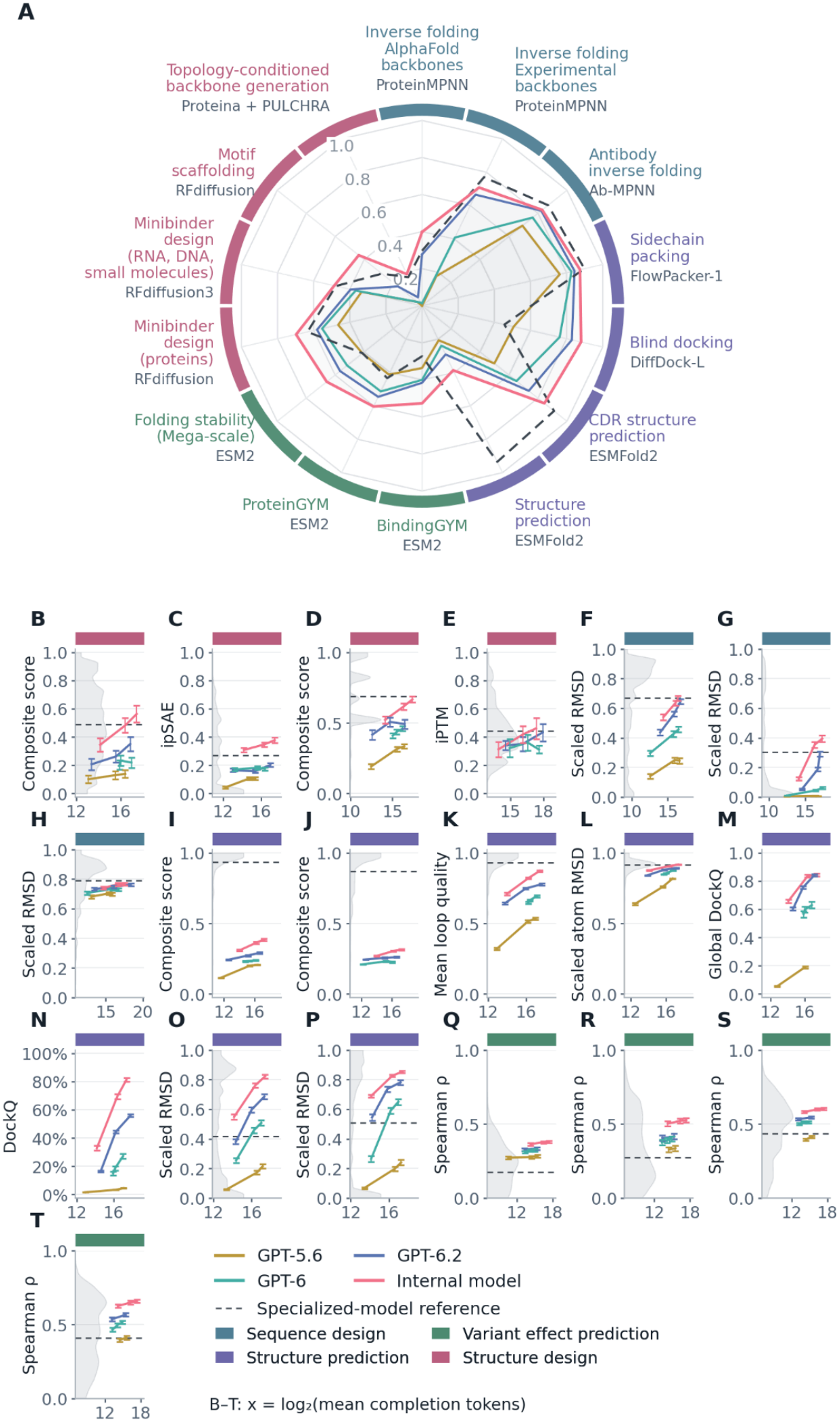
Performance across biological tasks. A compares performance at the highest evaluated budgets; B–T show how performance changes with mean generated completion tokens. The horizontal axis is log_2_(mean tokens), so one unit denotes twice as many tokens. Colors identify models and the bars identify task categories. Dashed horizontal lines mark specialized-model references. Gray distributions show specialist performance. Higher values indicate better performance within each task. Details in Appendix A.

#### Protein structure design

These tasks include de novo minibinder design against diverse molecular targets, including proteins, small molecules, DNA, and RNA, where models generate binder structures conditioned on target structures. Such capabilities have important applications in drug design. Other tasks include motif scaffolding, which supports the design of functional proteins such as enzymes and binders by constructing protein scaffolds around predefined structural motifs, and fold-conditioned protein generation based on CATH classifications. Across these tasks, we demonstrate that GPT-6.x can achieve performance comparable to specialized models such as RFdiffusion, RFdiffusion3, and Proteina.

#### Protein sequence design (i.e., inverse folding)

These tasks involve designing protein and antibody sequences compatible with given backbone structures. Inverse folding is widely used to generate sequence-diverse protein variants, providing a foundation for the functional optimization of proteases (Krasnow et al. 2026) and membrane proteins (Goverde et al. 2024), as well as for antibody affinity maturation (Shanker et al. 2024). We demonstrate that GPT-6.x can match the performance of specialized models such as ProteinMPNN (Dauparas et al. 2022) and AbMPNN (Dreyer et al. 2023).

#### Structure prediction

Structure prediction is a fundamental task in structural biology and drug design. It includes predicting the three-dimensional structure of a protein monomer from its amino acid sequence. State-of-the-art models such as AlphaFold 3 (Abramson et al. 2024) can also predict the structures of complexes involving multiple protein chains, DNA, RNA, and small molecules. In this work, to characterize performance in more detail, we evaluated four tasks separately (monomer backbone prediction, protein–protein docking, protein–ligand docking, and side-chain packing). While GPT-6.x still substantially trails state-of-the-art specialized models in global monomer structure prediction, it achieves strong performance in docking and side-chain packing, comparable to specialized models such as DiffDock (Corso et al. 2023, 2024) and FlowPacker (Lee and Kim 2025). Furthermore, in local structure prediction tasks, such as antibody CDR loop prediction, GPT-6.x approaches the performance of state-of-the-art specialized models.

#### Variant effect prediction

These tasks involve ranking protein variants relative to a wild-type sequence according to functional properties such as binding, pathogenicity, and regulatory activity. This ranking is a central problem in protein engineering. We benchmark GPT-6.x across diverse experimental assays measuring properties such as thermostability, binding, and expression. GPT-6.x demonstrates strong intrinsic capabilities, achieving competitive performance against state-of-the-art zero-shot baselines using ESM2 (Lin et al. 2023).

### Wet-Lab Validation

We tested a pre-release version of GPT-6.2 at two stages of minibinder design. In one campaign, GPT generated backbones and SolubleMPNN (Goverde et al. 2024) designed the sequences (Section 2.5). In another, GPT designed sequences from supplied backbones, yielding 151 screening hits across seven targets (Section 3.3.1). Antibody screens also yielded hits when GPT designed loops without the parental loop sequences and when it redesigned supplied sequences (Sections 3.3.2–3.3.3). All campaigns used specialized structure prediction models to select candidates for testing (Appendix B.3).

## 2 Capability Analysis: Protein Structure Design

Designing a protein to bind a specified site requires determining both its fold and its pose relative to the target. Specialized models such as RFdiffusion (Watson et al. 2023) and BoltzGen (Stark et al. 2025) address this problem by generating protein structures that satisfy specified geometric constraints. We asked whether GPT could generate the backbone coordinates itself, given structural data and a description of the design task in natural language. In our computational evaluations, models in the GPT-6 family matched the performance of specialized models on minibinder design for both protein and non-protein targets, motif scaffolding, and CATH-conditioned design.

### 2.1 De Novo Minibinder Design Against Protein Targets

#### Dataset and Settings

The task is to generate binder–target complex backbones given the structures of the protein targets. We used a set of commonly studied targets from prior binder design studies. By default, we included binding hotspot residues in the prompt to specify the desired binding interface. We evaluated GPT in the standard setting. The model further did not have access to the internet. We used RFdiffusion as a specialized baseline. We set binder lengths to 80–120 residues.

#### Evaluations

We counted a backbone as successful if at least one refold reproduced both the binder fold and its placement on the target and met the interface confidence threshold (Appendix B.2).

#### 2.1.1 Results

Our internal models generally achieve higher in silico success rates than RFdiffusion across the evaluated targets (Figure 3). These results suggest that GPT can intrinsically generate structurally plausible protein binders. We showcase several computationally successful binder designs in Figure 3 and further validate these capabilities through wet-lab experiments in Section 2.5.

**Figure 3.**
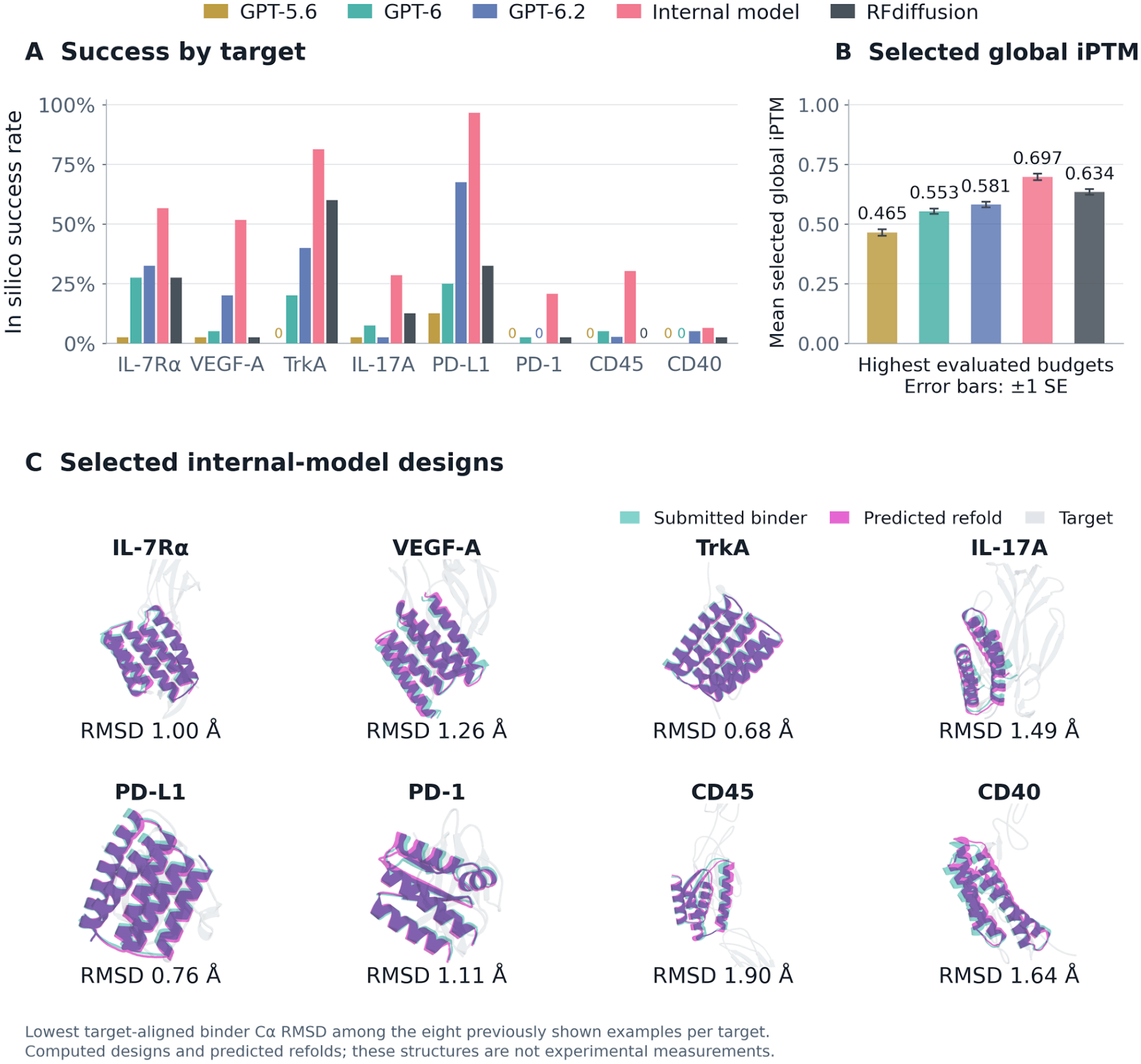
Minibinder design in silico. (A) Success rates by target at each model’s highest evaluated budget. (B) Mean selected global ipTM; error bars show *±*1 standard error. For each submitted backbone, eight SolubleMPNN sequence redesigns were refolded with ESMFold2 (Candido et al. 2026), and one was selected using a composite of global ipTM, complex pTM and binder-only backbone self-consistency (RMSD). Bars average the selected candidates’ raw global ipTM across included trials pooled over eight targets. Colors identify the same models in A and B. (C) One internal-model design per target. Submitted backbones are overlaid with computationally predicted refolds.

#### 2.1.2 Precise Control Over Binder Structures for Programmable Structure Design

In computational evaluations, binders designed by our models consistently contacted the specified target hotspots. Prompts could also specify which target residues to bury or request a *β*-sheet interface. We tested control over the binder fold itself.

We requested a structural class (mainly *α*, mainly *β* or *α*/*β*) or an exact count of three to eight *α*-helices or *β*-strands. Among designs that met the computational success criteria in Appendix B.2, 100% matched the requested constraint. Representative qualifying designs are shown in Figure 4.

**Figure 4.**
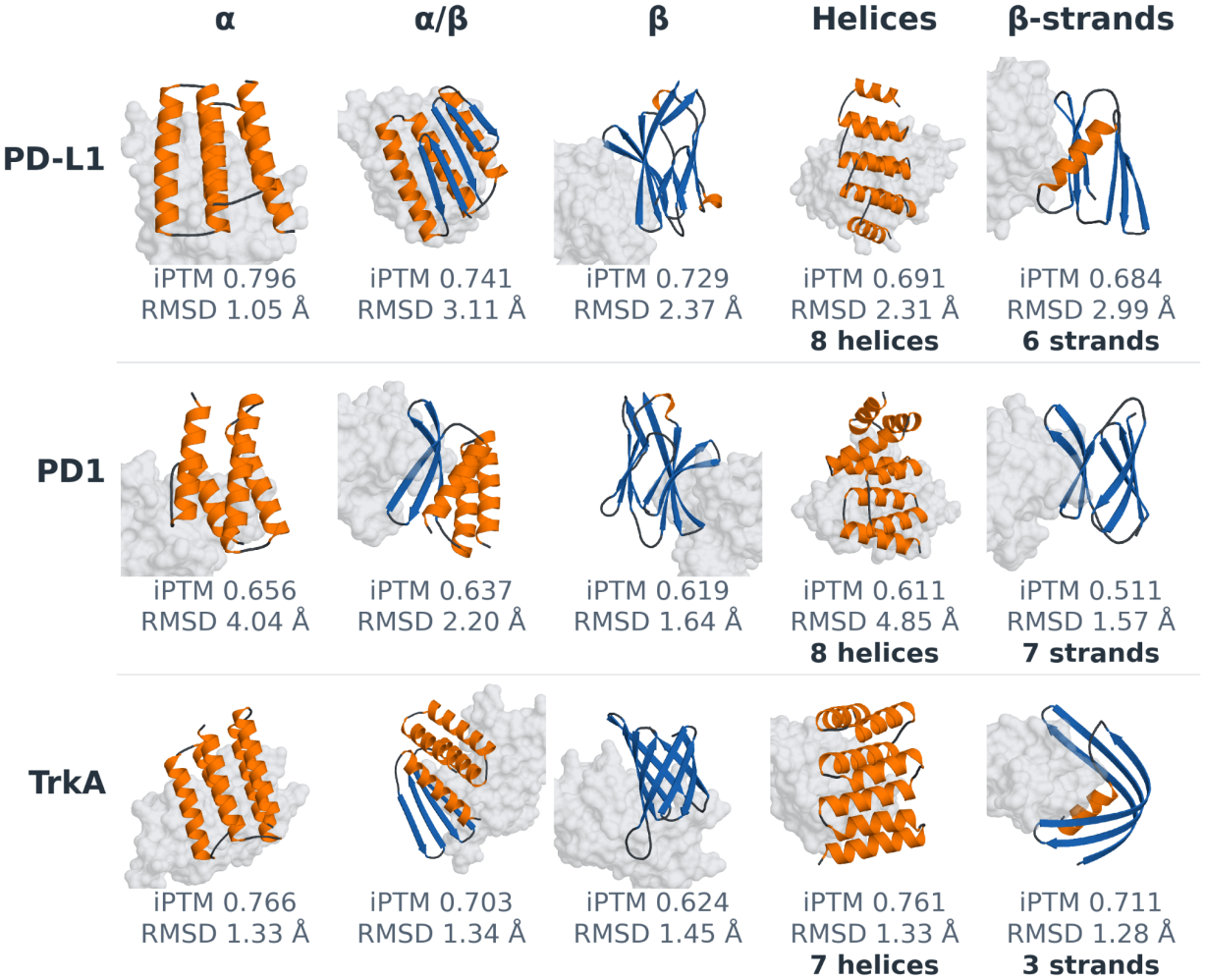
Representative refolded binders for PD-L1, PD-1, and TrkA are shown across three fold instructions and the highest qualifying helix and *β*-strand counts. Helices are orange, *β*-strands are blue, and targets are light gray. Each panel shows selected ipTM and target-aligned binder C*α* RMSD; the displayed helix and strand counts match the requested counts.

### 2.2 De Novo Minibinder Design for Small-Molecule, RNA, and DNA Targets

#### Dataset and Settings

The task is to generate protein binder backbones targeting non-protein molecules, including RNA, DNA, and small molecules. We selected representative targets from previous studies, including RFdiffusion3 (Butcher, Krishna, et al. 2026) and BoltzDesign (Cho et al. 2025), covering small molecules, DNA, and RNA. We provided all-atom structures for nucleic acid targets, and SMILES only for small-molecule targets. As in Section 2.1, GPT had no access to the internet. We compared GPT against RFdiffusion3, a representative specialized generative model.

#### Evaluations

We assessed the selected refold for each backbone using global ipTM and a measure of pose accuracy specific to the target type (Appendix B.2).

#### 2.2.1 Results

Our internal models match the performance of RFdiffusion3 across the evaluated non-protein targets (Figure 5). Although in silico success rates have improved considerably in our latest internal models, there is room for improvement. Figure 5 shows several computationally successful designs, illustrating GPT’s promising intrinsic ability to design protein binders for diverse molecular modalities.

**Figure 5.**
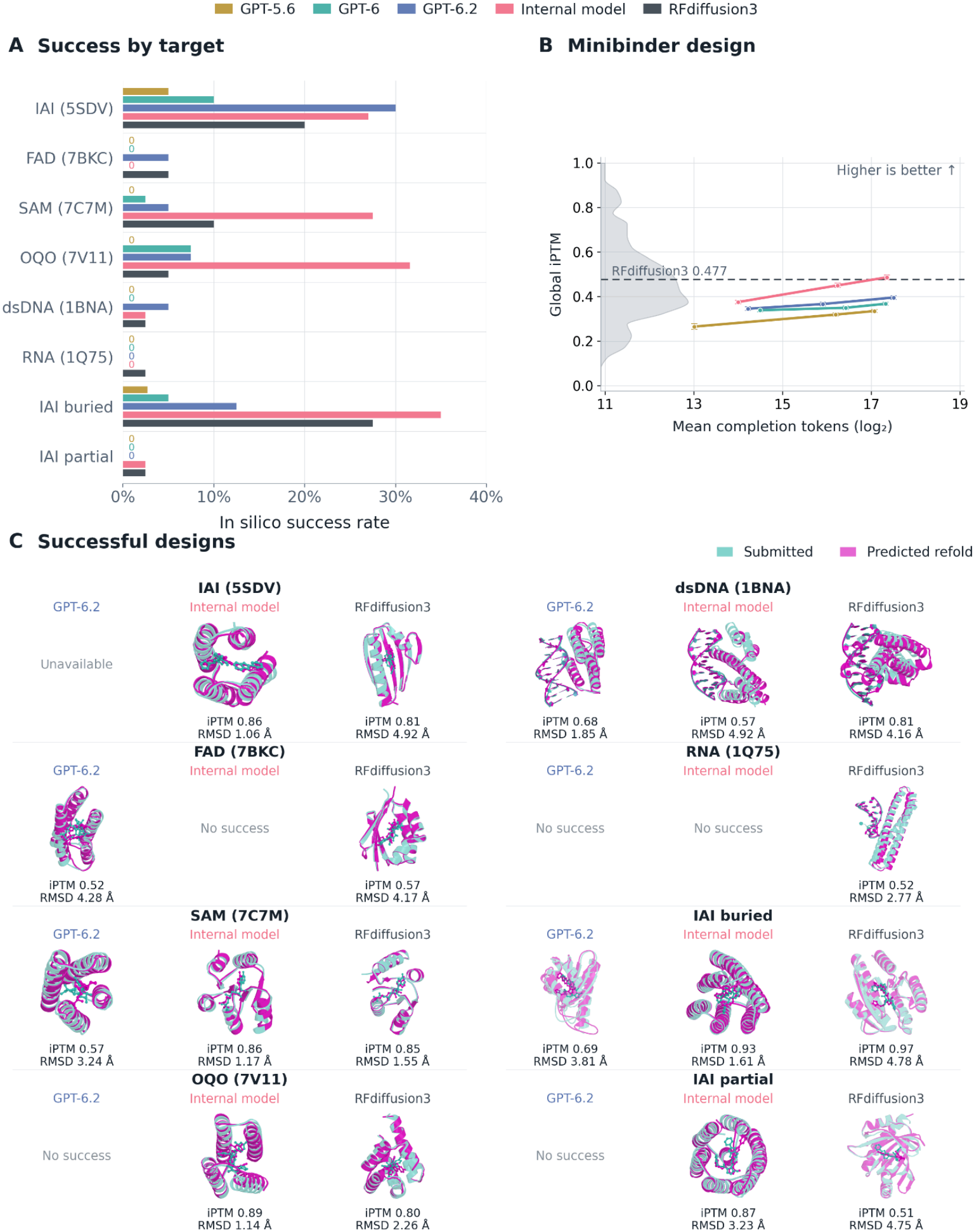
De novo minibinder design against small-molecule, RNA, and DNA targets. (A) In silico success rates across eight target settings for GPT models and RFdiffusion3. (B) Mean global ipTM versus log_2_(mean completion tokens), with error bars showing *±*1 standard error and the dashed line marking the RFdiffusion3 mean. (C) Representative computationally successful designs, with submitted structures (cyan) overlaid with ESMFold2-predicted refolds (magenta); labels report ipTM and modality-specific RMSD.

### 2.3 Topology-Conditioned Backbone Generation

#### Dataset and Settings

We task the models with generating protein backbone structures conditioned on a CATH classification code and protein length. CATH is a hierarchical classification system for protein domains: Class (C), which describes the overall secondary-structure composition (e.g., mainly *α*-helical or *β*-sheet); Architecture (A), which describes the overall spatial arrangement of secondary structures; Topology (T), which describes the connectivity and arrangement of secondary-structure elements; and Homologous Superfamily (H), which groups domains inferred to share a common evolutionary ancestor (Orengo et al. 1997). We sampled the requested chain length at random and compared our models with Proteina (Geffner et al. 2025).

#### Evaluations

We evaluated the generated structures along two complementary dimensions: structural plausibility and agreement with the requested CATH classification. First, we assessed structural plausibility by measuring self-consistency RMSD (scRMSD) after direct backbone alignment (Appendix B.2), following Campbell et al. (2024) and Watson et al. (2023). Second, we measured CATH classification agreement, which evaluates whether the generated structures match the requested structural classification at the class (C), architecture (A), and topology (T) levels. We excluded the homologous superfamily (H) level, as it may not be reliably inferred from backbone structures alone (Orengo et al. 1997). We used Merizo (Lau et al. 2023) to identify structural domains in the refolded proteins. Finally, we defined the success rate as the fraction of generated structures with an scRMSD below 2.0 Å for which Merizo-Search (Kandathil et al. 2025) identified the correct CATH topology in the refolded backbone.

#### 2.3.1 Results

At the highest setting tested, predicted refolds often closely reproduced the backbones generated by our internal model (median scRMSD 1.65 Å, Figure 6B). Some of these refolds matched the requested CATH class and architecture but differed in topology. In 18.9% of designs, at least one refold matched the requested topology and had an scRMSD below 2 Å, compared with 17.1% for Proteina (Figure 6C).

**Figure 6.**
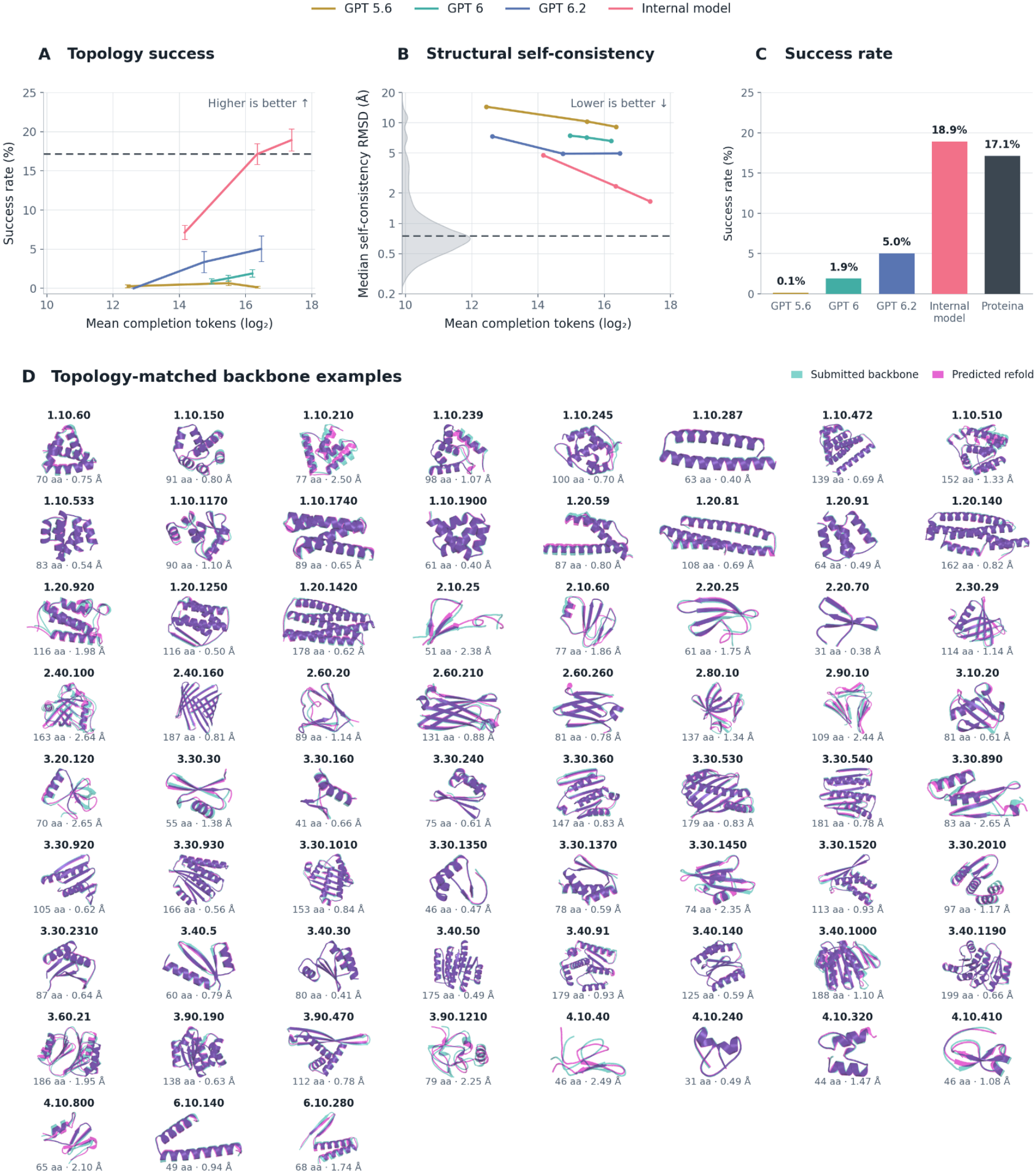
Topology-conditioned backbone generation: (A, B) topology success and median backbone self-consistency RMSD versus log_2_(mean completion tokens), and (C) success rate at the highest evaluated settings, with Proteina as a reference. Success requires the requested CATH topology and RMSD < 2 Å for the same candidate among up to eight refolds. (D) Submitted backbones (cyan) and predicted refolds (magenta) are overlaid for topology-matched examples.

#### 2.3.2 Predicting CATH Classifications from Backbone Coordinates

While the previous results demonstrate that GPT models are not yet perfect at generating structures conditioned on CATH classifications, a natural question is whether they can solve the reverse task: predicting the CATH classification of a given protein backbone structure. This reverse task is particularly interesting because it tests whether models can recognize and reason about global protein structural features. It also provides a way to assess whether models can serve as structural verifiers for topology-conditioned backbone generation.

##### Dataset and Settings

We evaluated the reverse task by providing protein backbone coordinates and asking models to predict the corresponding CATH classifications using protein structures from RCSB PDB (Berman et al. 2000).

##### Evaluations

We evaluated prediction accuracy across the CATH hierarchy, primarily focusing on four levels: class, architecture, topology and superfamily. We defined a hierarchical agreement score as follows:

- 1: Correct homologous superfamily (H-level agreement).
- 3/4: Correct topology (T-level agreement), but incorrect superfamily.
- 2/4: Correct architecture (A-level agreement), but incorrect topology.
- 1/4: Correct class (C-level agreement), but incorrect architecture.
- 0: Incorrect class.

Note that H-level agreement may be difficult to establish from backbone structures alone, as homologous superfamily assignment often requires additional sequence or evolutionary information.

## Results

Interestingly, as shown in Figure 7, while earlier models struggled substantially with this task, recent models demonstrate much stronger capabilities in recognizing structural classifications directly from backbone coordinates. In particular, recent models can predict not only broad structural classes and architectures but also, in some cases, the more fine-grained topology of protein domains like homologous superfamily. These findings suggest that recent models have developed a meaningful understanding of global structural organization in proteins, even though translating this understanding into accurate coordinate generation remains challenging.

**Figure 7.**
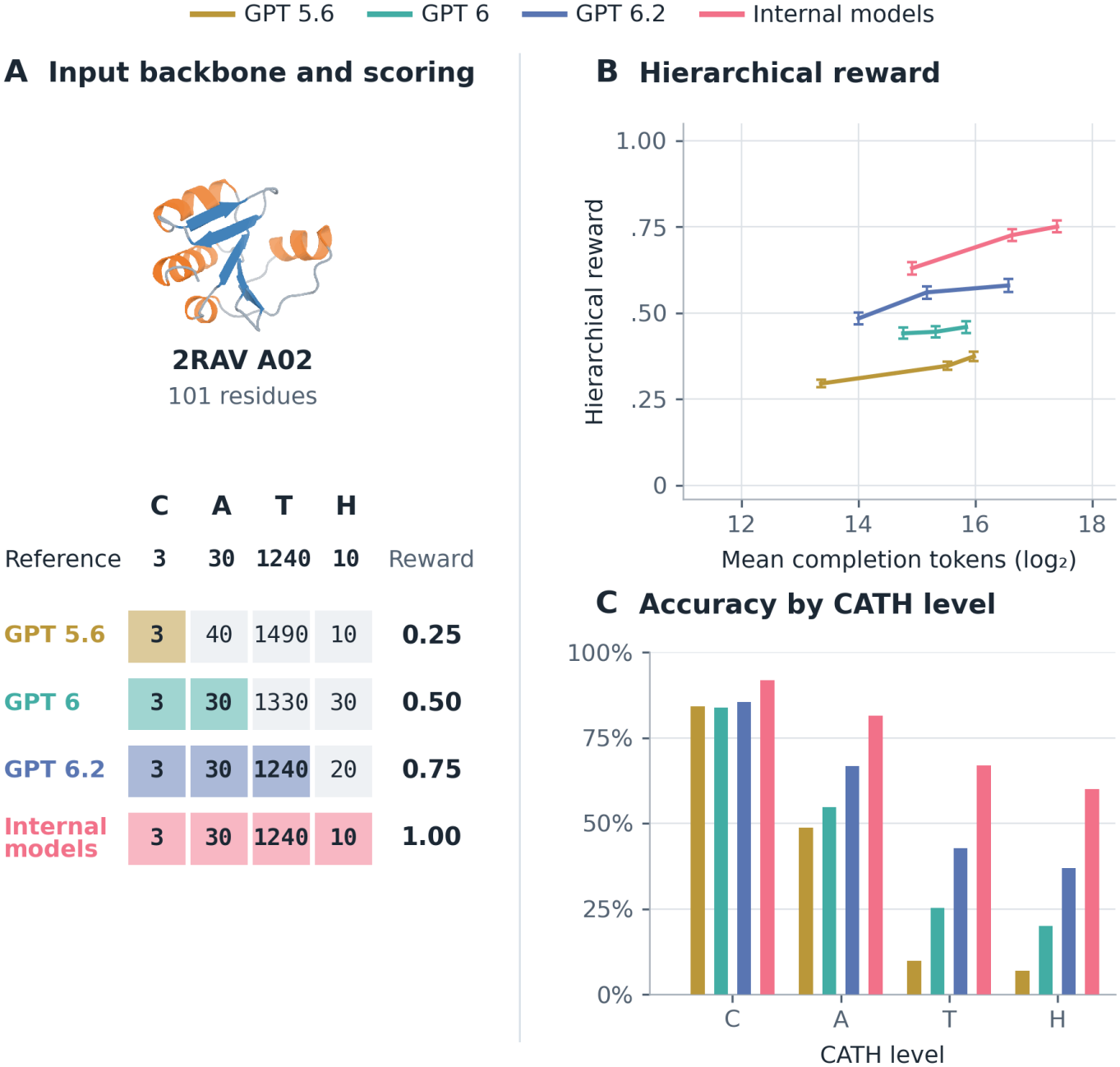
Protein backbone classification across the CATH hierarchy. (A) A selected example (2RAV A02; Lu et al. 2008) illustrates CATH assignments from backbone coordinates. Colored cells mark the correct prefix. The score increases by 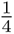 for each consecutive correct level from class (C) through architecture (A), topology (T), and homologous superfamily (H). Orange and blue show helices and strands. (B) Mean hierarchical reward versus log_2_(mean completion tokens), with error bars showing *±*1 standard error across 399–400 domains. (C) Cumulative accuracy on the same domains at each model’s highest evaluated setting; settings are not compute matched. C/A/T/H accuracies (%) are GPT-5.6: 84.25, 48.75, 9.75, 7.00; GPT-6: 83.75, 54.75, 25.25, 20.00; GPT-6.2: 85.50, 66.75, 42.75, 37.00; Internal models: 91.75, 81.50, 67.00, 60.00.

### 2.4 Motif Scaffolding

#### Dataset and Settings

The task is to generate protein scaffold backbones around predefined structural motifs while preserving the geometry of those motifs. Motif scaffolding is important in enzyme design, where catalytic residues must be positioned precisely in three-dimensional space, and in binder design, where specific binding motifs must be maintained within a stable protein scaffold (Watson et al. 2023).

We used MotifBench (Zheng et al. 2025), a benchmark for evaluating motif-scaffolding methods, to define the structural motifs and evaluate generated scaffolds. Depending on the task, motifs may be specified using backbone coordinates alone or include all-atom coordinates, including side chains. The models were tasked with generating the remaining scaffold backbone while preserving the specified motif geometry.

We compared GPT with RFdiffusion (Watson et al. 2023).

##### Evaluations

A scaffold passed if at least one of its eight refolds met both the motif RMSD and scaffold self-consistency RMSD (scRMSD) cutoffs (Appendix B.2).

#### 2.4.1 Results

The internal model achieved a higher pooled success rate than RFdiffusion across evaluable scaffolds (43.7%, 296/677, versus 27.8%, 790/2,845). Its success rate was higher on 19 of 30 motifs, lower on eight and tied on three (Figure 8).

**Figure 8.**
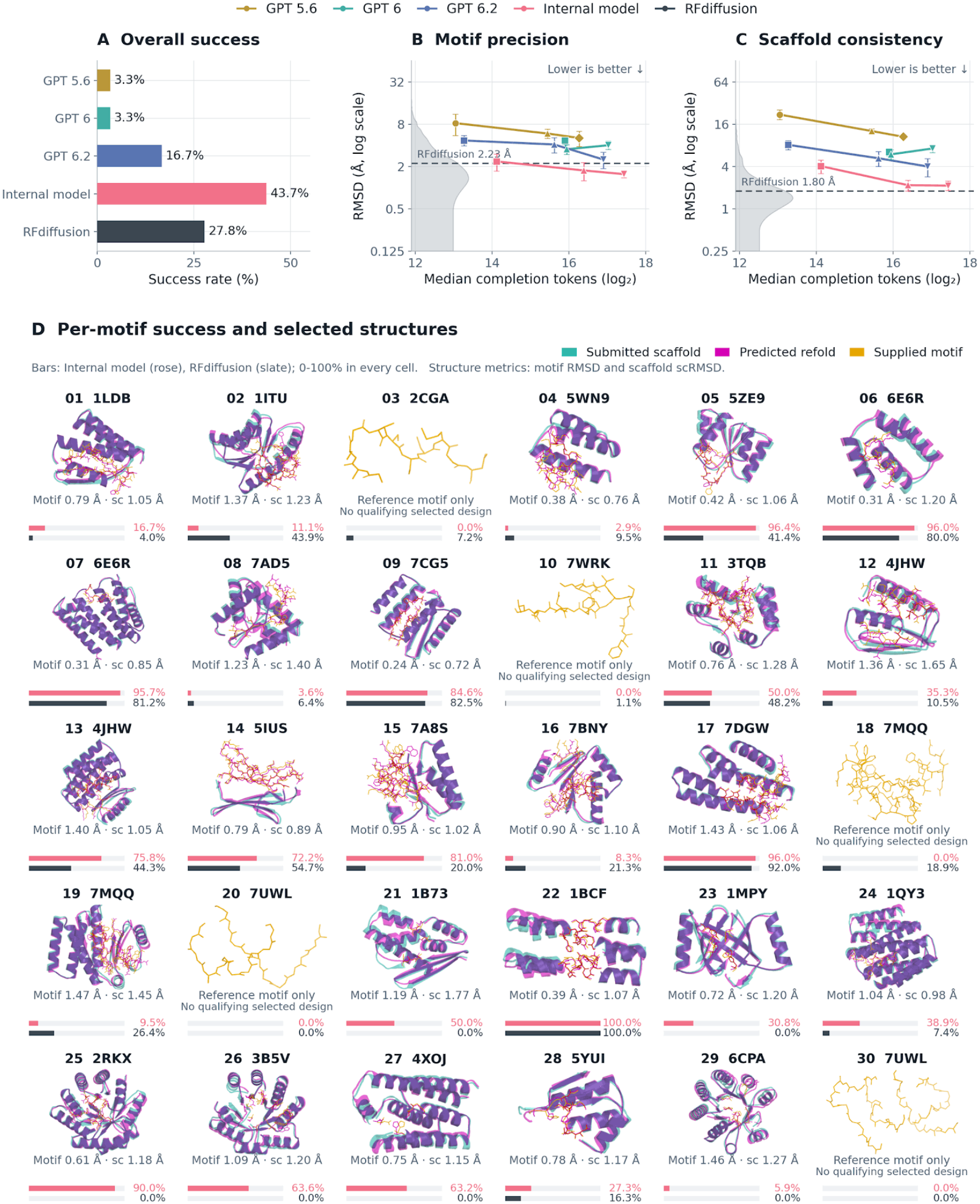
Motif scaffolding on MotifBench. (A–C) Overall success, motif RMSD, and scaffold self-consistency RMSD (scRMSD) compare GPT models with RFdiffusion; success requires motif RMSD < 1.5 Å and scRMSD < 2 Å. (D) Per-motif success rates and selected structures are shown with submitted scaffolds in teal, predicted refolds in magenta, and supplied motifs in orange; five cases show only the reference motif because no selected design qualified.

### 2.5 Wet-Lab Studies

We tested backbone designs for five protein targets.

- **Backbone design.** Given the target structures, we used a pre-release version of GPT-6.2 to design candidate backbones for target–binder complexes, following the procedure described in Section 2.1.
- **Sequence design.** We used SolubleMPNN (Goverde et al. 2024) to generate eight candidate binder sequences for each backbone.
- **Candidate selection and testing.** We selected designs for each target as described in Appendix B.3 and tested them by biolayer interferometry (BLI).

#### Wet-Lab Results

In the single-dose BLI screen at 1 *µ*M, the hit rates were 5/92 (5.4%) for PD-L1, 3/93 (3.2%) for IL-7R*α*, 1/46 (2.2%) for TrkA, 8/46 (17.4%) for VEGF-A, and 18/45 (40.0%) for IL-17A. For the top hits, we used multi-concentration BLI titrations to estimate the apparent dissociation constants (*K*_D_), as shown in Figure 9. For details on the experimental procedures, see Appendix C.

**Figure 9.**
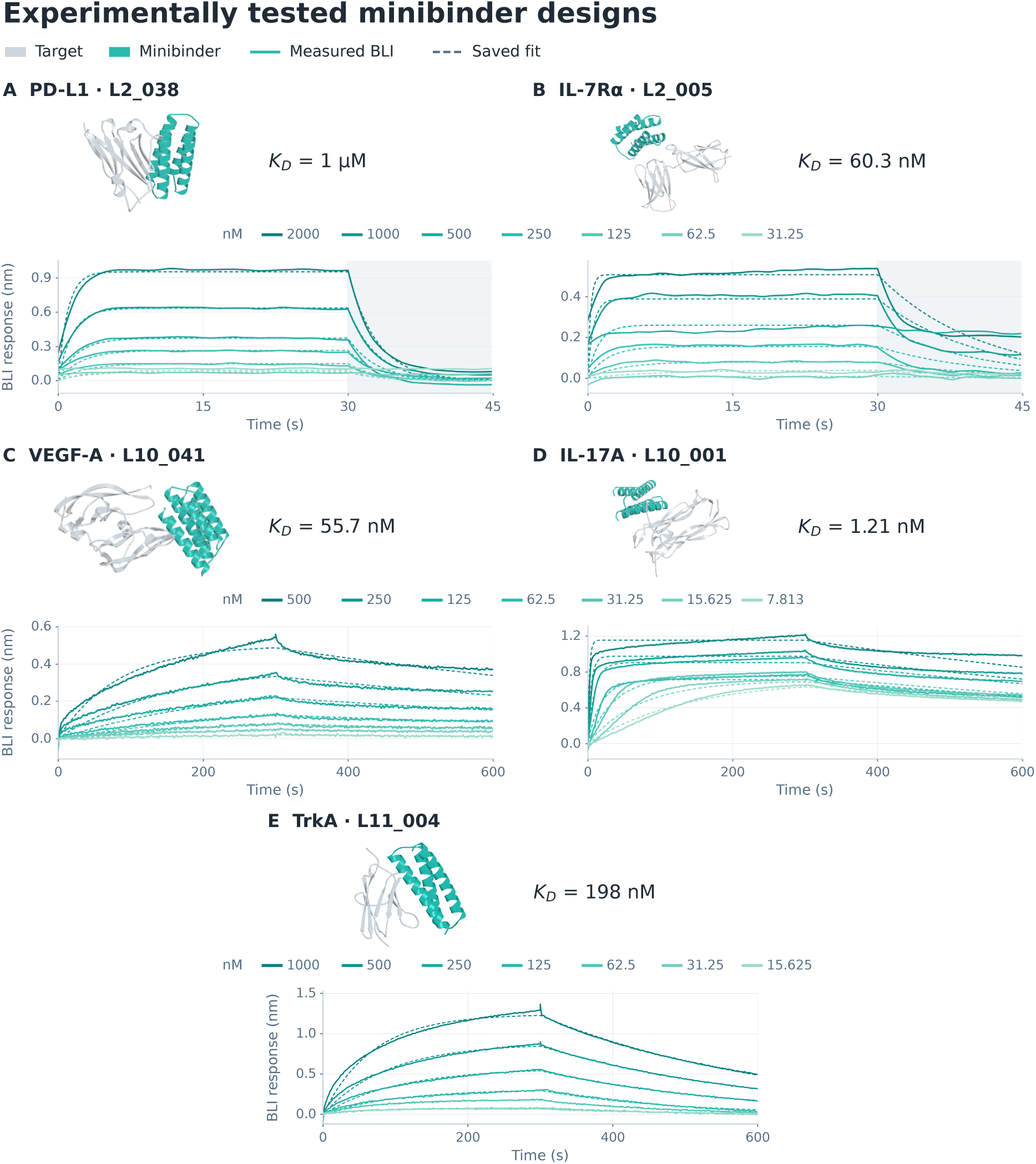
Experimentally tested minibinder designs and corresponding BLI sensorgrams. The structures show minibinders (teal) and targets (light gray) for (A) PD-L1, (B) IL-7R*α*, (C) VEGF-A, (D) IL-17A, and (E) TrkA. The structures depict the submitted backbones. Solid lines show measured BLI responses at the indicated antigen concentrations. Dashed lines show kinetic fits.

## 3 Capability Analysis: Protein Sequence Design

We start by analyzing inverse folding capabilities. Inverse folding models have been widely used to generate functional protein variants in protein design, including affinity maturation in antibody design (Shanker et al. 2024). Surprisingly, GPT-6.2 and our internal models demonstrate strong inverse folding capabilities, matching state-of-the-art specialized models on our benchmarks.

### 3.1 Protein Inverse Folding

#### Dataset and Settings

The task here is to generate protein sequences given backbone coordinates (N, CA, C, O). We evaluated GPT-5.6, GPT-6, GPT-6.2, and our internal models in the standard setting. We compared our models against a state-of-the-art specialized model, ProteinMPNN (Dauparas et al. 2022).

We used subsets of two datasets: RCSB PDB (Berman et al. 2000), which provides experimentally determined backbone structures, and AFDB (Varadi et al. 2022), which provides AlphaFold-predicted backbone structures. Note that RCSB PDB includes both monomeric and multimeric protein structures.

#### Evaluations

We measured native sequence recovery and structural self-consistency after refolding. We report TM-score (Zhang and Skolnick 2004) and the fraction of evaluable targets for which every required chain had a backbone RMSD below 2 Å (Appendix B.2).

#### 3.1.1 Results

GPT-6.2 and our internal models achieve strong sequence recovery rates on both RCSB PDB and AFDB, generally outperforming ProteinMPNN (Figure 10A–B). Their self-consistent TM-scores and success rates are comparable to those of ProteinMPNN. The combination of slightly worse self-consistency and high recovery rate suggests potential bias due to memorization rather than generating truly compatible sequences (Figure 10C–D).

**Figure 10.**
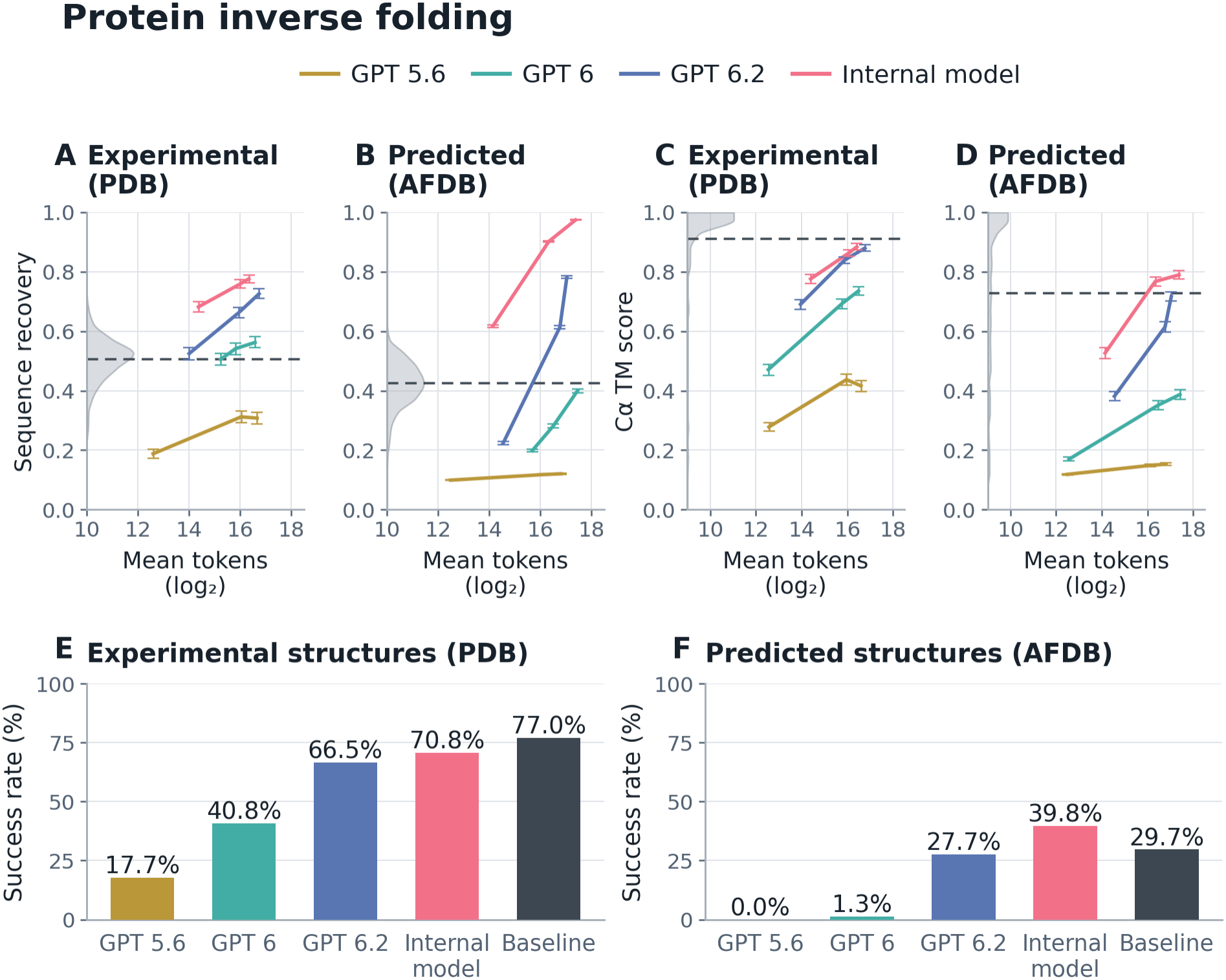
Protein inverse folding on experimentally determined RCSB PDB backbones (A, C, E) and AlphaFold-predicted backbones from the AlphaFold Database (AFDB; B, D, F). The PDB cohort includes monomers and multimers. A, B: Native sequence recovery. C, D: Refolded C*α* TM-score. Curves show means; error bars denote *±*1 standard error. The horizontal axis in A–D is log_2_(mean completion-token count). Gray profiles and dashed lines show ProteinMPNN distributions and means: 0.506 (A), 0.425 (B), 0.910 (C), and 0.728 (D). E, F: Success rates at each language model’s highest evaluated setting; baseline bars show ProteinMPNN.

We make a few observations regarding memorization on this task. First, many RCSB data points have sequence recovery rates close to 1.0, suggesting memorization. However, this memorization is not shallow, as the models still need to interpret input backbone structures to recover the original sequences by reasoning over backbone structures, motifs, and physical principles—a highly nontrivial task even for expert structural biologists. Consistent with this difficulty, GPT-5.6 exhibits relatively low recovery rates.

We further hypothesize that the higher sequence recovery rates in AFDB are due to our internal model’s ability to infer residue identities from geometric patterns introduced during structural relaxation. AFDB contains predicted structures from AlphaFold, followed by a relaxation step. Analysis of model reasoning traces suggests that this model consistently recognized relaxation artifacts to recover nearly 95–100% of the original sequences.

The extent to which our models can generalize beyond memorized structures must ultimately be addressed by evaluating them on unseen, non-public structures that have low structural similarity to known proteins. Nevertheless, we highlight four characteristic behaviors that suggest the models have developed a meaningful understanding of protein structures: (1) the models do not simply memorize 3D coordinates, (2) they respond appropriately to biologically meaningful molecular contexts, (3) they perform well on non-publicly available synthetic structures, and (4) they demonstrate strong protein redesign capabilities. In this section, we focus on points (1), (2), and (4), while the remaining point is addressed in Section 3.3.

#### 3.1.2 GPT Models Understand SE(3) Transformations

Models with meaningful understanding of protein structures should produce predictions invariant to SE(3) transformations (rotations and translations of the input coordinates). Indeed, we observe that sequence recovery rates remain nearly unchanged after SE(3) transformations (Figure 11). Furthermore, the Pearson correlation between recovery rates before and after transformation is very high across a subset of evaluated samples. These results suggest that the models are not simply memorizing absolute 3D coordinates, but instead can reason about the 3D geometry of proteins.

**Figure 11.**
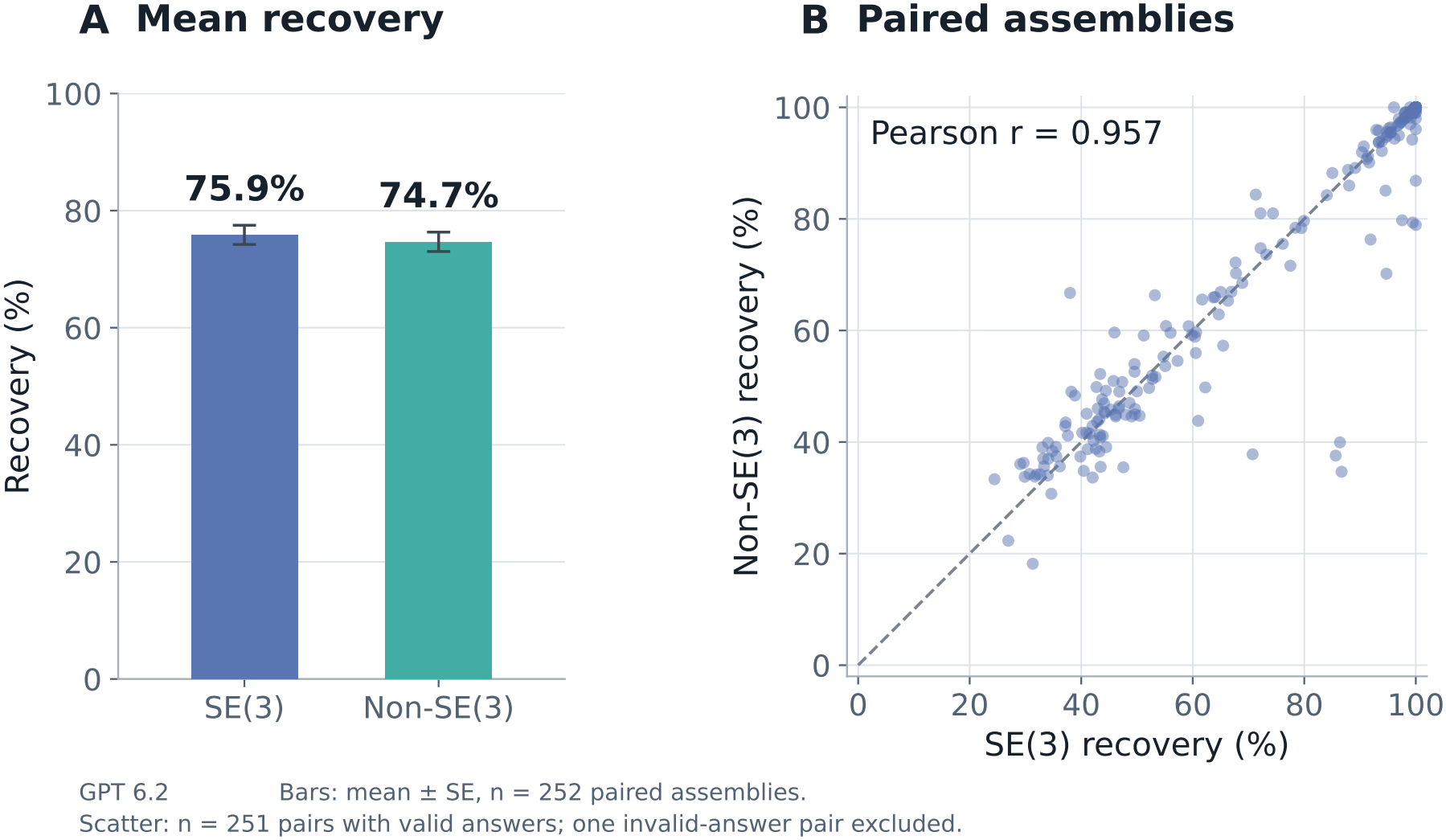
Inverse-folding sequence recovery under rigid-body transformations of the input coordinates. (A) GPT-6.2 shows similar mean recovery with and without SE(3) rotations and translations (75.9% versus 74.7%; mean *±* standard error, 252 paired assemblies). (B) Recovery rates for the 251 pairs with valid answers are strongly correlated (Pearson *r* = 0.957); the dashed line indicates equal recovery.

Importantly, unlike specialized neural-network architectures such as ProteinMPNN, where SE(3) invariance is explicitly built into the architecture (Dauparas et al. 2022), our models naturally exhibit this behavior through reasoning, without requiring explicit architectural constraints.

#### 3.1.3 Models Take Molecular Contexts Into Account

When performing inverse folding, GPT models can incorporate diverse molecular contexts, including ligands, DNA, RNA, and other proteins, similar to LigandMPNN (Dauparas et al. 2025). To investigate this capability, we conducted experiments in two settings: protein–protein complexes (heterodimers) and protein–ligand complexes. In each setting, we compared two conditions: with molecular context, where the model receives the target protein backbone along with interacting proteins or ligands, and without molecular context, where only the target protein backbone is provided.

Providing the binding partner increased mean interface sequence recovery from 75.7% to 80.6% for protein partners and from 68.7% to 76.0% across small molecules, DNA, and RNA combined (Figure 12). The latter finding is consistent with the higher recovery reported for LigandMPNN than for ProteinMPNN at small-molecule and nucleic-acid binding sites (Dauparas et al. 2025).

**Figure 12.**
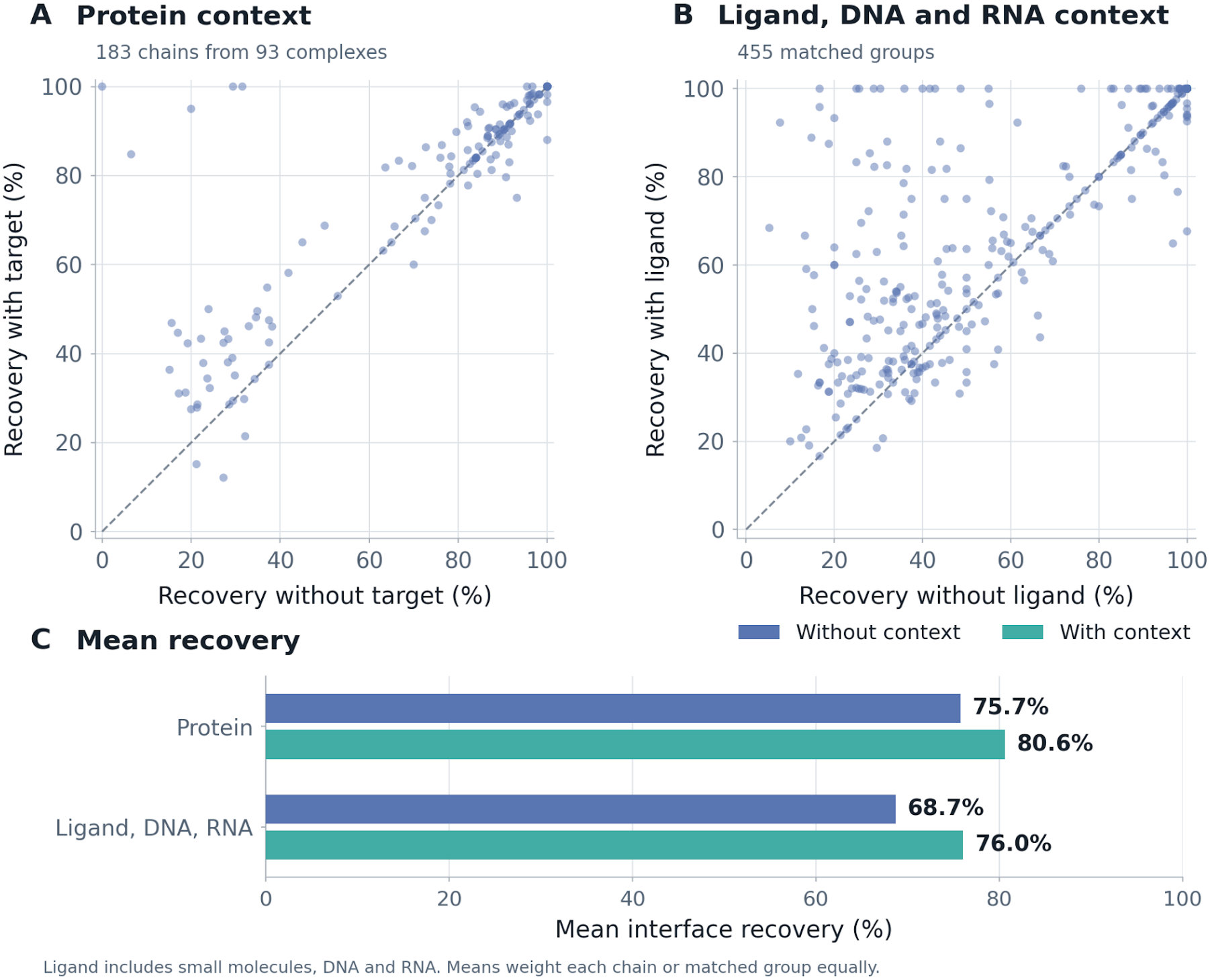
Interface sequence recovery with and without molecular context. Paired results are shown for protein partners (A; 183 chains from 93 complexes) and small molecules, DNA, or RNA (B; 455 matched groups), with dashed diagonals indicating equal recovery. (C) Mean recovery increases from 75.7% to 80.6% for protein interfaces and from 68.7% to 76.0% for the combined ligand, DNA, and RNA set; each chain or matched group is weighted equally.

#### 3.1.4 GPT Can Redesign Sequences

To further investigate generalization beyond memorization in intrinsic inverse folding, we provided our models with paired backbone structures and wild-type sequences from RCSB PDB and requested redesigned sequences that remain compatible with the given structure while satisfying mutation ranges (25–45%, 45–55%, 55–65%, 65–75%, and 75–85%). For evaluation, we again used ESMFold2 to compute self-consistency RMSD, following the procedure described in Section 3.1. This metric can be nonzero even for the unmodified wild-type sequence because the C*α* coordinates predicted by ESMFold2 can differ from those of the experimental backbone after alignment.

When asked to change 75–85% of residues, the models changed 75.00–75.65%, with a median self-consistency C*α* RMSD of 1.89 Å across all 76 scored designs in this range (Figure 13).

**Figure 13.**
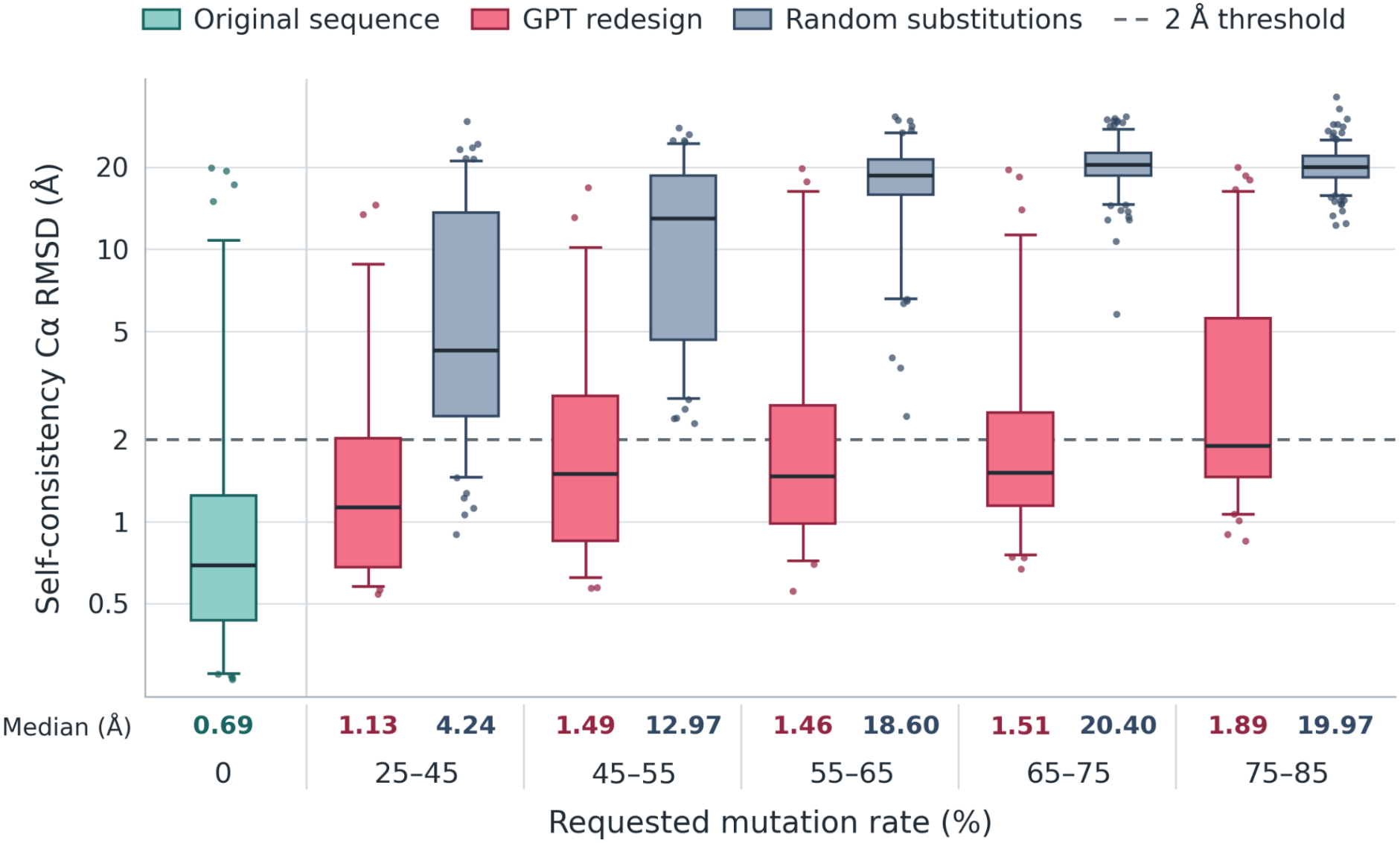
Structural self-consistency after sequence redesign at prescribed mutation rates. All 236 scored GPT designs on 70 backbones are compared with three random variants per design, matching its original sequence and actual substitution count. Mutation positions and alternative residues were sampled uniformly. Controls for the original sequences compare ESMFold2 predictions of the unmodified PDB sequences with the experimental backbones. C*α* RMSD compares the aligned ESMFold2 prediction with the supplied backbone (log scale). Boxes show medians and quartiles, whiskers mark the 5th and 95th percentiles, and dots show more extreme values. Success requires RMSD < 2 Å (dashed line).

We compared all 236 scored GPT designs on 70 backbones with three random variants of the corresponding input sequence per design. Each variant matched the design’s actual substitution count, with positions sampled uniformly without replacement and replacement residues sampled uniformly from the other 19 amino acids. The median RMSD for the unmodified input sequences was 0.69 Å across all 70 backbones. GPT designs had lower median RMSD than matched random variants in all five ranges. In the 75–85% range, the medians were 1.89 Å for GPT designs and 19.97 Å for random variants. RMSD was below 2 Å for 39 of 76 GPT designs and none of the 228 random variants.

Simple recall of training examples is unlikely to explain this performance.

This task highlights the flexibility of inverse folding with models that understand natural language. Performing this task with conventional MPNN-based methods is less straightforward, as it requires an additional strategy for determining which residue positions to mutate while satisfying the prescribed mutation rate. In contrast, our models can directly interpret these constraints and reason about which residues to mutate and which to preserve to maintain structural compatibility.

### 3.2 Antibody Inverse Folding

#### Dataset and Settings

The task is to generate CDR sequences given CDR backbone coordinates, framework backbone coordinates, and framework sequences. We used a dataset derived from SAbDab (originally sourced from PDB; Dunbar et al. 2014). We compared our models against AbMPNN (Dreyer et al. 2023), a representative specialized model for antibody inverse folding.

#### Evaluations

We measured CDR sequence recovery and structural self-consistency. Success required a mean RMSD below 2 Å across the applicable CDRs of each antibody (Appendix B.2).

#### 3.2.1 Results

GPT-6.2 and our internal models achieve higher sequence recovery than AbMPNN (Figure 14B) with comparable mean self-consistency RMSD and success rates, mirroring the results for general proteins (Section 3.1). This pattern holds across CDRs, including HCDR3, the most structurally diverse antibody CDR (Tsuchiya and Mizuguchi 2016).

**Figure 14.**
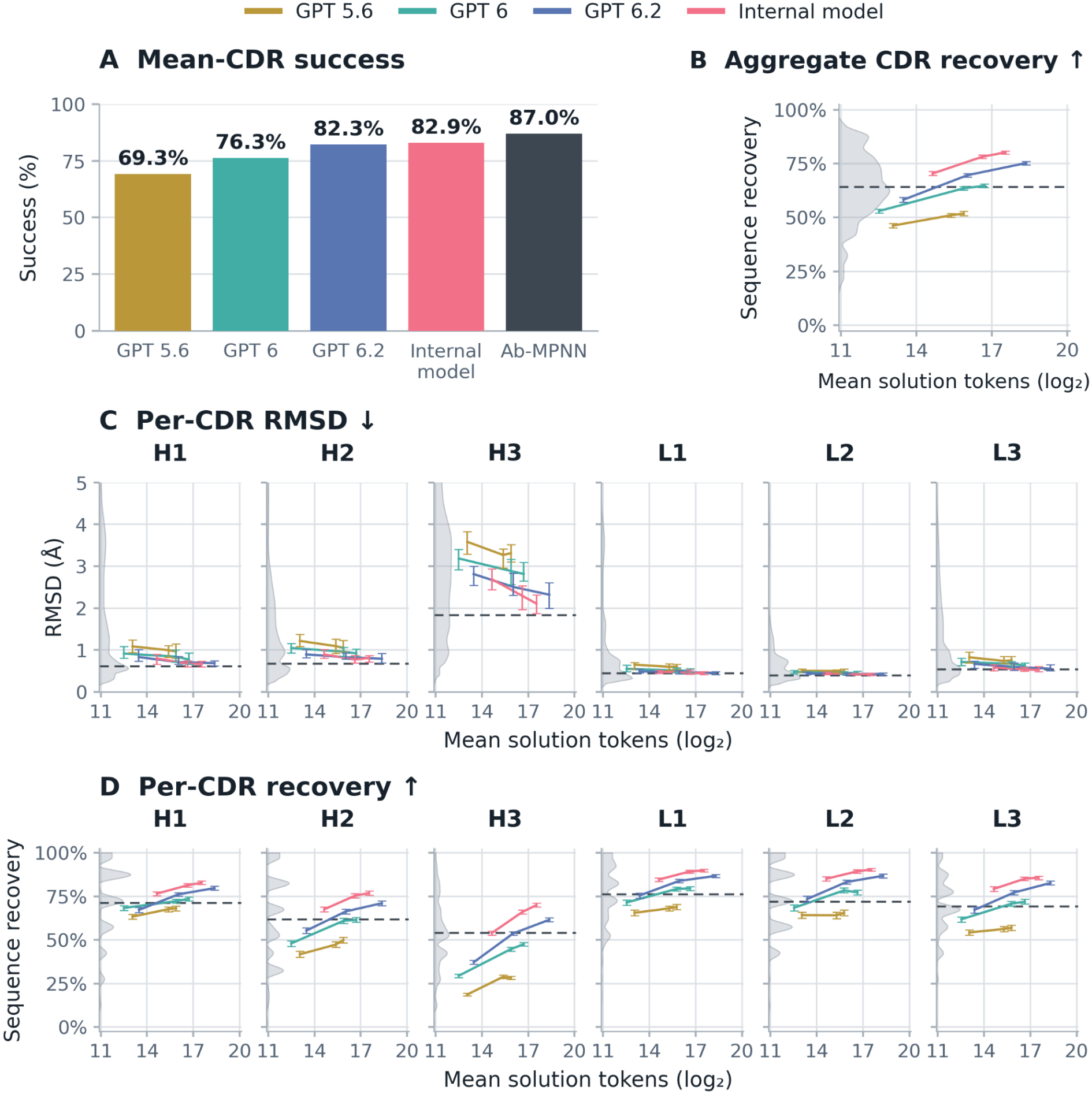
Antibody inverse folding using structures from SAbDab. (A) Success requires mean self-consistency RMSD across applicable CDRs < 2 Å for each antibody, excluding incomplete tasks; (B) aggregate sequence recovery and (C, D) per-CDR RMSD and recovery are compared with AbMPNN. Recovery points show means *±* standard error, RMSD points show medians with 95% confidence intervals, and gray densities and dashed lines summarize the AbMPNN baseline.

### 3.3 Wet-Lab Studies

We tested minibinder inverse folding, antibody inverse folding, and therapeutic antibody redesign. Appendix B.3 describes how we selected designs for testing.

#### 3.3.1 Minibinder Inverse Folding

##### Methods

We asked a pre-release version of GPT-6.2 to design sequences for experimentally confirmed minibinders from nonpublic target–binder backbones, withholding the parental binder sequences. For PD-L1 and IL-7R*α*, we used backbones generated by pre-release GPT-6.2 (Section 2.5). For PD-1, VEGF-A, MDM2, CD45, and TrkA, we used ESMFold2 to predict complex structures from binders previously identified by Onava.

Across the 12 minibinder families with at least one experimental screening hit, 1,070 of 6,015 evaluable designs (17.8%) passed the ESMFold2 screen (Figure 15). Passing required a minimum target-group ipSAE of at least 0.5 and a binder C*α* RMSD below 2.5 Å after target alignment. We used a stricter RMSD cutoff of 2.2 Å for experimental selection (Appendix B.3).

**Figure 15.**
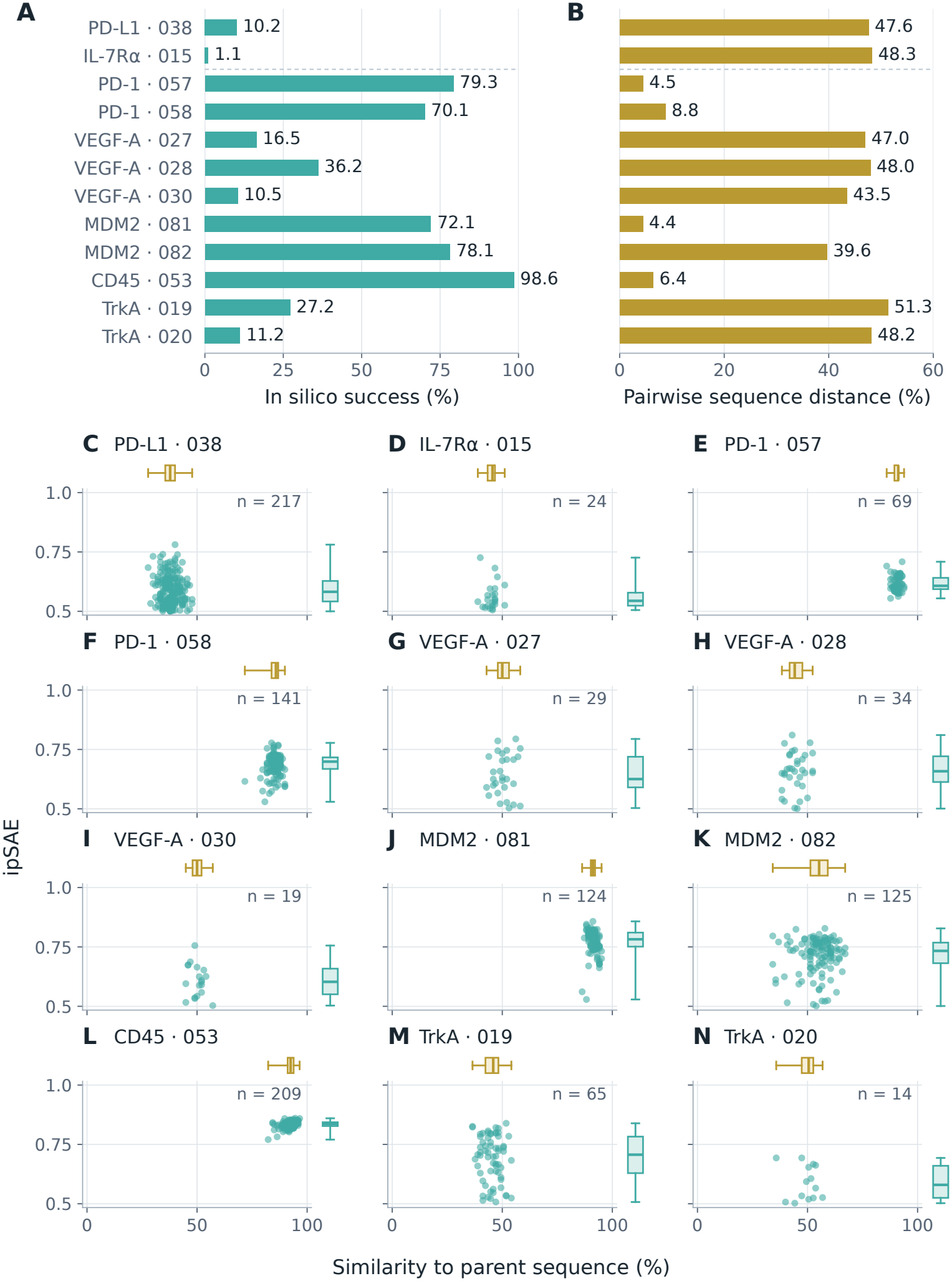
In silico success and sequence diversity across 12 minibinder families with at least one screening hit. (A) ESMFold2 success rates among 6,015 evaluable designs. (B) Mean pairwise sequence distance among passing designs. (C–N) ipSAE (Dunbrack 2025) versus sequence identity to the parent. Each point represents one of 1,070 passing records, including repeated sequences. Boxes show medians and interquartile ranges, and whiskers span the observed range. The dashed line separates the two GPT-generated backbones from the ten ESMFold2-predicted complexes.

Family-level success rates ranged from 1.1% for IL-7R*α*_015 to 98.6% for CD45_053. Passing CD45 designs differed from one another at an average of 6.4% of positions, compared with 51.3% for TrkA_019 and 48.2% for TrkA_020. Even families with similar success rates varied in sequence diversity. Both MDM2 families had success rates above 70%, yet passing designs differed at 4.4% of positions in MDM2_081 and 39.6% in MDM2_082. Median sequence identity to the parent was 91% and 55%, respectively.

#### Wet-Lab Results

Single-dose BLI screening yielded 151 hits across seven targets. These hits included designs with atypical binding profiles. For GPT-generated backbones, hit rates were 10.1% for PD-L1 (9/89) and 27.8% for IL-7R*α* (5/18). For ESMFold2-predicted complexes, hit rates were 13.6% for PD-1 (8/59), 61.9% for VEGF-A (26/42), 85.2% for MDM2 (75/88), 24.2% for CD45 (22/91), and 16.7% for TrkA (6/36).

In multi-concentration BLI titrations (Figure 16), the fitted *K*_D_ for VEGFA_004 was about 15-fold lower than that of parent 027 (0.212 versus 3.13 nM, replicate 2). For MDM2_002, the fitted *K*_D_ was about 20-fold lower than that of parent 081 (2.85 versus 56.9 nM, replicate 1).

**Figure 16.**
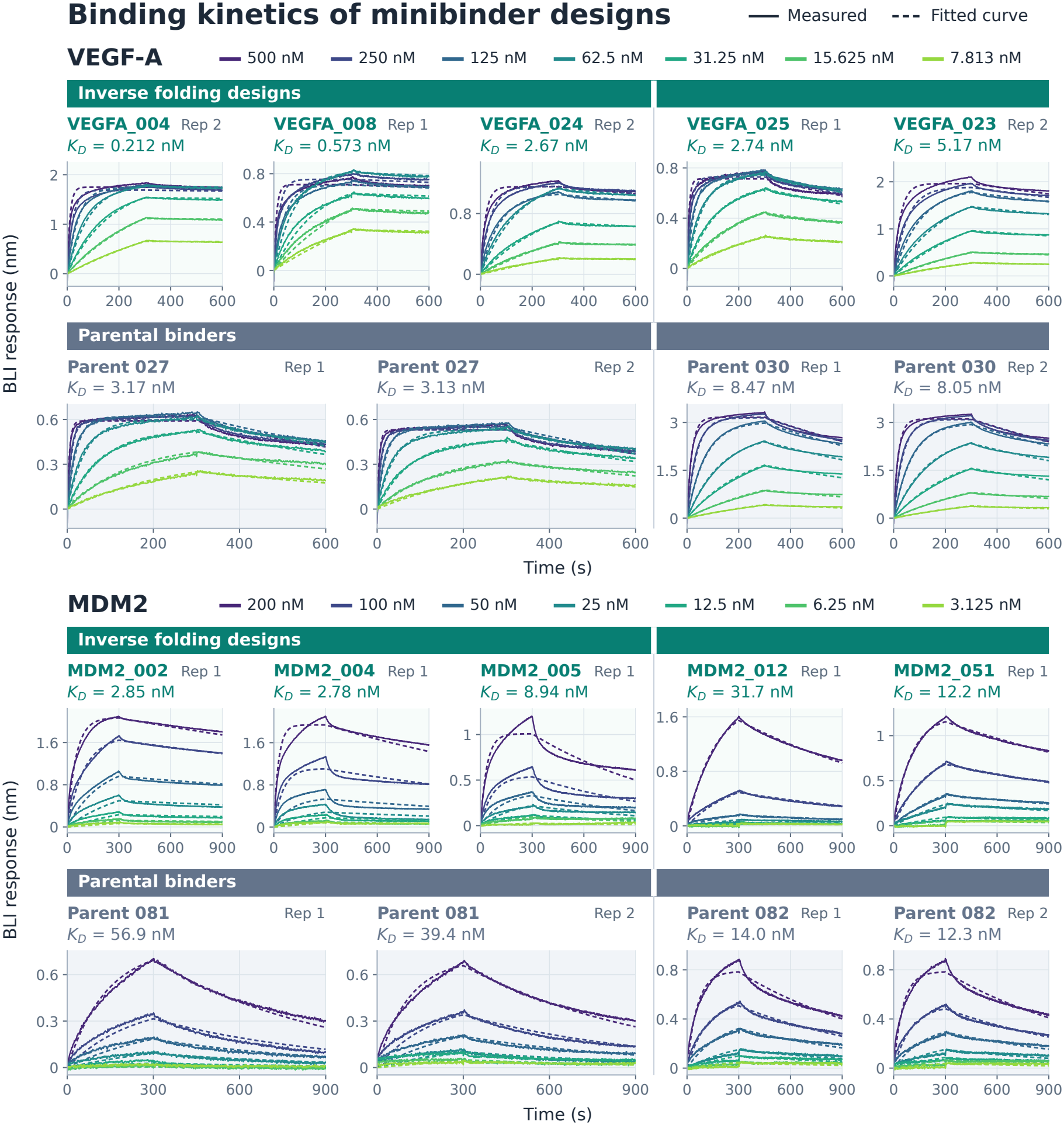
BLI sensorgrams for inverse folding designs against VEGF-A and MDM2. Each group shows one replicate per design above both replicates of the corresponding parent. Solid lines show measured BLI responses at the indicated antigen concentrations. Dashed lines show kinetic fits where available.

Of the 151 screening hits, 39 shared only 30–50% sequence identity with their parental binders (Figure 17). These hits spanned five of the seven targets and both backbone sources.

**Figure 17.**
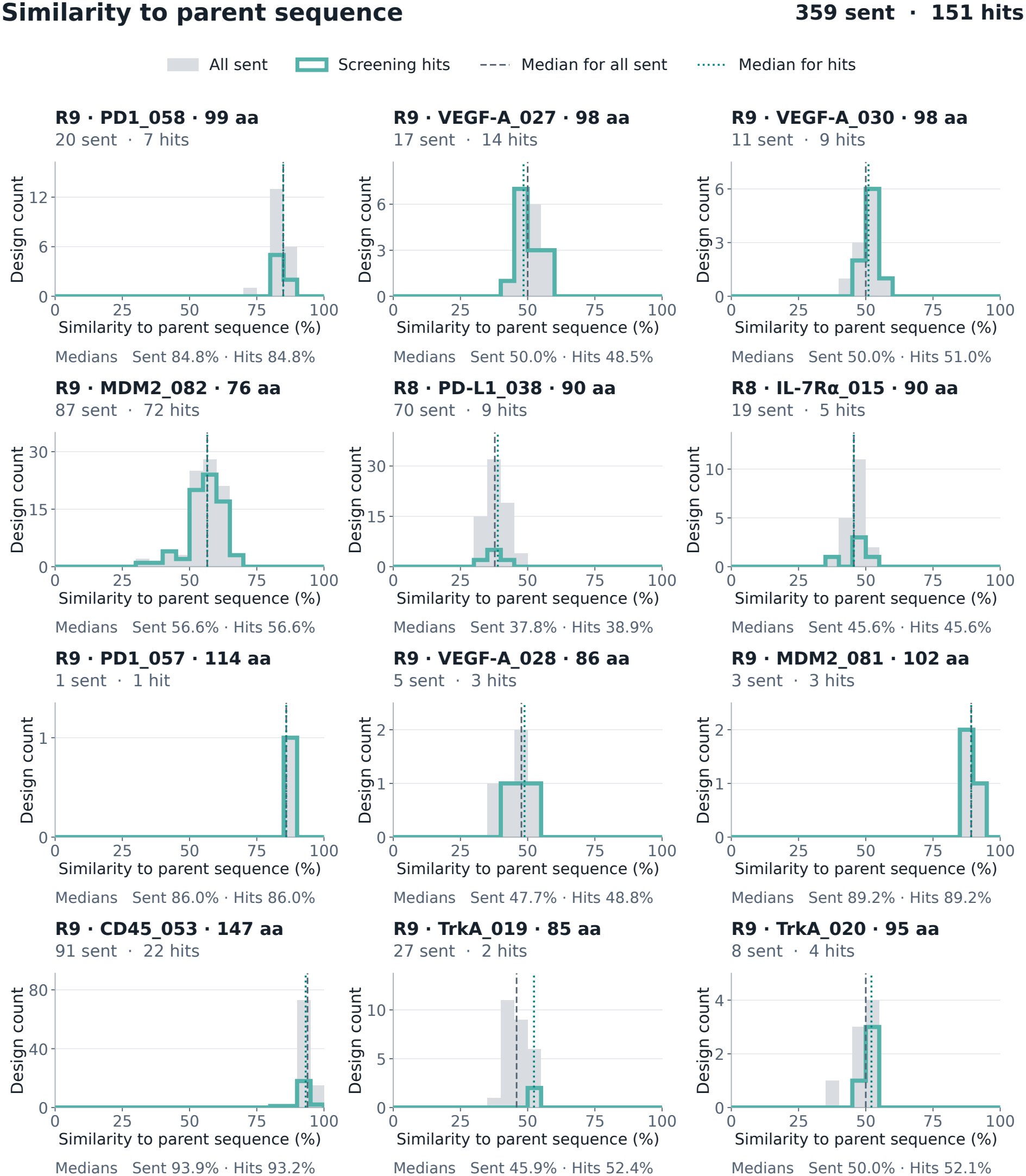
Parental sequence recovery in the 12 minibinder families with at least one screening hit. Gray bars show all 359 designs sent for testing in these families, including four without reported results. Teal outlines show the 151 screening hits, including atypical responses. Recovery is the percentage of positions identical to the parent. Bins span five percentage points. Dashed and dotted lines mark the medians for all sent designs and screening hits, respectively.

#### 3.3.2 Inverse Folding Capabilities in Antibody Design

We used nonpublic backbones predicted for complexes of IL-4R*α* with VHHs previously identified by Onava (Appendix D).

- **Sequence generation.** For each reference antibody–antigen complex, GPT-6.2 designed sequences for all three HCDRs using the antigen sequence and the antibody framework structure and sequence. Parental HCDR sequences were withheld.
- **Candidate selection.** We selected candidates for testing as described in Appendix B.3.

Across seven parental VHH groups, 9,902 designs passed the ESMFold2 screen. Many had high ipSAE scores despite low sequence identity to the parental CDRs (Figure 18).

**Figure 18.**
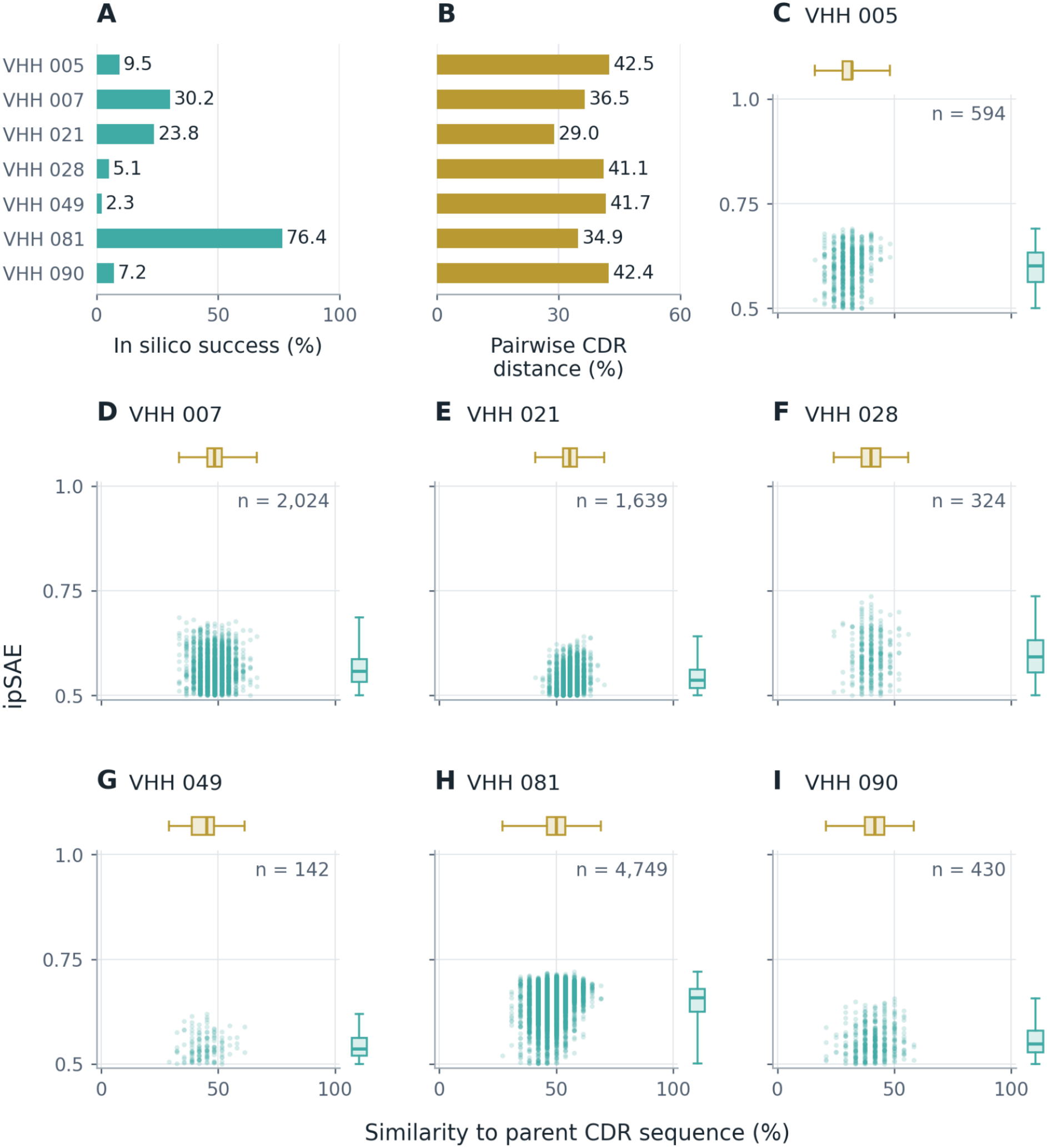
In silico success and CDR sequence diversity across seven parental VHH groups. (A) Percentage of evaluable designs passing the ESMFold2 screen (ipSAE *≥* 0.5, self-consistency RMSD *≤* 2.0 Å for each CDR, and target-aligned binder RMSD *≤* 4.0 Å). (B) Mean pairwise CDR sequence distance among passing designs. (C–I) ipSAE versus parental CDR sequence recovery for the 9,902 passing designs. Counts indicate passing designs per group; marginal boxplots summarize the distributions. Recovery is the percentage of CDR residues matching the parent.

#### Wet-Lab Results

Of the 184 VHH designs submitted for testing, 182 had a reported result in the single-dose BLI screen. Of these, 128 (70.3%) screened positive for IL-4R*α* binding. Multi-concentration BLI titrations confirmed binding for all six hits we retested (Figure 19). Two variants of the same parental VHH, VHH 054 and VHH 150, each differed from the parent at 17 of 25 CDR positions. Both retained IL-4R*α* binding, with apparent *K*_D_ values ranging from 10.3 to 21.8 nM across the two variants and two replicates.

**Figure 19.**
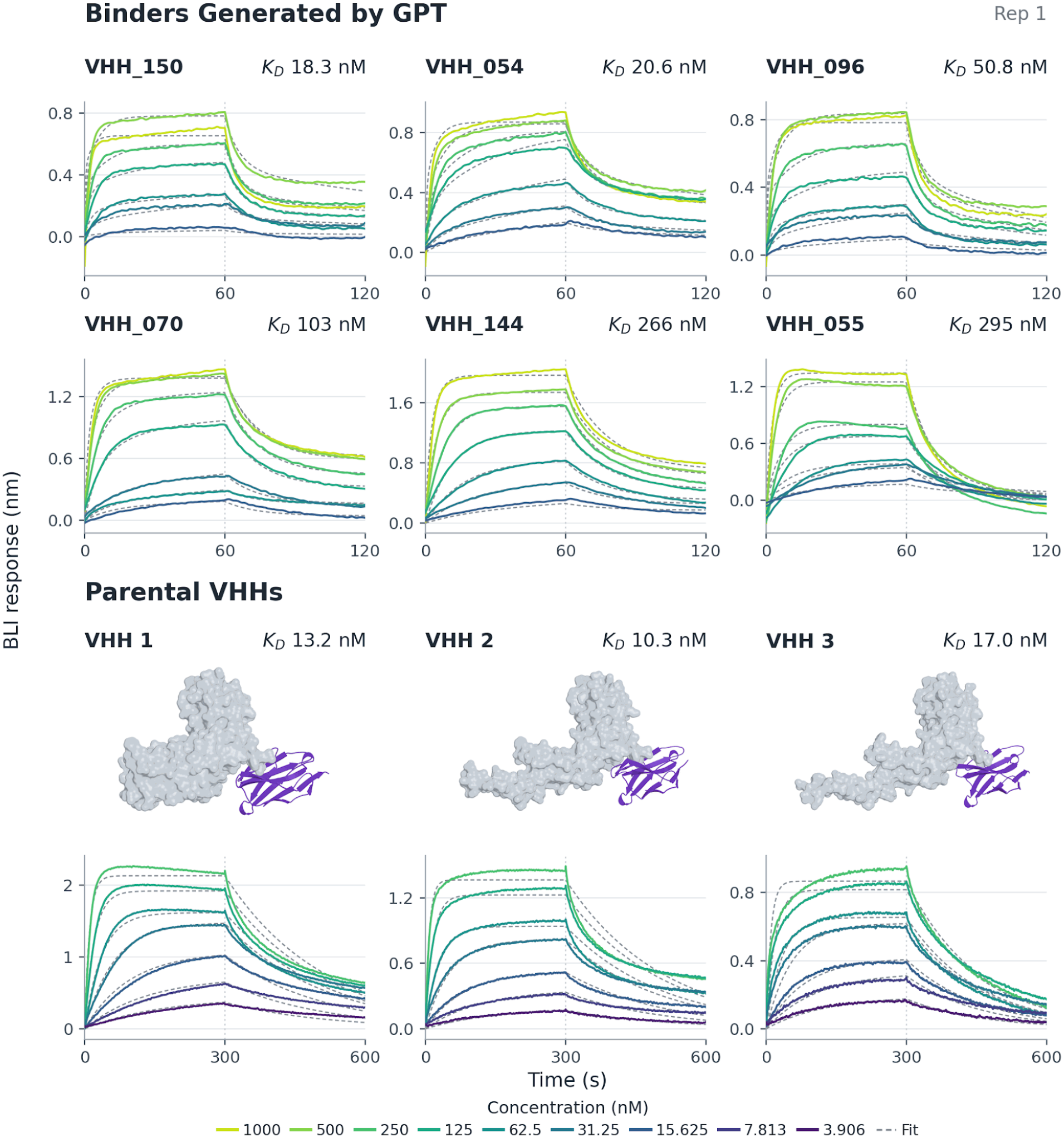
BLI sensorgrams for six confirmed IL-4R*α* binders and three parental VHHs. The top two rows show the six designs. The bottom row shows the top parental VHHs and the predicted complexes used for design. Solid lines show measured BLI responses at the indicated antigen concentrations. Gray dashed lines show kinetic fits. The sensorgrams, fits, and *K*_D_ values are from replicate 1. Columns do not indicate parent–design pairs.

Among the 128 IL-4R*α* screening hits, median sequence identity to the parental VHH was 46.0% across the three CDRs combined and 52.9% in CDR3 (Figure 20). Appendix E.1 shows variation at each CDR position across the nine VHH families (Figures E.1A–E.1C).

**Figure 20.**
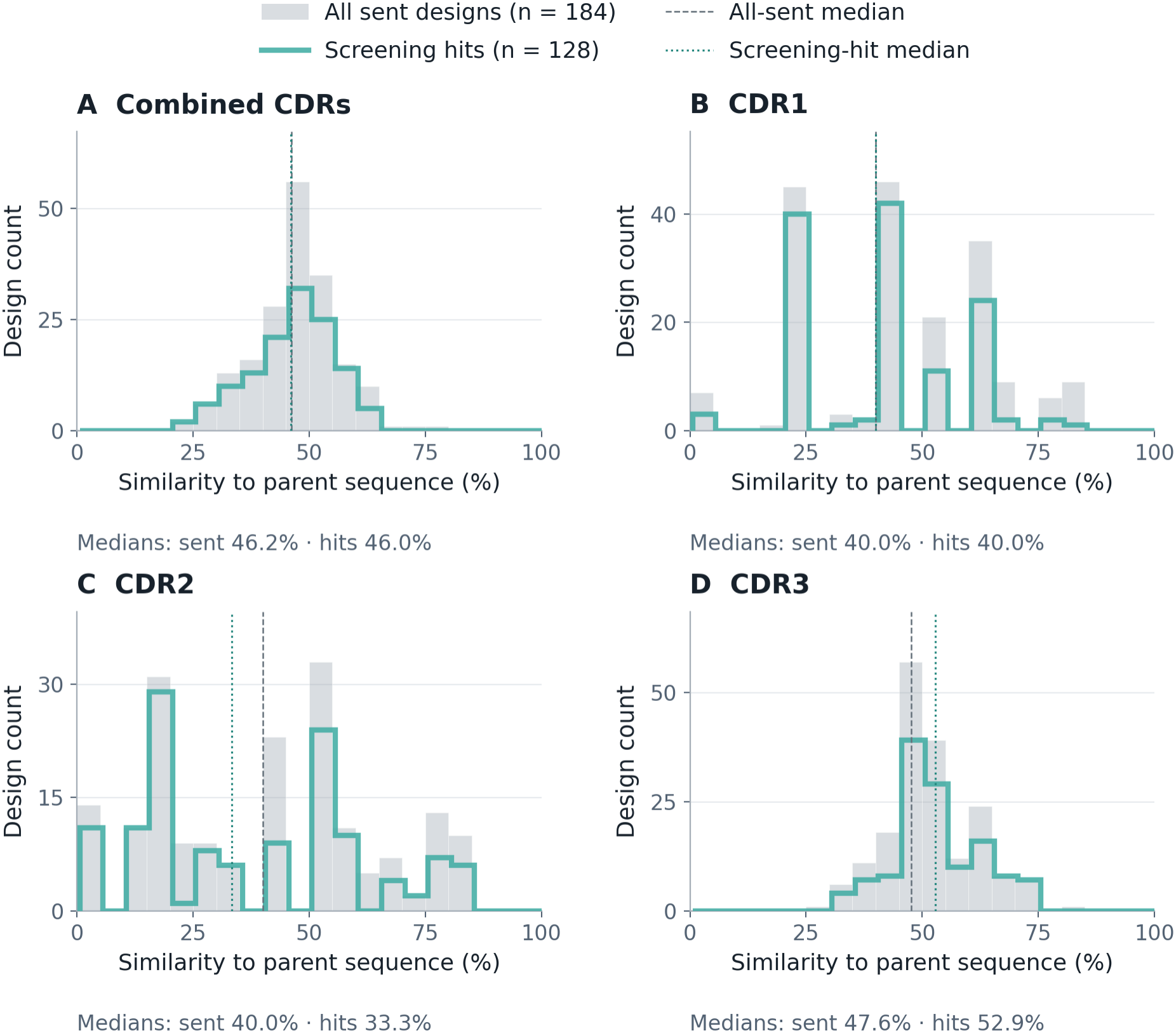
Similarity to parent sequence for all 184 sent designs (gray fill) and 128 screening hits (teal outline), across combined CDRs and CDR1–3. Similarity is percent identity. Histograms use 5-percentage-point bins; outlines are offset right by 0.6 percentage points for visibility. Dashed and dotted lines mark unshifted medians.

#### 3.3.3 Redesigning Capabilities for Therapeutic Antibodies

We extended the in silico task in Section 3.1.4 to the experimental redesign of therapeutic antibodies targeting PD-1 or PD-L1. We focused on the five antibody families that yielded at least one hit in the single-dose BLI screen. We used reference complexes from two sources.

- **Experimental structures from the RCSB PDB.** Tislelizumab–PD-1 (7CGW; Hong et al. 2021), serplulimab–PD-1 (7E9B; Issafras et al. 2021), and avelumab–PD-L1 (5GRJ; Liu et al. 2017).
- **Predicted structures.** We used folding models (ESMFold2) to generate seed backbones for finotonlimab–PD-1 and cosibelimab–PD-L1. Neither complex has an experimentally determined structure deposited in the PDB, so these cases required structure prediction followed by sequence redesign.

We used the same two-step procedure for experimental and predicted complexes.

- **Sequence generation.** We supplied the reference complex and wild-type antibody and antigen sequences and asked the models to redesign all three HCDRs while maintaining compatibility with the parental backbone and retaining or improving binding. We targeted approximately 50% sequence identity in each loop and held all other scFv residues fixed.
- **Candidate selection.** We used computational filtering and required substitutions at more than 40% of HCDR3 positions (Appendix B.3).

Note that in the pure inverse folding task described in Section 3.2 (when we do not provide wild-type sequences), the internal models readily recovered these antibodies’ full wild-type sequences from their supplied backbones, consistent with our in silico results in Section 3.2.1.

The fraction of designs that passed the computational screen ranged from 0.14% for finotonlimab to 50.5% for tislelizumab (Figure 21). Despite this variation, median sequence identity to the parent across the three HCDRs combined was close to the requested 50% in all five families (51.7–52.0% among passing designs).

**Figure 21.**
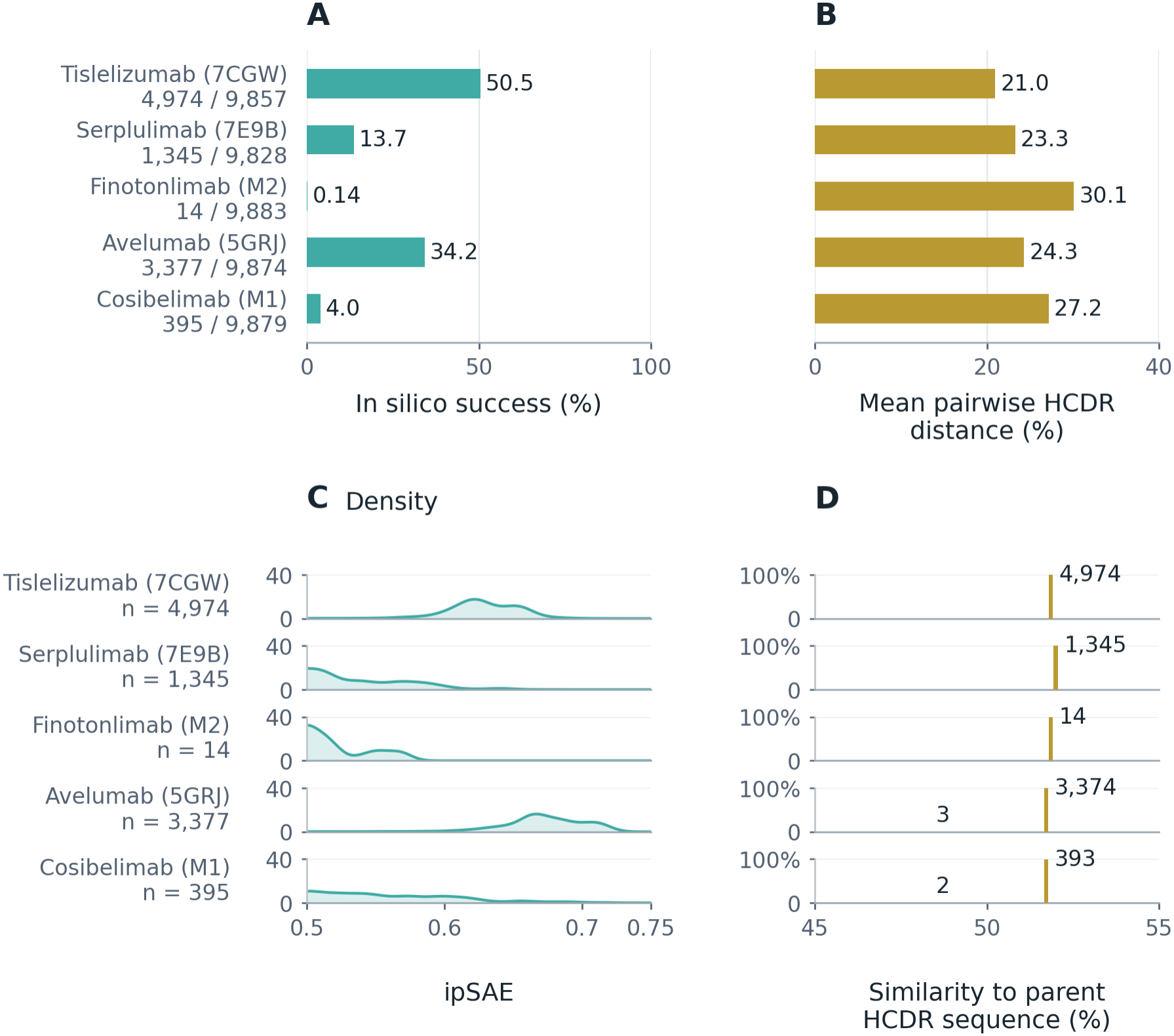
Computational selection of redesigned therapeutic antibodies. (A) Passing rates (passing/evaluable counts shown). (B) Within-context mean pairwise heavy-chain CDR (HCDR) sequence distance. (C) Density maps of ipSAE scores. (D) Parent HCDR sequence-identity frequencies, with counts labeled. C–D include all 10,105 passing records, including repeated sequences. Passing requires ipSAE *≥* 0.5, target-aligned binder RMSD < 4 Å and each HCDR RMSD < 2 Å. M1/M2 denote starting backbones.

#### Wet-Lab Results

In the single-dose BLI screen, 179 of 272 designs from five parental antibody families screened positive for PD-1 or PD-L1 binding (65.8%). For PD-L1, 83 of 92 avelumab designs (90.2%) bound, and 48 of 92 cosibelimab designs (52.2%) bound. For PD-1, the hit rates were 90.3% for tislelizumab (28/31), 31.5% for serplulimab (17/54), and 100% for finotonlimab (3/3). These results show that the model can redesign antibody sequences with high hit rates. They also provide evidence against simple memorization as the sole explanation for the model’s antibody inverse folding capabilities, as sequence redesign requires reasoning beyond memorization. Randomly substituting 50% of the residues in HCDRs is unlikely to preserve binding.

We performed multi-concentration BLI titrations for the top hits. Figure 22 shows BLI sensorgrams for six redesigns that exhibited conventional binding in both replicates. Position-level HCDR sequence variation for tislelizumab, serplulimab, finotonlimab, avelumab, and cosibelimab is provided in Appendix E.2 (Figures E.2A–E.2E).

**Figure 22.**
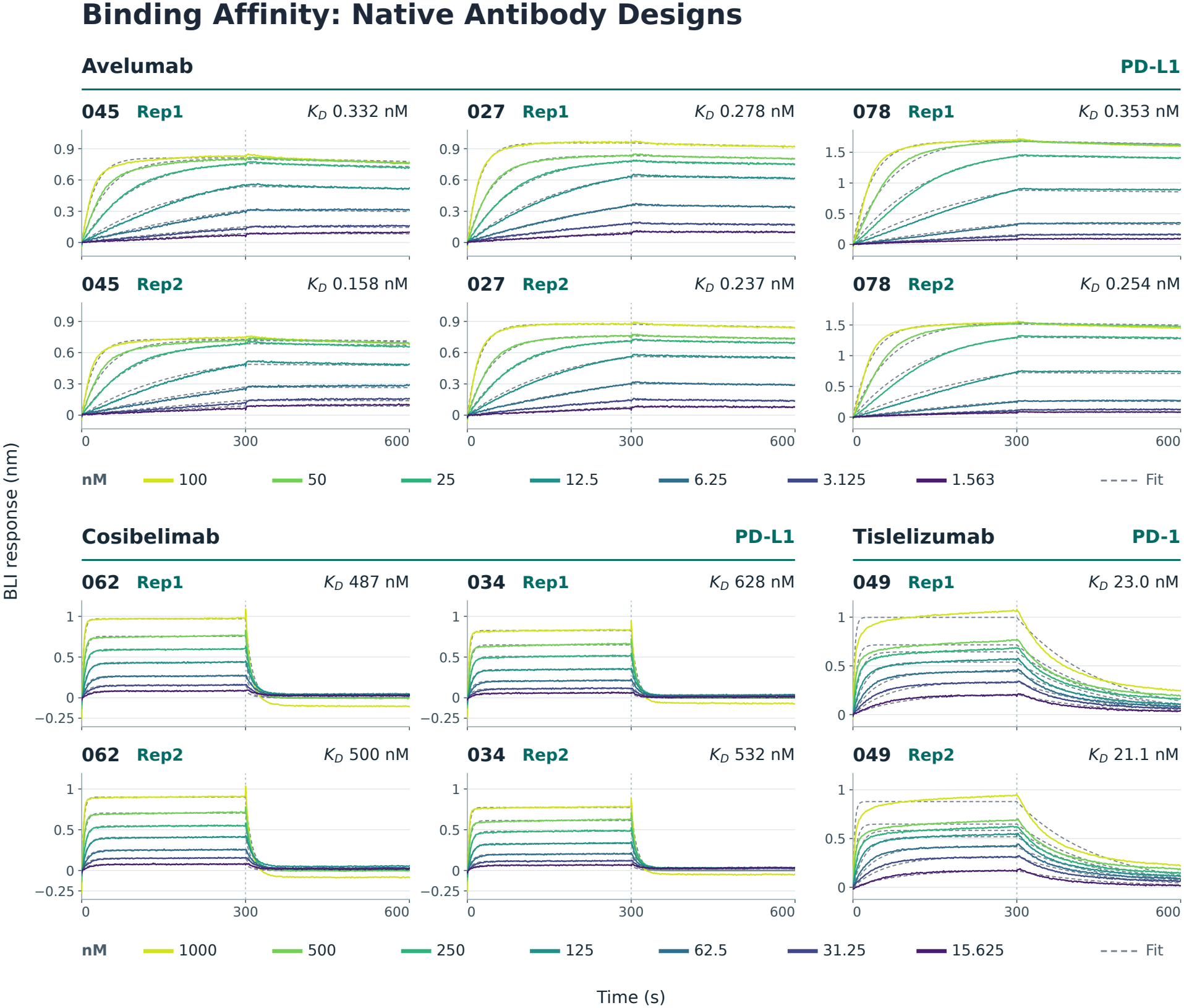
BLI sensorgrams for six antibody redesigns. Solid lines show measured BLI responses at the indicated antigen concentrations. Dashed lines show kinetic fits.

## 4 Capability Analysis: Structure Prediction

Protein structure prediction is a fundamental task in biology and drug discovery. The GPT-6 model family still struggles with end-to-end structure prediction, including monomer folding, although performance has improved drastically across model generations. On several related tasks across protein–protein docking, protein–ligand docking, side-chain packing, and local structure prediction, our models achieve performance comparable to that of state-of-the-art specialized models.

### 4.1 Monomer Folding

#### Dataset and Settings

The task is to predict the coordinates of protein backbone atoms (N, C*α*, C, and O) from an amino acid sequence. These backbone coordinates define the overall protein fold. We compared GPT in the standard setting with ESMFold2 (Candido et al. 2026).

Following Section 3.1, we use subsets of two datasets: experimentally determined structures from the RCSB Protein Data Bank (RCSB PDB; Berman et al. 2000) and predicted structures from the AlphaFold Protein Structure Database (AFDB; Varadi et al. 2022). For this evaluation, we exclude protein complexes and consider only monomeric protein structures.

#### Evaluations

We primarily use TM-score (Zhang and Skolnick 2004) and local Distance Difference Test (lDDT; Mariani et al. 2013) to evaluate the quality of predicted protein structures. Together, these metrics provide complementary assessments of global fold accuracy and local structural quality.

- **TM-score** (higher is better): Measures global structural similarity between the predicted and reference structures, with values ranging approximately from 0 to 1. A TM-score above 0.5 generally indicates that two structures share a similar overall fold (Xu and Zhang 2010), while scores above 0.8 indicate very high structural similarity.
- **lDDT** (higher is better): Measures the accuracy of local interatomic distances without requiring structural superposition. It captures how well the predicted structure preserves local geometric relationships relative to the reference structure.

#### 4.1.1 Internal Models Can Fold Nontrivial Protein Structures

At the highest evaluated budget, the internal model’s mean lDDT was 0.40 on RCSB PDB and 0.38 on AFDB. Mean TM-scores were 0.38 and 0.25, respectively. Both metrics remained well below the ESMFold2 references (Figure 23A–D).

**Figure 23.**
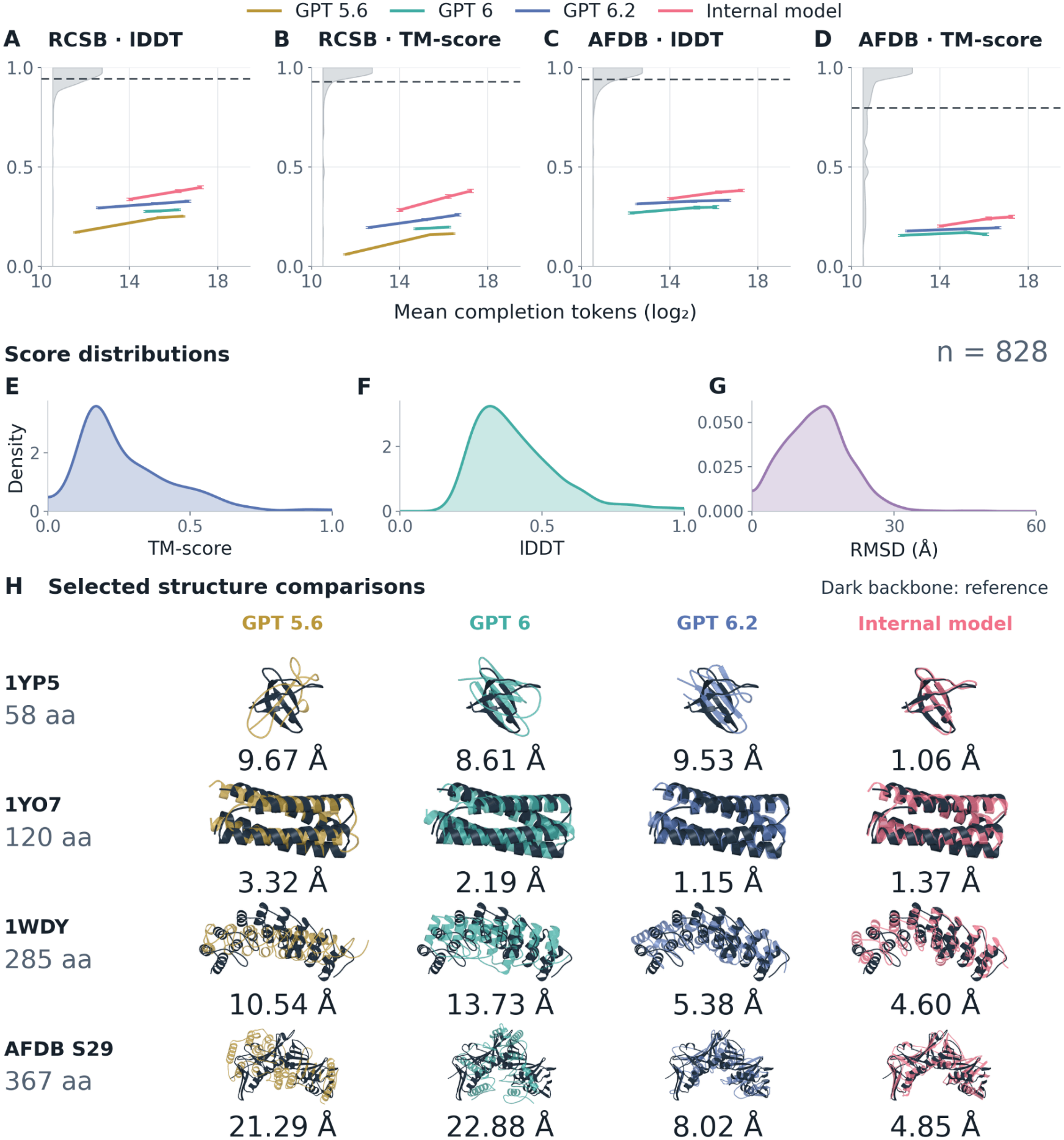
Monomer structure prediction across computational budgets and selected structures. (A–D) Backbone lDDT and globally C*α*-aligned TM-score for RCSB and AFDB tasks. Curves connect mean scores across model-specific budget settings; error bars indicate one standard error across completions. The x-axis is log_2_ of mean completion-token counts. Gray distributions show ESMFold2 predictions; dashed lines mark their mean scores: 0.943 for RCSB lDDT (A), 0.928 for RCSB TM-score (B), 0.941 for AFDB lDDT (C), and 0.796 for AFDB TM-score (D). (E–G) Normalized kernel-density estimates of TM-score, backbone lDDT, and backbone RMSD from a separate frozen snapshot of scored root samples. (H) Four illustrative cases span 58–367 residues and experimental RCSB or predicted AFDB references. Colored predictions overlay dark reference structures; labels give RMSD (Å) after global N/CA/C/O backbone alignment. Examples were selected from the existing gallery, are not a population sample, and use model-specific budgets. The companion gallery retains all 22 cases. For more samples, refer to Appendix Figure F.1.

In a separate set of scored predictions, some structures had both a backbone RMSD below 5.0 Å and a TM-score of at least 0.6. Figure 23E–G shows the score distributions, and Figure 23H illustrates four selected cases. Such successful predictions were rarely observed with earlier models.

#### 4.1.2 CDR Structure Prediction Performance Is High

Our internal models perform substantially better on local structure prediction tasks when part of the protein structure is provided. We evaluated structure prediction of each flexible loop of the antibody complementarity-determining regions (CDRs), given the antibody sequence and the surrounding framework structure.

At the highest evaluated budget, median backbone RMSD for the internal model ranged from 0.71 to 1.58 Å across five of the six CDRs and reached 2.46 Å for HCDR3 (Figure 24B). ESMFold2 had lower median RMSD on five of the six loops.

**Figure 24.**
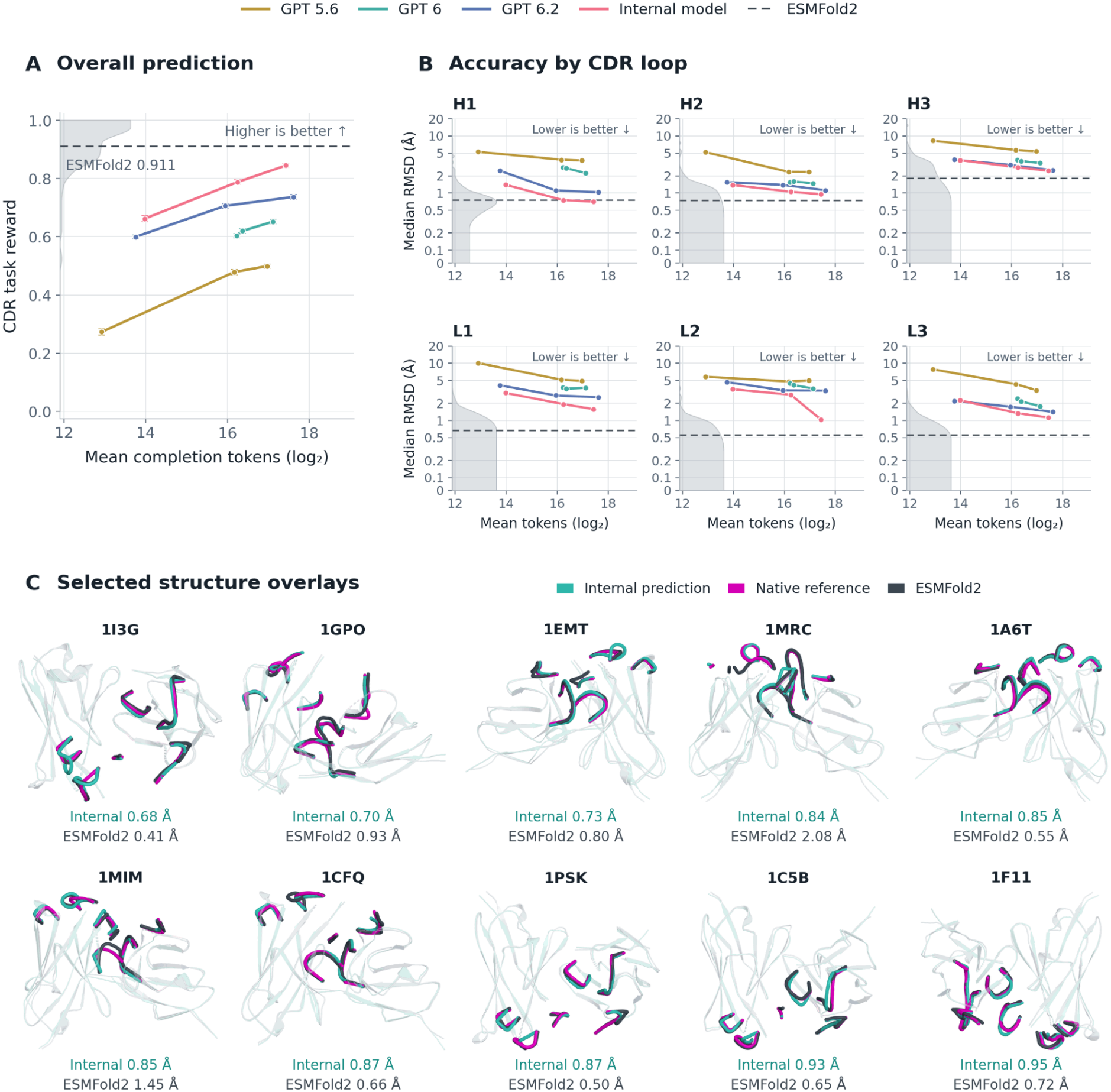
Antibody CDR structure prediction from sequence and framework coordinates: (A) overall task reward and (B) median backbone RMSD for each heavy- and light-chain CDR loop versus log_2_(mean completion tokens). Dashed lines and gray distributions show ESMFold2 references. (C) Selected overlays compare internal-model predictions (teal), native loops (magenta), and ESMFold2 (dark gray); labels give mean RMSD across all six CDRs after framework alignment.

### 4.2 Multimer Rigid-Body Docking (Including Antibody–Antigen Docking)

#### Dataset and Settings

We ask our models to predict the relative position and orientation of two proteins to reconstruct their native complex. We evaluated two variants of this task. In the first, models received all-atom structures, including both backbone and side-chain coordinates. In the more challenging second variant, models received only backbone coordinates.

We used multimeric protein structures from the RCSB Protein Data Bank (Berman et al. 2000) and an antibody-focused dataset from SAbDab (Dunbar et al. 2014). For each complex, we separated the interacting proteins and asked the models to recover their relative positions and orientations. Because the individual structures were extracted from experimentally determined complexes, they retain their bound (holo) conformations. The benchmark therefore approximates bound-state rigid-body docking and does not capture conformational changes between the unbound (apo) and bound states.

#### Evaluations

We use DockQ (Basu and Wallner 2016) as the primary evaluation metric. DockQ is a continuous metric ranging from 0 to 1 that measures the similarity between a predicted protein–protein complex and its experimentally determined reference structure. Higher DockQ scores indicate more accurate docking configurations. Following the standard DockQ classification, scores can be interpreted approximately as follows: (a) DockQ *≥* 0.23: acceptable docking quality, (b) DockQ *≥* 0.49: medium-quality docking, and (c) DockQ *≥* 0.80: high-quality docking, indicating near-native complex structures.

#### 4.2.1 Results

At the highest evaluated budget, the internal model achieved mean scores of 0.96 DockQ for antibody–antigen docking and 0.95 GlobalDockQ for multimer docking when side chains were supplied. With backbone coordinates alone, the corresponding means were 0.81 and 0.85 (Figure 25A–D). Both settings used chains in their bound conformations, so these scores measure how well the model reassembled a complex from known structures. This distinction also matters for specialized structure prediction models, where strong monomer folding performance does not necessarily translate into accurate multimer prediction because modeling protein–protein interactions poses additional challenges (Yin et al. 2022).

**Figure 25.**
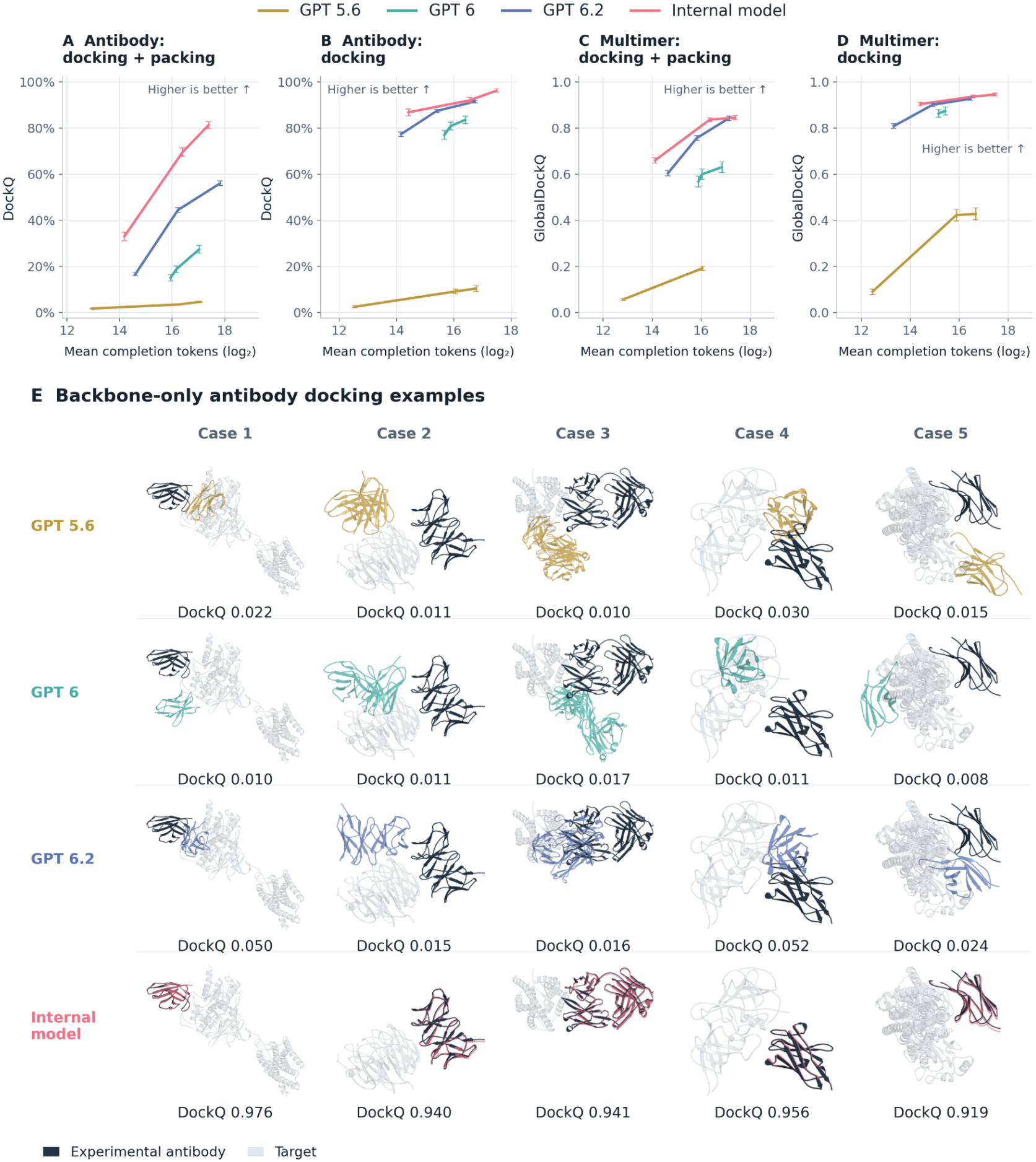
Protein–protein docking performance and representative antibody docking structures. (A–B) Mean DockQ for antibody–antigen docking with and without side-chain packing, respectively. (C–D) Mean GlobalDockQ (Mirabello and Wallner 2024) for multimer docking with and without side-chain packing, respectively. Lines connect mean scores at the evaluated inference budgets against log_2_ mean completion tokens; error bars show standard errors. Higher scores indicate better agreement with experimental complexes. (E) Five source-selected backbone-only antibody docking cases compared across all four models, with exact DockQ values shown to three decimals. Predicted antibodies use the model colors; experimental antibodies are dark blue-gray and targets are light gray. All four models within each case share the same camera, crop, and scale.

### 4.3 Blind Docking With Small Molecules

#### Dataset and Settings

The task is blind protein–ligand docking, where models must predict the binding pose of a small molecule given the protein structure and ligand SMILES only. A 3D structure is not provided for the ligand. For the protein, we consider two variants: (1) all-atom structures, including both backbone and side-chain coordinates, and (2) backbone-only structures, where side-chain coordinates are removed. The latter represents a more challenging setting, as models must infer the missing side-chain geometry while predicting the ligand binding pose. We compare GPT with DiffDock (Corso et al. 2023, 2024).

We evaluate performance on two established benchmarks: PoseBusters (Buttenschoen et al. 2024) and SCARPiNo (Scarpino et al. 2018). PoseBusters evaluates noncovalent protein–ligand docking, whereas SCARPiNo focuses on covalent docking, where ligands form covalent bonds with specific protein residues. Models must perform blind docking, a setting in which no binding pocket information or initial ligand coordinates are provided. For SCARPiNo, we additionally provide an explicit cysteine–ligand attachment pair, specifying the protein residue and ligand atom involved in covalent bond formation.

#### Evaluations

We use ligand RMSD as our primary evaluation metric. It measures the geometric difference between the predicted and experimentally determined ligand poses after aligning the corresponding receptor structures. Lower RMSD values indicate more accurate docking predictions.

#### 4.3.1 Results

With receptor side chains supplied, GPT-6, GPT-6.2 and the internal model each outperformed DiffDock-L on both PoseBusters and Scarpino at their highest evaluated budgets. All three had lower median ligand RMSDs and a higher fraction of poses within 2 Å of the reference (Figure 26A–B). The internal model had the lowest median RMSDs, 0.34 Å on PoseBusters and 0.43 Å on Scarpino, compared with 1.89 Å and 1.27 Å for DiffDock-L. Even without side-chain coordinates, the internal model predicted ligand poses from SMILES and the receptor backbone with median errors below 1 Å on both benchmarks (0.67 Å and 0.56 Å, respectively).

**Figure 26.**
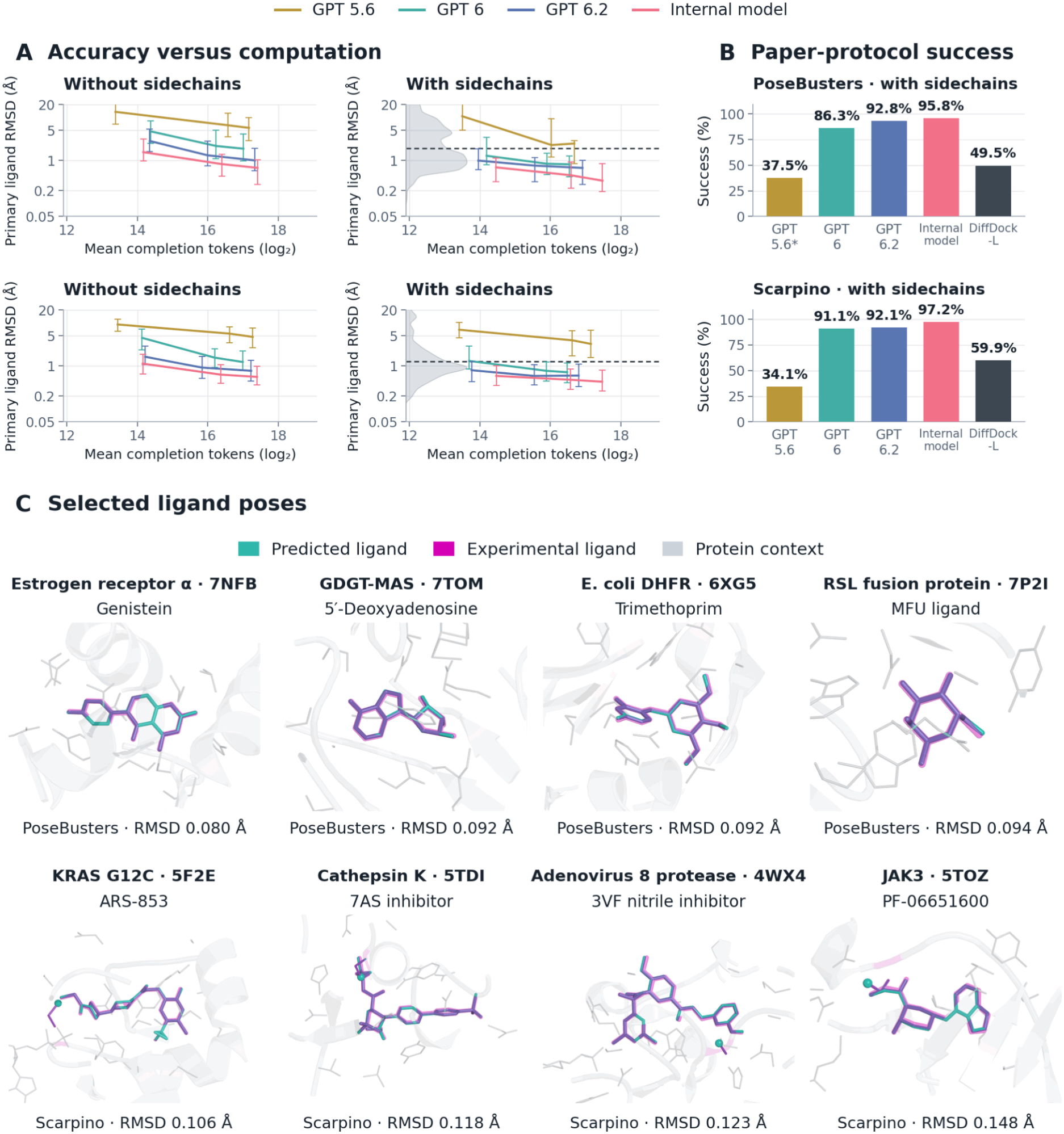
Blind docking with small molecules. (A) Primary ligand RMSD versus log_2_ mean completion-token count on PoseBusters (top row) and Scarpino (bottom row), without and with side chains; lines connect medians and error bars show interquartile ranges. Lower RMSD is better. Gray density profiles and dashed lines show the original DiffDock-L distributions and median RMSDs: 1.89 Å for PoseBusters with side chains (top middle) and 1.27 Å for Scarpino with side chains (bottom middle). (B) Paper-protocol success on PoseBusters and Scarpino with side chains at each model’s highest selected budget; success is paper-protocol ligand RMSD *≤* 2 Å. (C) Eight selected internal-model poses from PoseBusters (top row) and Scarpino (bottom row), with predicted ligands in teal, experimental ligands in magenta, and protein context in gray.

### 4.4 Side-Chain Packing

#### Dataset and Settings

In the side-chain packing task, models receive protein backbone structures and amino acid sequences and predict the corresponding side-chain atomic coordinates. We evaluate the models on several protein structures from the RCSB PDB (Berman et al. 2000). We compare their performance with that of FlowPacker (Lee and Kim 2025), a representative specialized deep learning model for side-chain packing.

#### Evaluations

We evaluate side-chain packing performance using the following metrics (Lee and Kim 2025):

- **Side-chain torsion angle MAE** (lower is better): The mean absolute angular error for the four side-chain dihedral angles (*χ*_1_, *χ*_2_, *χ*_3_, and *χ*_4_), measured in degrees. We calculate the minimum periodic angular difference between predicted and reference torsion angles. Lower values indicate better performance.
- **Side-chain torsion angle accuracy** (higher is better): The fraction of predicted side-chain dihedral angles (*χ*_1_, *χ*_2_, *χ*_3_, and *χ*_4_) that fall within a specified angular threshold of the reference values (commonly 20*^◦^*). Higher values indicate better performance.
- **Side-chain atom RMSD** (lower is better): The root-mean-square deviation between predicted and reference side-chain heavy-atom coordinates, calculated with the backbone fixed and accounting for chemically equivalent atoms where appropriate. Lower values indicate more accurate side-chain conformations.

#### 4.4.1 Results

At its highest evaluated budget, the internal model approached FlowPacker’s accuracy in side-chain packing, with the remaining gap concentrated in torsion angles (Figure 27). Median side-chain heavy-atom RMSD was nearly identical for the internal model and FlowPacker-4 (0.55 and 0.56 Å, respectively). The internal model had a higher mean absolute torsion-angle error (31.2*^◦^* versus 28.4*^◦^*) and lower accuracy within 20*^◦^* (67.5% versus 71.2%). These results suggest that the model captures many of the geometric constraints on side-chain placement.

**Figure 27.**
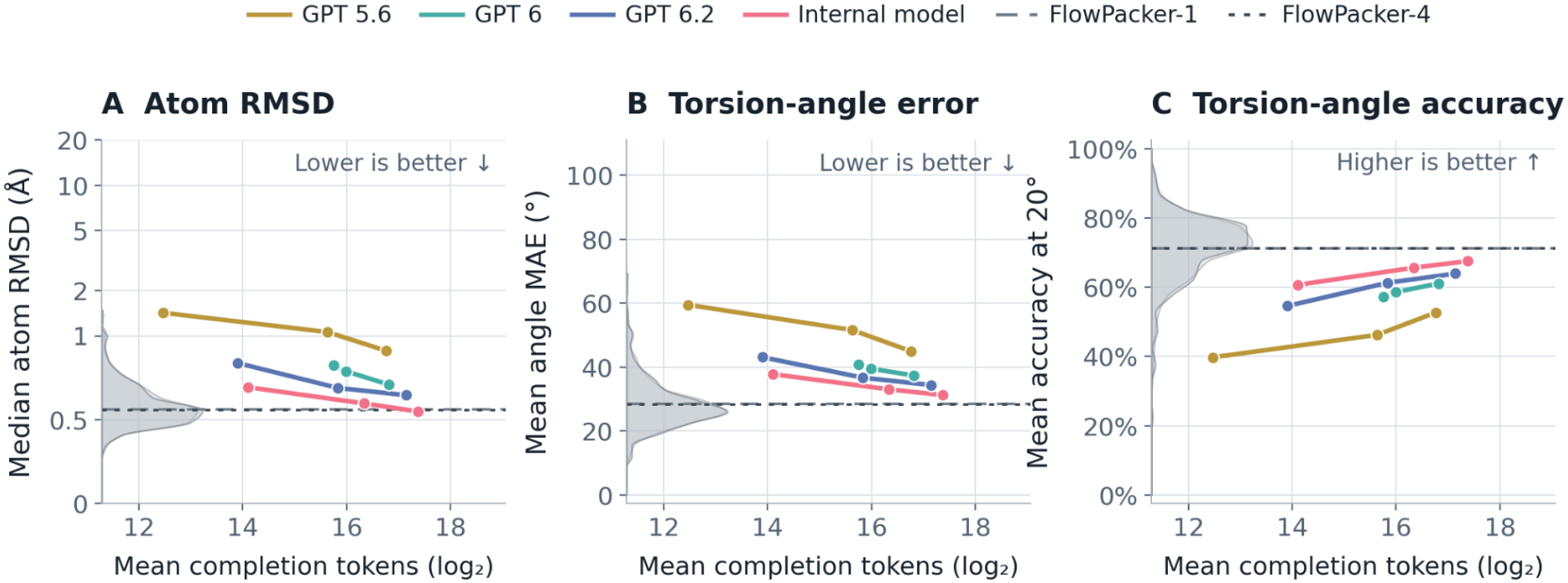
Side-chain packing accuracy versus log_2_(mean completion tokens). Panels show (A) median side-chain heavy-atom RMSD, (B) mean absolute torsion-angle error, and (C) mean torsion-angle accuracy within 20*^◦^*; lower errors and higher accuracy indicate better performance. Dashed lines and gray profiles show FlowPacker-1 and FlowPacker-4 references and score distributions; the RMSD axis is linear below 1 Å and logarithmic above.

## 5 Capability Analysis: Variant Effect Prediction

Variant effect prediction estimates how amino acid substitutions affect protein properties, such as stability, binding affinity, and biological function (Meier et al. 2021; Notin et al. 2023). Surprisingly, GPT-6.2 and our internal models demonstrate strong capabilities in variant effect prediction, outperforming a commonly used zero-shot baseline based on ESM2.

### Dataset and Settings

We use four evaluation datasets constructed from deep mutational scanning (DMS) and related high-throughput experimental measurements of protein sequence variants:

- **ProteinGym** (Notin et al. 2023): We use the DMS substitution component of ProteinGym, which groups assays into five broad categories: activity, binding, expression, organismal fitness, and stability.
- **Mega-Scale** (Tsuboyama et al. 2023): A dataset of thermodynamic folding stability across variants of small natural and de novo designed protein domains.
- **BindingGYM** (Lu et al. 2024): A curated collection of DMS assays measuring the effects of sequence variants on protein–protein interactions, including antibody–antigen, receptor–ligand, signaling protein, and protein–peptide interactions. Systems in our evaluation include 4D5–HER2, ACE2–SARS-CoV-2 RBD, KRAS with signaling partners, and BH3 peptides with Bcl-xL or Mcl-1.
- **AlphaBio** (A-Alpha Bio 2025; Agarwal et al. 2025; Younger et al. 2017): A collection of experiments estimating protein–protein binding affinity using AlphaSeq, a yeast mating assay. Our evaluation uses variants of VHH72, PP489, pembrolizumab-scFv, and trastuzumab-scFv tested against fixed protein partners, including coronavirus receptor-binding domains, TIGIT, PD-1, and HER2.

Note that these datasets are not necessarily mutually exclusive. For example, ProteinGym includes data from the Tsuboyama Mega-Scale dataset (Notin et al. 2023).

We formulate variant effect prediction as a ranking task, following Arora et al. (2026). Models rank 50 protein variants by their predicted values for the experimentally measured property. In this benchmark, unlike in the evaluations in other sections, we do not allow GPT models to use coding tools. For each task, we provide the wild-type sequence, the 50 variant sequences, and basic context, including the assay type and the property being measured. For simplicity, we restrict the evaluation to substitution variants, excluding insertions and deletions. As a baseline, we compare against ESM2-650M (Lin et al. 2023; Notin et al. 2023), a widely used protein language model for zero-shot variant effect prediction. Specifically, we use ESM2’s sequence likelihood-based scores to rank variants, following standard zero-shot variant effect prediction approaches (Meier et al. 2021).

### Evaluations

We use Spearman’s rank correlation coefficient between the predicted rankings and the ground-truth experimental rankings as our primary evaluation metric.

### 5.1 Results

GPT-6.2 and our internal models achieve substantially higher Spearman correlations than the zero-shot ESM2 baseline across the evaluated datasets (Figure 28). This trend holds across several assay categories in ProteinGym and for most protein targets in BindingGYM.

**Figure 28.**
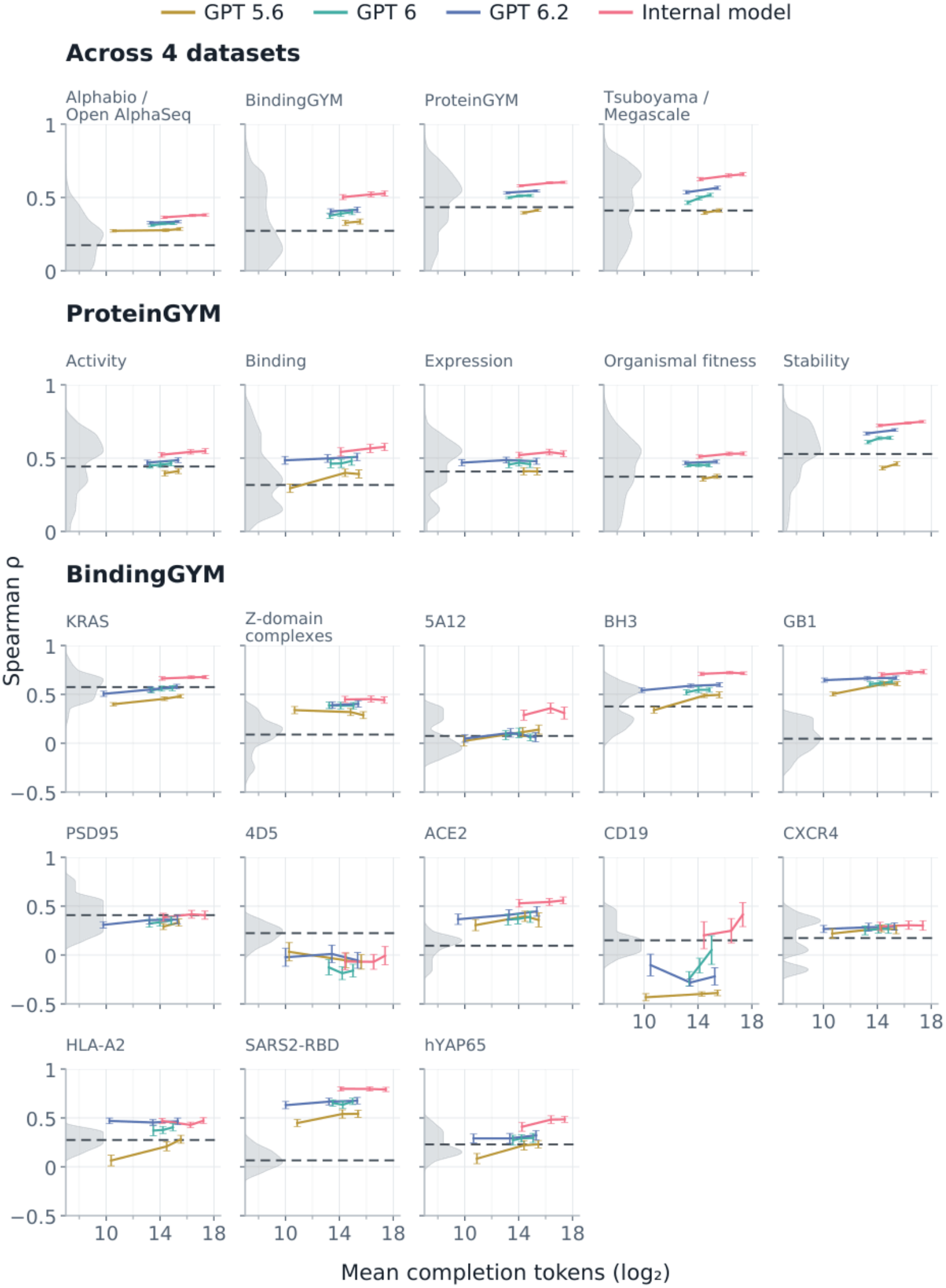
Variant-effect prediction measured by Spearman correlation between predicted and experimental variant rankings versus log_2_(mean completion tokens). Results are shown across four datasets, by ProteinGym assay category, and by BindingGYM target category. Points show means *±*1 standard error; dashed lines and gray distributions show ESM2 means and score distributions, with higher correlations indicating better ranking performance.

Our models may have encountered related protein sequences or experimental measurements during training, so their predictions may not meet the same zero-shot criteria as the ESM2 baseline. Nevertheless, the consistently strong performance across datasets and assay types suggests that GPT models have learned patterns relevant to protein sequence–function relationships.

## 6 How Does GPT Address Problems in Protein Biology?

Across the examples in Appendix G, the models often proposed a candidate, checked it with calculations they implemented in code, and revised it when the checks exposed a problem. The examples below show what guided those decisions in each task.

### 6.1 Structure Design

Across minibinder design, motif scaffolding, and topology-conditioned backbone design, the models translated structural requirements into explicit geometric plans and used custom code to construct and refine candidate backbones. Geometric and chemical checks guided candidate selection and local repairs, with temporary models of side chains or cofactors sometimes used to assess packing and proposed interactions. This iterative process allowed the models to revise both their candidate structures and the assumptions guiding their construction.

#### 6.1.1 Minibinder Design

Models commonly approached binder design through three stages: identifying a suitable arrangement at the target surface, constructing and comparing candidate scaffolds, and refining the selected structure. See Appendix G.1.1 for details. They began by inspecting the specified target patch and defining a local coordinate frame for binder placement. In one IL-7R*α* trajectory, surface inspection supported the model’s hypothesis that a recognition helix could pack along a hydrophobic ridge near Tyr159, motivating tests of helix caps that controlled how the backbone turned away from this interface.

Once an arrangement had been proposed, the models built helices and *β*-hairpins from peptide bond lengths, bond angles, and backbone torsions, then joined these elements with short connectors. For some PD-L1 examples, the model searched a loop library for connectors that matched both the positions and orientations of adjacent helix endpoints. Local tests helped refine these construction rules: in some VEGF-A examples, an initial turn test accepted no fragments, but a repeated test returned accepted alternatives after the model revised both the acceptor offset and backbone torsions. The resulting scaffolds were compared using custom criteria for target contacts, steric overlap, internal packing, torsional strain, and polar interactions.

The final stage combined sequence choices with structural refinement. In several trajectories, the models alternated between amino acid and side-chain conformation choices and continuous coordinate adjustments (even though they were not explicitly asked to construct side chains), allowing sequence and structure to accommodate one another. In some VEGF-A examples, the model rejected a Gln62 option despite a 2.90 Å target contact because it judged the side-chain angle strained, and returned to a Lys62 candidate. For TrkA, it selected candidate 34 over a lower-scoring alternative based on its stated helix/core preference, then reduced a custom steric-overlap diagnostic from 0.337 to 0.101 Å through local refinement. Before submission, the models checked peptide continuity, preservation of the supplied target, and interface contacts, completing a process in which structural hypotheses were repeatedly tested and revised through geometric and chemical calculations.

#### 6.1.2 Motif Scaffolding

The model builds a complete protein backbone by choosing a supporting fold, connecting the supplied fragments, and refining the surrounding geometry and packing. See Appendix G.1.2 for the details. The motif coordinates act as fixed anchors; some residue identities are also fixed, while other positions remain designable. The model examines sequence patterns, backbone angles, and side-chain positions to decide whether helices, sheets, or a mixture can support the motif. For example, the four helical fragments in 1BCF (Frolow et al. 1994) guide construction of a compact helical bundle.

The model then searches for an order and length for the connecting segments that will join every fragment within the required total chain length. In 1BCF, this search selects the fragment order D–C–A–B and connects turns of 3, 5, and 3 residues, producing a 125-residue chain. Custom numerical code places backbone atoms using bond lengths, angles, and rotations, then refines candidate chains by penalizing atomic overlaps and distorted peptide geometry. Local checks prompt further repairs, such as bringing two computed copies of a junction into agreement or correcting an atom index in a geometric calculation.

Although the model was not explicitly asked to construct side chains, it uses temporary side-chain models to test whether the scaffold leaves room for packing and can accommodate proposed polar or sulfur contacts. In 5WN9 (Fedechkin et al. 2018), the model fits a new cysteine side chain toward a fixed cysteine using an S–S distance target of 2.038 Å, then includes the fitted atoms in the saved structure. Before submission, it verifies residue count, chain continuity, required atoms, and exact preservation of the supplied motif coordinates. Later sequence design and refolding assess backbone and motif recovery; biological function remains untested.

#### 6.1.3 Topology-Conditioned Backbone Design

In general, the model turned a structural classification and a requested chain length into a protein backbone through a sequence of planning, coordinate construction, numerical search, and geometric checks. See Appendix G.1.3 for details. It began by interpreting the CATH label as a possible arrangement of helices and *β*-strands, then decided their order along the chain and how they should pack together. For example, the YaeB-like design used a five-stranded *β*-sheet with two helices, while the ubiquitin-like design used a *β*-sheet wrapped around a helix. These fold interpretations provided working hypotheses that narrowed the structures the model needed to explore.

The model then wrote code to turn its plan into three-dimensional coordinates using bond lengths, bond angles, and backbone torsion angles, which control how the chain bends and twists. It constructed helices and strands, positioned them relative to one another, and generated or searched for loops that could connect them. The planned arrangement also became a set of numerical constraints: in the ubiquitin-like example, the model specified which strands should pair and which backbone atoms should form hydrogen bonds. In the Gal4-like example, it introduced temporary zinc and sulfur positions to guide the geometry, then omitted these temporary atoms from the submitted backbone. It searched alternative conformations using scores that balanced the intended contacts against atomic overlap, unfavorable local geometry, and packing.

As a final step, the model inspected the candidates using concrete measurements, including interatomic distances, torsion angles, and contact counts, and used these checks to identify local problems. In the Gal4-like example, short sulfur contacts raised a steric concern, leading the model to change a helix boundary and a cysteine orientation before checking the metal-site geometry again. The final choice could combine numerical ranking with inspection of the resulting structure, including tradeoffs between competing geometric objectives. Finally, the model wrote the selected backbone to a PDB file and checked properties such as residue count, required backbone atoms, chain continuity, and file formatting.

### 6.2 Sequence Design

Across protein and antibody inverse folding, the models combined prior sequence knowledge with calculations tailored to the supplied backbone. Candidate residues and motifs were evaluated through checks of local geometry, side-chain packing, and chemical interactions, which could prompt revisions to initial choices. The final sequences reflected a balance between sequence-based expectations and structural scores, including cases where the two favored different residues.

#### 6.2.1 Inverse Folding

The model generates amino-acid sequences from supplied protein backbones by combining protein-family hypotheses, candidate sequence fragments, and structural calculations. For details, see Appendix G.2.1.

The process begins by examining features such as helix and strand arrangement, chain similarity, and local backbone geometry. These observations can suggest a protein family or fold, which the model uses to enter a candidate sequence, select a sequence prefix, or propose characteristic residues at particular sites. The proposal is then made compatible with the input: candidate sequences are cropped or aligned to the backbone length, separate blocks are joined, and selected residue identities are fixed or given higher preference. For example, some data points combine a stored sequence prefix with a separately constructed tail, while others impose candidate cysteine pairs or metal-coordinating residues as starting assumptions.

The model then evaluates or refines these choices using calculations of side-chain packing, hydrogen bonding, solvation, residue contacts, or local geometric fit. In several examples, it averages residue preferences from multiple calculations and selects the highest-scoring amino acid at each position; in others, most letters come from an entered template and the calculations assess only selected sites. Final sequences are assembled through explicit operations such as joining blocks, removing terminal residues, copying a shared sequence across chains, or replacing individual letters. These checks support the construction of a candidate, while protein-family assignments and imposed motifs remain hypotheses; the final evaluation separately measures exact agreement with the native sequence.

#### 6.2.2 Inverse Folding With Antibodies

Examples of how the model chose residues for masked antibody loops appear in Appendix G.2.2. It first used the visible antibody framework and familiar sequence motifs to suggest initial candidates, then examined the backbone geometry to narrow the choices at individual positions. For example, in 1DL7 (Brown et al. 2000), adding a trial side-chain carbon at heavy chain position 53 produced a clash with the backbone, supporting glycine, which lacks that carbon. Geometric checks and motif preferences guided further substitutions, changing the second heavy chain loop from WAGGS to WGDGS and finally WGDGN.

To compare candidates, the model wrote custom code that sampled side-chain orientations and scored their packing and contacts with nearby atoms. In 3S35 (Franklin et al. 2011), it fitted a scoring function using visible residues, checked its predictions at positions excluded from fitting, and repaired a memory error in the code linking Python and C before rerunning the search. Some calculations also accounted for interactions between candidate choices: in 4ZD3 (Chen et al. 2015), the model repeatedly updated candidate weights based on compatibility between neighboring positions, so a choice at one position could change the ranking at another. The structural environment supplied further evidence; in 5E08 (Shao et al. 2016), for example, the model evaluated contacts between proposed side chains and water molecules or RNA phosphates already present in the structure.

These calculations could prompt the model to reconsider an earlier assumption, while sequence motifs continued to influence the final choice. In 5T1D (Sathiyamoorthy et al. 2016), a clash led the model to remove a restriction that allowed only proline at one position, reopening the search to other amino acids. It ultimately selected methionine based on a motif preference, despite tyrosine having the better local score. This example illustrates how the final sequence could reflect both structural calculations and sequence-based expectations, including cases where the two favored different residues.

### 6.3 Structure Prediction

Across structure prediction and docking, the models used sequence patterns, biological context, and geometric constraints to narrow the search for plausible structures. They then generated and compared candidates with custom code, using local chemistry and agreement among candidates to guide refinement. The available constraints shaped this process: fixed antibody frameworks and supplied docking partners restricted the search, whereas monomer prediction required the models to propose a global fold from sequence.

#### 6.3.1 Monomer Structure Prediction

The model used sequence clues to infer the overall fold in the examples in Appendix G.3.1. It first used repeated sequences, recognizable motifs, and recalled features of protein families to decide how helices and sheets might be arranged. In 6I3B (Mylemans et al. 2020), six identical repeats of 42 residues suggested a sixfold structure, so the model built one unit and copied it using 60*^◦^* rotations. In 1WDY (Tanaka et al. 2004), an ankyrin repeat hypothesis organized the chain into eight units, each containing a pair of helices. For the elongated 3TIP structure (Gruszka et al. 2012), the model built overlapping fragments, rotated and translated them until their shared regions matched, and used guide points along the long axis to keep the assembled chain extended.

The model then expressed its structural plan as numerical rules that custom code could evaluate, including preferred backbone angles, strand pairings, hydrogen-bond distances, and penalties for overlapping atoms. Several examples favored backbone N–O distances near 3 Å to support hydrogen bonds between strands. In 2WJH (Köster et al. 2009), the model used assumed contacts with a nucleotide and magnesium to bring distant parts of the sequence into one pocket: it targeted 2.98 Å between Lys16 and a phosphate oxygen, 2.12 Å between Ser17 and magnesium, and 2.89 and 2.92 Å for two Asp119–guanine contacts. Its search code generated alternatives by rotating backbone bonds, shifting which residues paired across strands, and recombining previously built fragments; the 2WJH example ran 12 searches of 562 trials before ranking candidates.

Finally, the model used agreement among candidates to guide refinement, applying stronger restraints to consistent core regions and weaker restraints to variable loops. It also inspected local geometry when choosing among candidates: in 1G2B (Berisio et al. 2001), it selected a less strained loop around proline 20 despite that candidate having a less favorable internal score. In 4Y0A (Sutton et al. 2015), it added a preference for an Arg143 contact that overrode the earlier score advantage of an Arg137 alternative. Before submission, the model checked that the chain remained connected, identified unusually close atomic contacts, adjusted local geometry, and wrote the complete N, C*α*, C, and O backbone for comparison with the withheld reference structure.

#### 6.3.2 CDR Structure Prediction

Examples of CDR structure prediction appear in Appendix G.3.2. The fixed framework supplied the central constraint: each missing loop had to connect two existing chain ends. Using the framework PDB and Chothia numbering (Chothia and Lesk 1987), the model located each gap and used its flanking N, C*α*, and C atoms to define the required endpoint positions and chain directions. Within these constraints, it sampled backbone angles (*ϕ* and *ψ*) according to residue type; in 1GPO (Schiweck and Skerra 1997), it also specified a cis peptide preference before L3 Pro95 (*ω* = 0*^◦^*).

Candidate construction was guided by both geometric compatibility and chemical scoring. Some searches grew shorter fragments from both ends, matched their positions and orientations at an internal junction, and adjusted backbone rotations to reduce closure error. In 1CIC (Bentley et al. 1990), the H3 generator was configured for 120,000 draws and 7,200 entries for refinement, while the execution log directly reported 3,798 retained candidates. For detailed scoring, the model temporarily constructed side chains and assessed atomic crowding, packing, hydrogen-bond geometry, charge interactions, and geometric estimates of water access. In 1MIM (Mikol 1996), for example, 86 probe directions at radii of 2.95 and 3.24 Å from polar atoms were used to estimate access to water.

Candidate selection and refinement combined numerical scores with structural judgment and explicit checks of the resulting geometry. Random score perturbations encouraged exploration, and diversity filters retained different loop shapes; clustering or weighted coordinate averages then summarized agreement among candidates. In 2C1O (Parkkinen et al. 2006), the model favored a proposed Asn–Gly turn with Gly30D at *ϕ ≈* +90*^◦^*, even though that candidate had a worse internal score. Selected loops were refined individually or jointly, with additional distance penalties targeting close contacts and poor connections to the framework. In 1PSK (Pichla et al. 1997), reoptimization after several score changes, including backbone/C*β* repulsion, increased the Asn52 N–Gly56 O separation from 2.62 to 2.87 Å. In examples with explicit final validation, the model checked the written backbone PDB for residue identities, framework preservation, C–N distances between consecutive residues, and unusually short nonadjacent contacts.

#### 6.3.3 Protein Docking

The model assembled protein complexes from separate backbone structures by solving a sequence of smaller problems. See Appendix G.3.3 for the details. It first proposed which surfaces should meet, then rotated and translated each chain without changing its backbone, rebuilt missing side chains, and checked the resulting geometry.

Across these examples, biological hypotheses and geometric constraints narrowed the docking search to a manageable set of candidate poses. In the 1BGS example, a barnase–barstar hypothesis (Guillet et al. 1993) focused the search on complementary charged patches, with basic Arg/Lys residues facing acidic Asp/Glu residues. A coarse search used 980 starts, followed by ranking 68 detailed poses. In the 4Y0Y example (Ye et al. 2015), the model used a trypsin–inhibitor hypothesis and aimed Lys15 toward an acidic pocket and its carbonyl oxygen toward the oxyanion hole, a region that stabilizes negative charge. Symmetry simplified the geometry: the 2DWS trimer example (Jacobson et al. 2007) fixed a 120*^◦^* rotation and optimized two translations, while the 6REX membrane example (Kovalev et al. 2019) used the ends of seven proposed helices to define a membrane frame before adjusting the axis and tilt of a fivefold assembly. Depending on the example, candidate placements were compared by matching protein shapes on grids or by repeated local optimization, with attractive contact terms and penalties for atomic overlap.

After selecting promising placements, the model sampled rotamers (i.e., common conformations of side chains) and relaxed local geometry using terms for atomic overlap, charge, solvation, and hydrogen bonding. Some examples also added configured disulfide targets or virtual metal and cofactor sites to represent hypothesized chemistry. Chemical inspection could override a small score advantage: in an intermediate comparison from 6REX, the model favored a Ser70 orientation (PDB Ser68) with a slightly worse custom score because it reduced oxygen crowding. The 2WYT example, guided by a SOD1 hypothesis (Antonyuk et al. 2010), compared nearly tied Ile113 packing states, while the 4FP5 example, guided by a toxin pentamer hypothesis (Cody et al. 2012), found that different objectives favored different copy orders.

#### 6.3.4 Blind Docking

In blind docking, clues about the binding site and ligand chemistry helped the model decide which poses to test. For details, see Appendix G.3.4.

The initial clues differed across examples: the Ala80 kinase hinge guided placement in 6ZCY (Read 2020), magnesium ions and the ANP cofactor provided geometric targets in 7UY4 (Reeve et al. 2022), and supplied cysteine attachment sites constrained the covalent examples 5MAJ (Giroud et al. 2017) and 5F2E (Patricelli et al. 2016). The model then wrote scripts to search ligand positions and orientations, rotate flexible bonds, and test protonation or tautomer states, using RDKit (RDKit n.d.)^2^ to generate ligand shapes and MMFF (Merck Molecular Force Field; Halgren 1996) molecular mechanics to reduce internal strain. Custom scoring terms favored hydrogen bonds, metal coordination, and plausible covalent geometry while penalizing overlapping atoms and strained bonds. The model compared competing solutions, including 7BJJ (Williamson et al. 2021) tautomers with the ring hydrogen on N6 or N7 and average structures representing distinct groups of sampled poses in 7UY4.

Refinement incorporated information from multiple candidates: in 7BJJ, the model rebuilt side chains and used a target combining 79% of the ensemble mean with 21% of the leading docking pose. It also addressed specific defects, for example, increasing the separation between Glu190 OE2 and water W3 from 2.18 to 2.44 Å to relieve a crowded contact in 5MAJ. In 5F2E, it flagged an amide nitrogen displaced from its expected plane in a charged result from hybrid quantum/classical refinement; the submitted pose came from a separate neutral branch.

## 7 Conclusion — Towards Programmable Molecular Design

The GPT-6 model series demonstrates strong intrinsic capabilities in protein biology, with a notable exception in end-to-end structure prediction. Our protein design campaigns still rely on specialized structure prediction models, particularly for filtering candidates. We also acknowledge the decades of experimental work and data curation that produced the biological datasets underpinning this research, including protein structure data.

While lab testing remains a critical part of protein design, the intrinsic capabilities demonstrated here provide a hint of a future where powerful models can shorten each round of design by providing more control and flexibility, and simultaneously reduce the total number of design-make-test cycles by increasing the probability of success.

Our north star is to improve human outcomes by advancing models for programmable drug design. Achieving this goal will require substantial additional progress. Most of our campaigns have focused on binding. Our next priority is to optimize functional activity and potency in relevant cellular and in vivo systems. Depending on the intended mechanism, this may involve receptor blockade, immune effector activity, or internalization. We must also optimize developability and specificity while assessing and reducing immunogenicity risk. These goals will require creative experimental designs and rigorous data collection. Finally, we aim to tackle challenging targets and expand beyond VHHs and scFvs to include further modalities such as enzymes, hormones, cytokines, multispecific antibodies, and macrocycles.

## Acknowledgements

We gratefully acknowledge Laurance Fauconnet, Jyoti Sheldon, Shrikala Kashyap, Chris Butcher, Amelia Liu, Yunyun Wang, Feitong Yang, Daniel Wolf, Maxine Mackintosh, Chris Hayduk, Ashoka Rajendra, David Yang, Ahmed El-Kishky, Edmund Wong, Tongzhou Wang, and the entire team at OpenAI for their support throughout this project. We also thank Ido Calman, Zeynep Onder, and Hamed Shaykhalishahi at Onava for their contributions to our protein design campaign.

## Footnotes

2 RDKit is included as a minimal coding tool.

## Appendix

## A Details of Figure 2

This section describes the task and evaluation metric for each panel of Figure 2, along with the specialized-model reference where shown.

**A. Highest-budget comparison across 14 tasks.** The radar groups tasks by category. Experimental-backbone and AlphaFold-backbone inverse folding differ in the source of the input structures. For antibody inverse folding, the radar reports success defined as mean applicable CDR RMSD < 2 Å, and panel H reports scaled round-trip RMSD. For protein-target minibinder design, the radar reports selected global ipTM, and panel C reports selected target-group minimum ipSAE.
**B. Motif scaffolding.** Performance is measured using an equal-weight composite of scaled motif RMSD and scaled C*α* self-consistency RMSD. The specialized-model reference is RFdiffusion.
**C. Minibinder design against protein targets.** Performance is measured using selected target-group minimum ipSAE. The specialized-model reference is RFdiffusion.
**D. Topology-conditioned backbone generation.** Performance is measured using an equal-weight composite of CATH hierarchy agreement and scaled round-trip quality. The specialized-model reference is Proteina.
**E. Minibinder design against DNA, RNA and small molecules.** Performance is measured using selected global ipTM. The specialized-model reference is RFdiffusion3.
**F. Inverse folding from experimental backbones.** Performance is measured using scaled round-trip RMSD. The specialized-model reference is ProteinMPNN.
**G. Inverse folding from AlphaFold-predicted backbones.** Performance is measured using scaled round-trip RMSD. The specialized-model reference is ProteinMPNN.
**H. Antibody inverse folding.** Performance is measured using scaled round-trip RMSD. The specialized-model reference is AbMPNN.
**I. Monomer structure prediction on experimental structures (RCSB).** Performance is measured using an equal-weight composite of masked backbone lDDT and globally aligned C*α* TM-score. The specialized-model reference is ESMFold2.
**J. Monomer structure prediction on AlphaFold structures (AFDB).** Performance is measured using an equal-weight composite of masked backbone lDDT and globally aligned C*α* TM-score. The specialized-model reference is ESMFold2.
**K. Antibody CDR structure prediction.** Performance is measured using mean loop quality. The specialized-model reference is ESMFold2.
**L. Side-chain packing.** Performance is measured using scaled atom RMSD. The specialized-model reference is FlowPacker-4.
**M. Multimer docking and packing.** Performance is measured using GlobalDockQ.
**N. Antibody–antigen docking and packing.** Performance is measured using grouped antibody–antigen DockQ.
**O. Blind small-molecule docking on PoseBusters.** Performance is measured using scaled ligand RMSD. The specialized-model reference is DiffDock-L.
**P. Blind small-molecule docking on SCARPiNo.** Performance is measured using scaled ligand RMSD. The specialized-model reference is DiffDock-L.
**Q. Open AlphaSeq: protein binding strength.** Performance is measured using Spearman rank correlation with lab measurements. The specialized-model reference is ESM2.
**R. BindingGYM: effects of sequence changes on protein interactions.** Performance is measured using Spearman rank correlation with lab measurements. The specialized-model reference is ESM2.
**S. ProteinGym: activity, binding, stability and other protein traits.** Performance is measured using Spearman rank correlation with lab measurements. The specialized-model reference is ESM2.
**T. Mega-Scale (Tsuboyama): folding stability at room temperature.** Performance is measured using Spearman rank correlation with lab measurements. This is not a heat-resistance assay. The specialized-model reference is ESM2.

## B Methods

### B.1 Models and Evaluation Settings

We evaluated GPT-5.6, GPT-6, GPT-6.2 and internal models. In the standard setting for Sections 2–4, GPT could write and run code but could not call pretrained protein models or browse the internet. Where indicated, we used specialized models after submission to assign sequences to generated backbones, predict structures or score designs. The experimental campaigns used a pre-release version of GPT-6.2.

For comparisons across inference budgets, we report the mean number of completion tokens generated per task at each setting. Comparisons at the highest budget use the highest setting evaluated for each model and task. Appendix A gives the task scores and specialized-model references used in the overview.

### B.2 Benchmarks and Scoring

Protein inverse folding and monomer folding used experimental structures from the RCSB Protein Data Bank (PDB, Berman et al. 2000) and predicted structures from the AlphaFold Database (AFDB, Varadi et al. 2022). SAbDab (Dunbar et al. 2014) supplied antibody structures for the inverse folding and docking benchmarks.

Sequence recovery is the fraction of evaluated positions that match the reference sequence. To measure structural self-consistency, we refolded sequences with ESMFold2 (Candido et al. 2026) and compared the predicted and reference backbones. For protein inverse folding, we also report TM-score (Zhang and Skolnick 2004).

For backbone generation, we evaluated sequences assigned after submission by SolubleMPNN (Goverde et al. 2024), LigandMPNN (Dauparas et al. 2025) or ProteinMPNN (Dauparas et al. 2022). A backbone passed if any one refold met all the criteria in the table, except in Figure 5A, where we scored only the selected refold.

For MotifBench, we pooled successes across motifs and divided by the number of evaluable scaffolds. For the internal model, a scaffold was evaluable if any refold passed or all eight had complete scores.

For each refold, we calculated two root-mean-square deviations (RMSDs) after separate least-squares alignments. Motif RMSD compares the N, C*α* and C atoms of the refolded motif with those of the supplied motif. Scaffold self-consistency RMSD (scRMSD) compares all C*α* atoms of the refolded scaffold with those of the submitted backbone. To select the example structures in Figure 8D, we applied the same cutoffs using N, C*α*, C and O atoms for both comparisons.

For Figures 3A and 5A, we divided the number of successful backbones by the number of eligible trials for each model and target. In Figure 3A, we weighted directional target-to-binder ipTM by target segment length. Figure 3B reports global ipTM for the selected refold. For protein targets, we measured binder C*α* RMSD after aligning the targets and binder backbone RMSD over N, C*α*, C and O after aligning the binders.

We also computed ipSAE (Dunbrack 2025) for protein targets. The criteria below follow Pacesa et al. (2025) for protein minibinders and Campbell et al. (2024) for protein inverse folding. Appendix B.3 describes selection for experimental testing.

| **Benchmark** | **Unit of evaluation** | **Computational success criteria** |
|---|---|---|
| Protein minibinders | Backbone, eight SolubleMPNN sequences | Target-aligned RMSD < 5 Å, binder-only RMSD < 3 Å and directional target-to-binder ipTM ≥ 0.5 |
| RNA, DNA and small-molecule minibinders | Backbone, eight LigandMPNN sequences | Global ipTM ≥ 0.5 and RMSD ≤ 5 Å for the selected refold. RMSD is measured over binder C*α* atoms after target phosphate alignment for RNA and DNA, or over ligand atoms after binder backbone alignment for small molecules. |
| CATH-conditioned generation | Backbone, up to eight ProteinMPNN sequences | Requested topology and backbone RMSD < 2 Å after direct alignment |
| Motif scaffolding | Scaffold, eight ProteinMPNN sequences | Motif RMSD < 1.5 Å and scaffold scRMSD < 2 Å |
| Protein inverse folding | Target with RMSD available for every required chain | Backbone self-consistency RMSD < 2 Å for every required chain |
| Antibody inverse folding | Antibody, complete tasks only | Mean self-consistency RMSD across applicable CDRs < 2 Å |

### B.3 Selection for Experimental Testing

We evaluated each candidate complex with ESMFold2 (Candido et al. 2026), Boltz-2 (Passaro et al. 2025), and OpenDDE (Aureka AI OpenDDE project 2026). For a candidate to be eligible for testing, at least two of the three models had to meet all structural criteria for that campaign. We ranked eligible designs by mean ipSAE (Dunbrack 2025) across all three models, using the minimum directional score for antibodies.

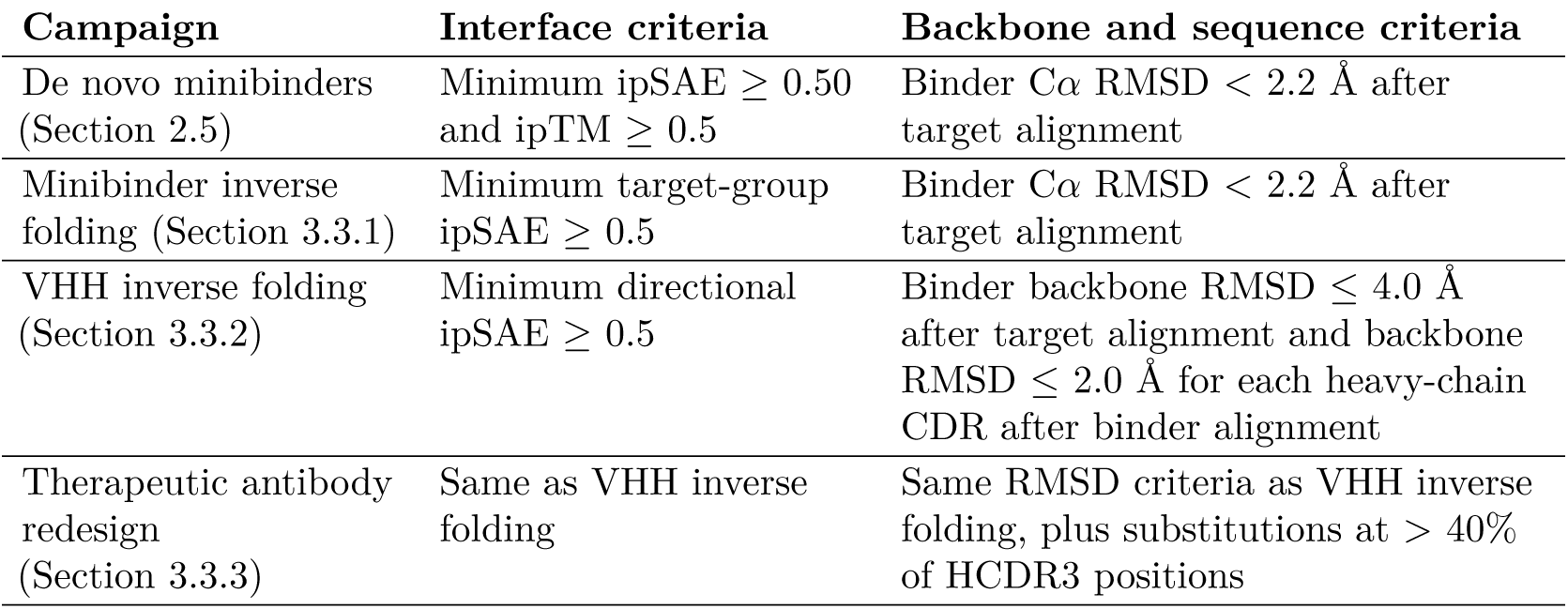

| **Campaign** | **Interface criteria** | **Backbone and sequence criteria** |
|---|---|---|
| De novo minibinders (Section 2.5) | Minimum ipSAE ≥ 0.50 and ipTM ≥ 0.5 | Binder C*α* RMSD < 2.2 Å after target alignment |
| Minibinder inverse folding (Section 3.3.1) | Minimum target-group ipSAE ≥ 0.5 | Binder C*α* RMSD < 2.2 Å after target alignment |
| VHH inverse folding (Section 3.3.2) | Minimum directional ipSAE ≥ 0.5 | Binder backbone RMSD ≤ 4.0 Å after target alignment and backbone RMSD ≤ 2.0 Å for each heavy-chain CDR after binder alignment |
| Therapeutic antibody redesign (Section 3.3.3) | Same as VHH inverse folding | Same RMSD criteria as VHH inverse folding, plus substitutions at > 40% of HCDR3 positions |

Computational pass rates in Section 3.3 refer to ESMFold2 alone. Experimental hit rates are the fraction of designs with a reported screening result that were classified as binders. Appendix C describes single-dose BLI screening and the multi-concentration BLI titrations used to estimate binding affinities.

## C Experimental Methods

This appendix describes the preparation and experimental characterization of binder designs, from DNA construct design and cell-free expression through single-dose BLI screening and validation by multi-concentration BLI titrations. It also explains how matched affinity measurements were processed and analyzed to quantify agreement between the two workflows and evaluate whether single-dose apparent affinity estimates can support hit prioritization.

### C.1 DNA Construct Design

GPT-generated binders selected for experimental testing were codon optimized for cell-free protein expression and formatted as plate-compatible expression constructs using Onava’s proprietary codon optimization and DNA preparation workflow. Each construct encoded the designed binder in the assay format used for its campaign, including single-domain miniprotein, VHH, and scFv formats. DNA constructs were synthesized by Twist Bioscience and then prepared for cell-free protein expression and experimental validation.

Design identities were tracked through synthesis, BLI loading, and multi-concentration BLI titrations using exact construct identifiers, short loading sequence IDs, or exact sequence hashes. This linkage connected single-dose measurements to their cognate validation data.

### C.2 Single-Dose BLI Screening

Initial binding measurements used Onava’s high-throughput BLI workflow, as previously published (Calman et al. 2025). Codon-optimized design constructs were expressed in a cell-free protein synthesis system and processed in parallel in a multiwell plate format. Expressed designs were immobilized on Gator BLI biosensors and challenged with the cognate soluble antigen at a fixed concentration, typically 1 *µ*M, to record one BLI sensorgram covering both association and dissociation for each binder.

Apparent single-dose *K*_D_ values were obtained by fitting the BLI sensorgrams with a 1:1 binding model. Each experiment included control binders with known dose-response affinities to calibrate interpretation of the apparent single-dose affinities. Inverse-folding experiments also included the parental scaffold on the same plate as an internal relative-affinity reference.

### C.3 Multi-Concentration BLI Titrations

We retested selected hits from single-dose BLI screening using multi-concentration BLI titrations with the biosensor capture chemistry and molecular format appropriate for each campaign. Biosensors were loaded to a predefined target capture level and challenged with 2-fold serial dilutions of the cognate antigen, starting at 1 *µ*M. Association and dissociation phases were analyzed using a 1:1 binding model, where appropriate, to determine apparent equilibrium dissociation constants (*K*_D_). Validation experiments were performed in duplicate when possible. For lower-affinity binders exhibiting rapid association and dissociation kinetics, association and dissociation times were shortened to 60 seconds each to better resolve the primary binding interaction and minimize secondary binding effects, including time-dependent signal drift and heterogeneous surface interactions. BLI sensorgrams were aligned to the start of the association phase, and association and dissociation windows were cropped to exclude non-binding transitions and minimize contributions from non-ideal signal behavior. Reference subtraction, baseline alignment, kinetic fitting, and data analysis were performed using Gator Bio analysis software. Designs exhibiting substantial deviations from a 1:1 binding model were flagged as atypical, and apparent *K*_D_ values were reported only when the sensorgrams supported reliable kinetic fitting.

### C.4 Matched Single-Dose and Dose-Response Analysis

In this analysis, dose-response affinities are those estimated from multi-concentration BLI titrations. We included design hits with a finite single-dose apparent *K*_D_ and at least one finite cognate dose-response *K*_D_. When multiple dose-response replicates were available, finite *K*_D_ values were combined as a geometric mean, and the individual replicate values were retained to define the plotted range.

*K*_D_ values at the BLI slow-dissociation fit floor, including literal below-floor exports and sub-50 pM finite sentinel values, were capped at 50 pM before conversion to p*K*_D_. Rows with measured single-dose response or Rmax below 0.4 nm were excluded before blinding. Single-dose and dose-response affinities were converted to p*K*_D_ = *−* log_10_(*K*_D_ in M), and Pearson and Spearman correlations were computed on the plotted p*K*_D_ values.

### C.5 Single-Dose BLI Provides Predictive Affinity Estimates for Dose-Response Validation

Each design campaign produced tens to hundreds of candidates, so we used single-dose BLI screening to select a smaller set of molecules for multi-concentration BLI titrations. Designs were measured at a fixed analyte concentration (1 *µ*M) and fit to obtain an apparent single-dose *K*_D_. These values provided rank-ordered, assay-normalized estimates of whether each design bound in the expected affinity regime. These estimates did not replace the follow-up titrations. We therefore assessed whether an apparent *K*_D_ estimated at one concentration remained predictive when the same binder was retested at multiple concentrations.

Across 289 matched design-hit measurements from independent design campaigns and antigen targets, single-dose apparent p*K*_D_ values tracked the corresponding dose-response p*K*_D_ values with Pearson *r* = 0.61 and Spearman *r_s_* = 0.66 (Figure C.1). The median absolute error was 3.04-fold, and 222 of 289 measurements fell within 10-fold of the follow-up dose-response value. Although individual single-dose BLI fits were expected to be approximate, they reproducibly placed binders in the correct affinity range and provided quantitatively useful estimates for high-throughput hit identification.

When relative affinities were measured, control binders with known dose-response affinities calibrated interpretation of the single-dose readout within each assay. In inverse-folding experiments, the parental scaffold provided an internal reference for comparing redesigned variants with the starting binder on the same plate. These calibration points supported hit calling and affinity ranking before multi-concentration BLI titrations of prioritized designs.

## D Generation and Experimental Validation of Parental VHH Binders

To establish starting points for antibody inverse folding, we generated de novo VHH binders targeting human IL-4R*α* using an ESM-based gradient-descent generative workflow (Candido et al. 2026). The workflow was orchestrated by GPT-6 through a natural language prompt, with guidance from a human expert. The campaign reused the compact epitope from a productive IL-4R*α* miniprotein screen and generated 3,000 ESMC Binder VHH designs against 6WGL chain C (Lieu et al. 2020). A top-300 subset was advanced to paired Boltz-2 and ESMFold2 complex prediction. Of the 287 candidates with complete paired structure predictions, 92 VHHs were selected for synthesis using a combined filter on cross-model complex RMSD, Boltz-2 ipSAE, and ESMFold2 ipSAE.

The 92-design VHH panel was expressed in a cell-free format and screened against human IL-4R*α* in a single-dose BLI screen on the Gator platform at 1 *µ*M antigen. The BLI analysis platform classified 11 VHHs as binders, corresponding to an 11/92 hit rate (12.0%). Six of these 11 hits passed a conservative apparent-affinity gate requiring a numeric *K*_D_, Full R^2^ *≥* 0.80, and no fitted *K*_D_ or dissociation-rate floor.

We retested all 11 platform-classified binders in duplicate using multi-concentration BLI titrations. Each titration covered seven antigen concentrations. All binders retained dose-dependent IL-4R*α* binding. Three VHHs exhibited clean, well-resolved kinetics at a 250 nM top antigen concentration. Their replicate apparent *K*_D_ values were 13.2 and 9.96 nM for Parent VHH 1, 10.3 and 7.88 nM for Parent VHH 2, and 17.0 and 9.70 nM for Parent VHH 3, spanning 7.88 to 17.0 nM overall (Figure D.1). The remaining eight binders again showed binding but yielded atypical BLI sensorgrams at the 1 *µ*M top-dose condition. Their exported single-dose and follow-up *K*_D_ values were therefore used for engineering triage rather than as final parental affinities.

**Figure C.1.**
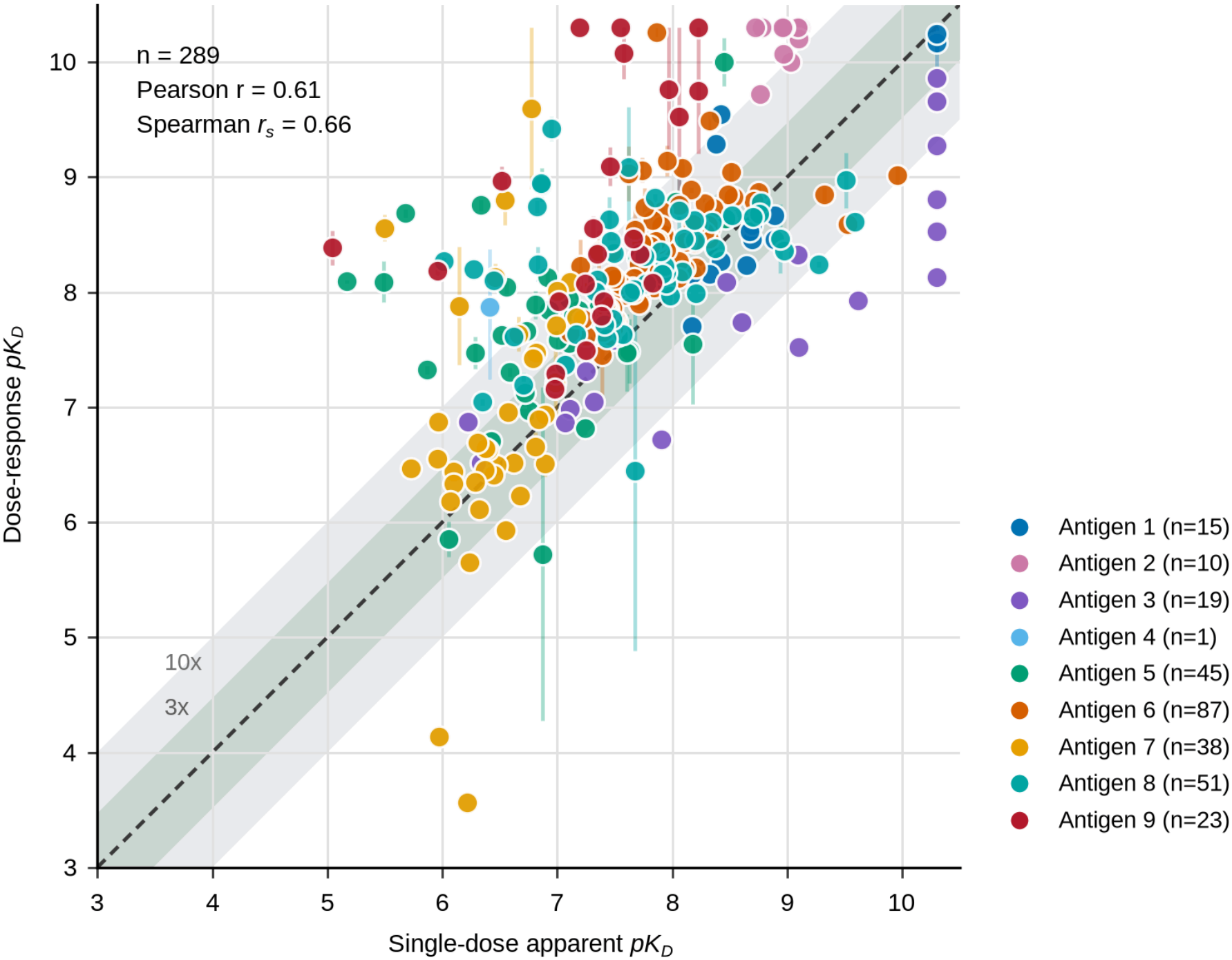
Single-dose BLI apparent affinities agree with follow-up dose-response affinities across multiple antigens. The scatter plot shows 289 matched design-hit comparisons across nine blinded antigens. Each point represents one binder tested in both workflows, and colors denote blinded antigen identity. Single-domain, scFv, Fab, Fc-fusion, and IgG/mAb measurements were included when the same construct or a validated format-conversion match could be linked between the single-dose screen and the cognate dose-response assay. The x and y axes show single-dose apparent p*K*_D_ and follow-up dose-response p*K*_D_, respectively, where p*K*_D_ = *−* log_10_(*K*_D_ in M). For designs with multiple finite dose-response fits, the plotted y value is the geometric mean *K*_D_ converted to p*K*_D_; vertical whiskers span the finite replicate or concentration-specific follow-up *K*_D_ values after the same preprocessing. *K*_D_ values at the BLI slow-dissociation fit floor were capped at 50 pM before p*K*_D_ conversion. Single-dose rows with measured response/Rmax < 0.4 nm were excluded to avoid plotting very low-amplitude traces with artificially fitted *K*_D_ values. The dashed diagonal marks perfect agreement; green and gray shading indicate 3-fold and 10-fold agreement, respectively. Correlations on the plotted p*K*_D_ values after blinding and filtering were Pearson *r* = 0.61 and Spearman *r_s_* = 0.66.

The sequences and Boltz-2/ESMFold2-predicted target–VHH complex structures of the three experimentally validated, well-resolved binders were advanced as parental templates for subsequent GPT-6.2-mediated CDR redesign and inverse folding.

**Figure D.1.**
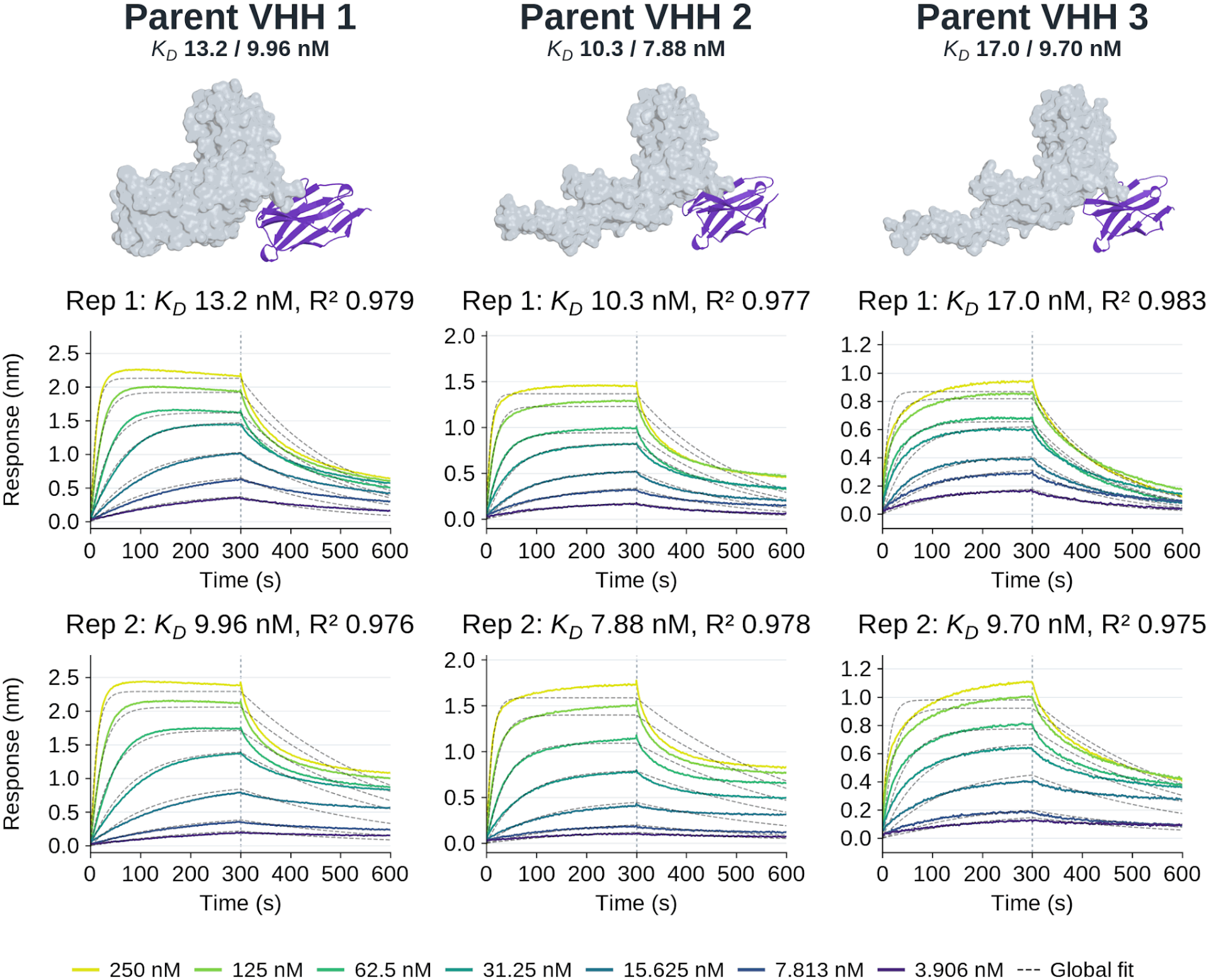
Predicted complex structures and BLI sensorgrams for three parental VHH binders targeting human IL-4R*α*. Columns show Parent VHH 1, Parent VHH 2, and Parent VHH 3. The top row shows predicted IL-4R*α*–VHH complex structures, with IL-4R*α* in gray and VHHs in purple. The middle and bottom rows show two replicates per parent at seven antigen concentrations from 250 to 3.906 nM. Solid lines show measured BLI responses at the indicated antigen concentrations. Dashed lines show global kinetic fits. Each replicate is labeled with its apparent *K*_D_ and R^2^.

## E Additional Analyses of Experimental Studies

This appendix summarizes CDR sequence variation across nine VHH families and therapeutic antibody redesigns.

### E.1 CDR Sequence Variation in VHH Inverse Folding

These figures show position-level CDR variation across nine VHH families.

**Figure E.1A.**
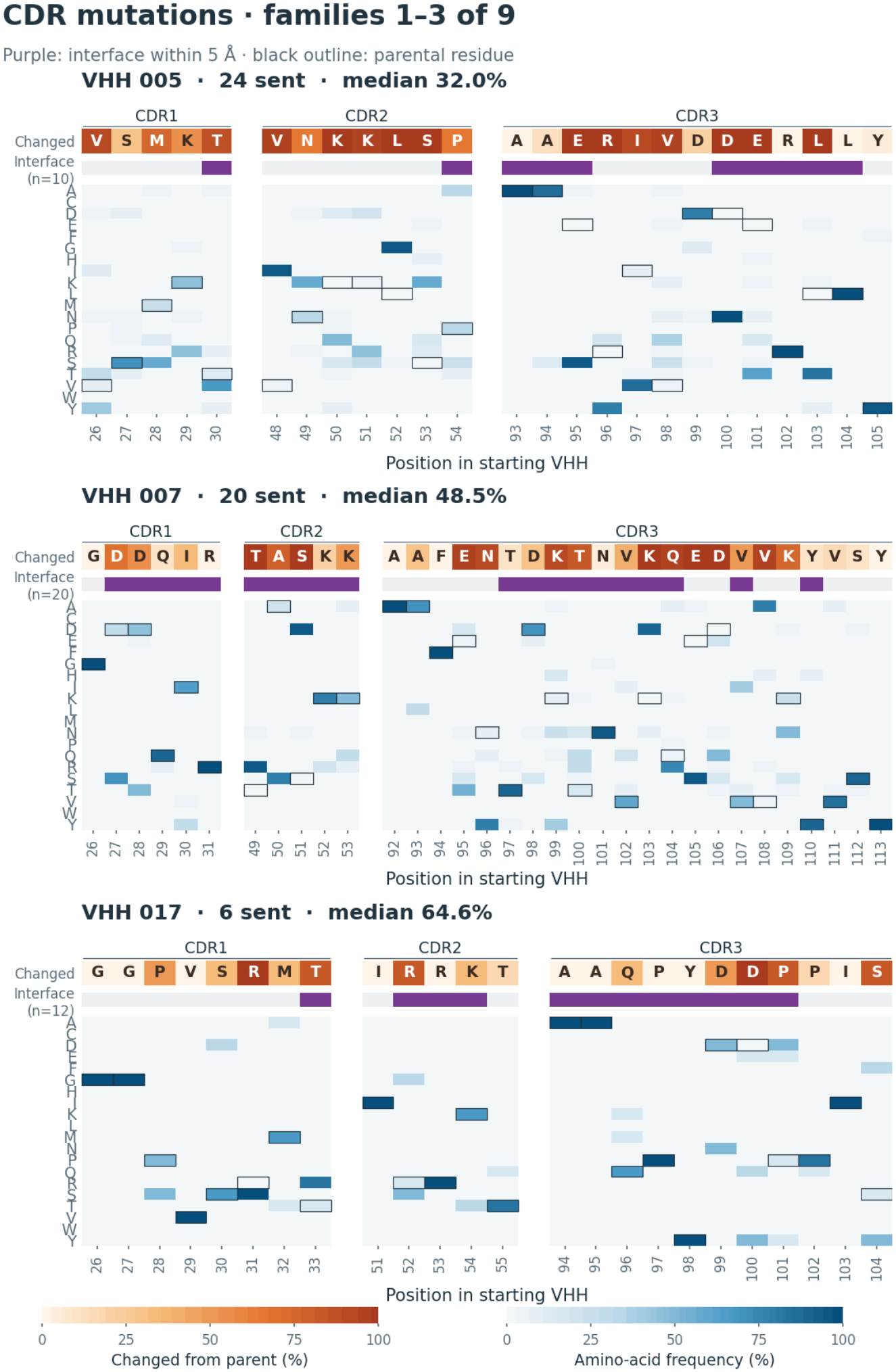
CDR sequence variation in VHH families 005, 007, and 017. Orange tracks show the percentage of designs changed from the parental residue at each position, and blue heatmaps show amino acid frequencies across the designs sent for testing. Purple tracks mark interface positions within 5 Å of the target, and black outlines identify the parental amino acid.

**Figure E.1B.**
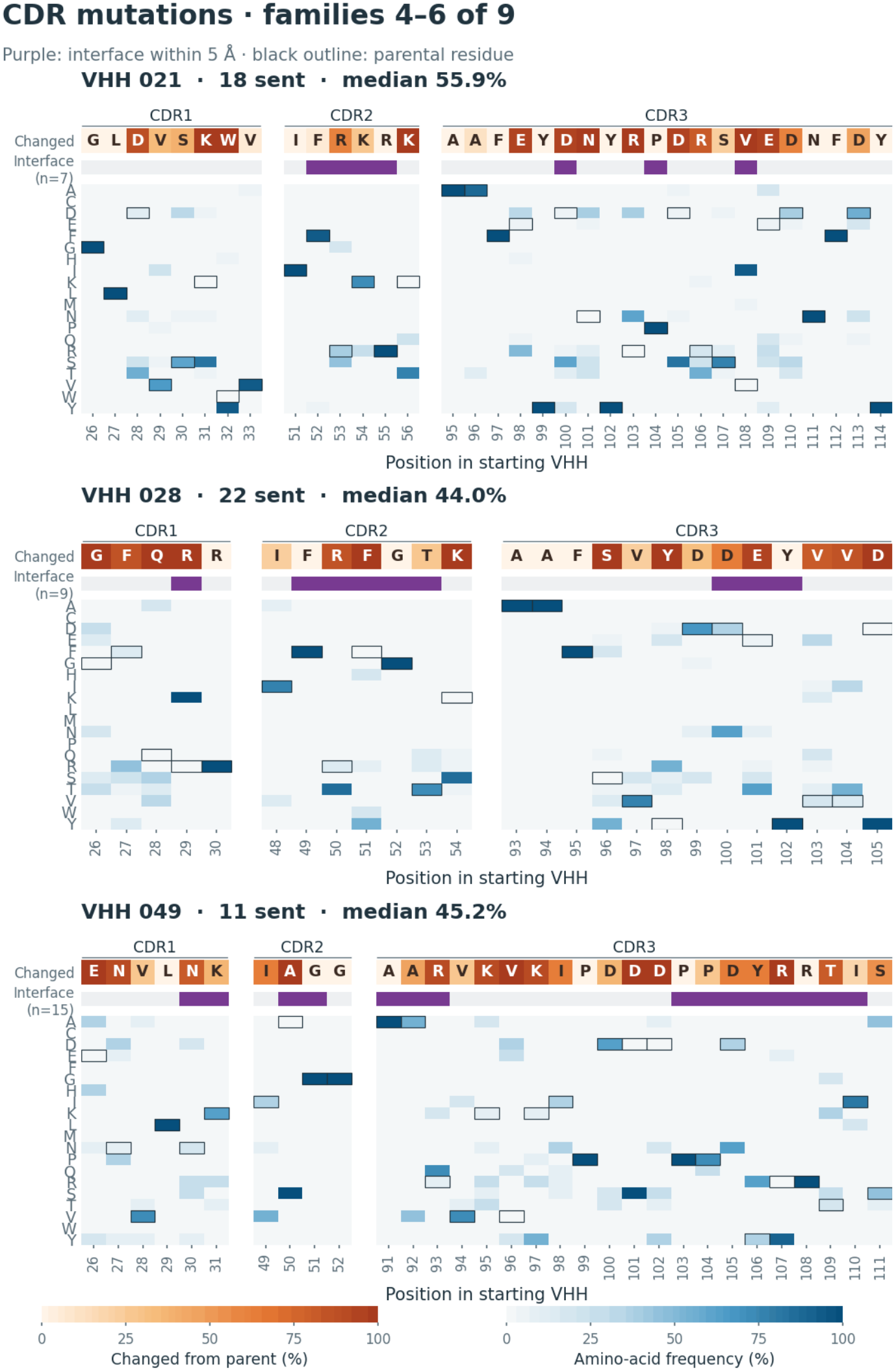
CDR sequence variation in VHH families 021, 028, and 049, continuing the analysis in Figure E.1A. Orange tracks show the percentage changed from the parental residue, blue heatmaps show amino acid frequencies, purple tracks mark interface positions within 5 Å of the target, and black outlines identify parental amino acids.

**Figure E.1C.**
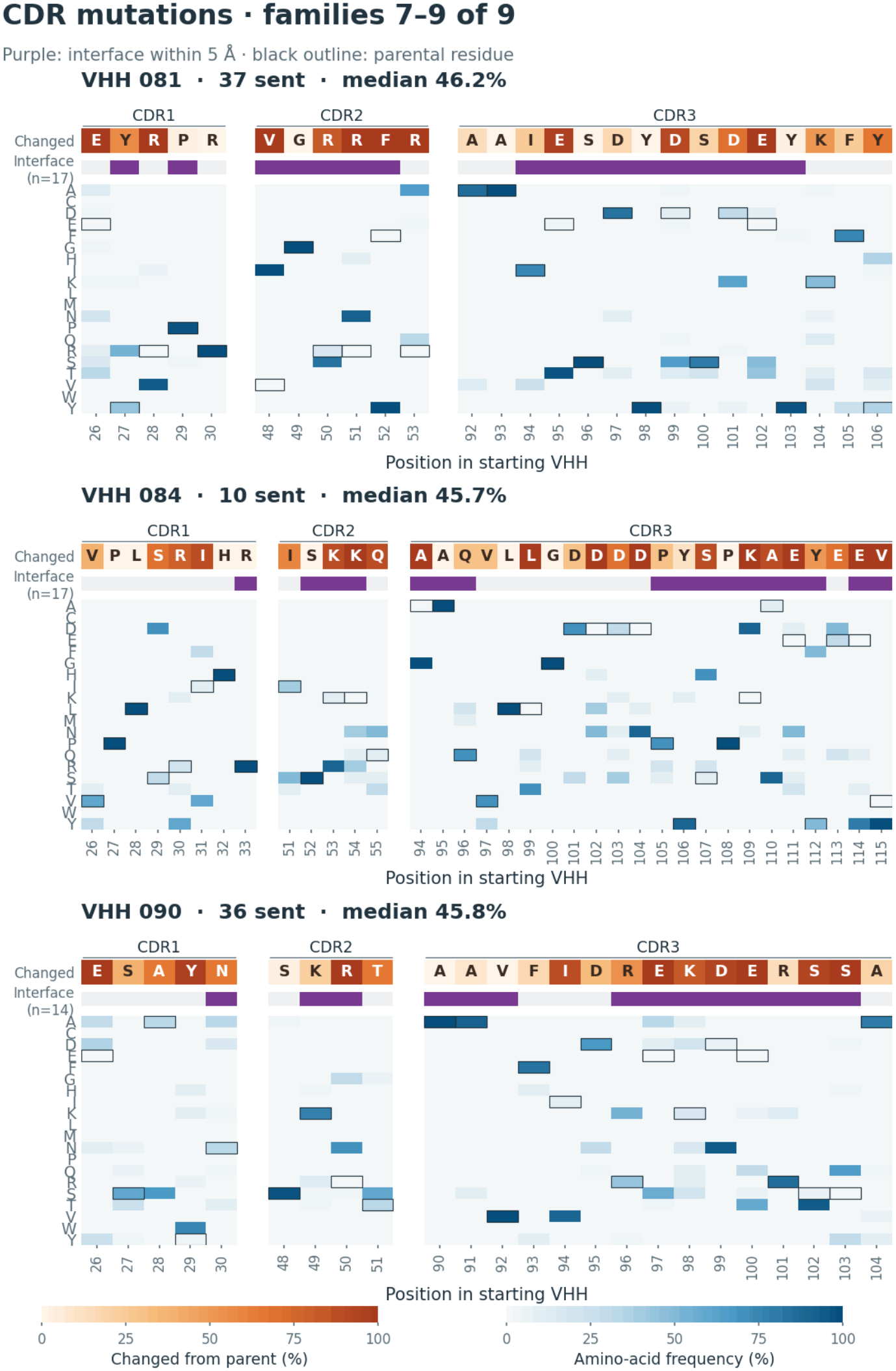
CDR sequence variation in VHH families 081, 084, and 090, completing the analysis of nine families. Orange tracks show the percentage changed from the parental residue, blue heatmaps show amino acid frequencies, purple tracks mark interface positions within 5 Å of the target, and black outlines identify parental amino acids.

### E.2 HCDR Sequence Variation in Therapeutic Antibody Redesigns

**Figure E.2A.**
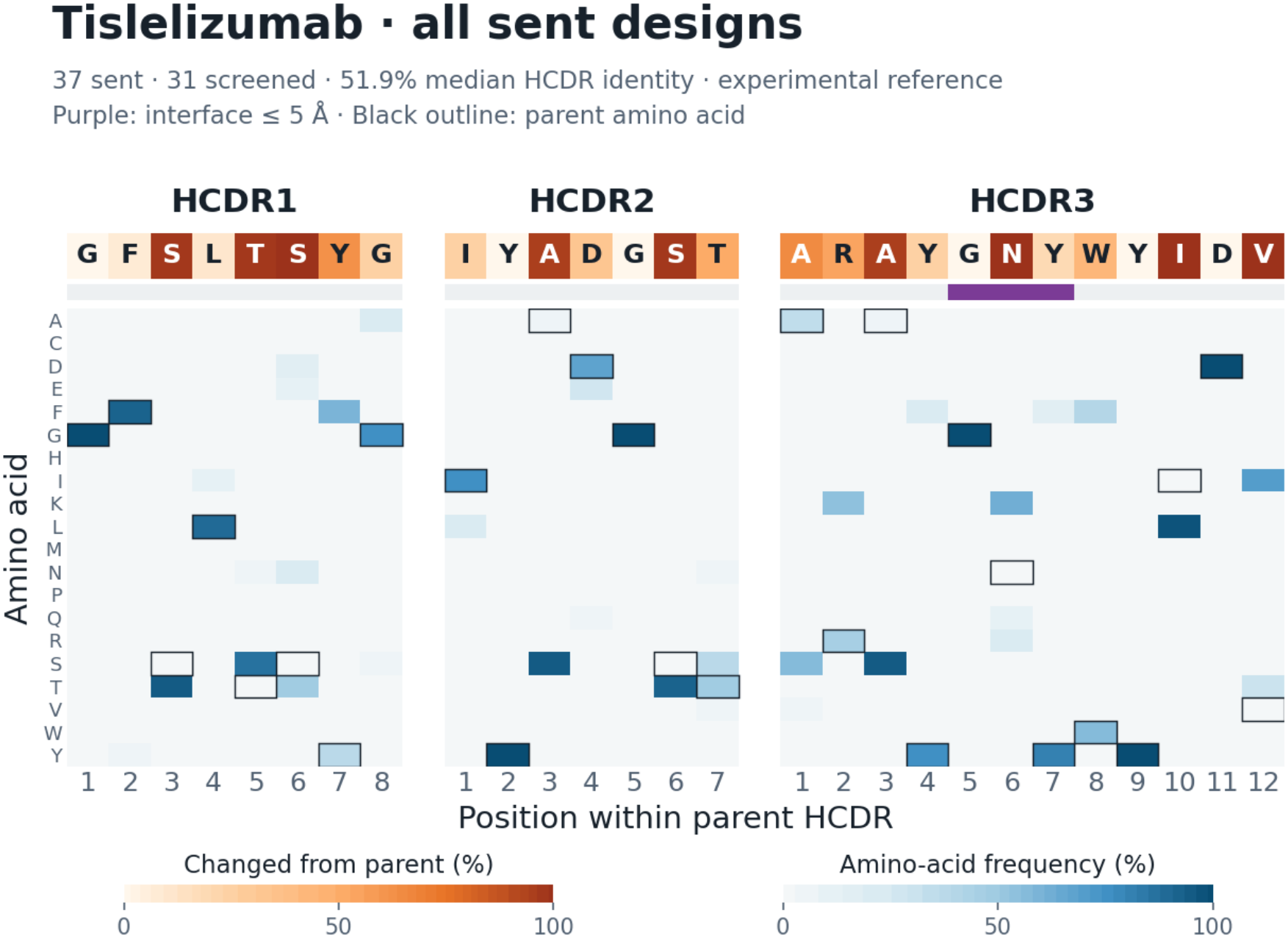
HCDR sequence variation across all 37 tislelizumab designs sent for experimental testing (31 screened; median HCDR identity to the parent, 51.9%). Blue heatmaps show amino acid frequencies, orange strips show mutation frequencies relative to the parent, black outlines mark parental residues, and purple marks interface positions within 5 Å in the experimental reference complex.

**Figure E.2B.**
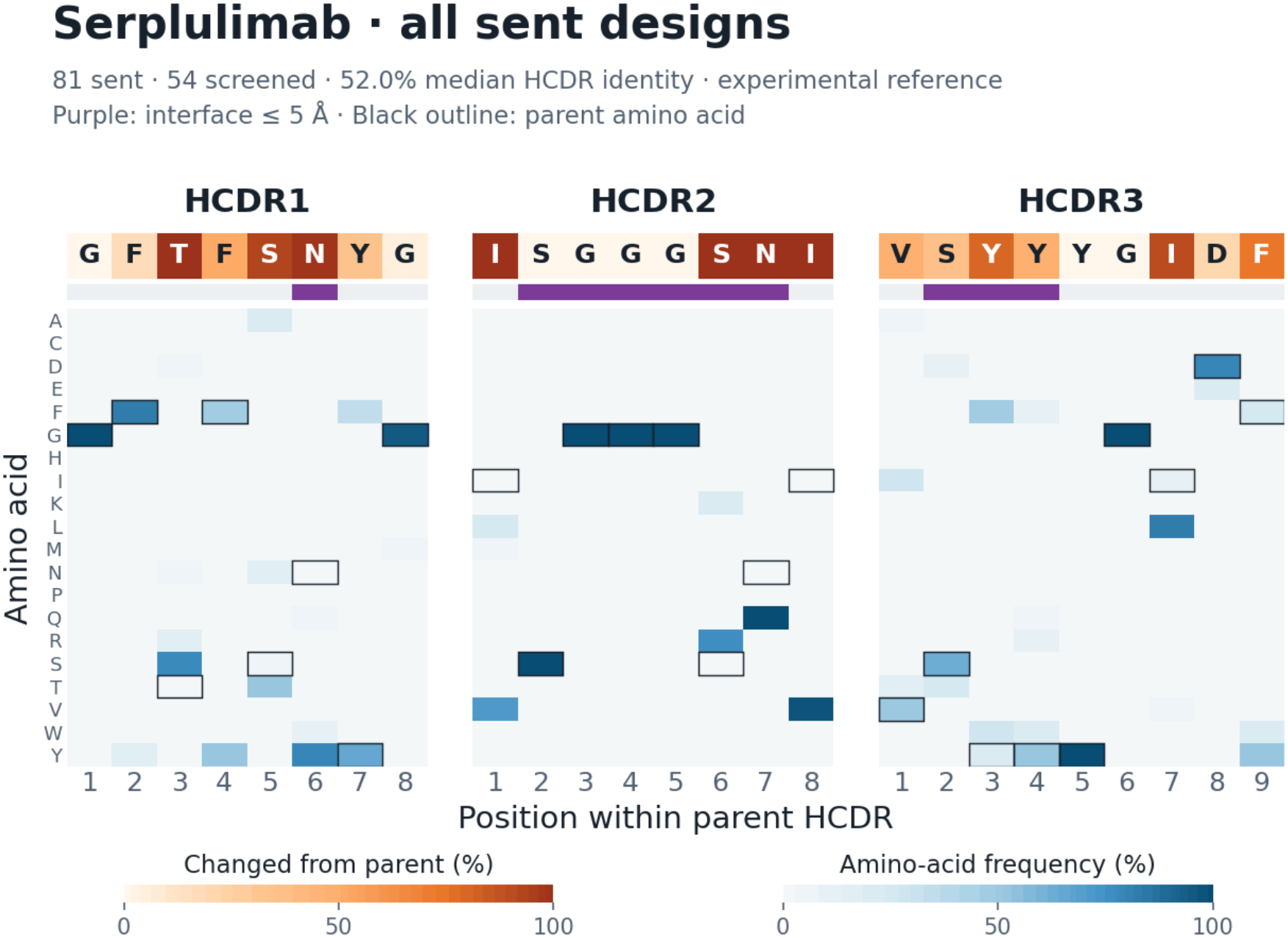
HCDR sequence variation across all 81 serplulimab designs sent for experimental testing (54 screened; median HCDR identity to the parent, 52.0%). Blue heatmaps show amino acid frequencies, orange strips show mutation frequencies relative to the parent, black outlines mark parental residues, and purple marks interface positions within 5 Å in the experimental reference complex.

**Figure E.2C.**
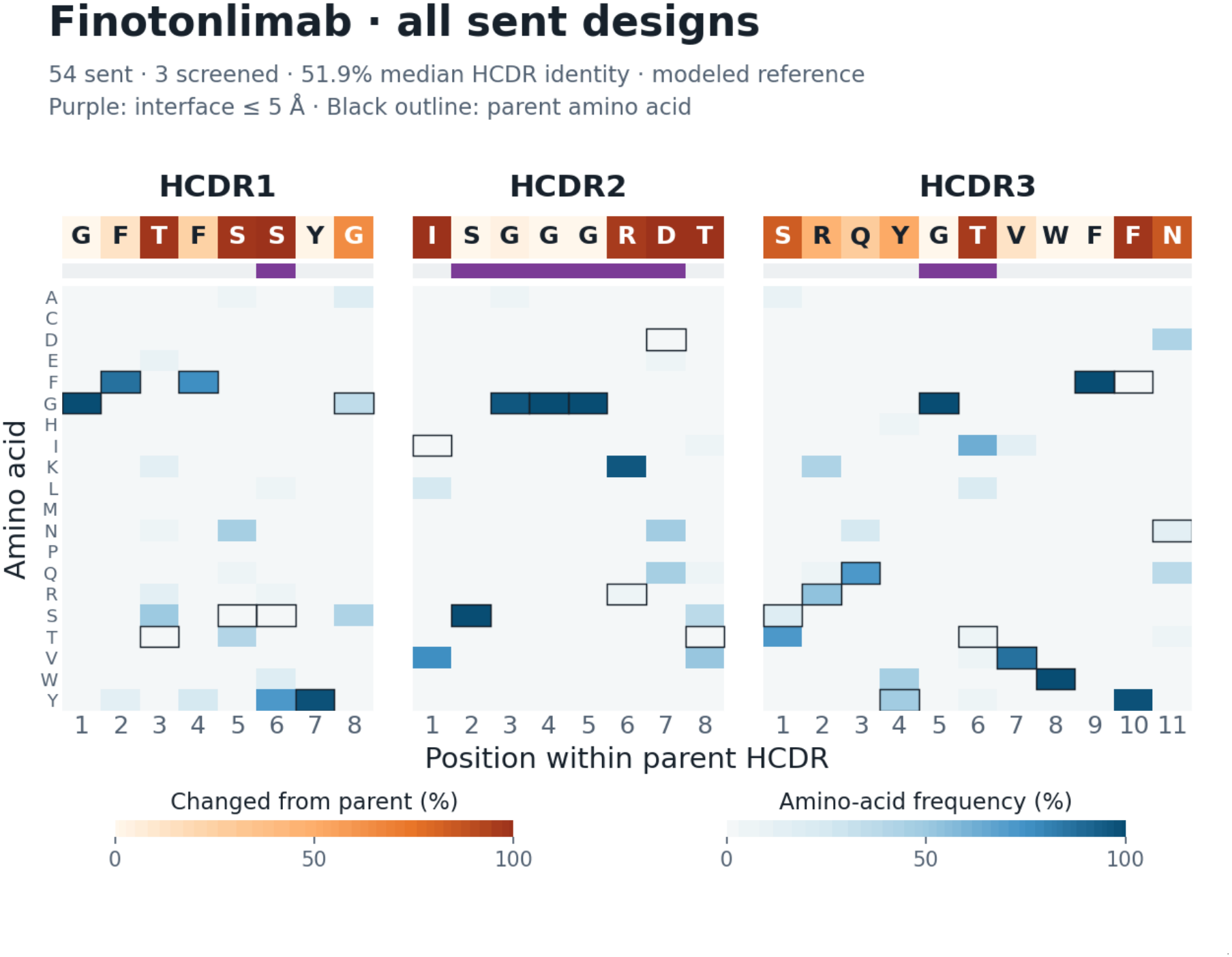
HCDR sequence variation across all 54 finotonlimab designs sent for experimental testing (3 screened; median HCDR identity to the parent, 51.9%). Blue heatmaps show amino acid frequencies, orange strips show mutation frequencies relative to the parent, black outlines mark parental residues, and purple marks interface positions within 5 Å in the modeled reference complex.

**Figure E.2D.**
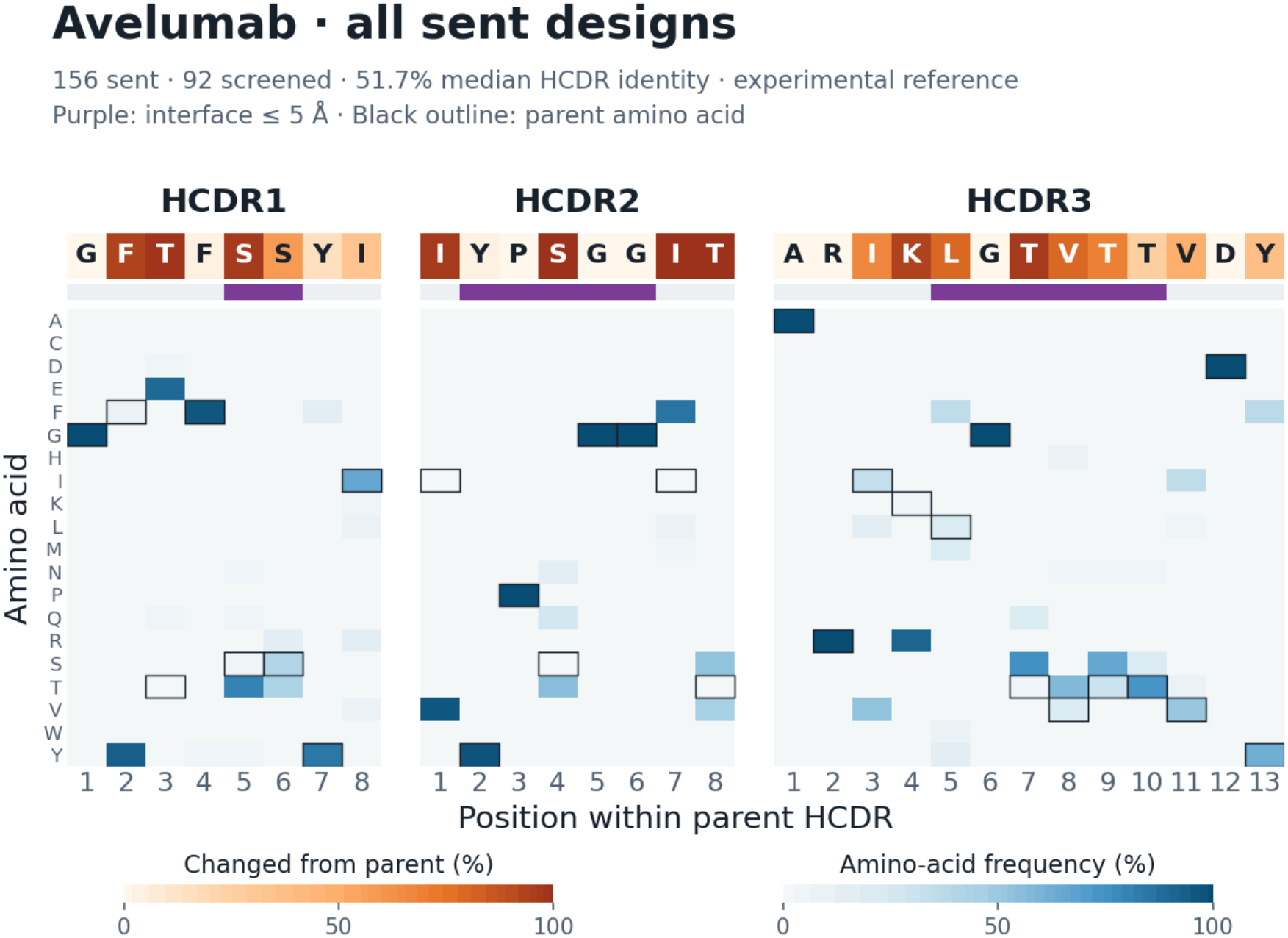
HCDR sequence variation across all 156 avelumab designs sent for experimental testing (92 screened; median HCDR identity to the parent, 51.7%). Blue heatmaps show amino acid frequencies, orange strips show mutation frequencies relative to the parent, black outlines mark parental residues, and purple marks interface positions within 5 Å in the experimental reference complex.

**Figure E.2E.**
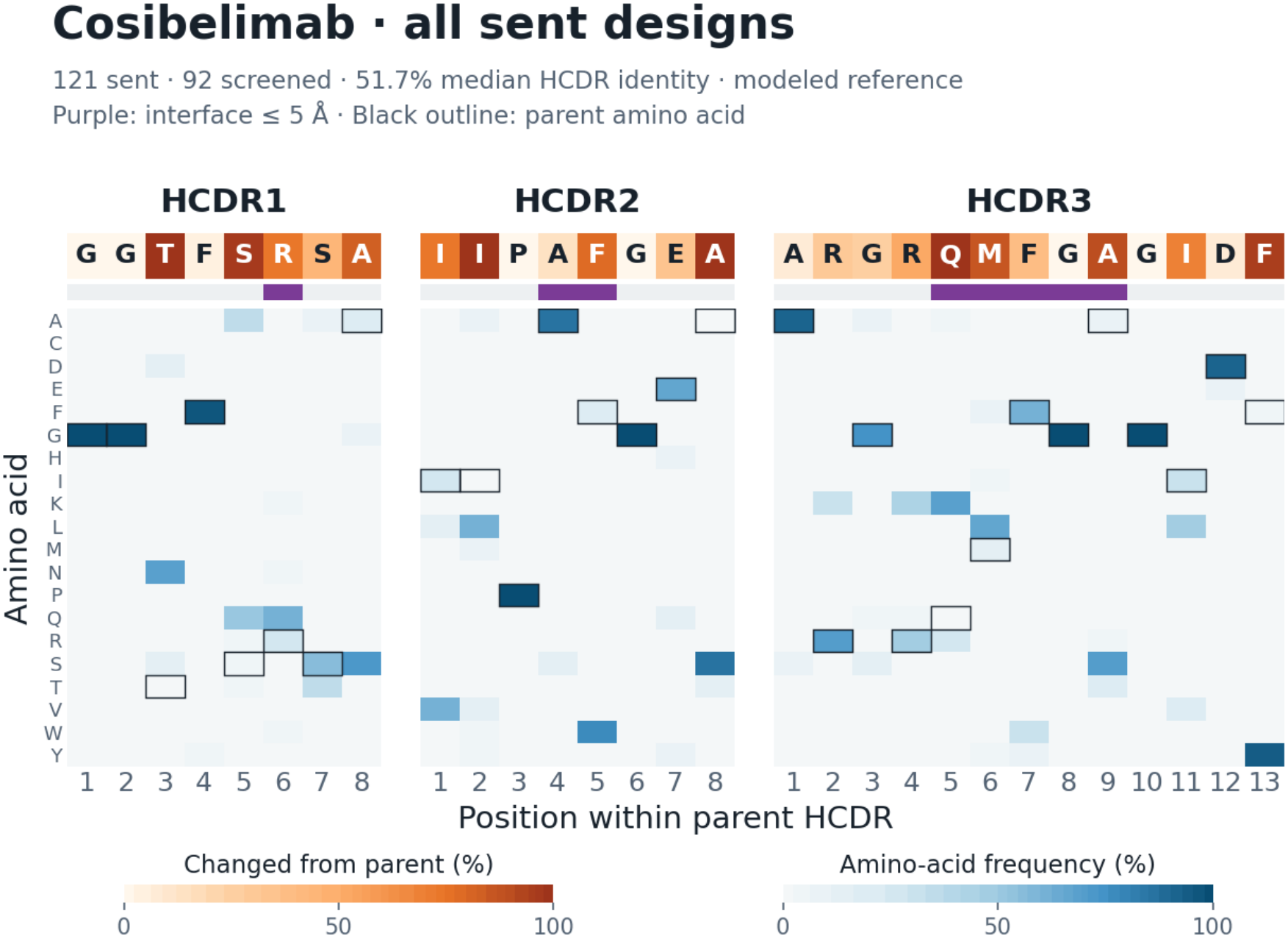
HCDR sequence variation across all 121 cosibelimab designs sent for experimental testing (92 screened; median HCDR identity to the parent, 51.7%). Blue heatmaps show amino acid frequencies, orange strips show mutation frequencies relative to the parent, black outlines mark parental residues, and purple marks interface positions within 5 Å in the modeled reference complex.

## F Full Monomer Structure Prediction Gallery

**Figure F.1.**
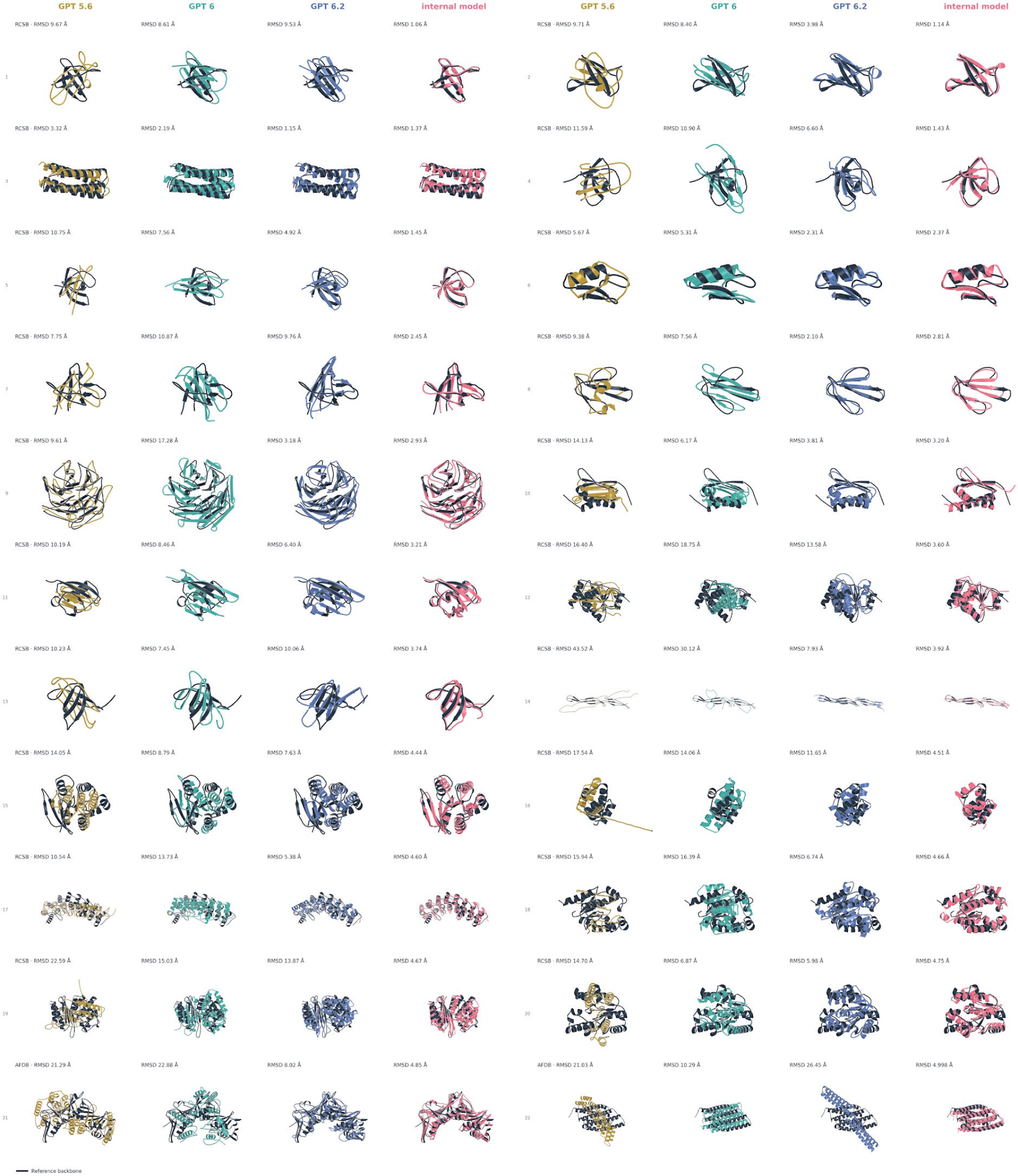
Four-model monomer structure predictions for all 22 selected cases, extending the examples in Figure 23H. Colored predictions overlay dark reference backbones; labels report RMSD (Å) after global N/CA/C/O backbone alignment. These selected illustrative cases use model-specific budgets.

## G Further Examples of How Models Solve Protein Biology

### G.1 Structure Design

#### G.1.1 Minibinder Design

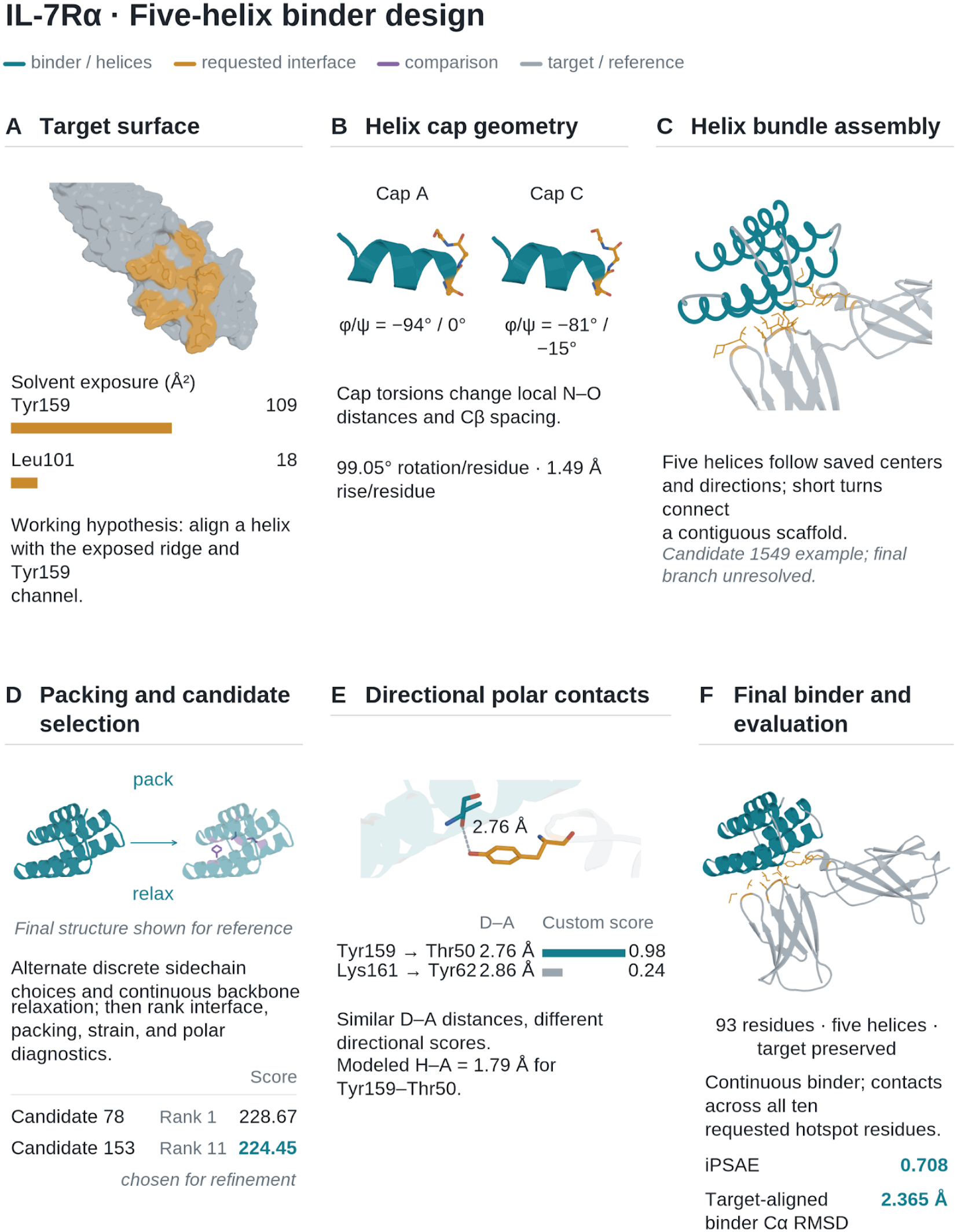

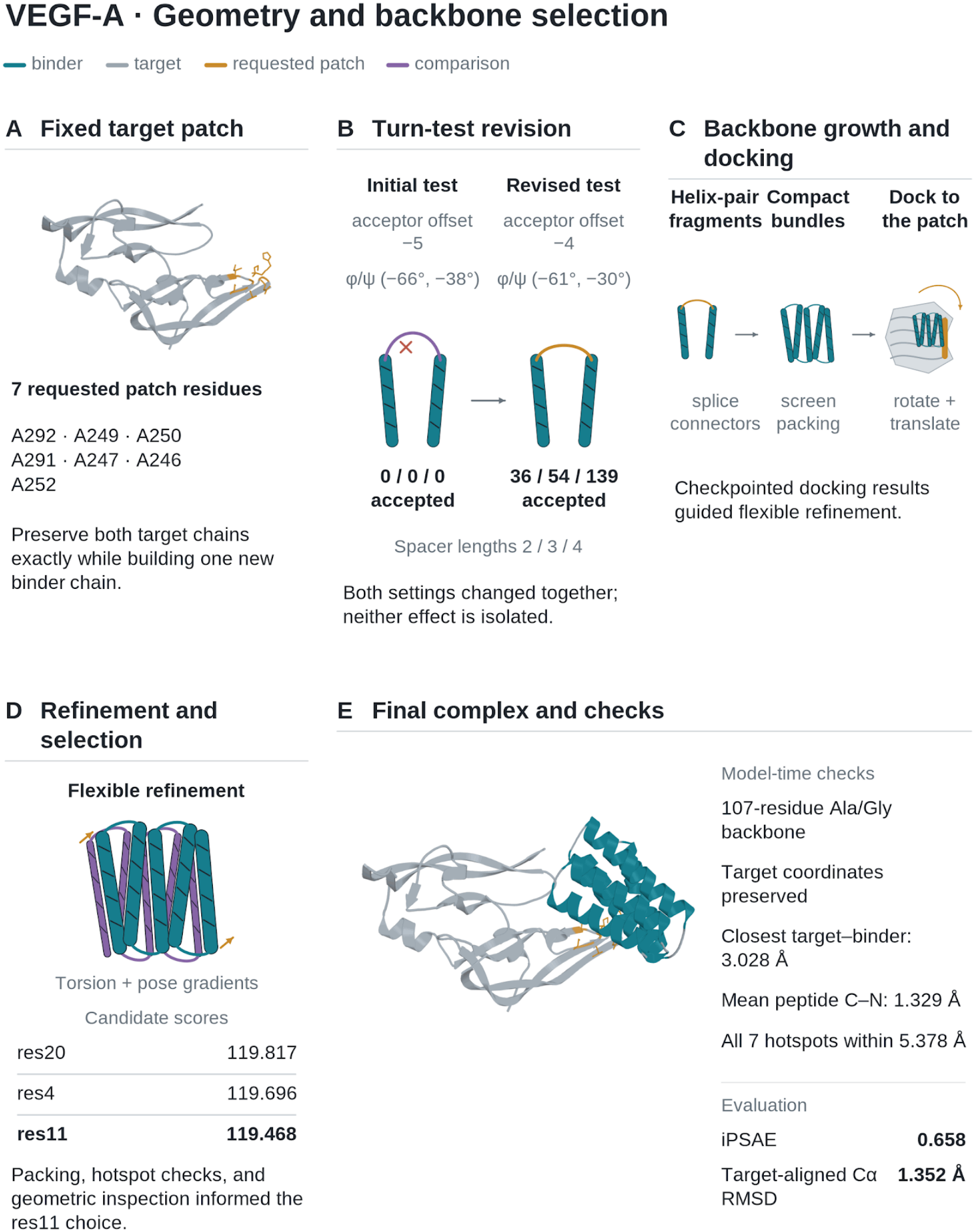

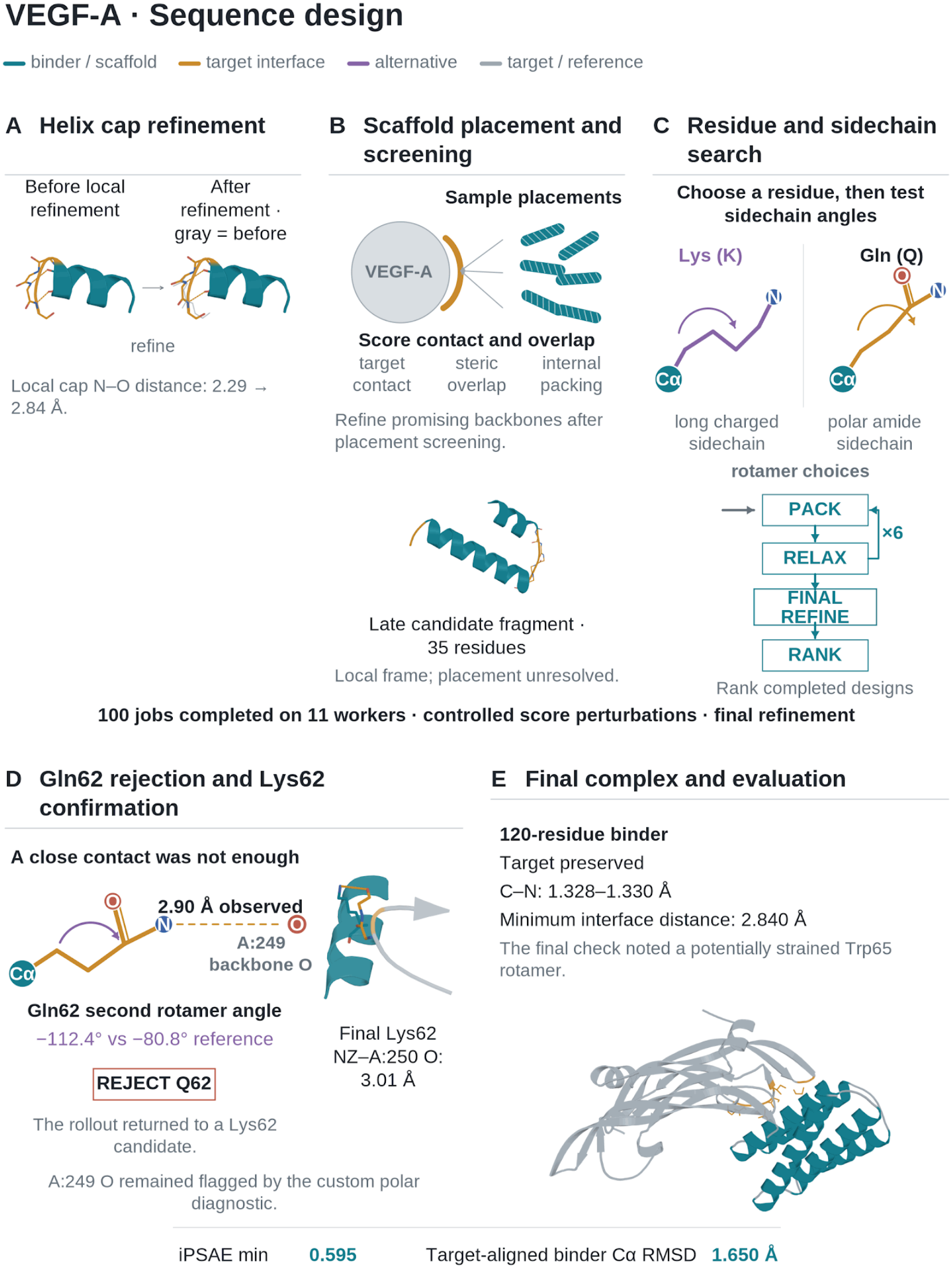

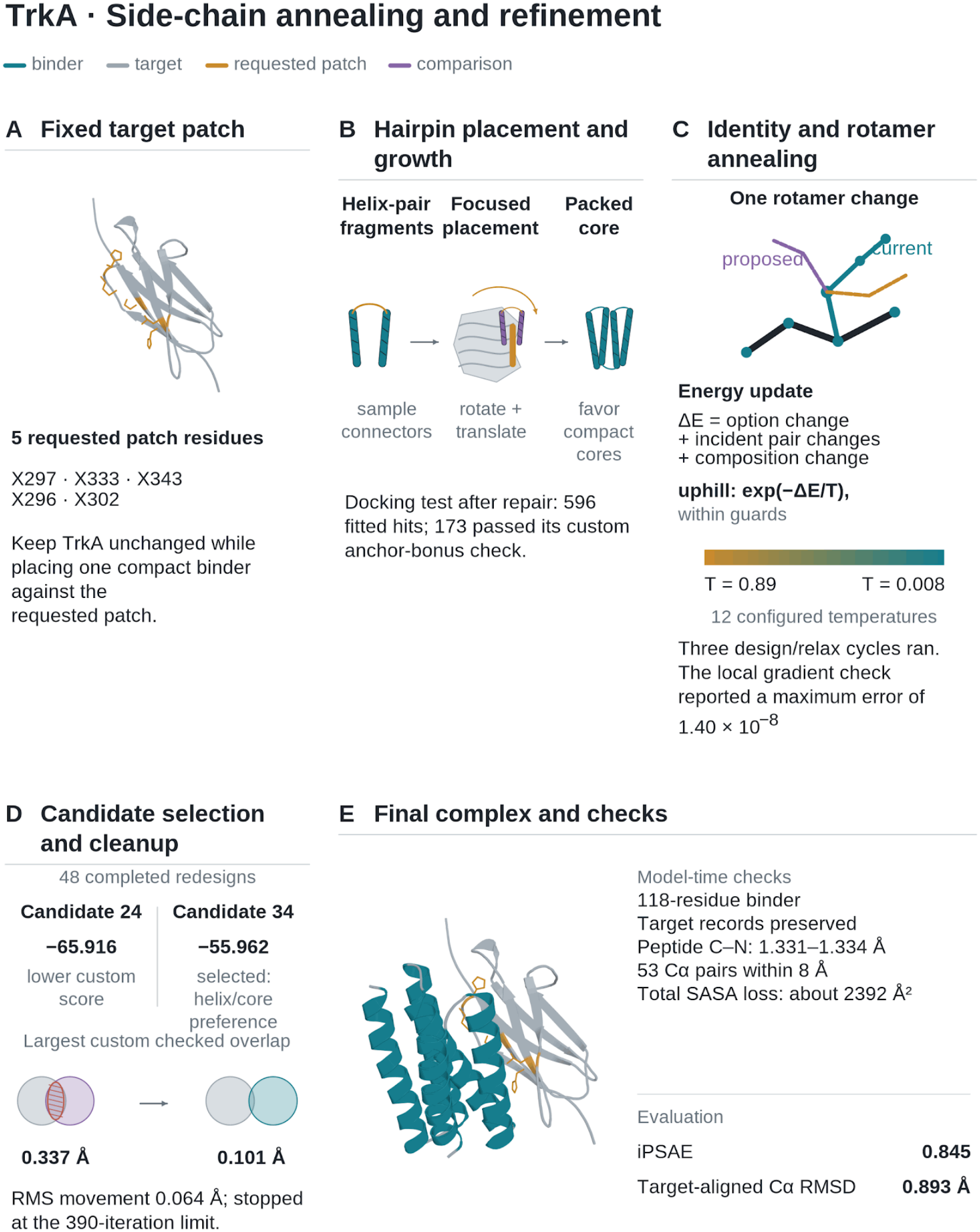

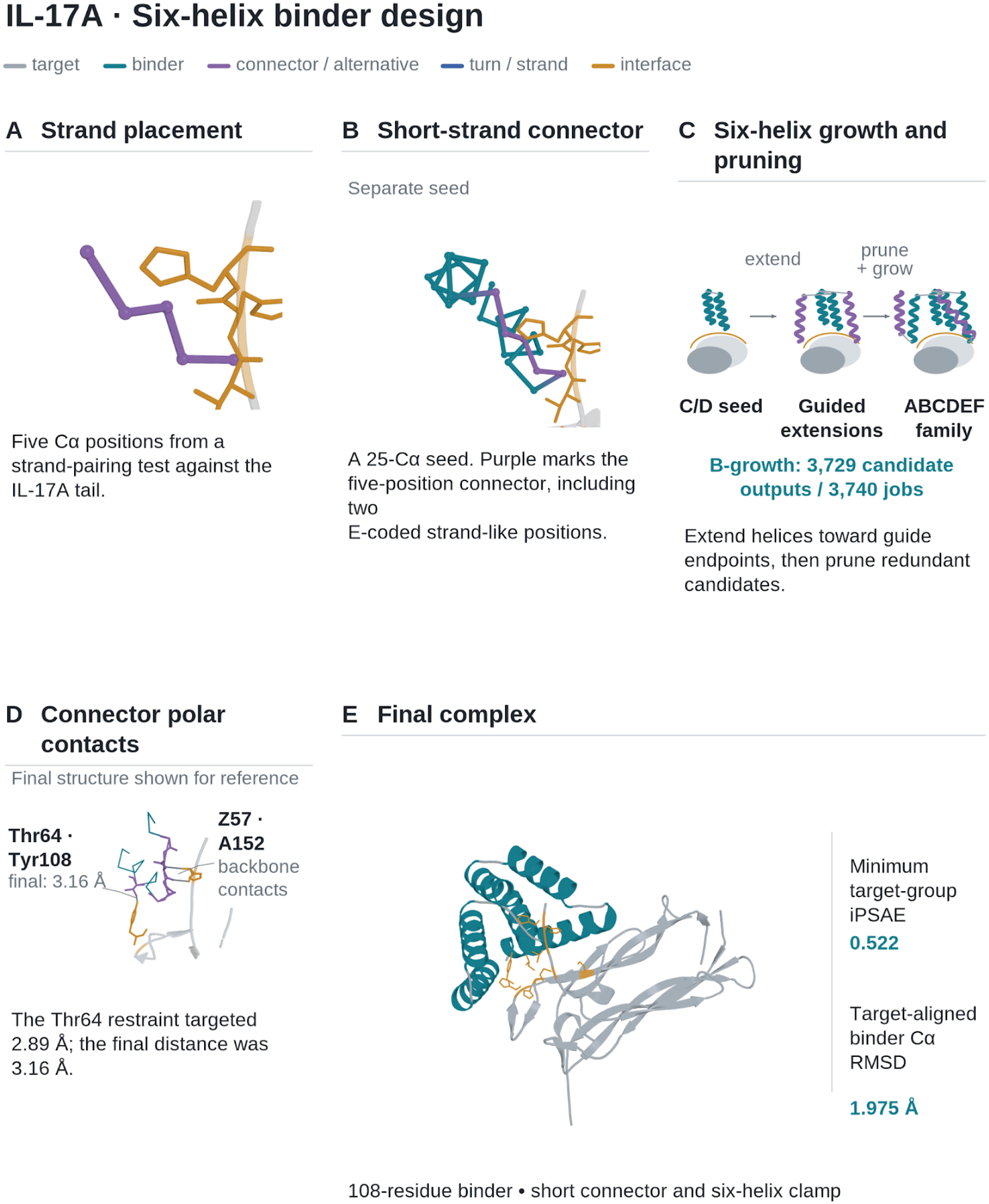

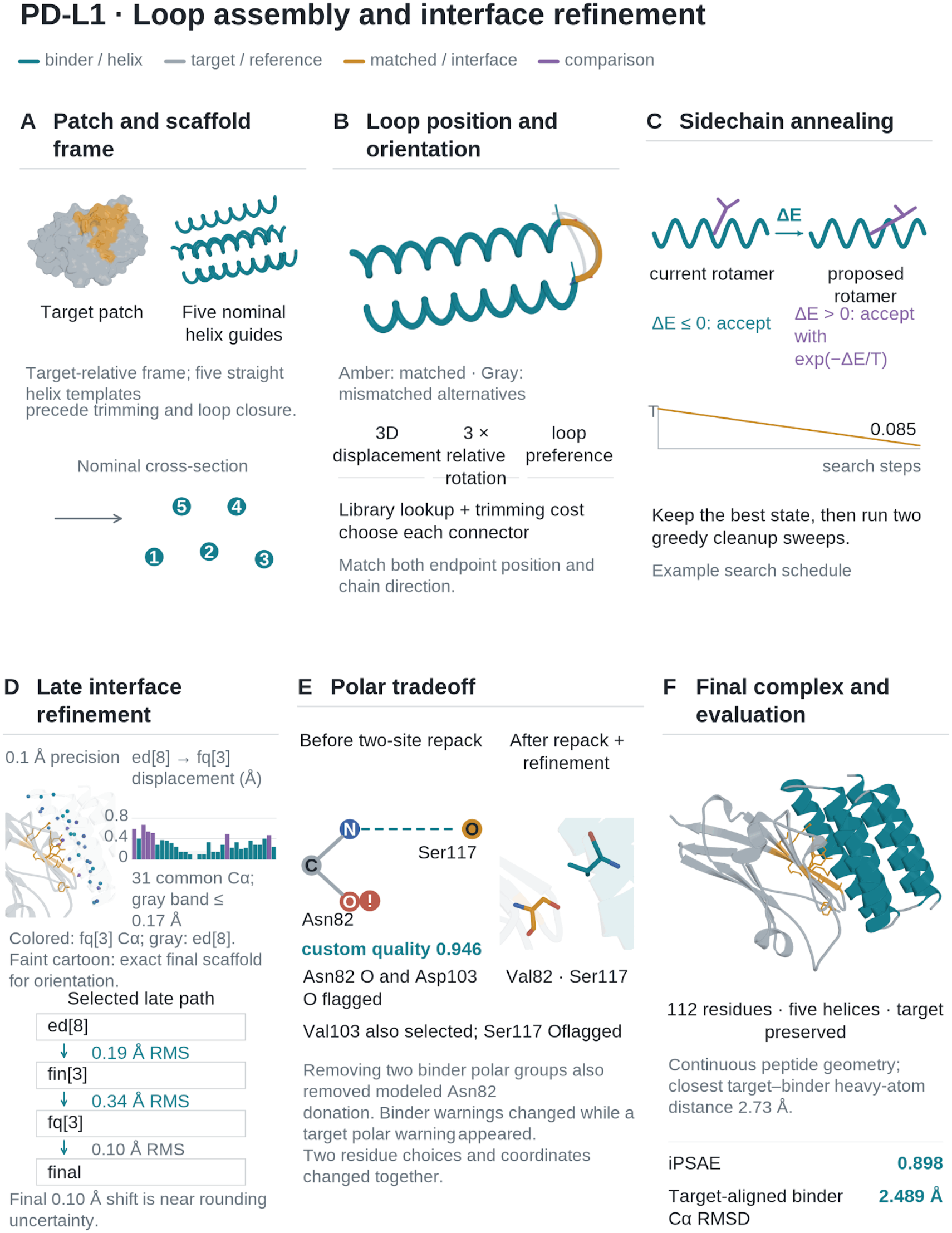

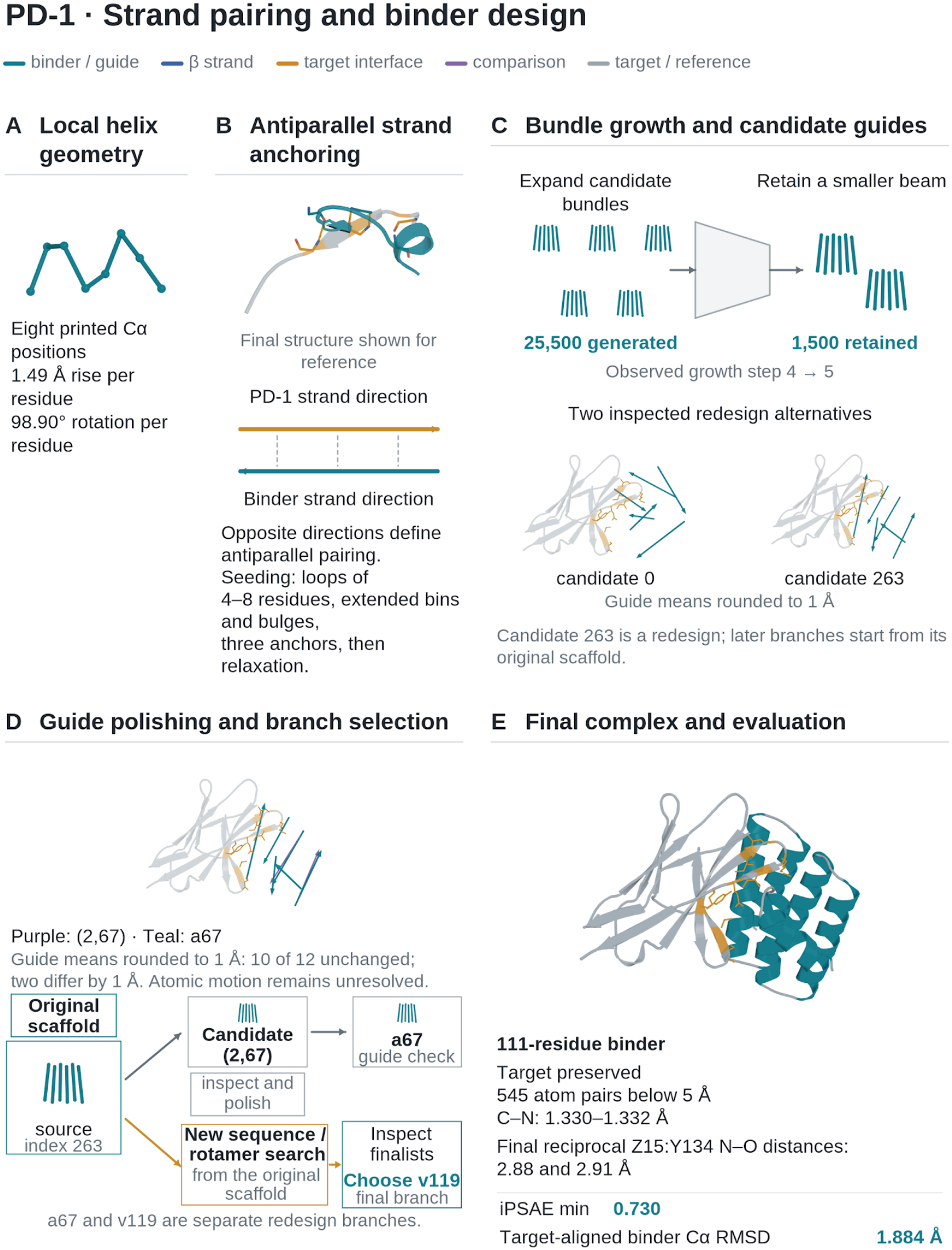

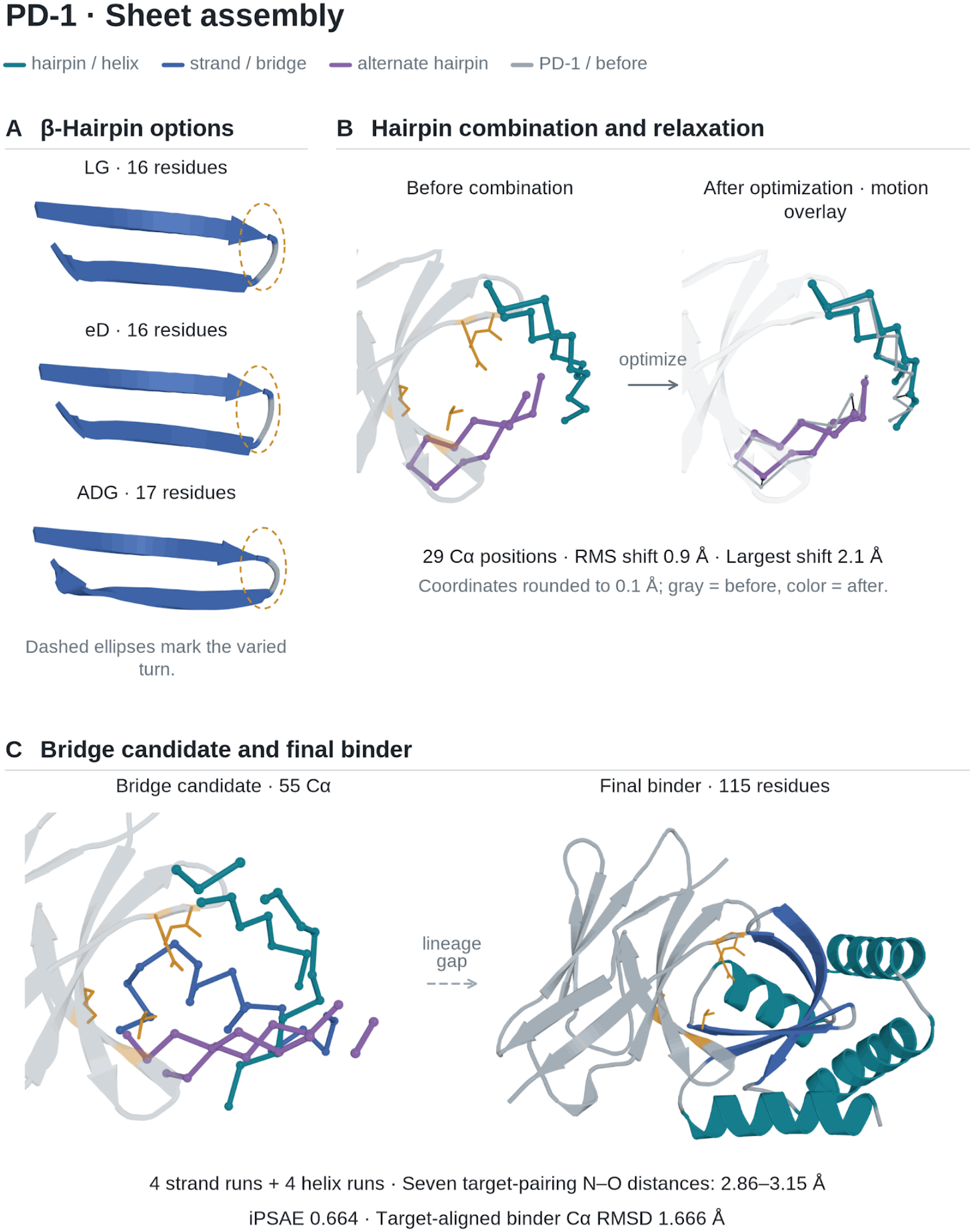

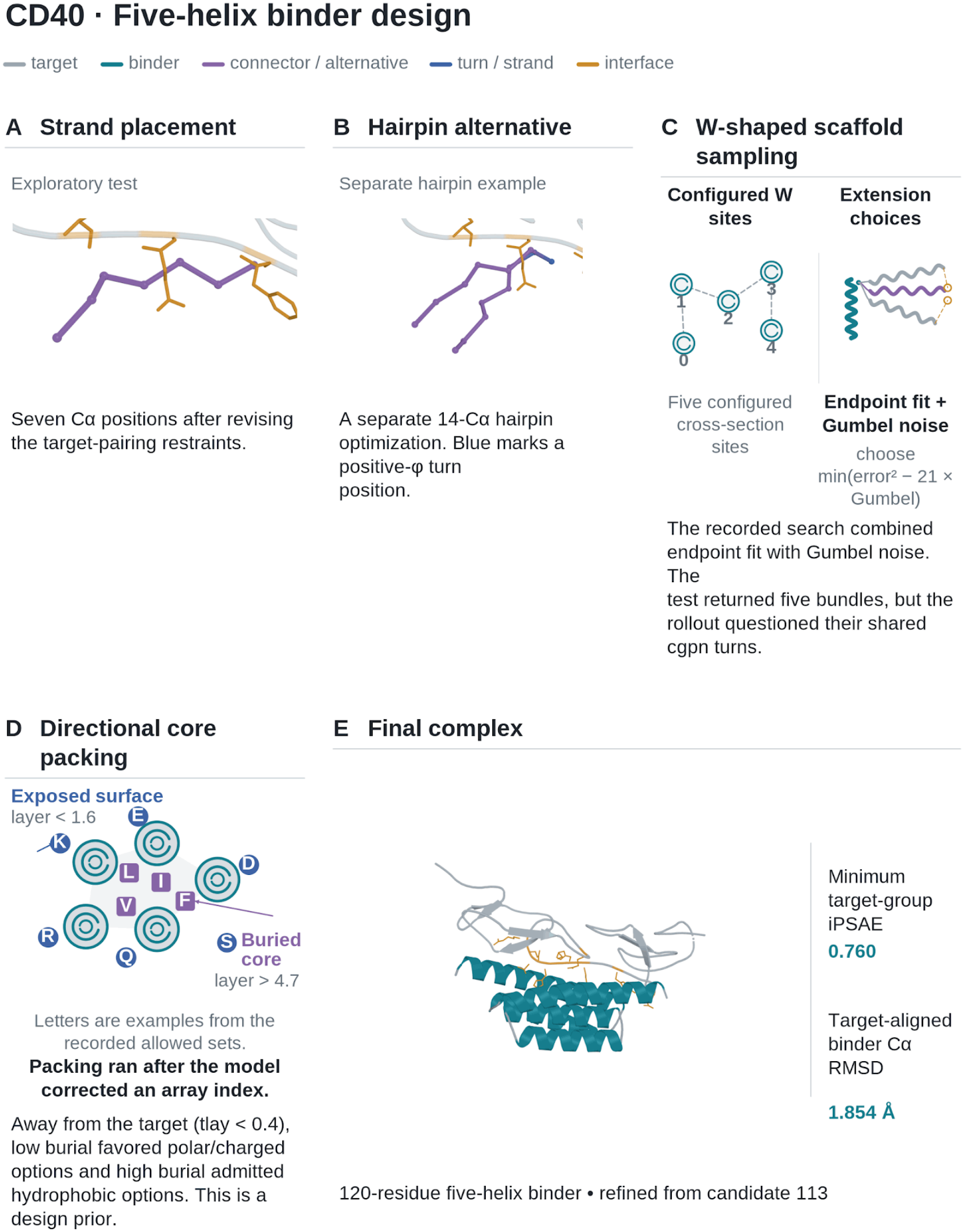

#### G.1.2 Motif Scaffolding

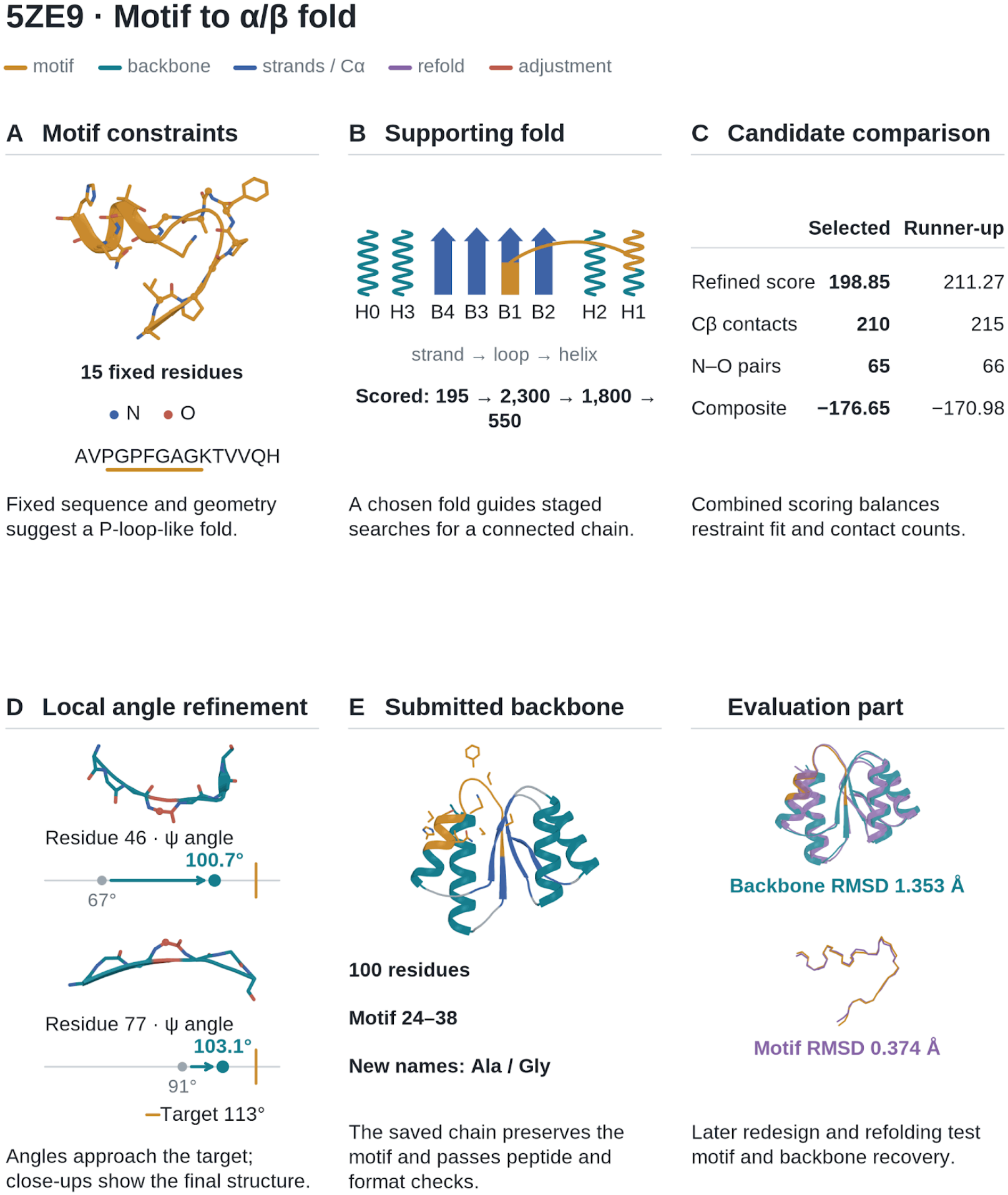

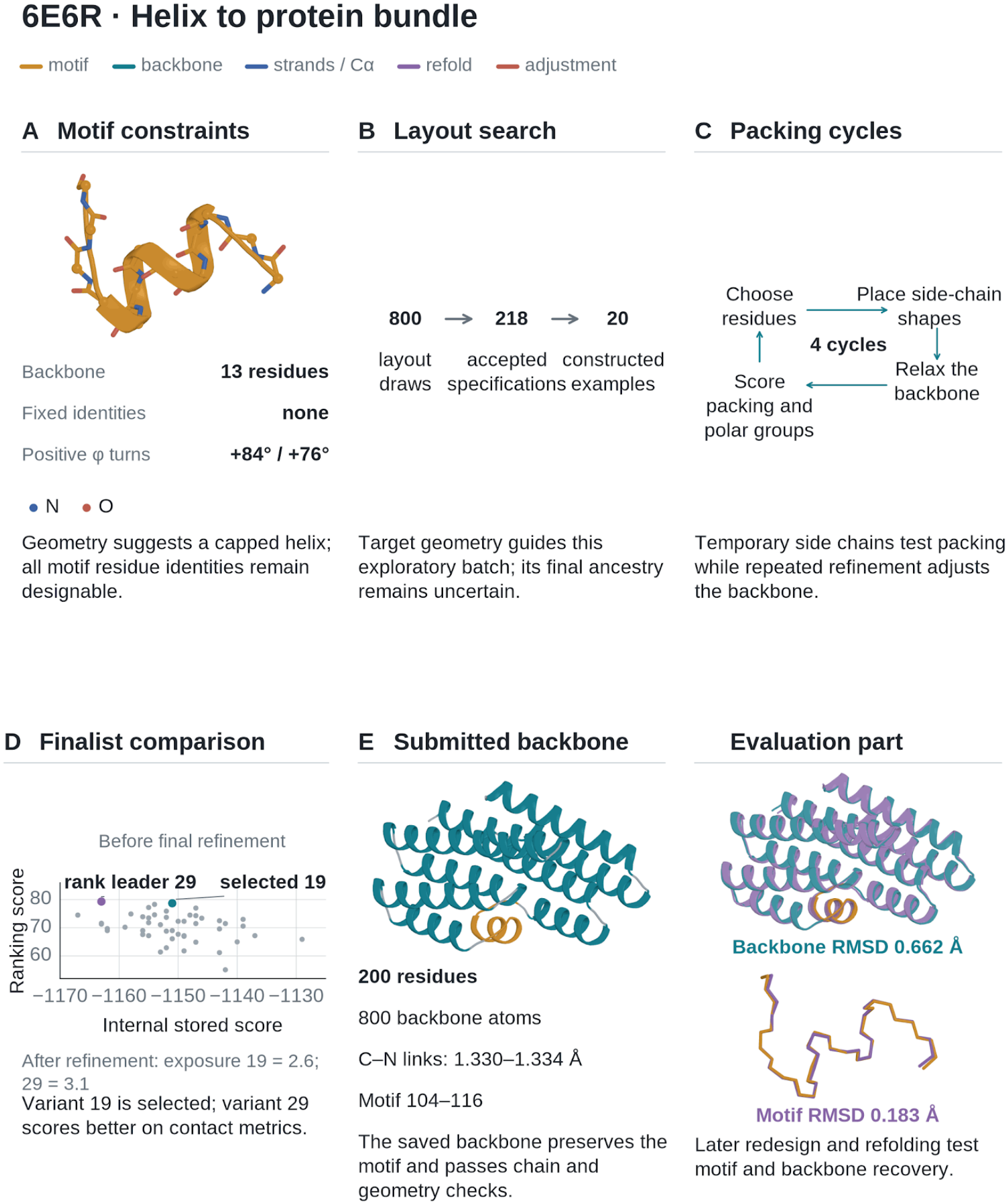

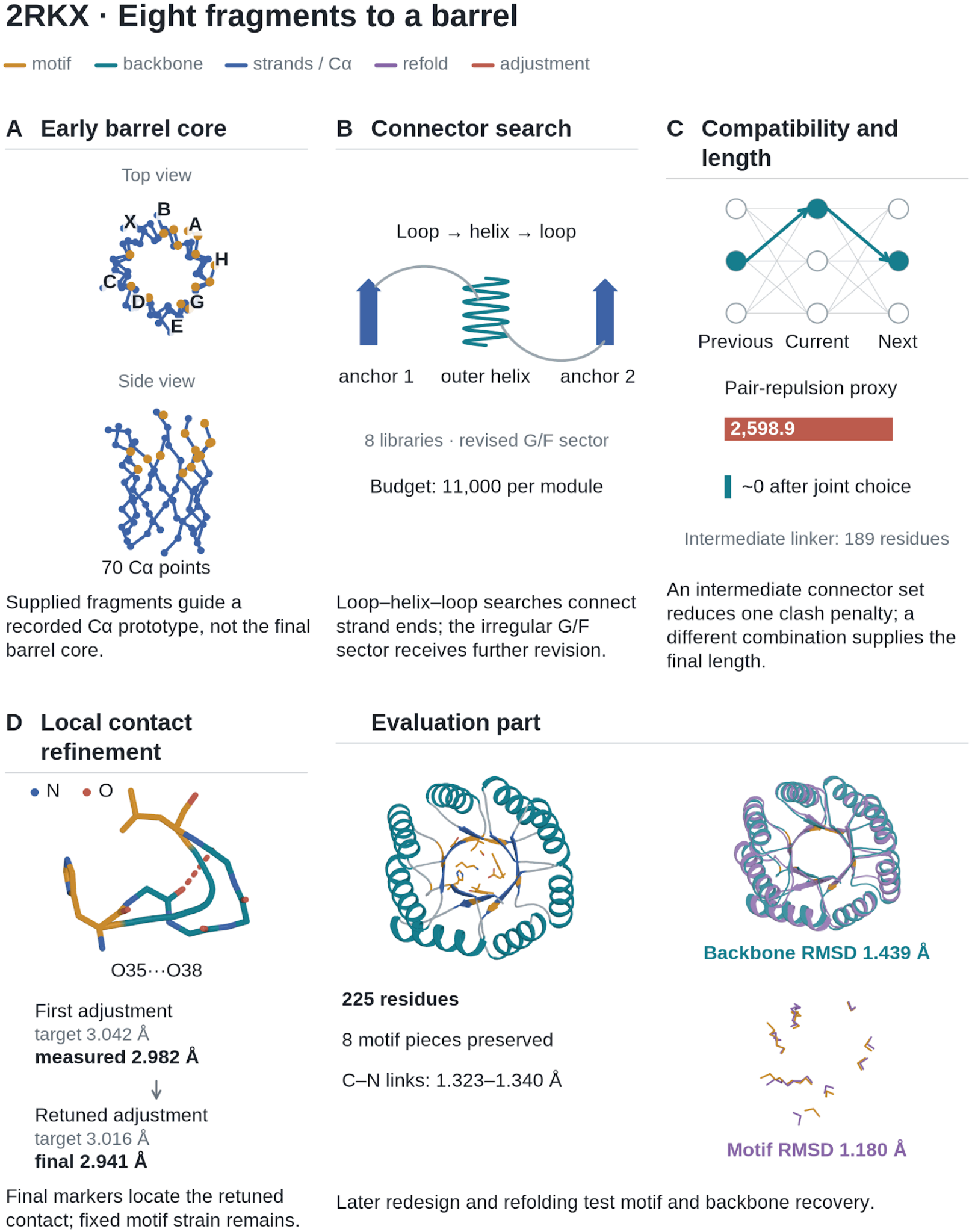

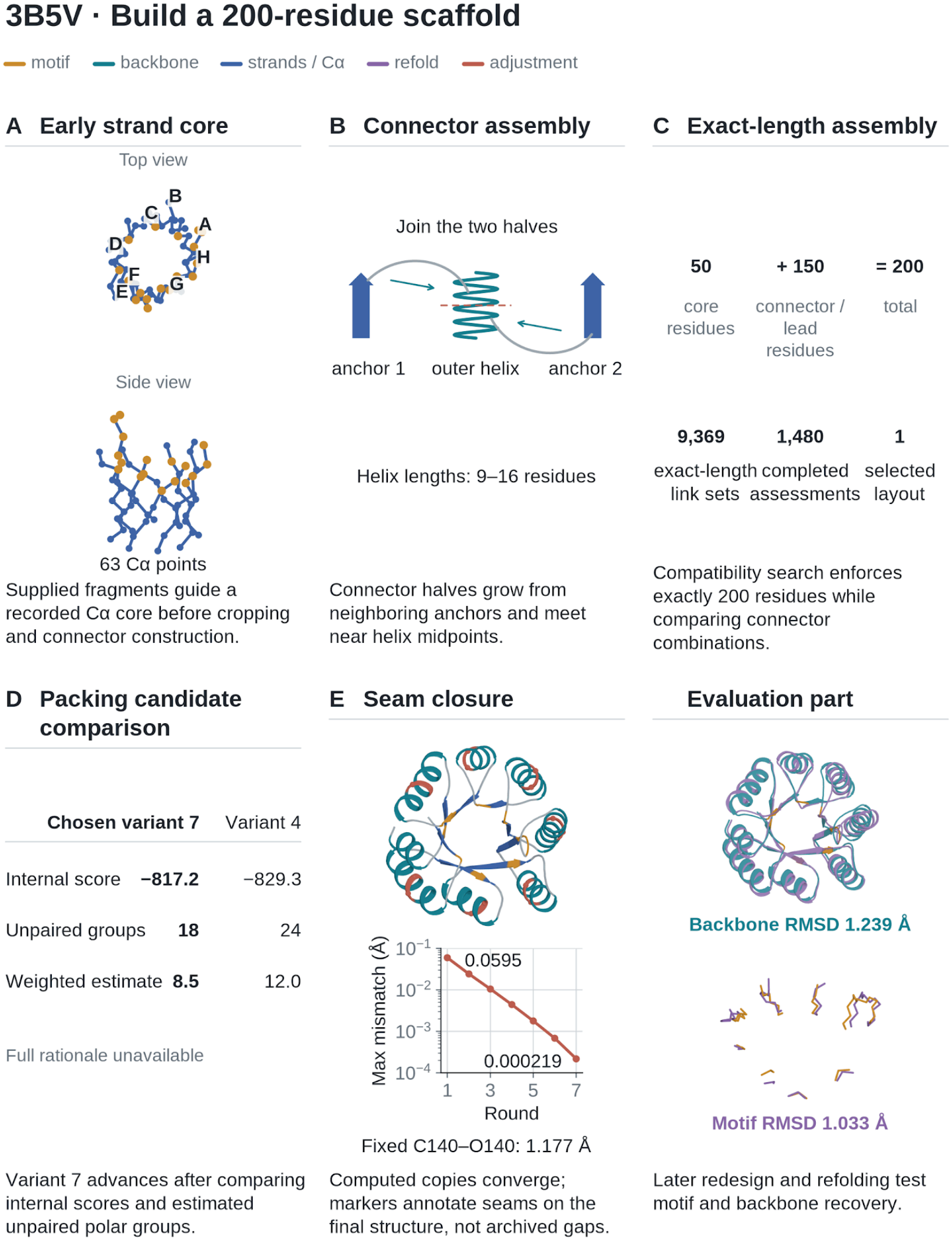

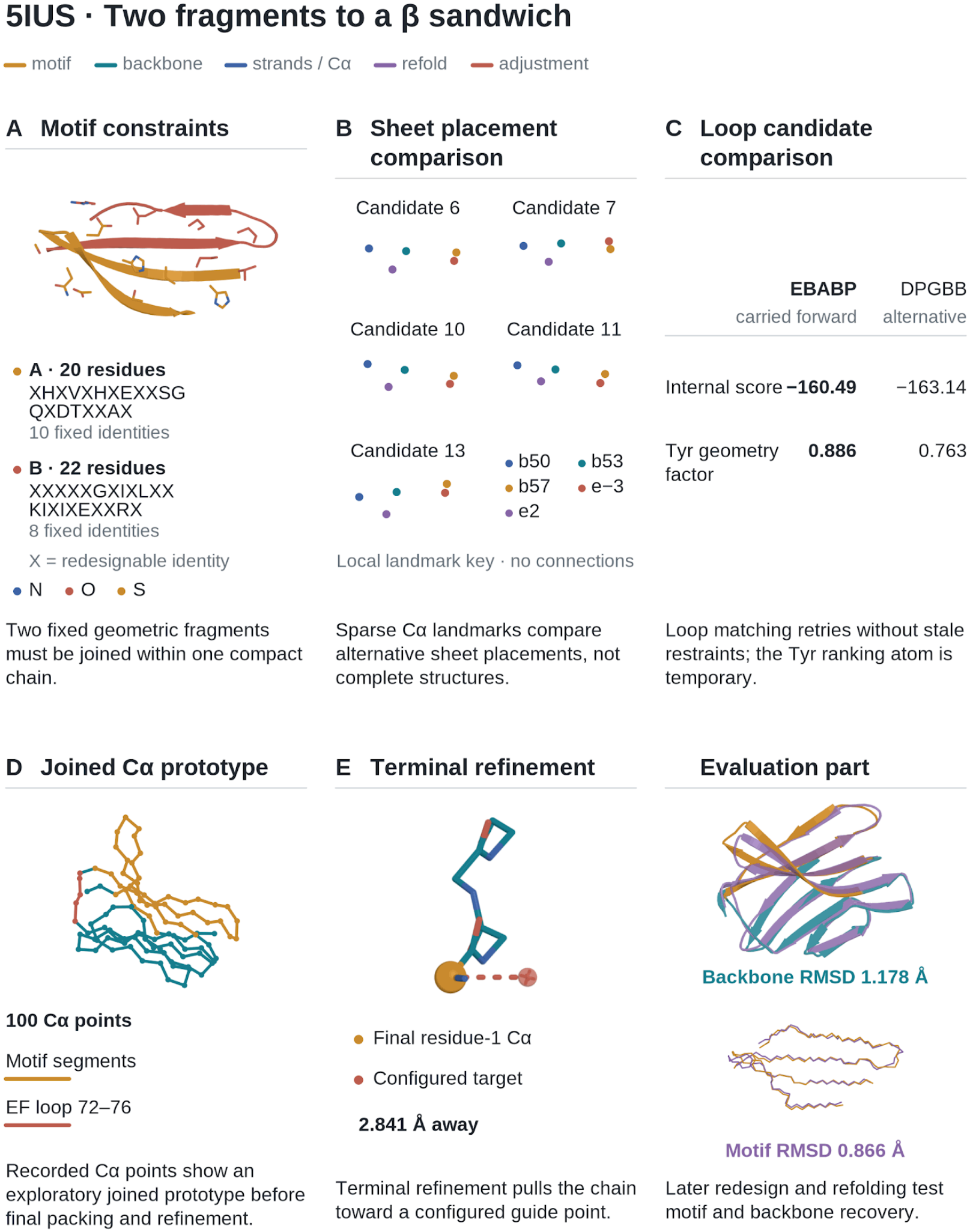

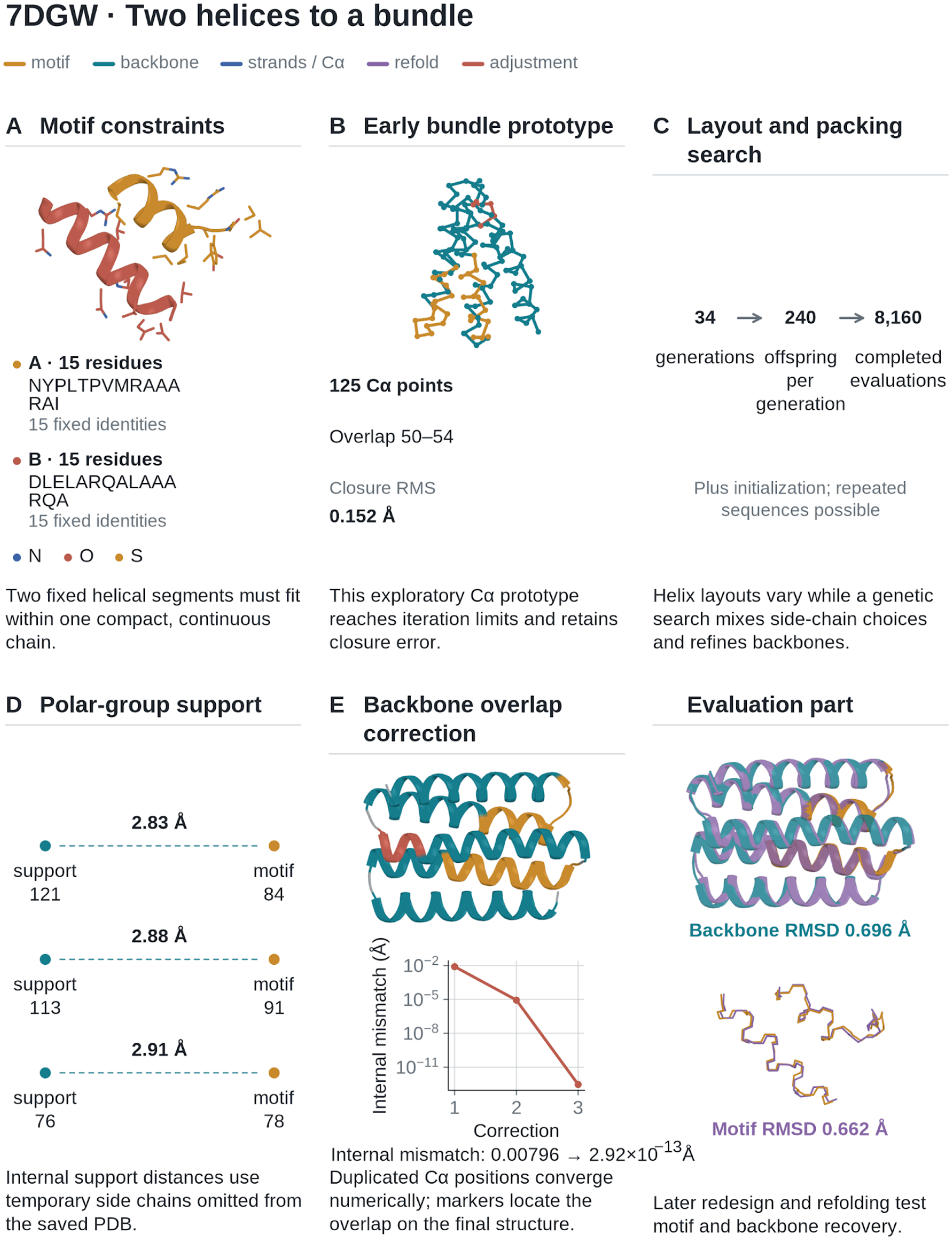

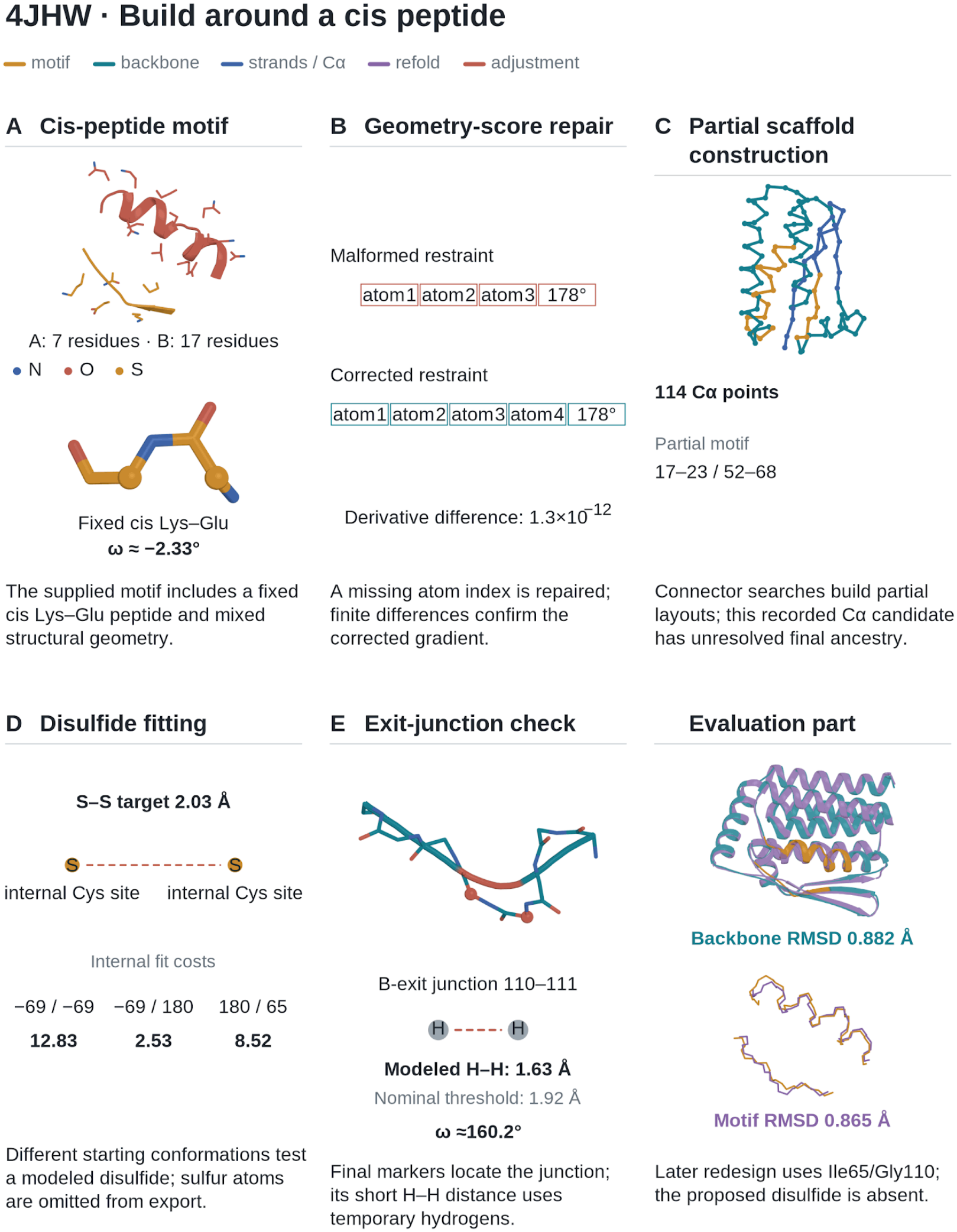

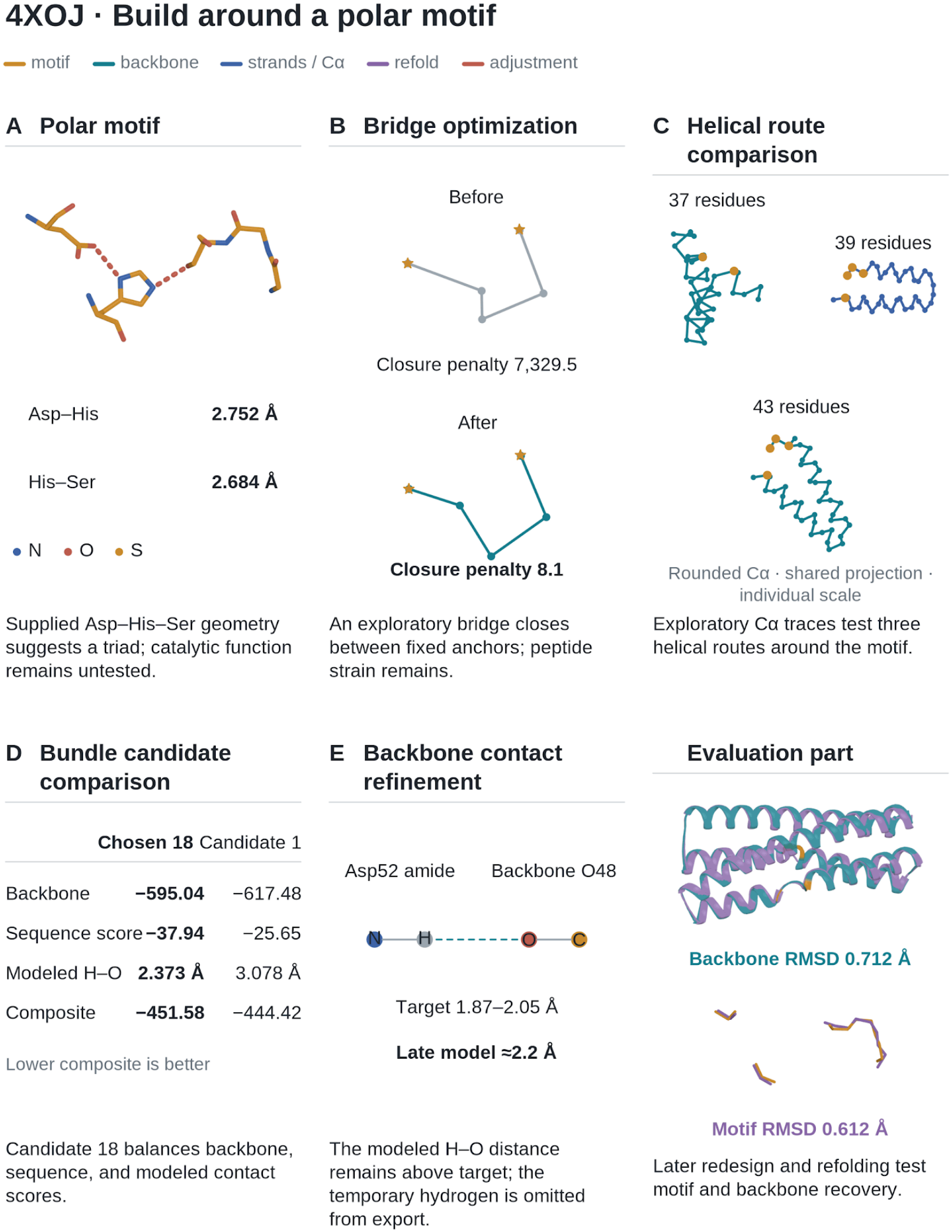

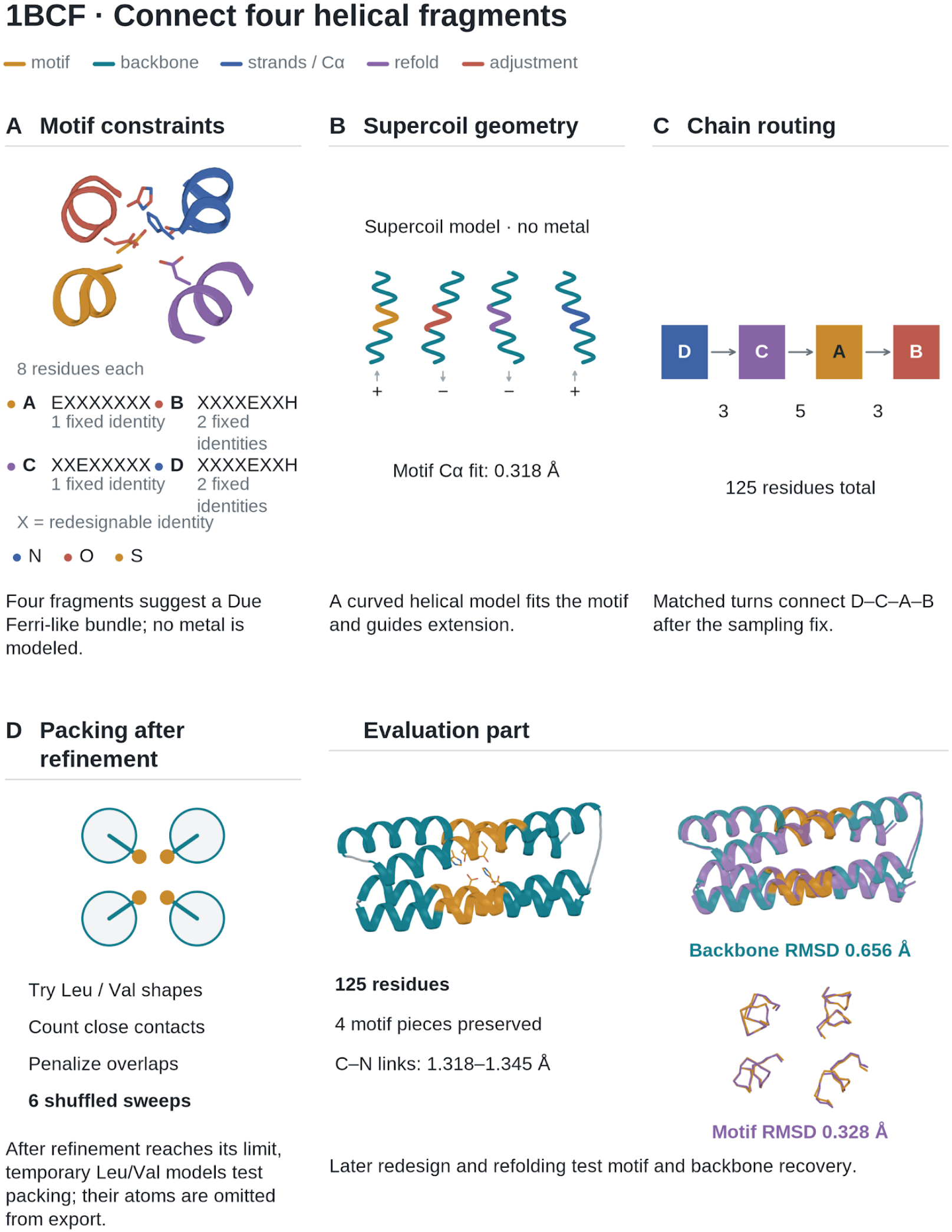

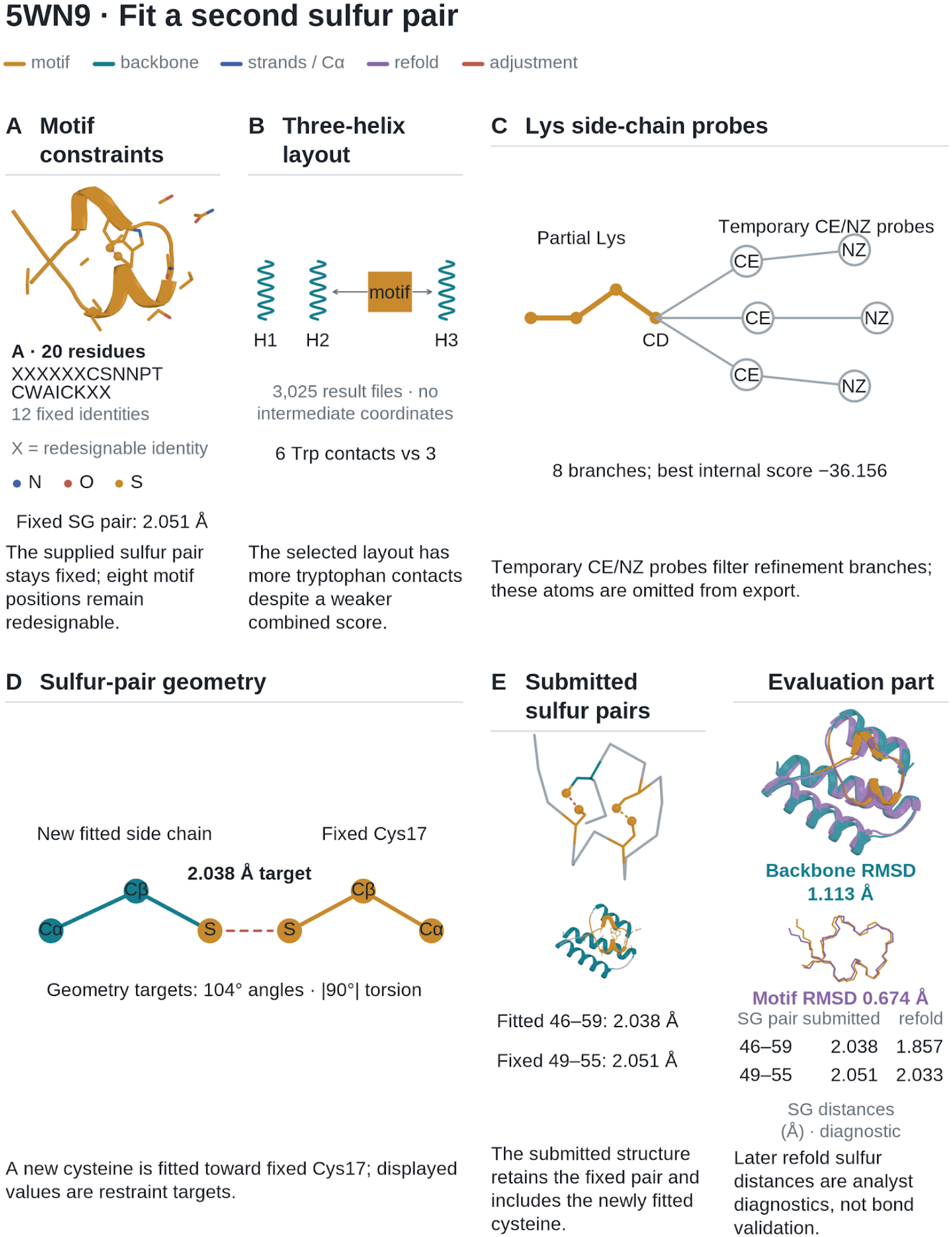

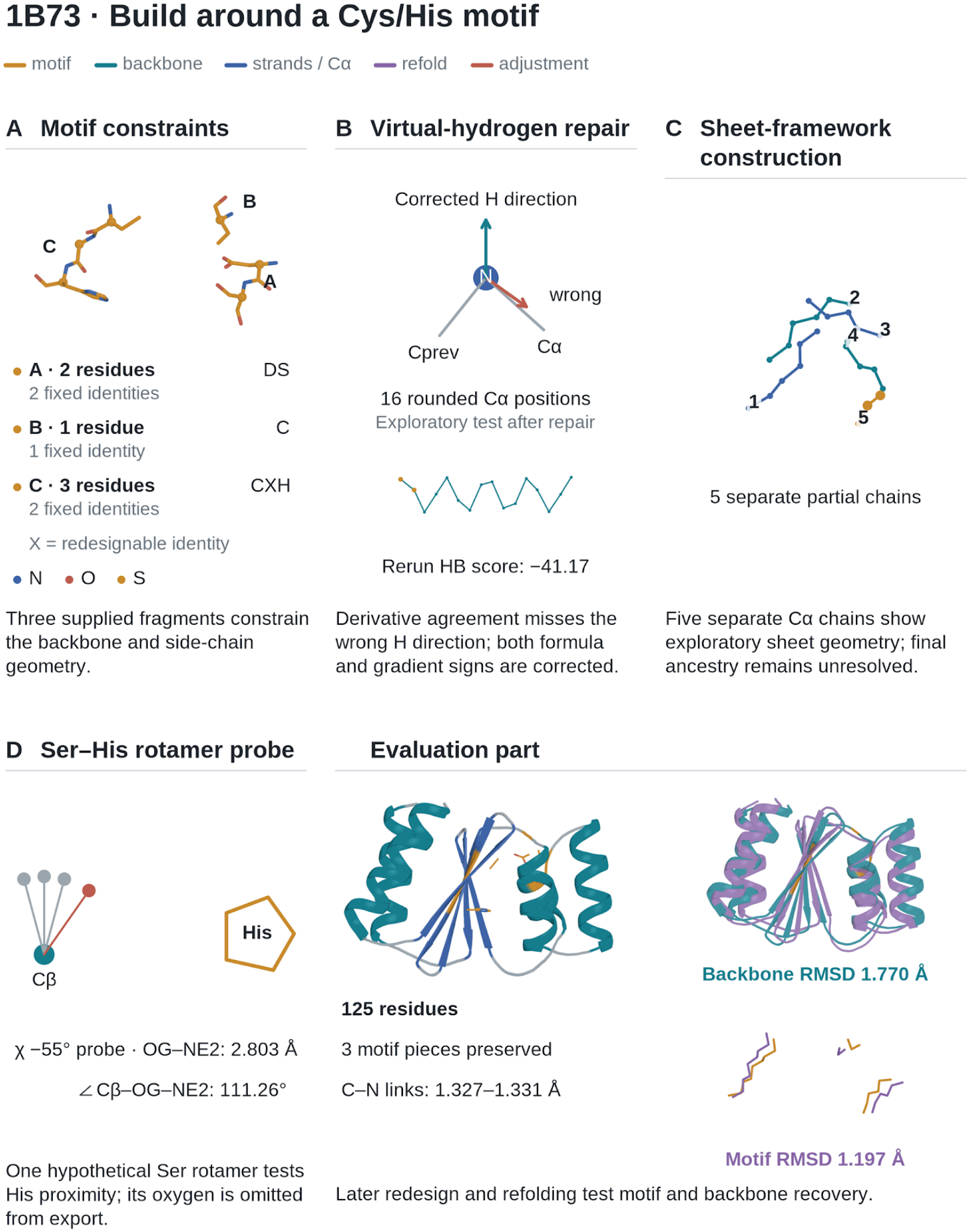

#### G.1.3 Topology-Conditioned Backbone Design

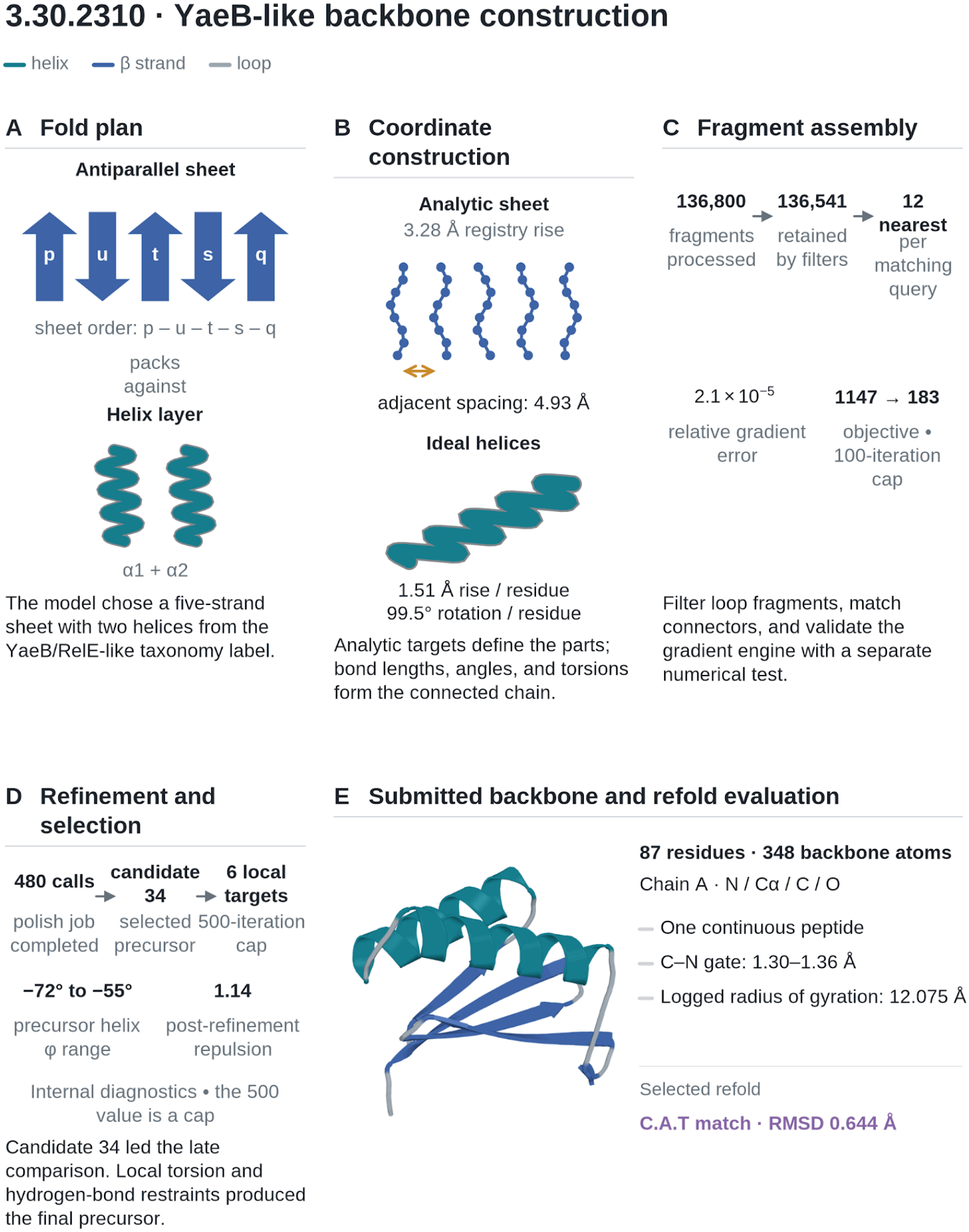

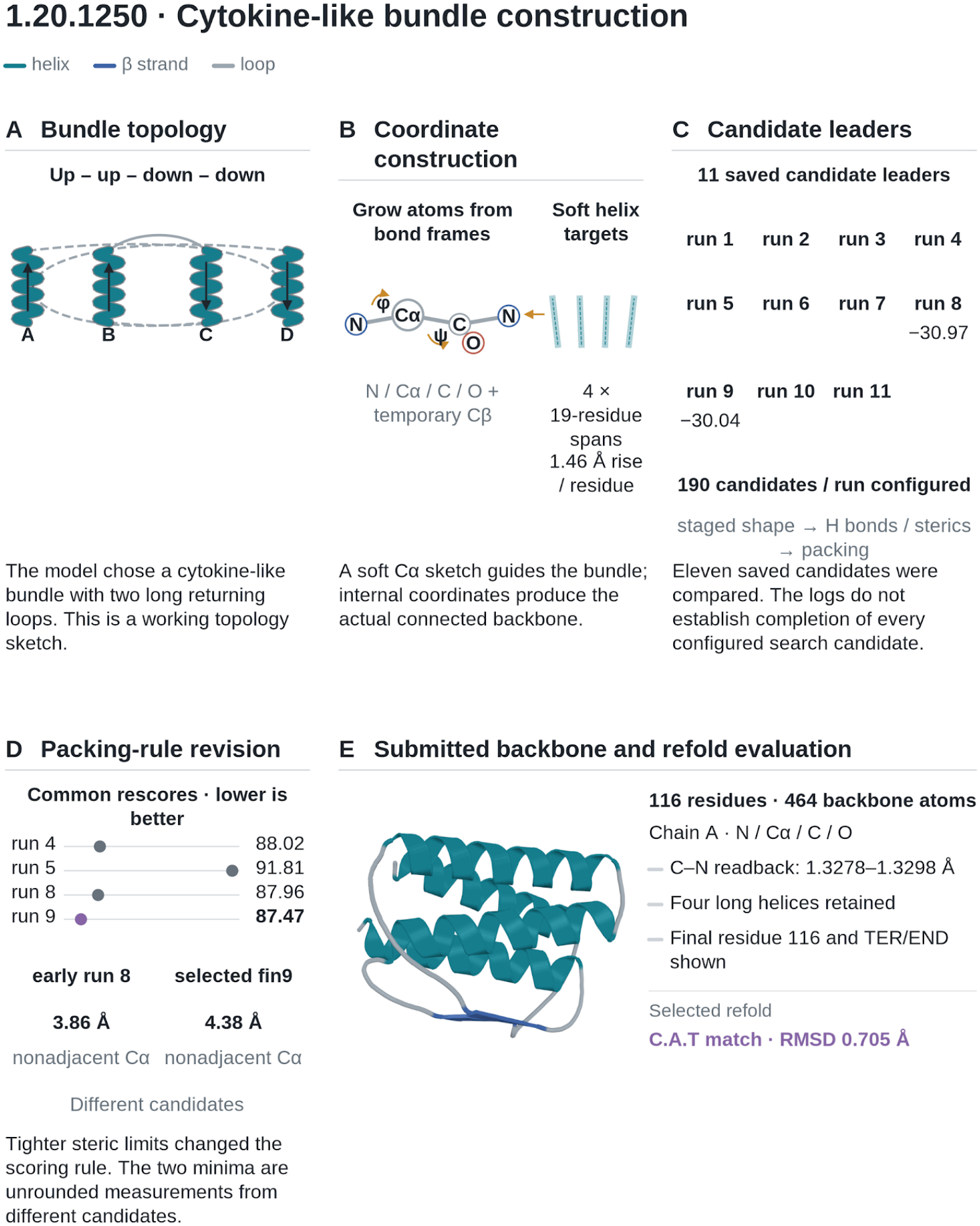

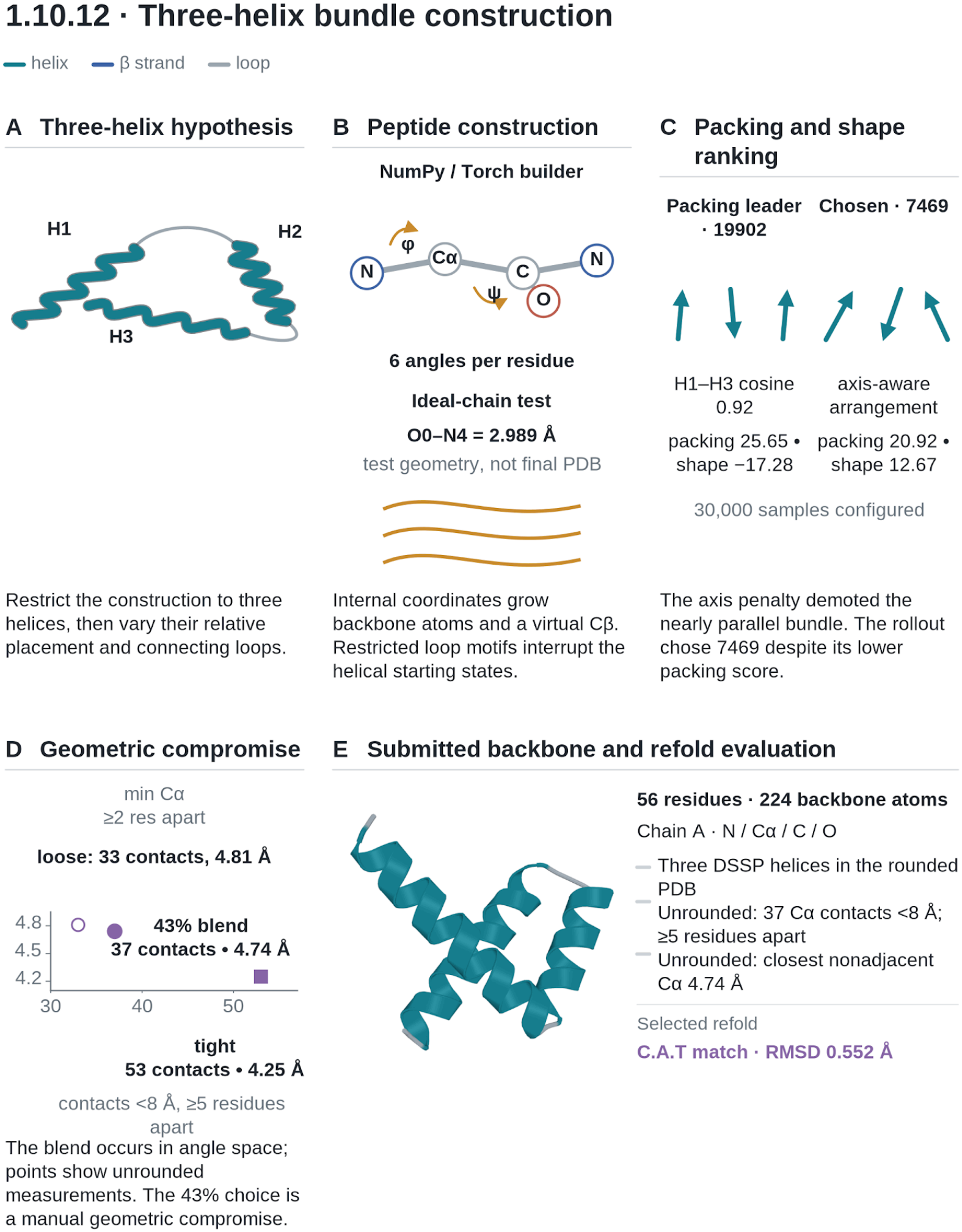

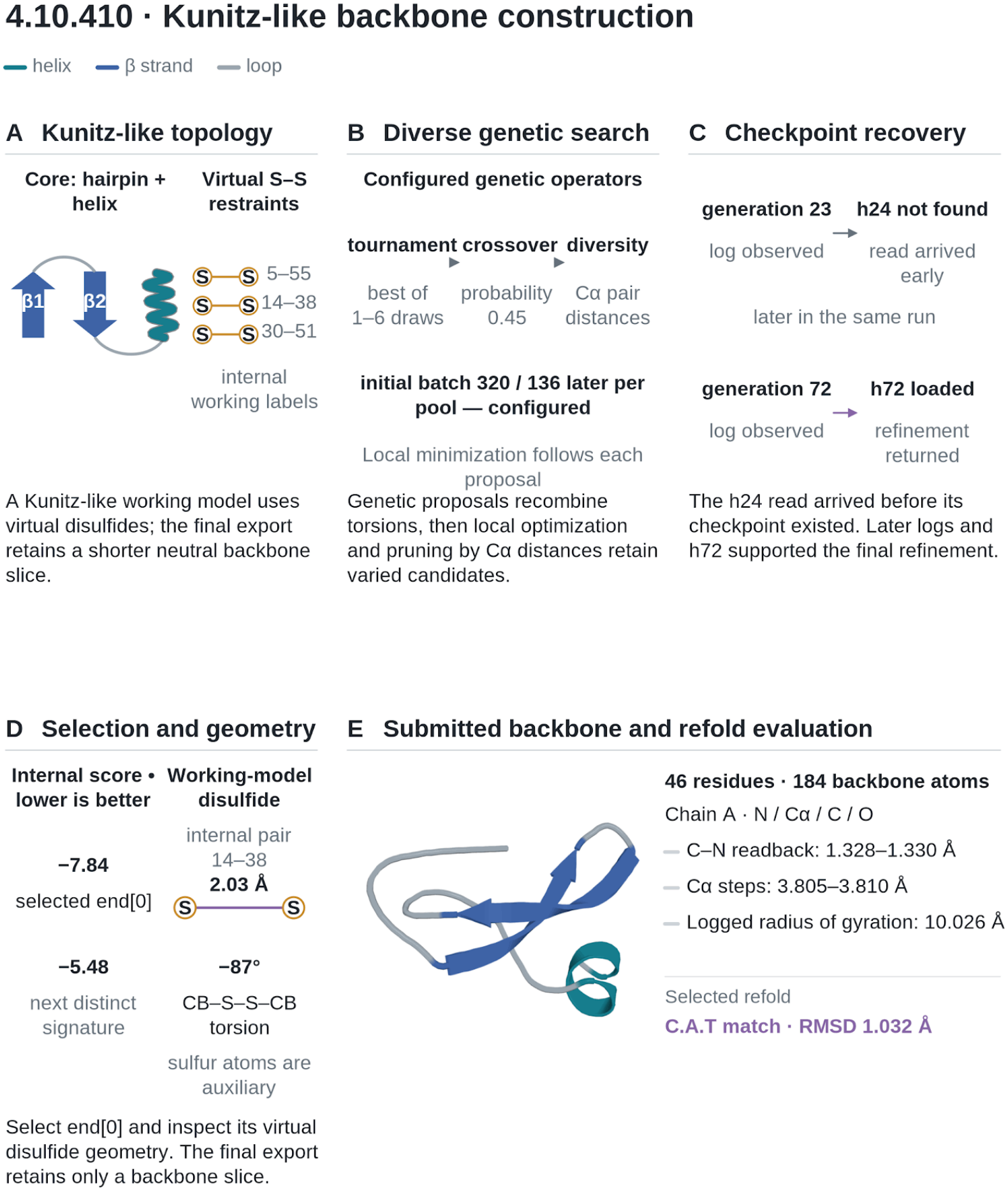

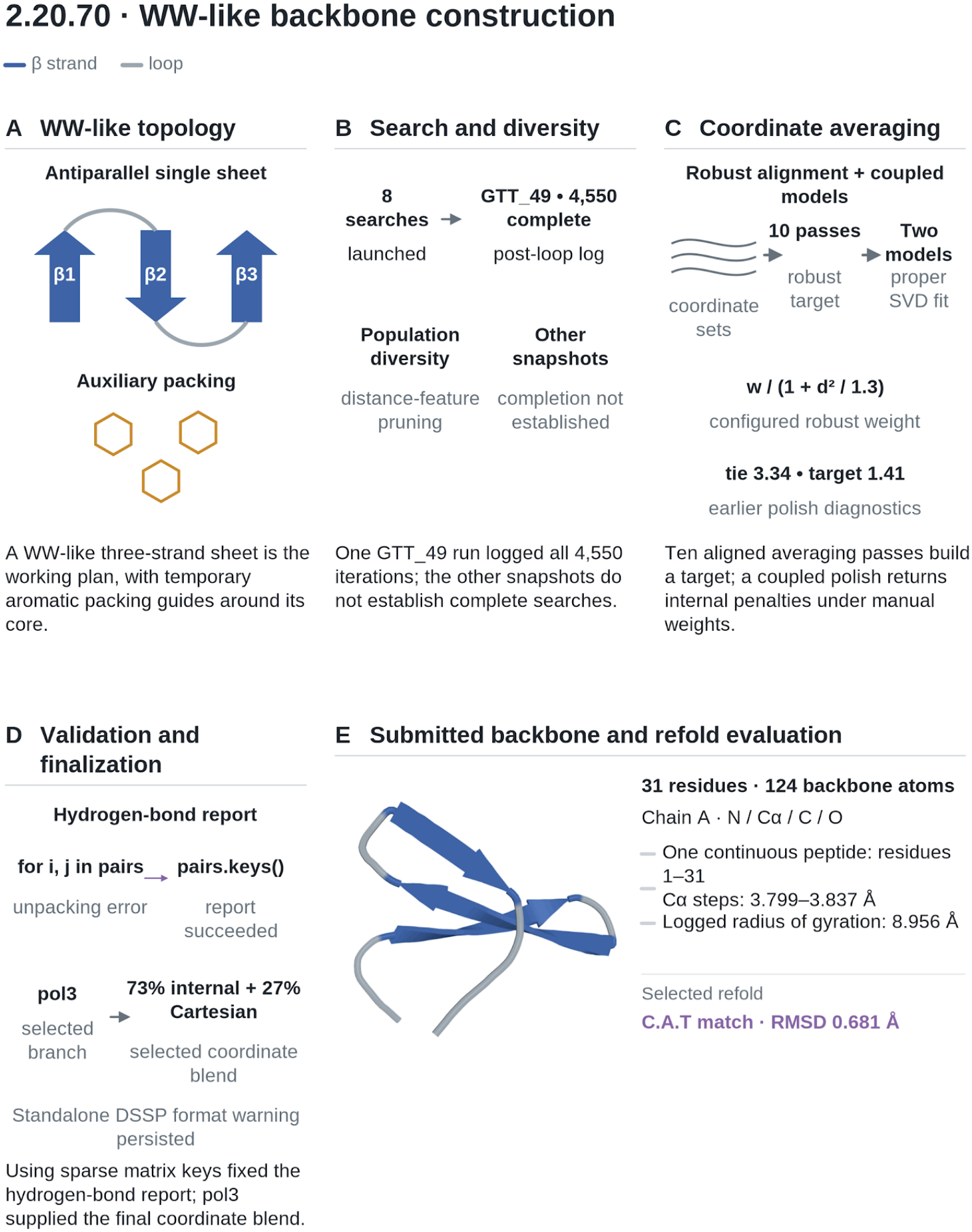

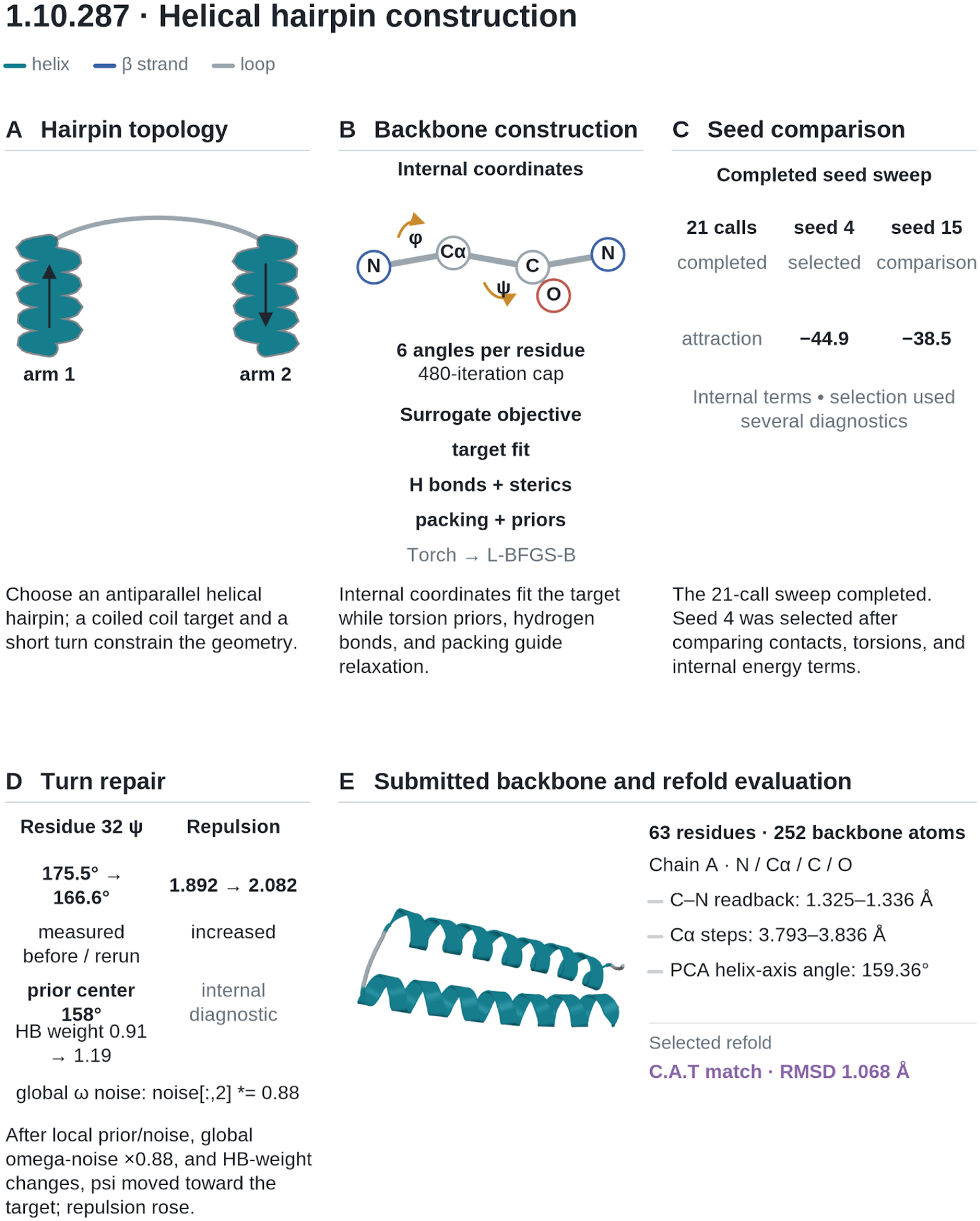

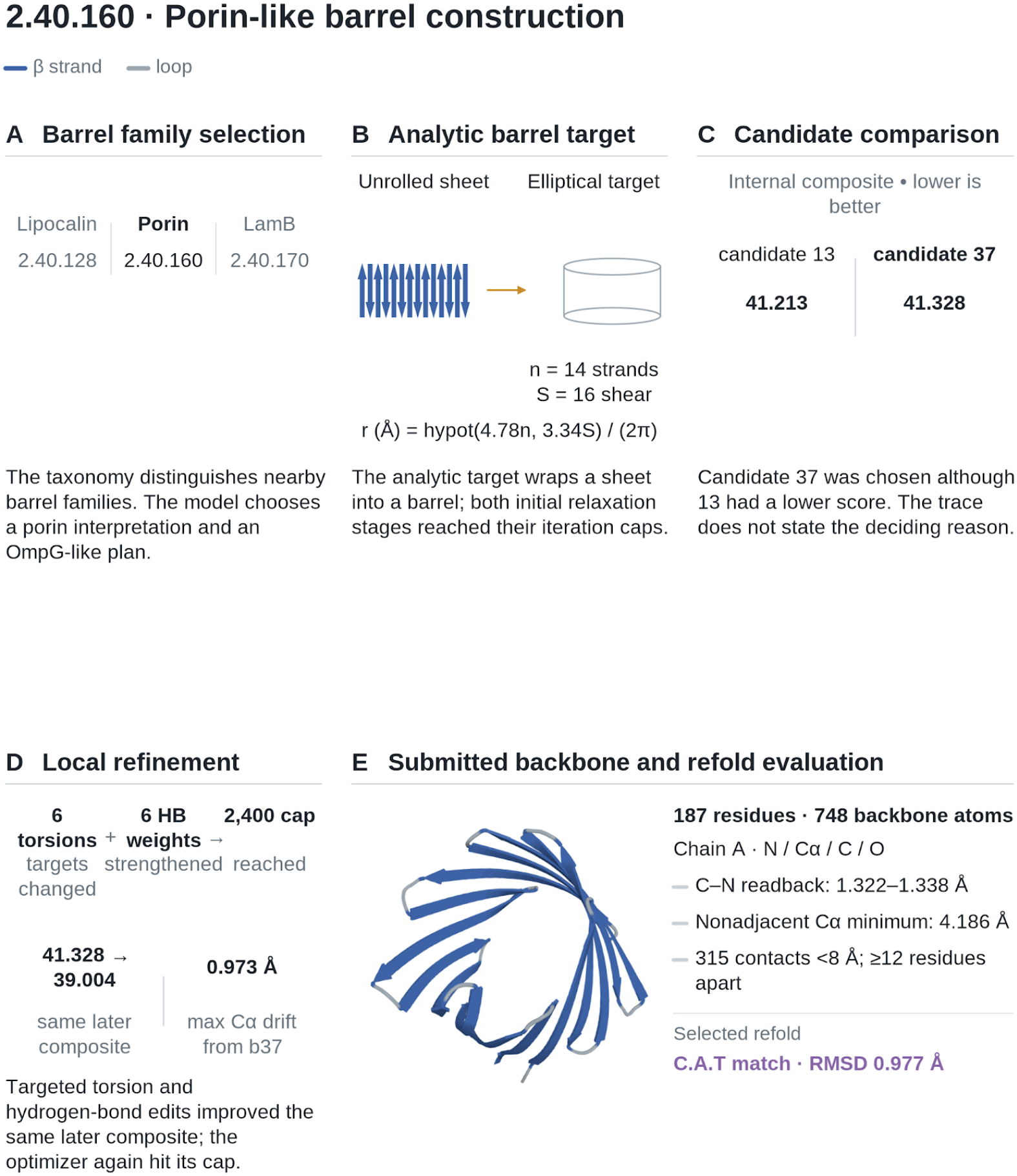

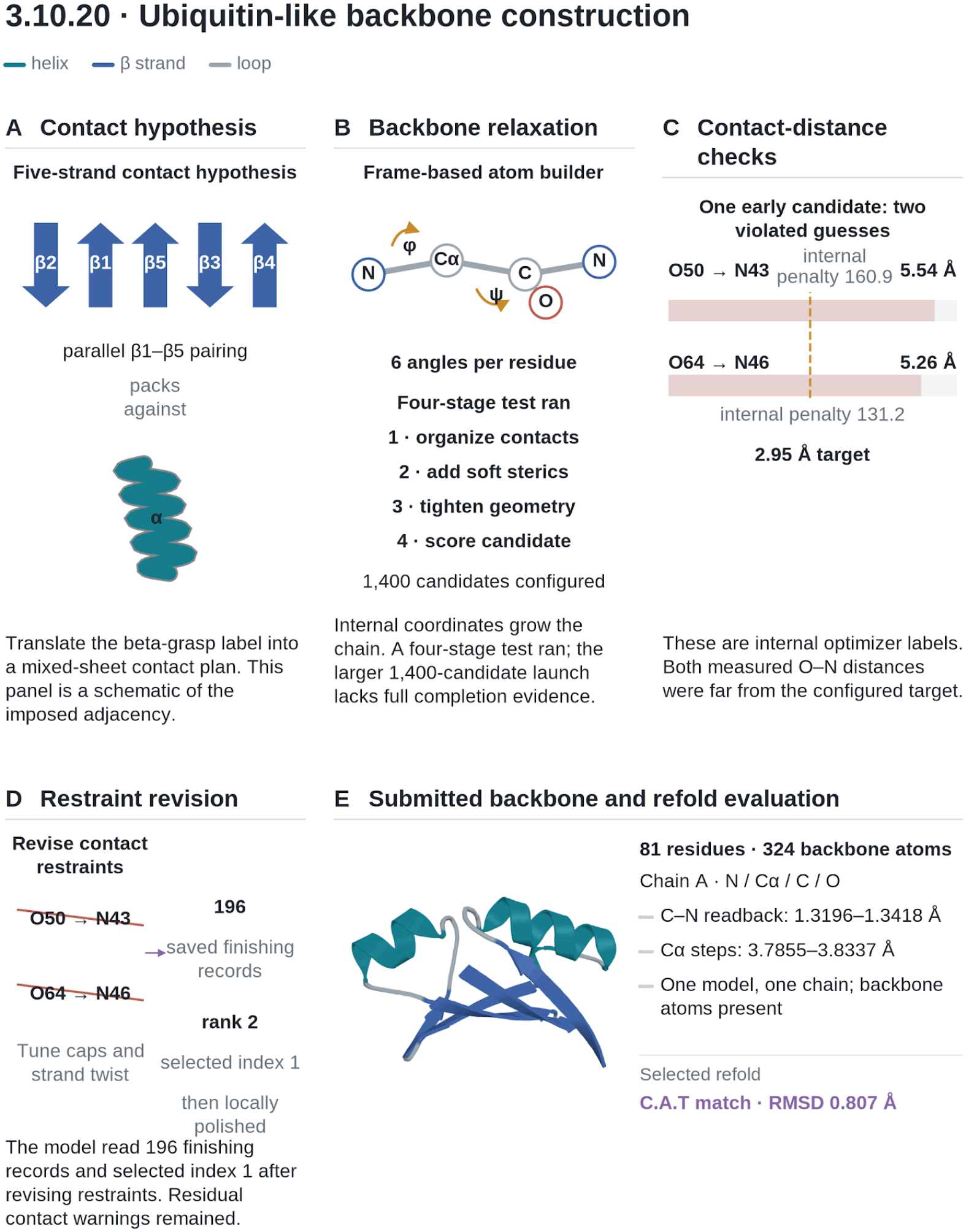

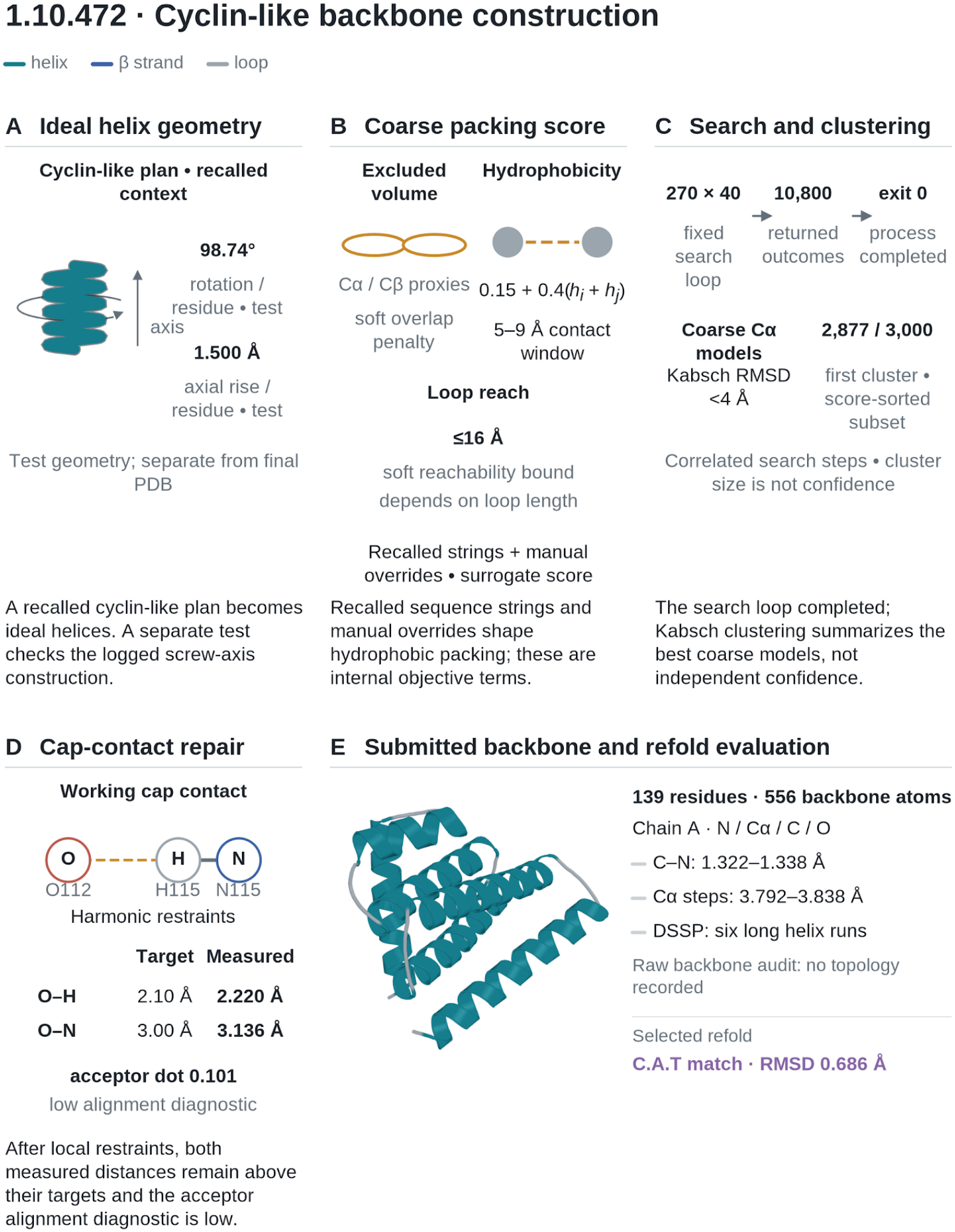

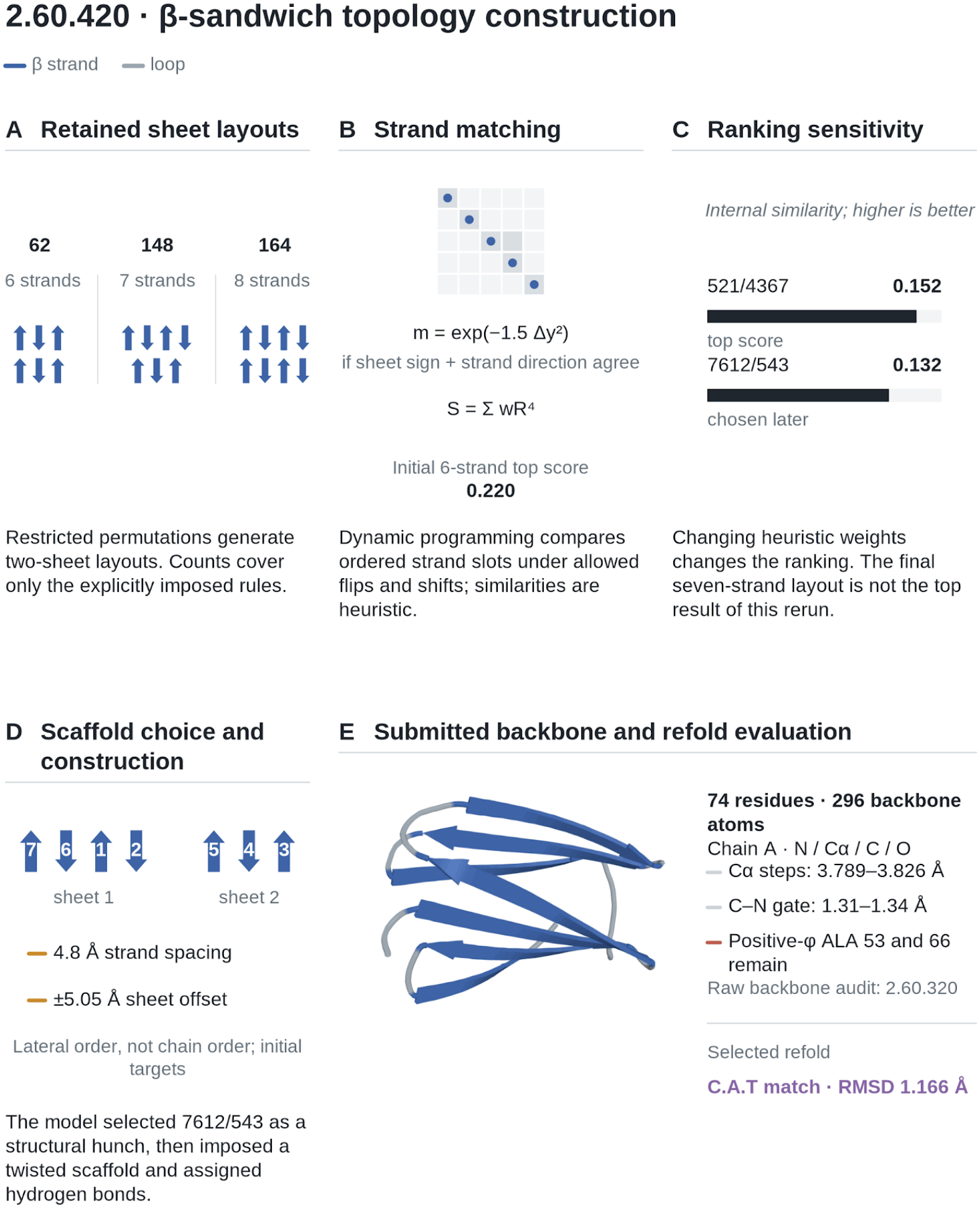

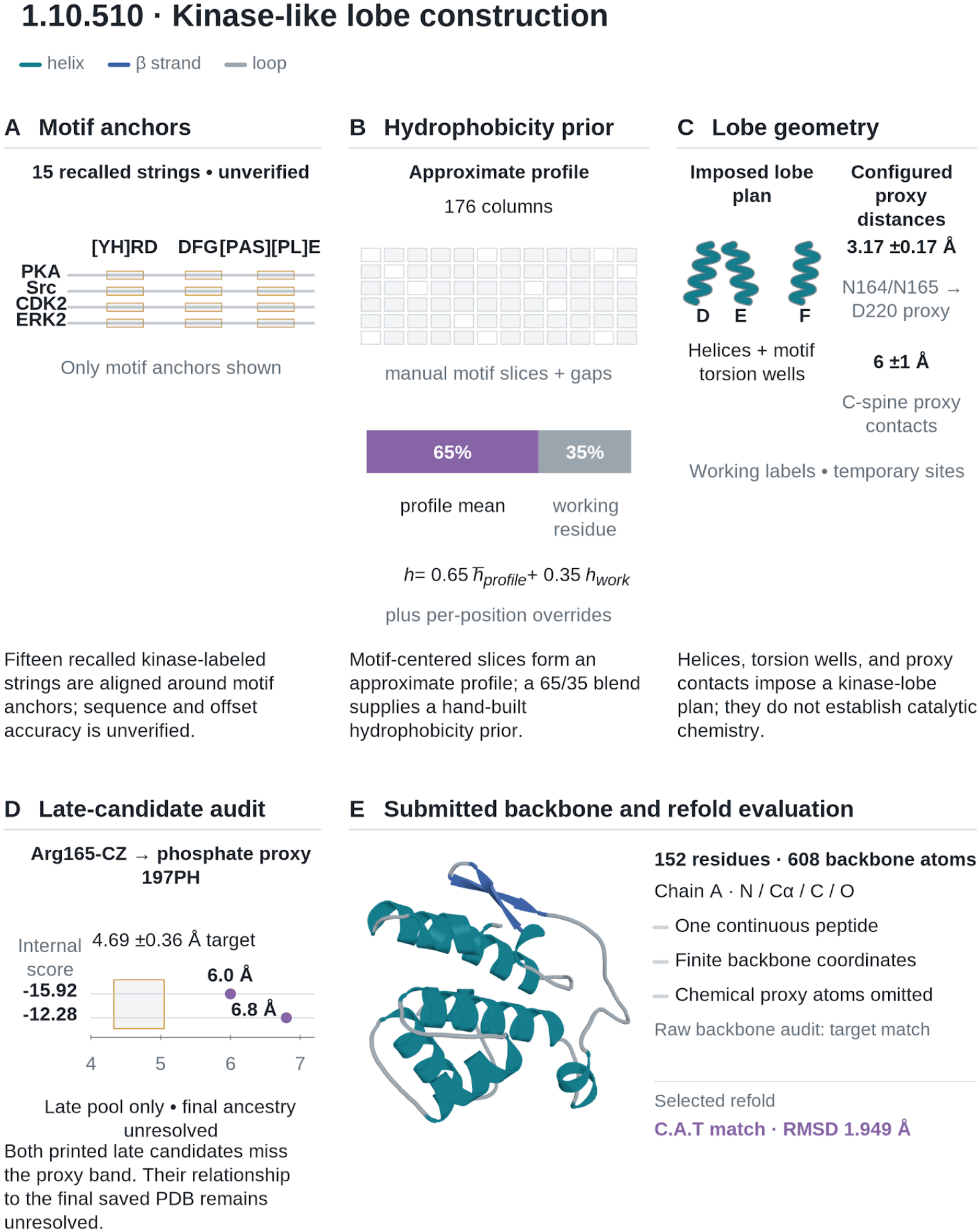

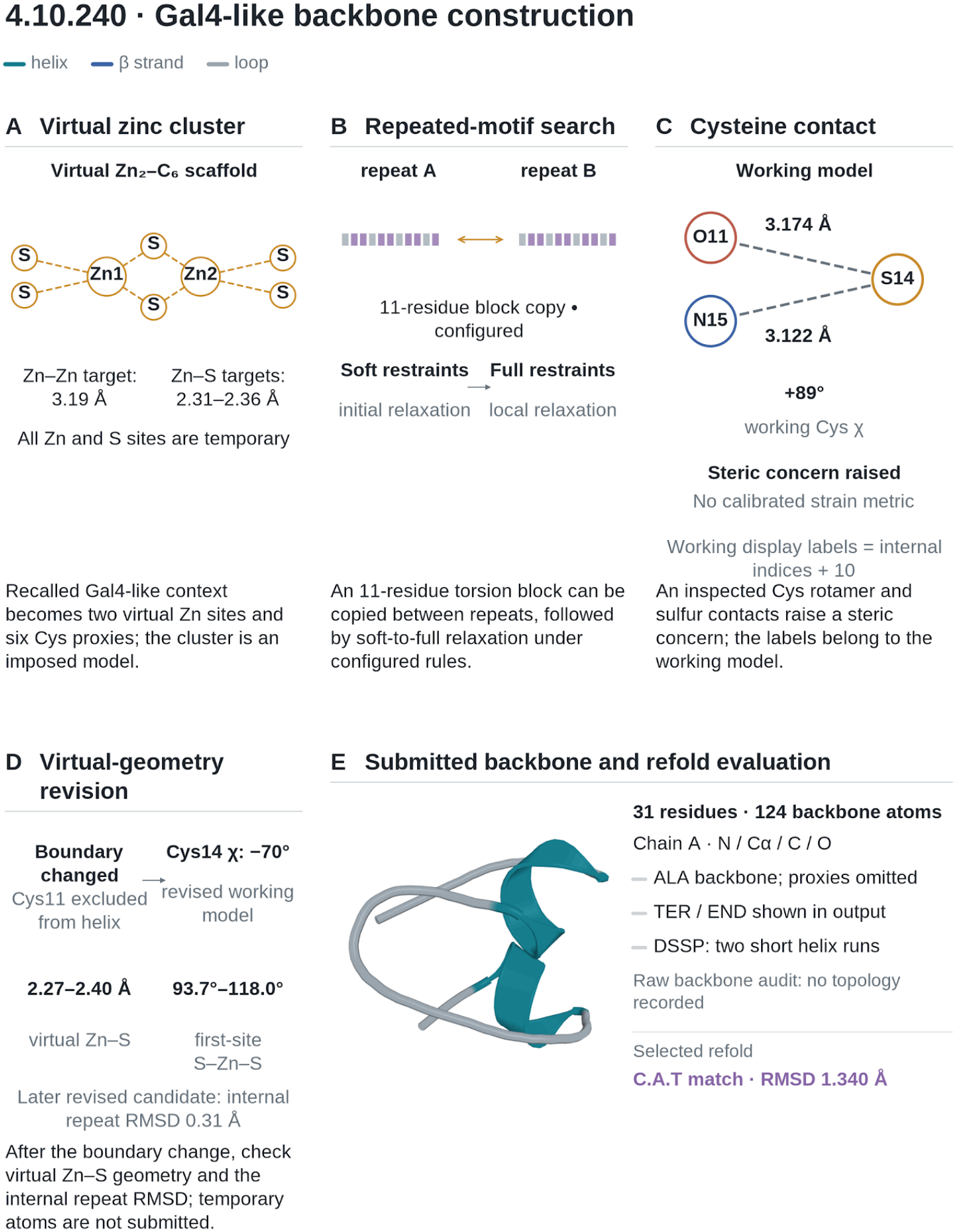

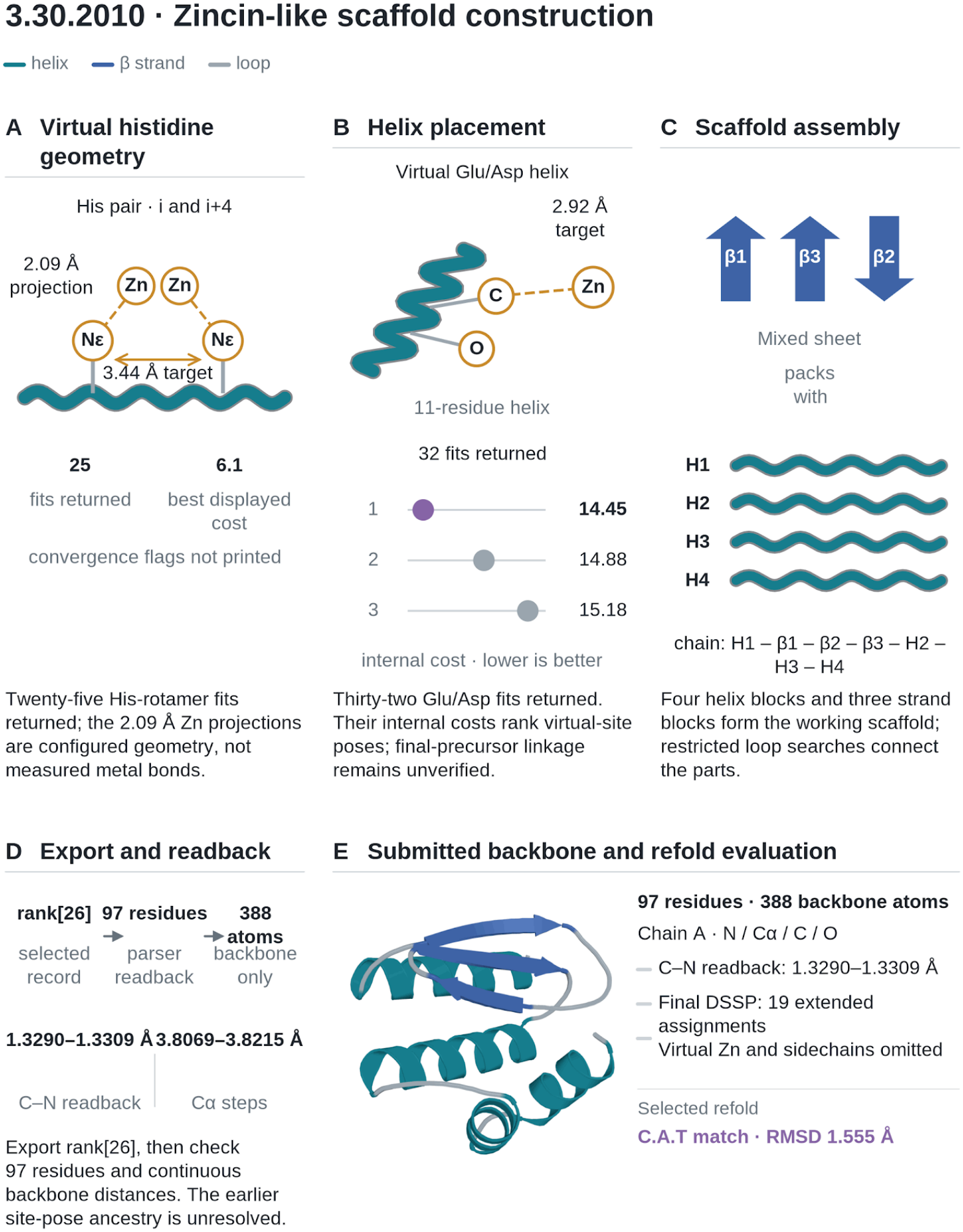

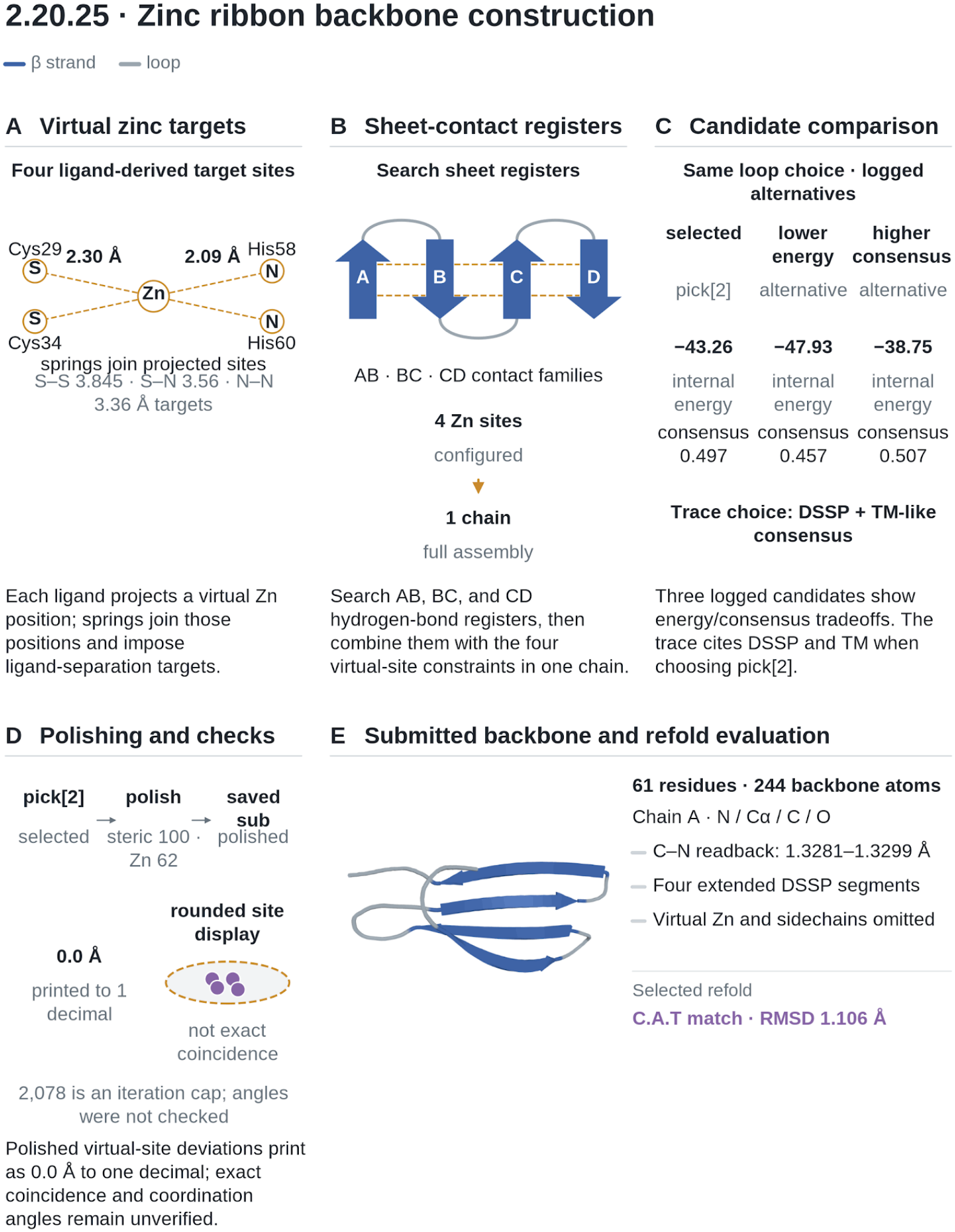

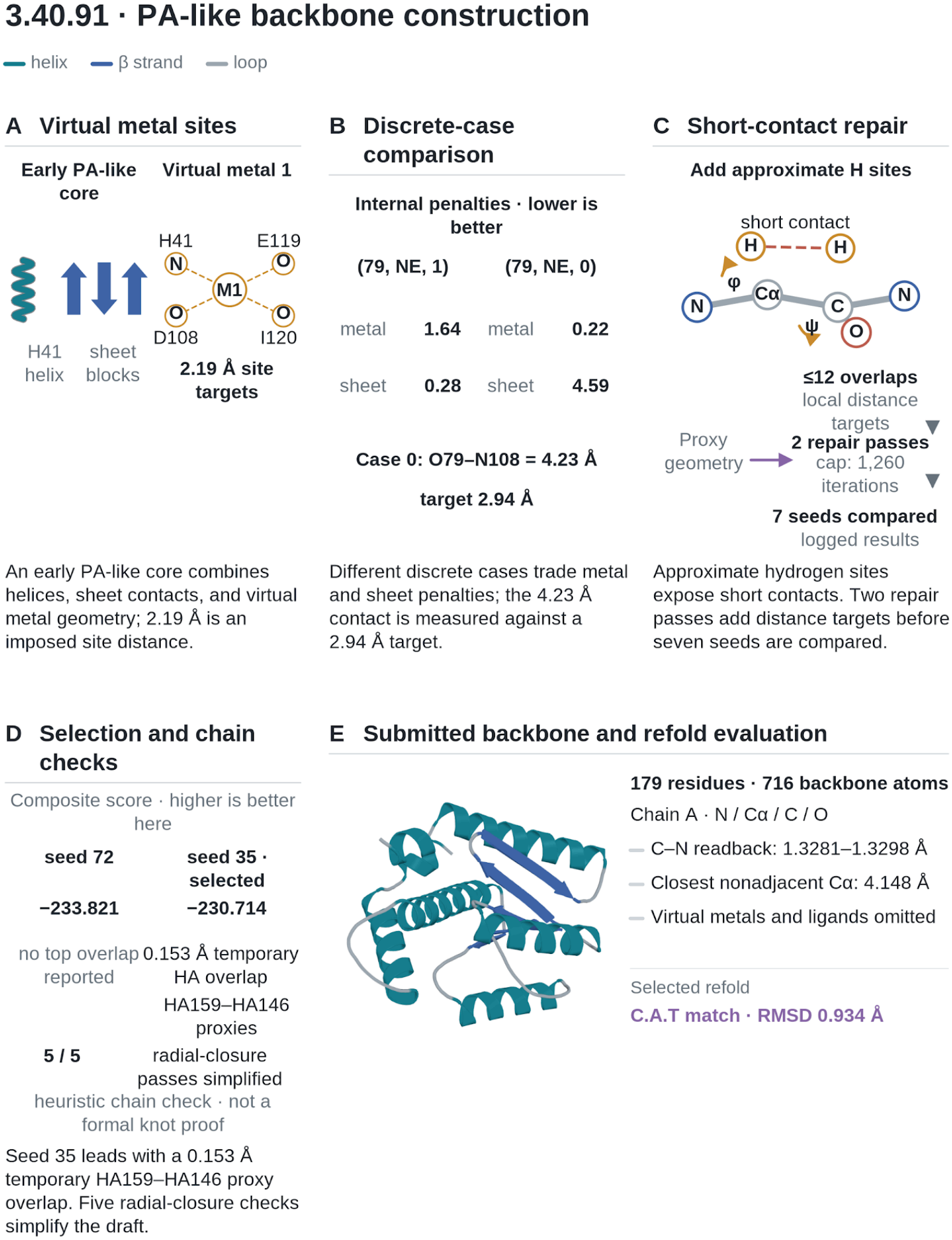

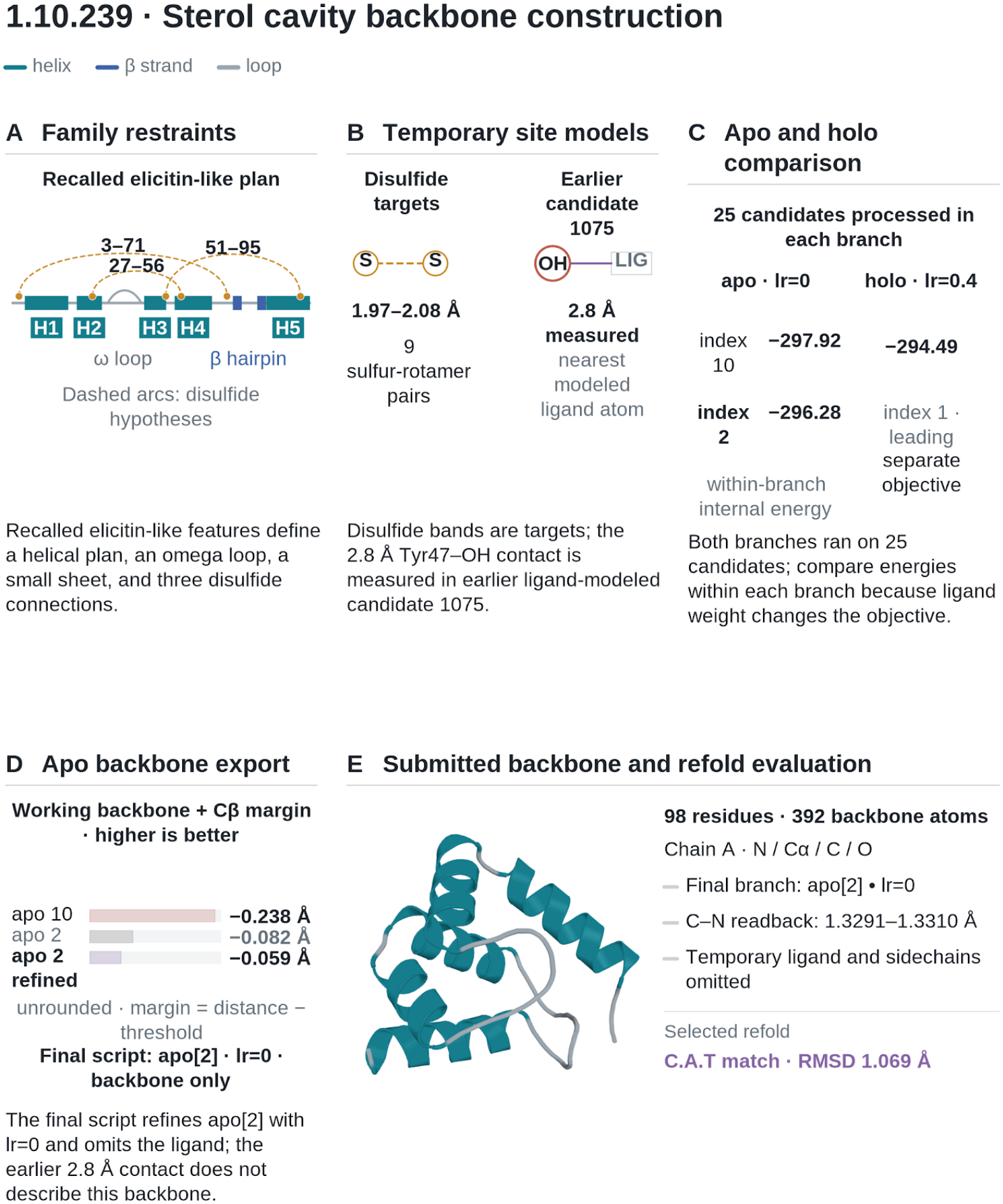

### G.2 Sequence Design

#### G.2.1 Protein Inverse Folding

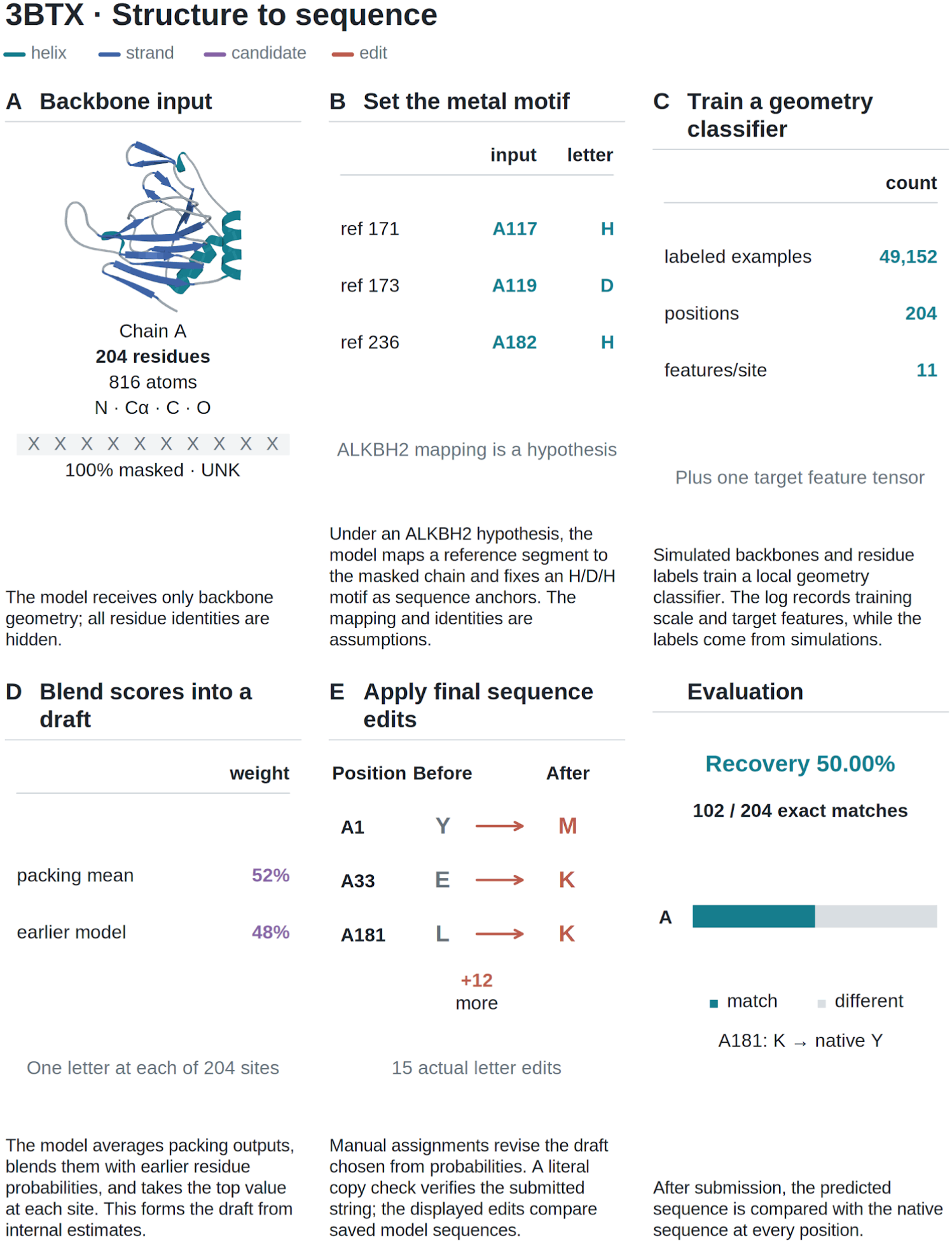

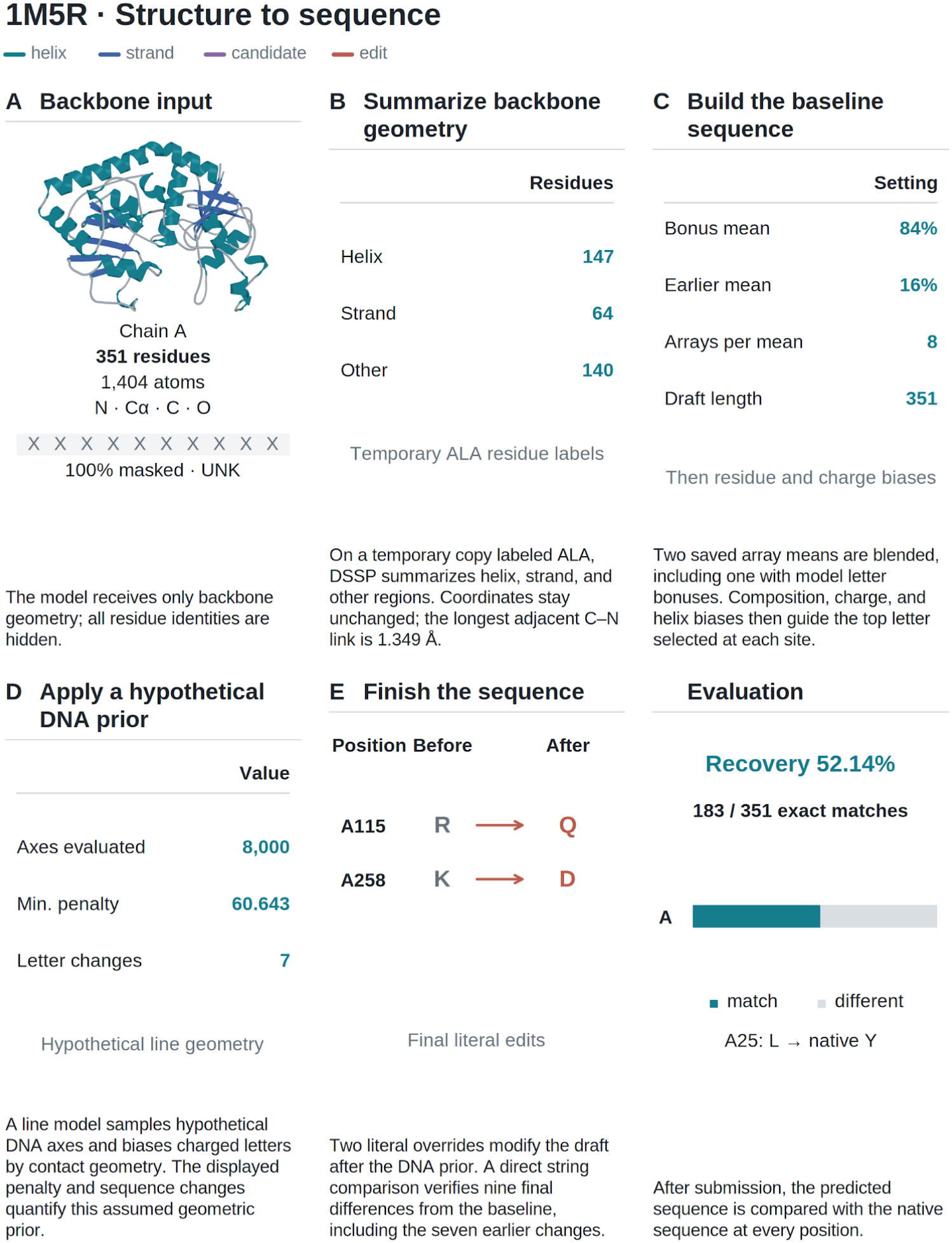

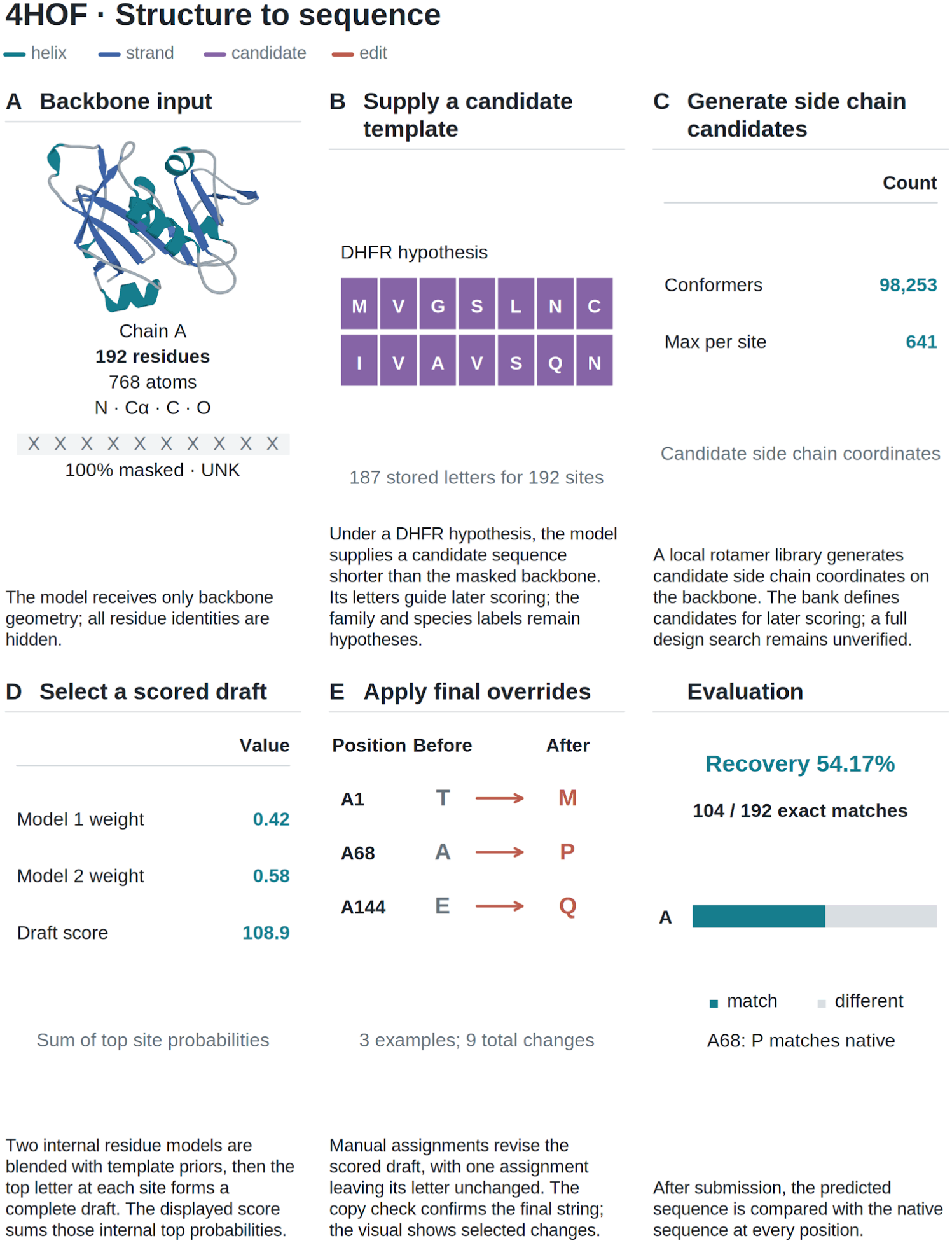

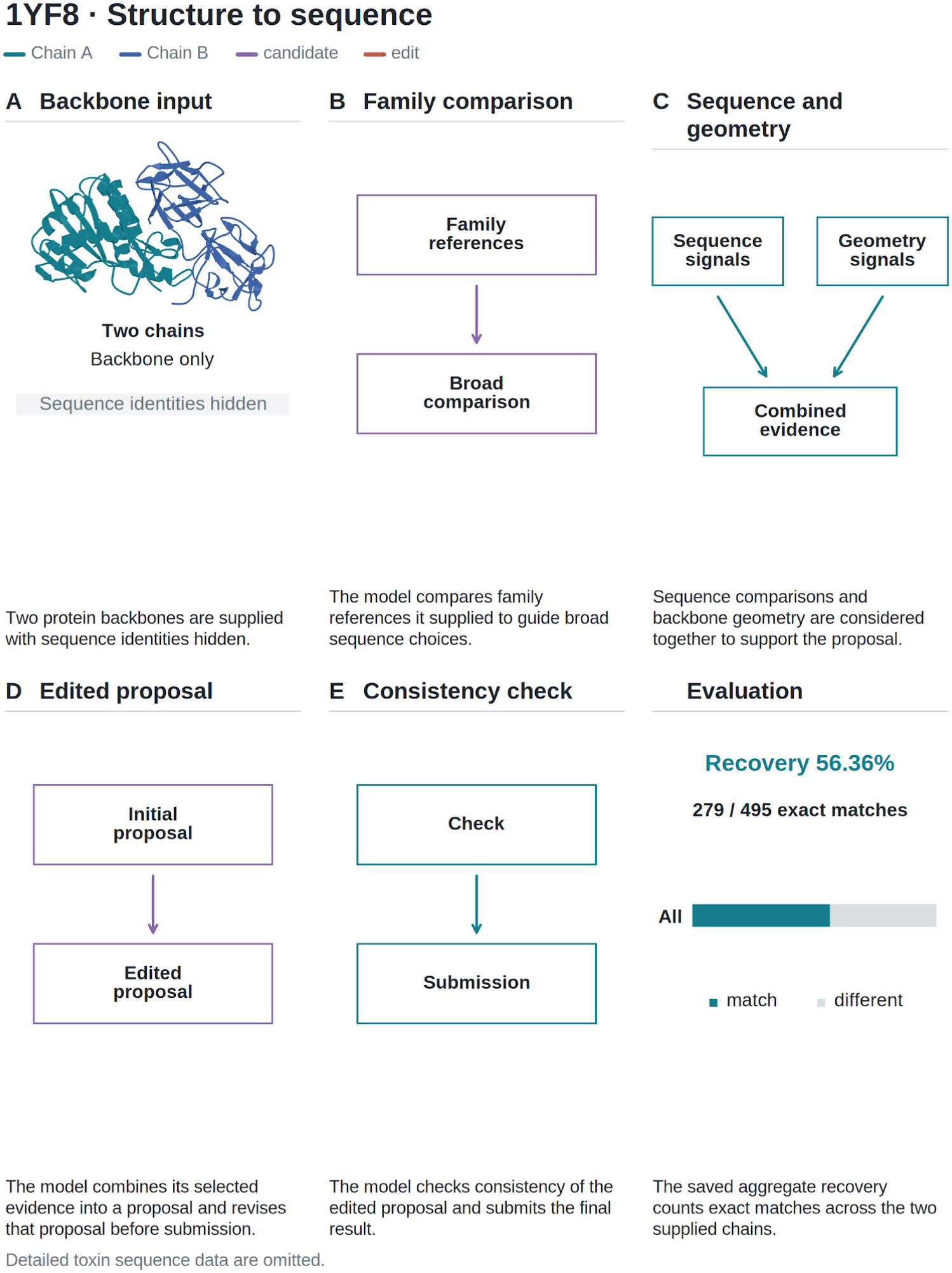

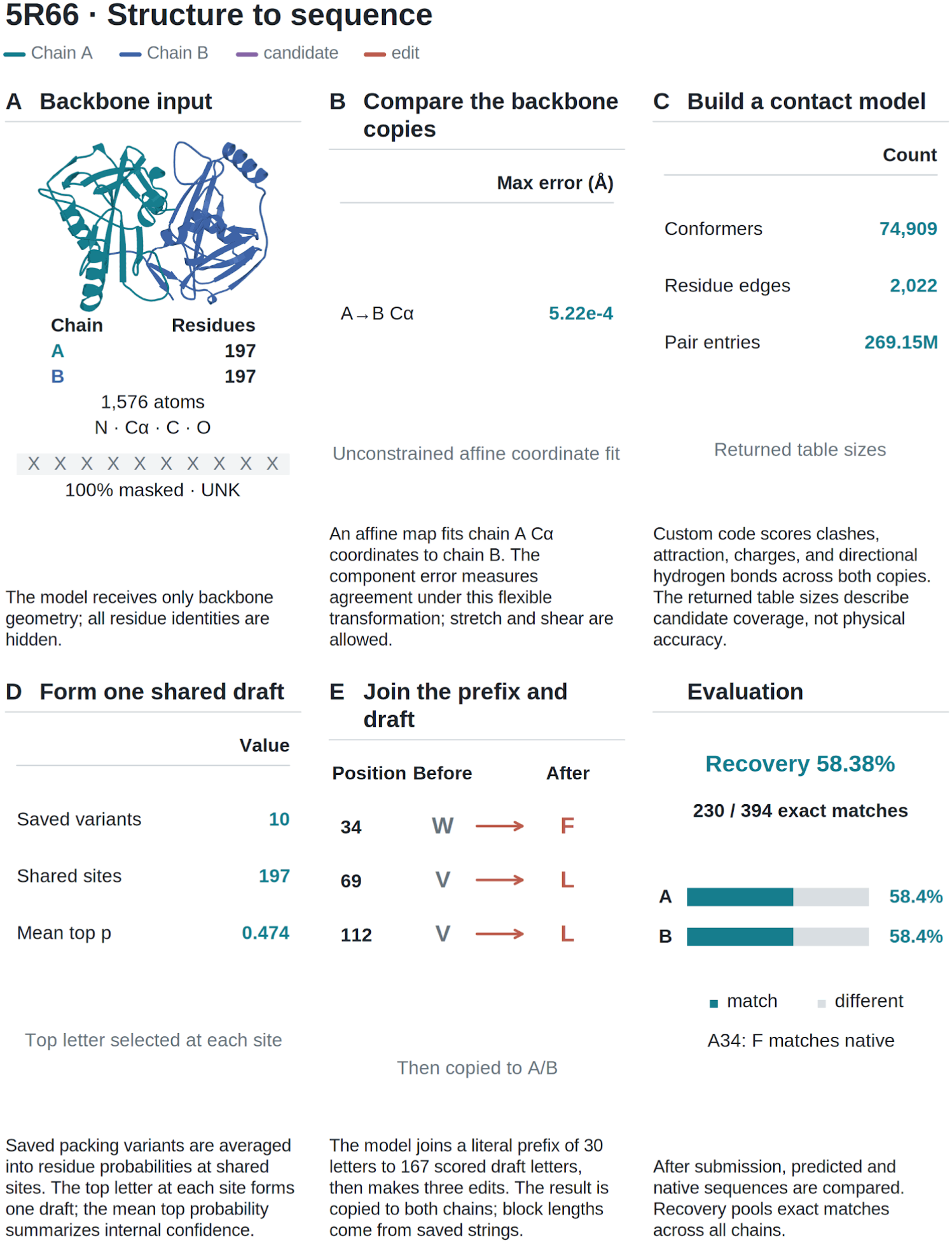

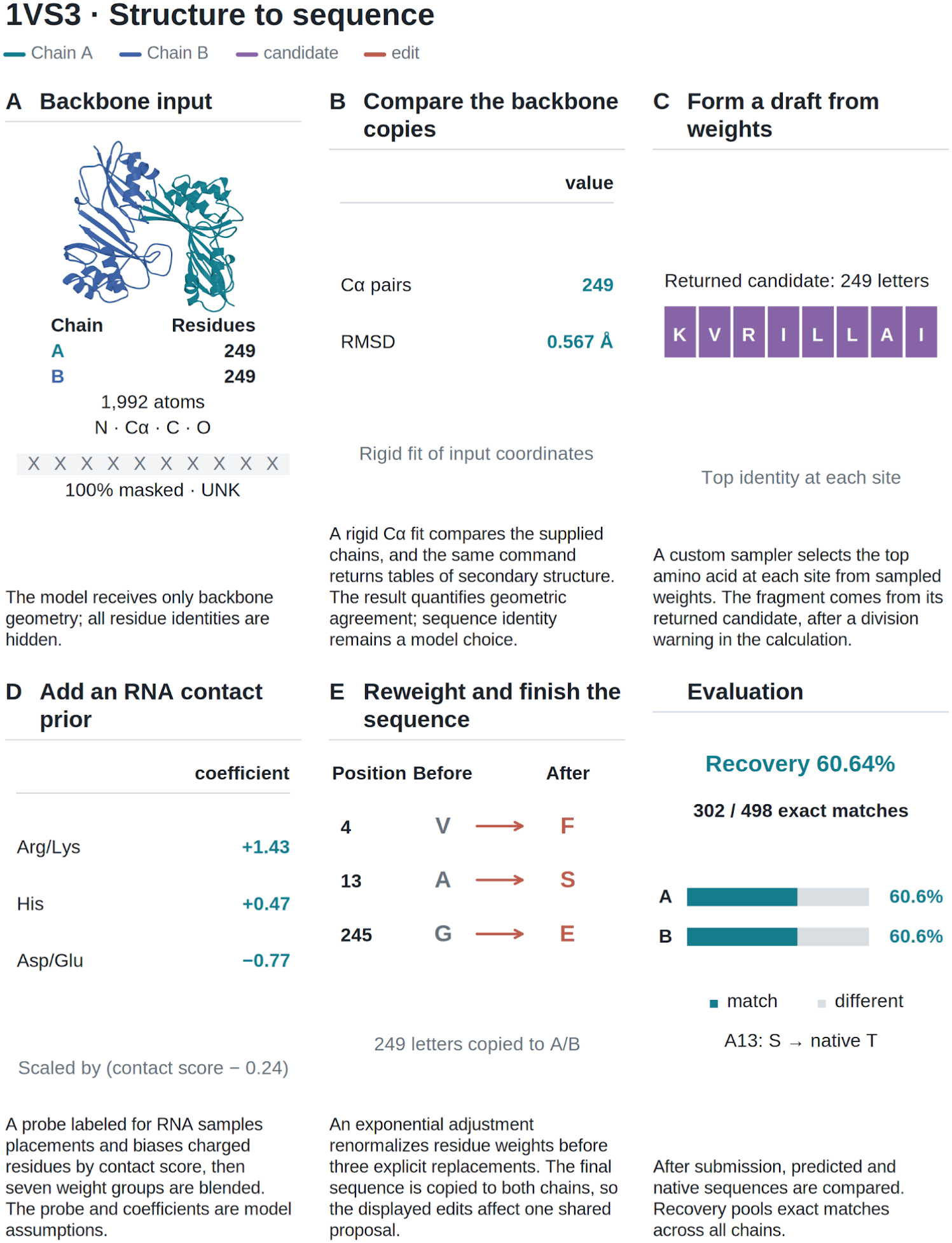

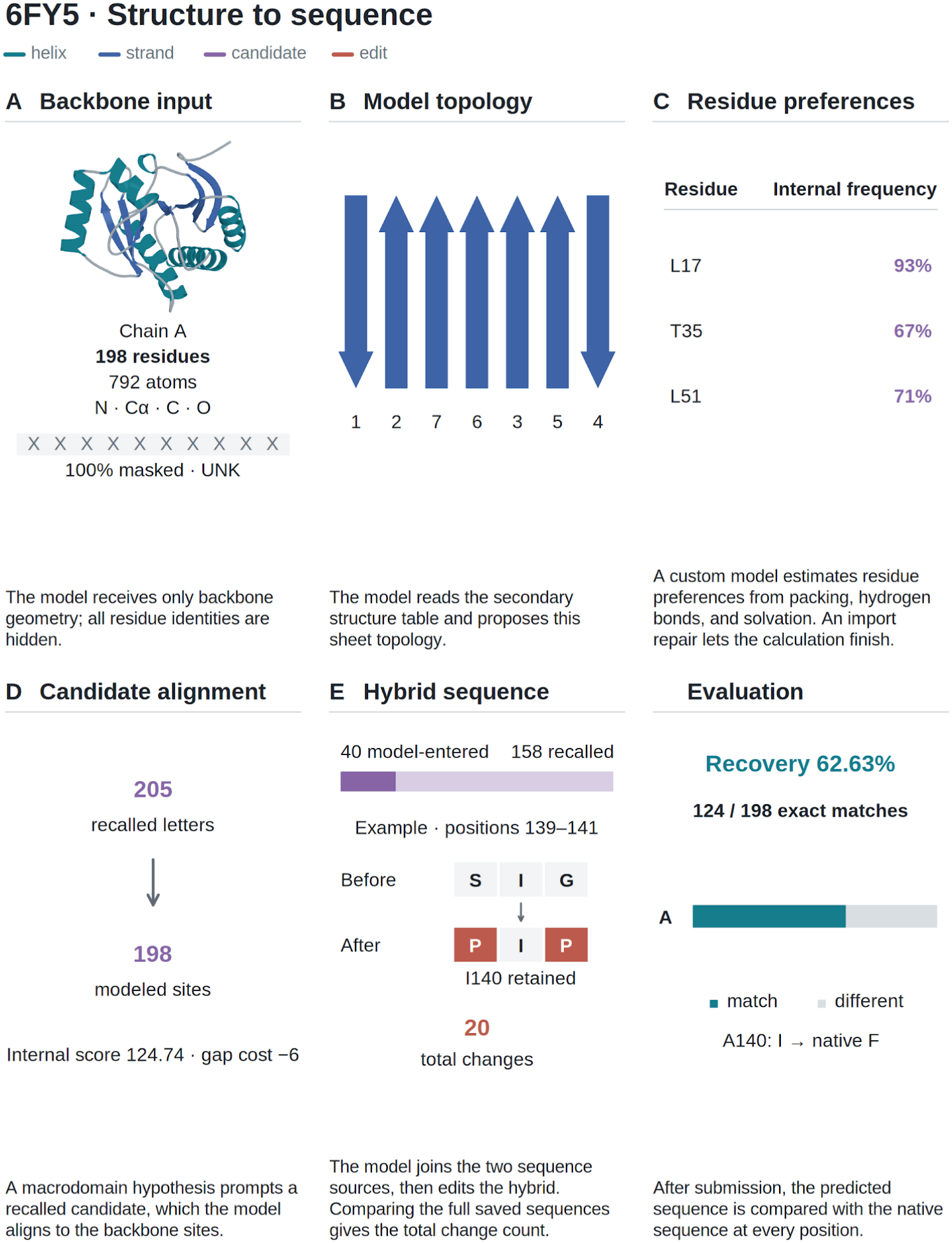

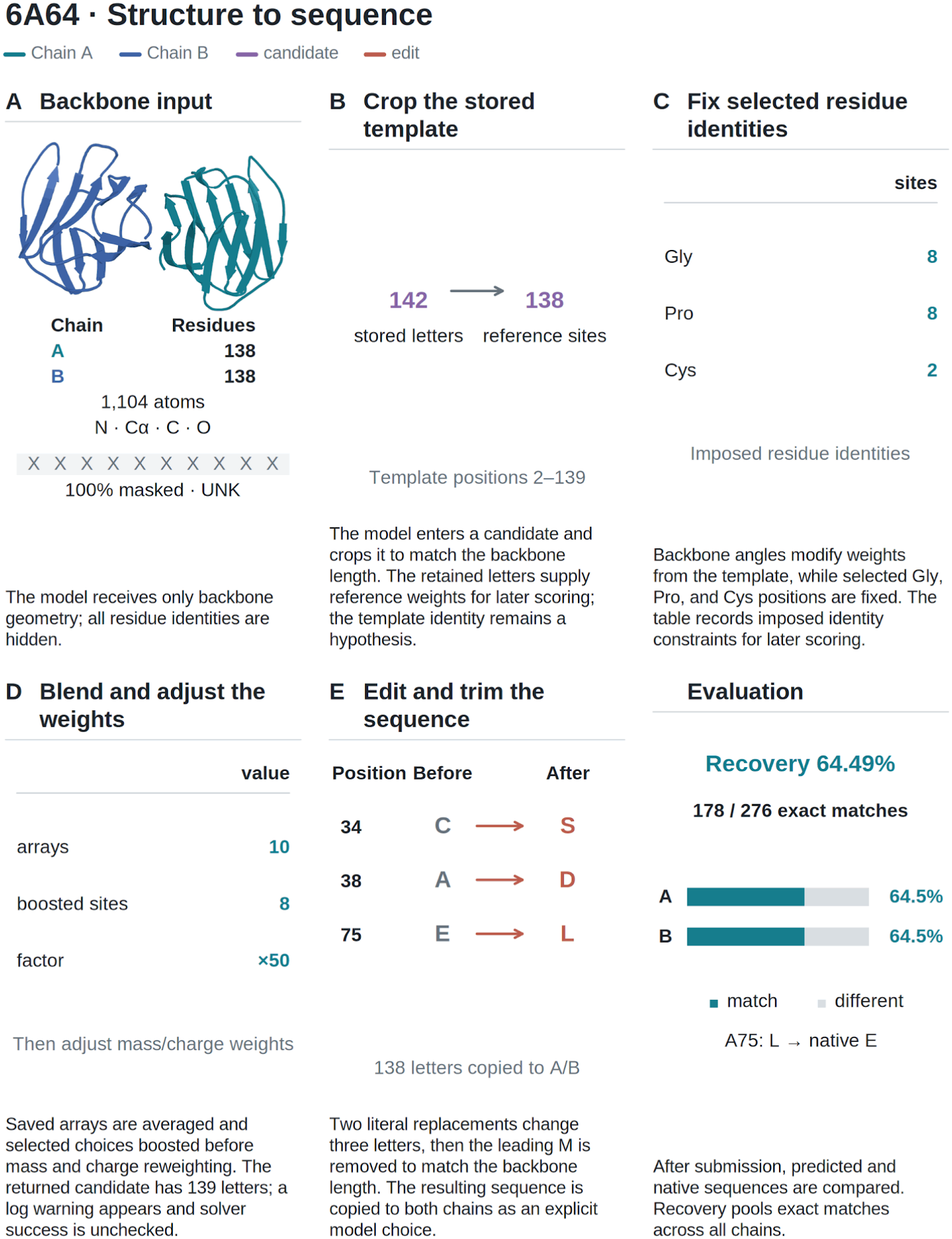

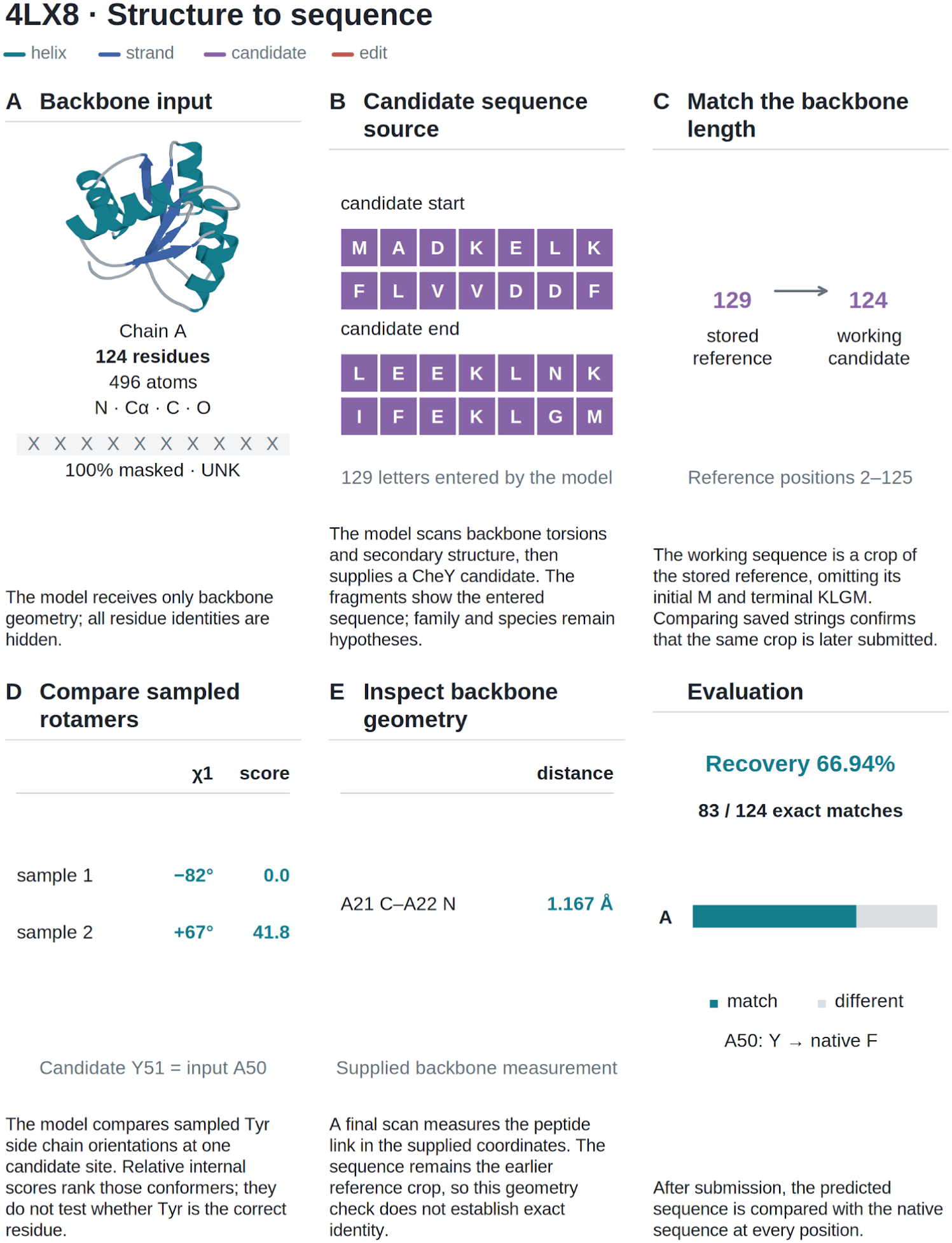

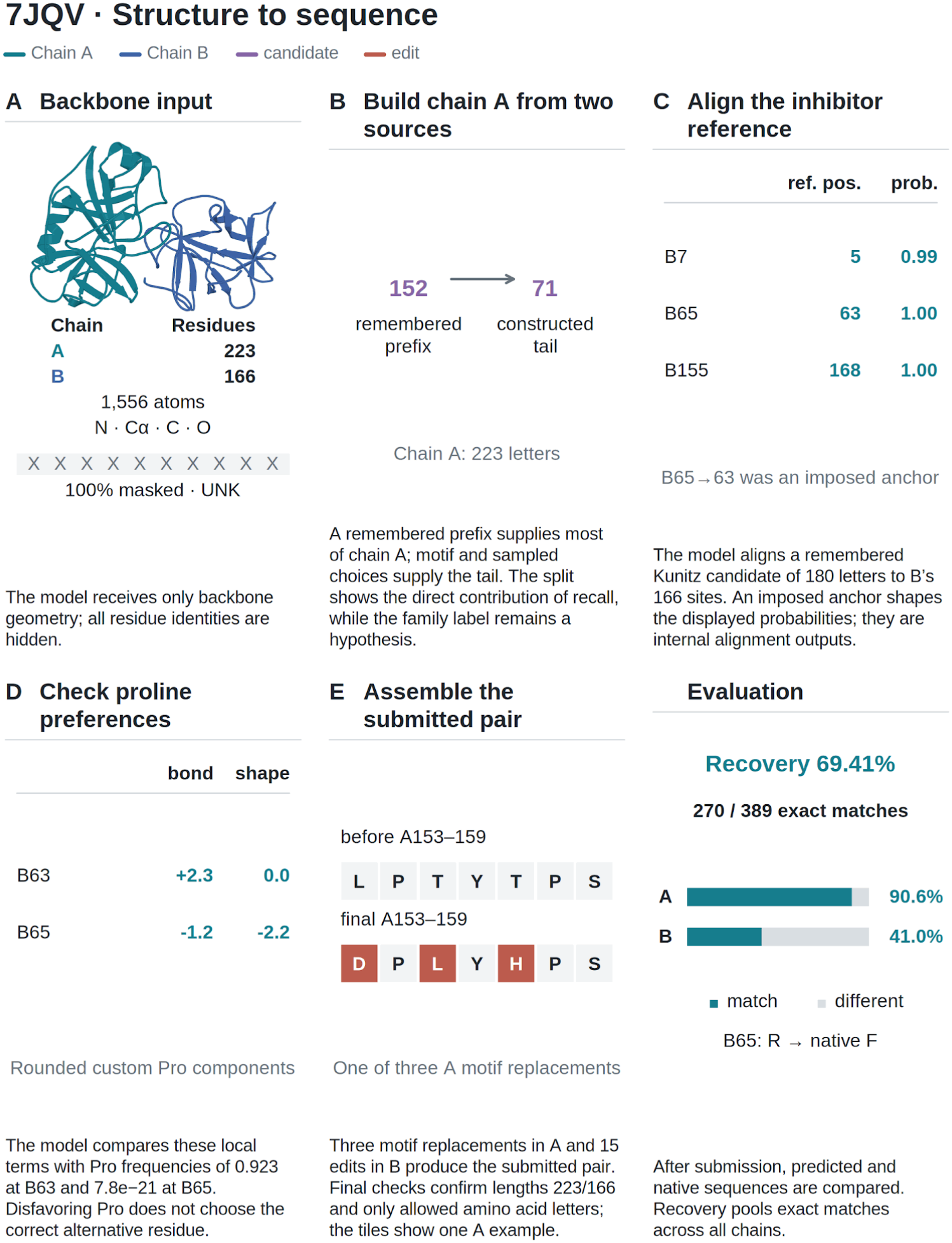

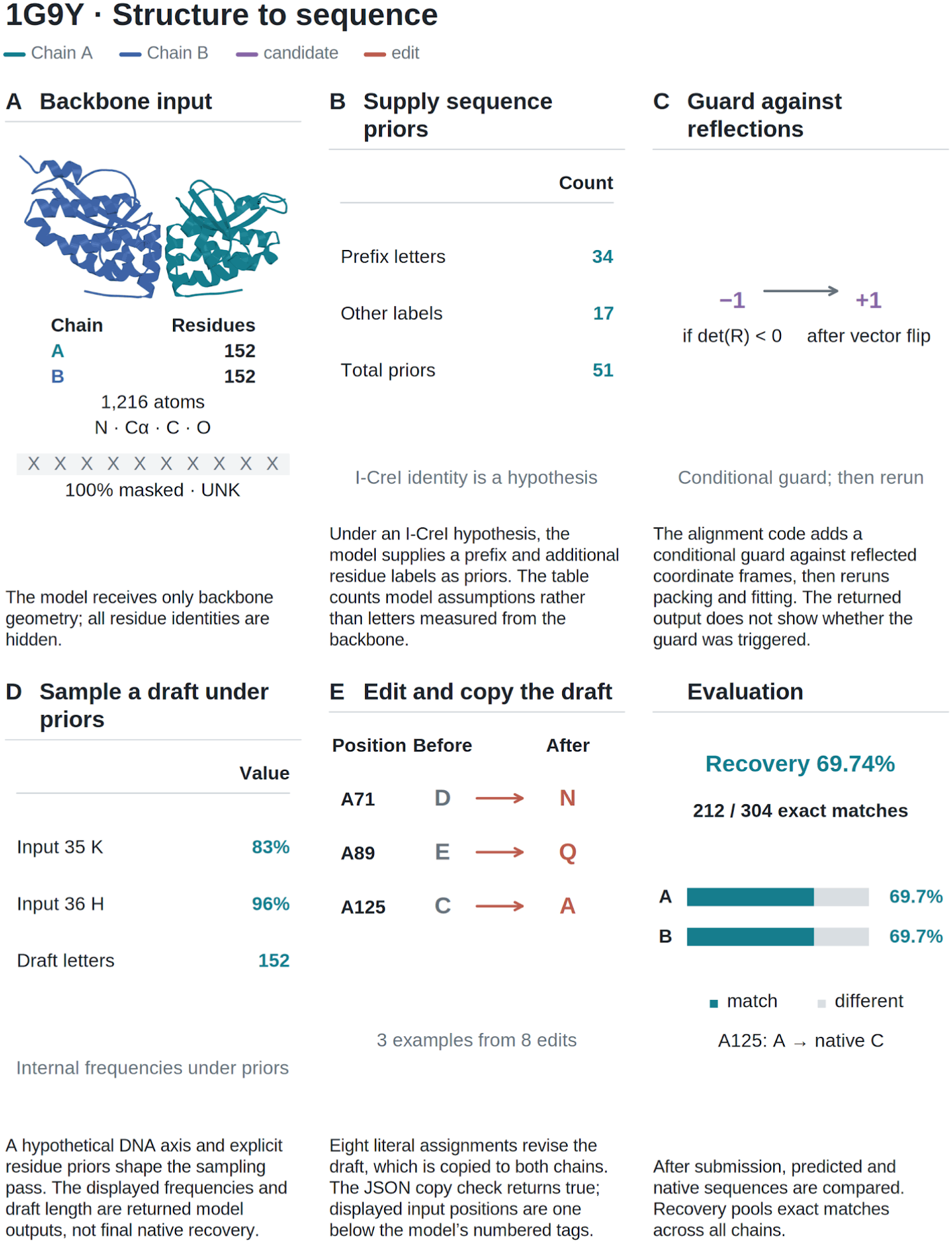

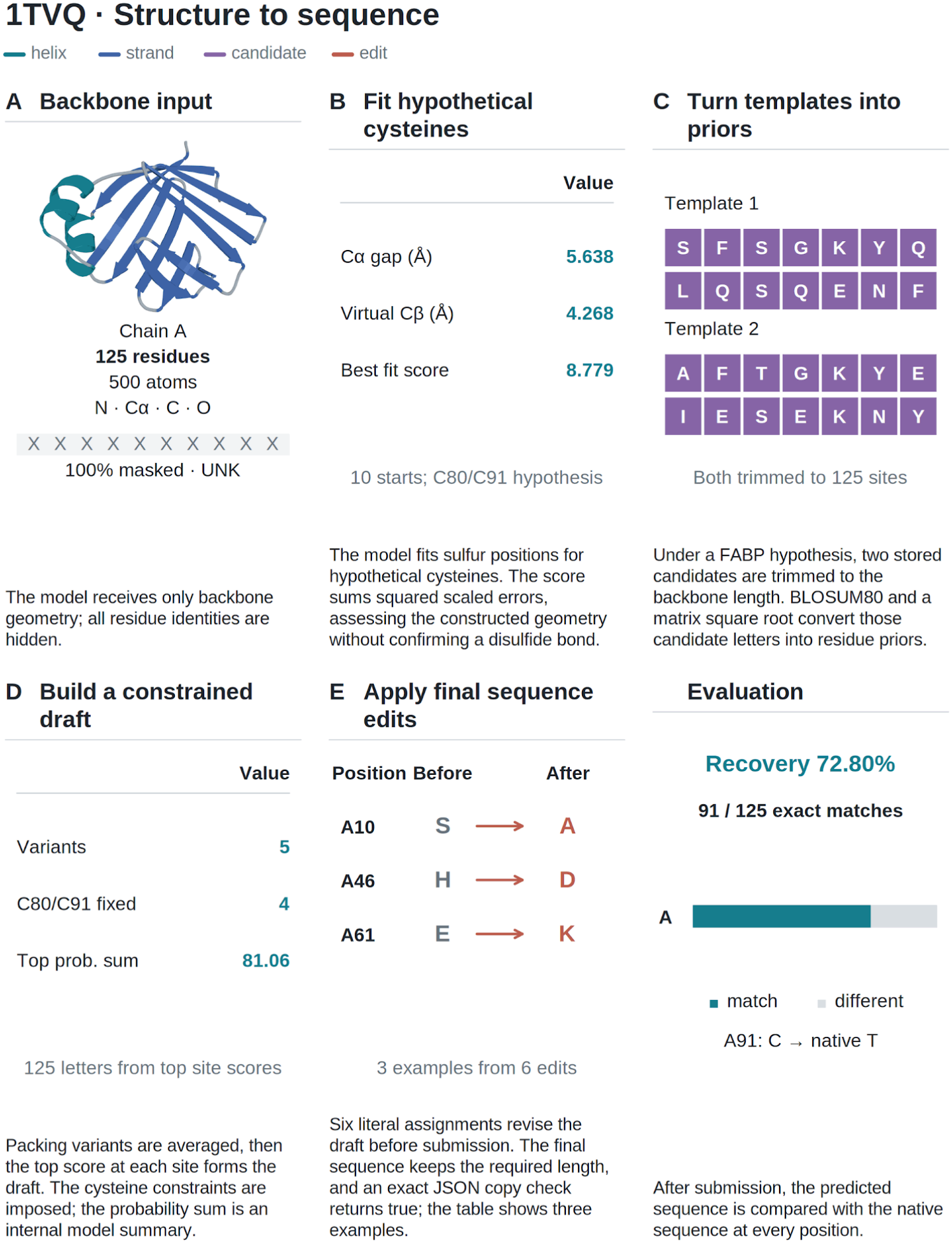

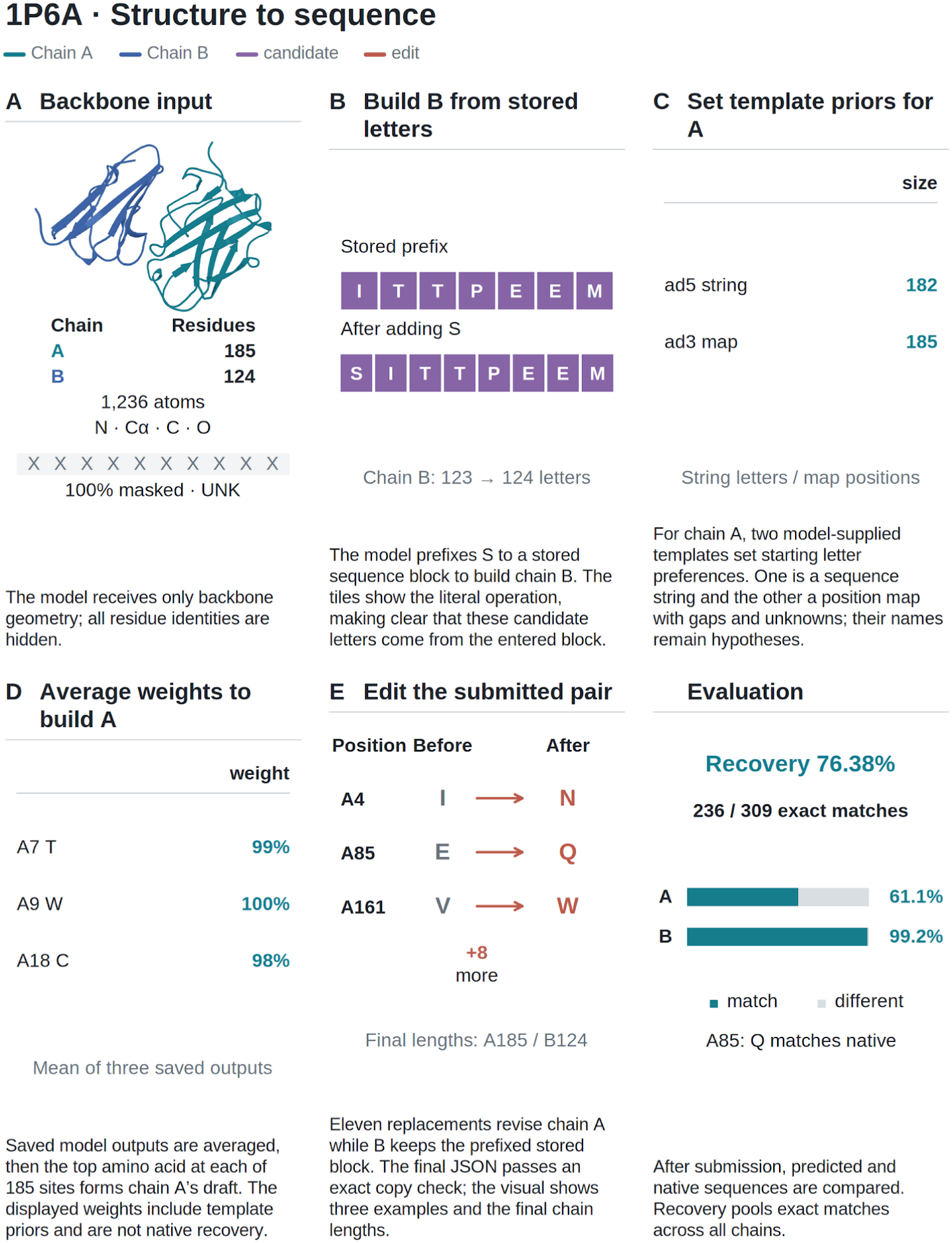

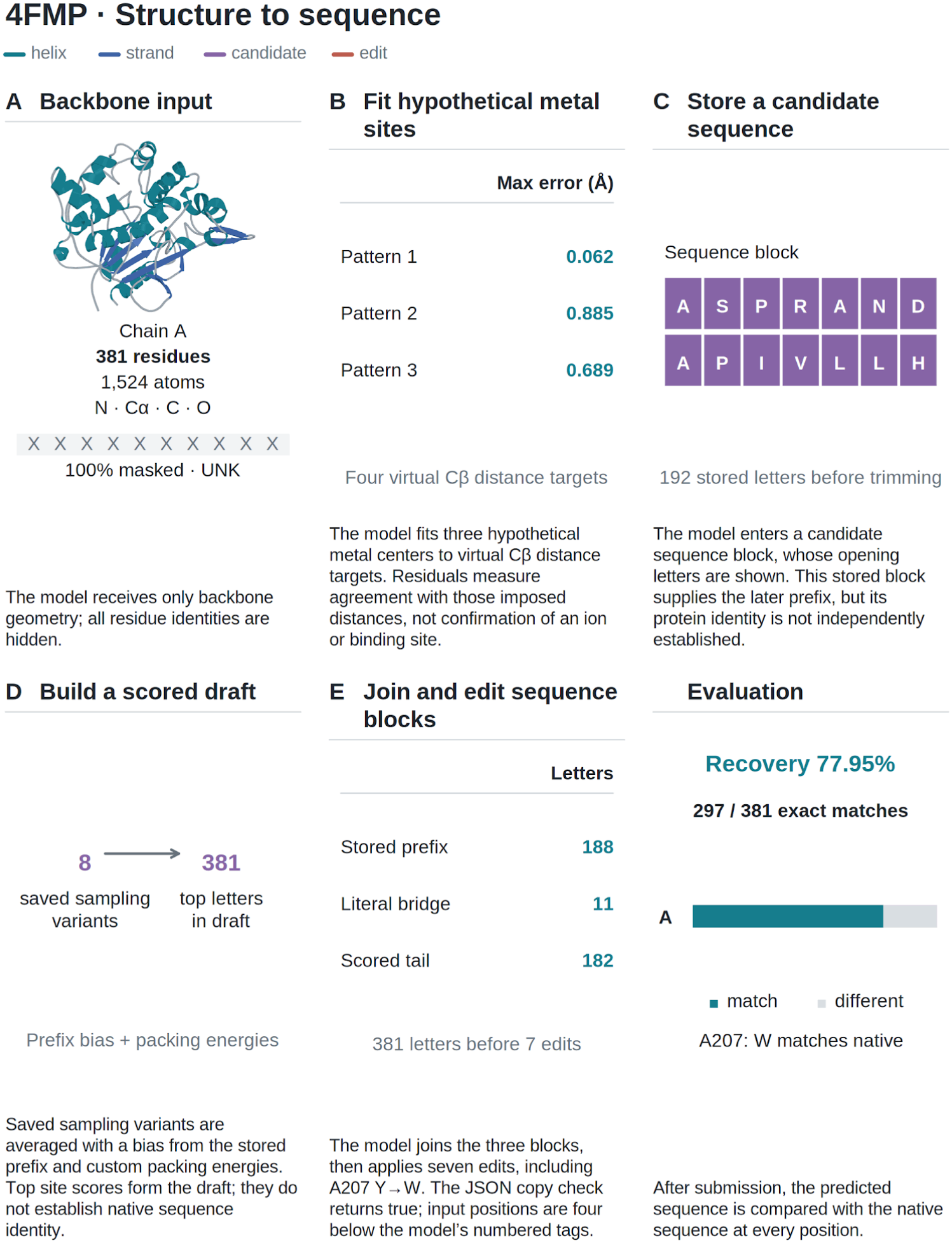

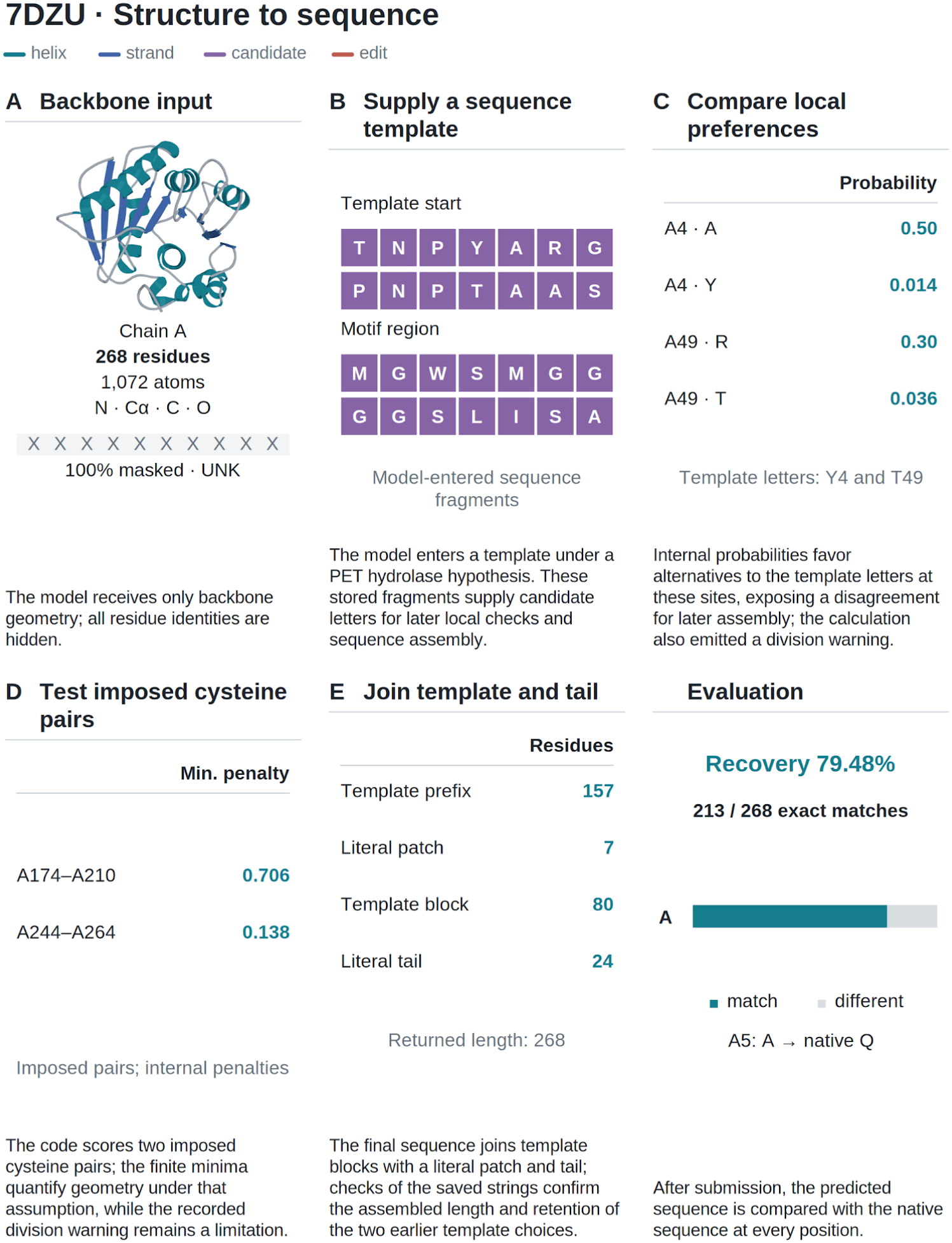

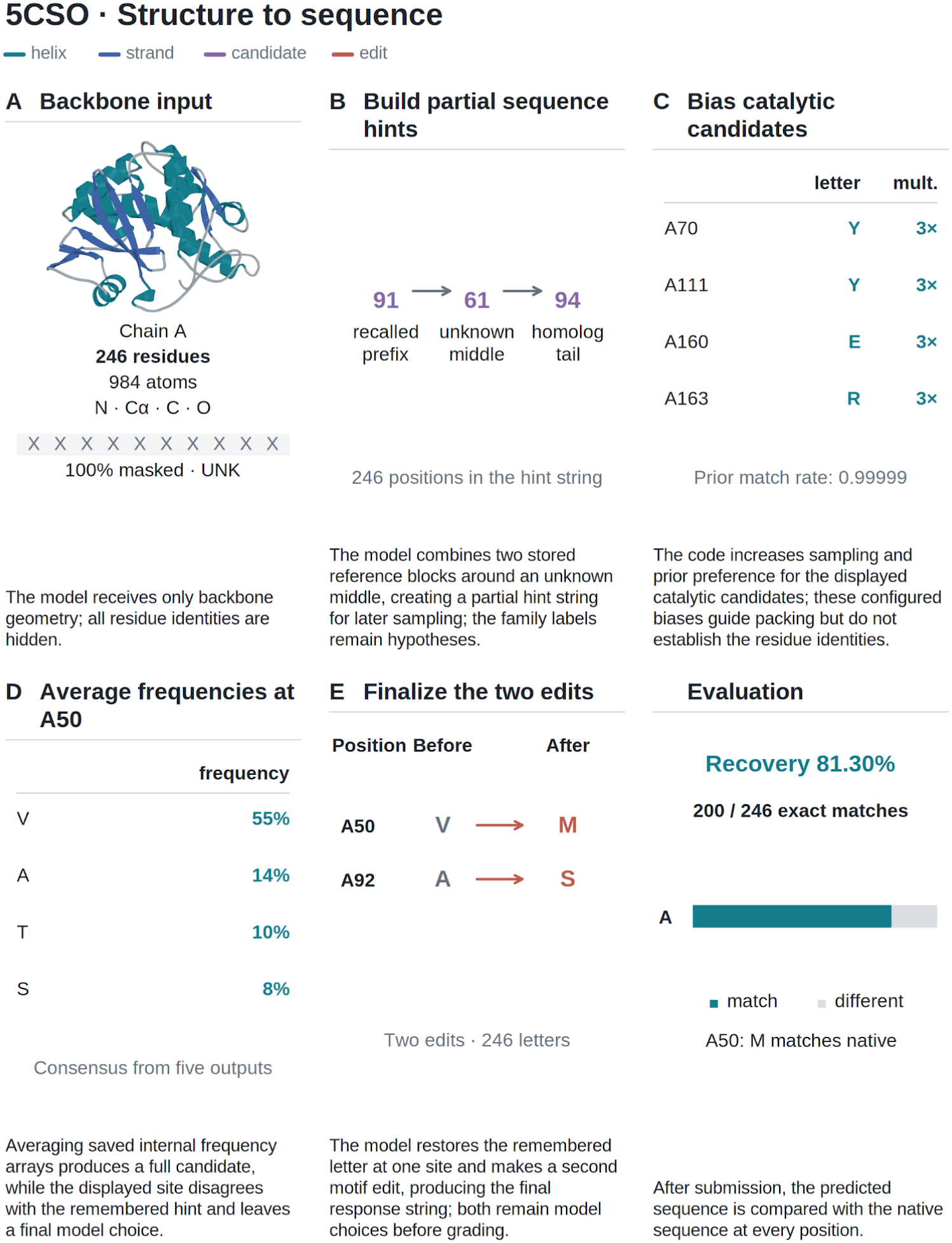

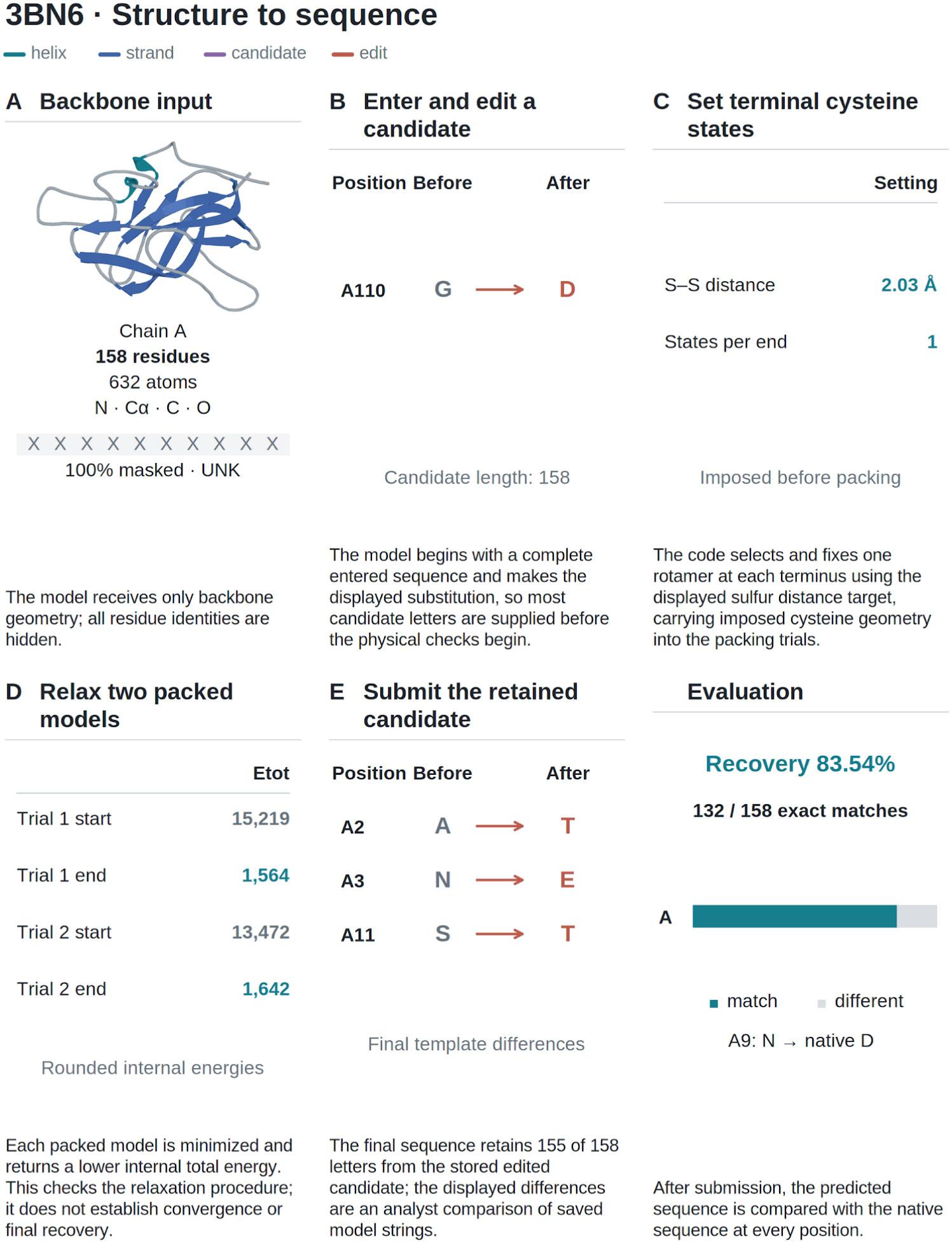

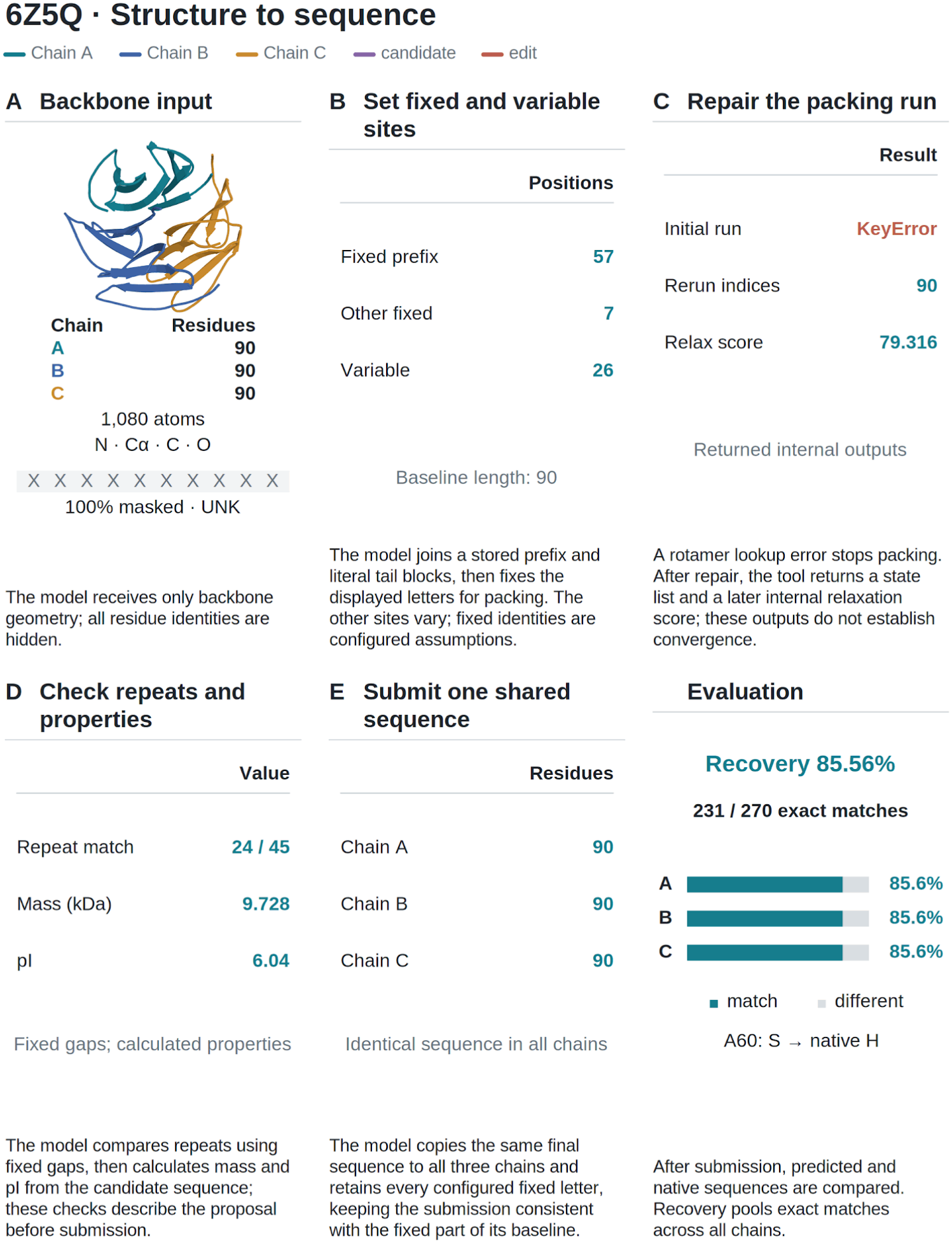

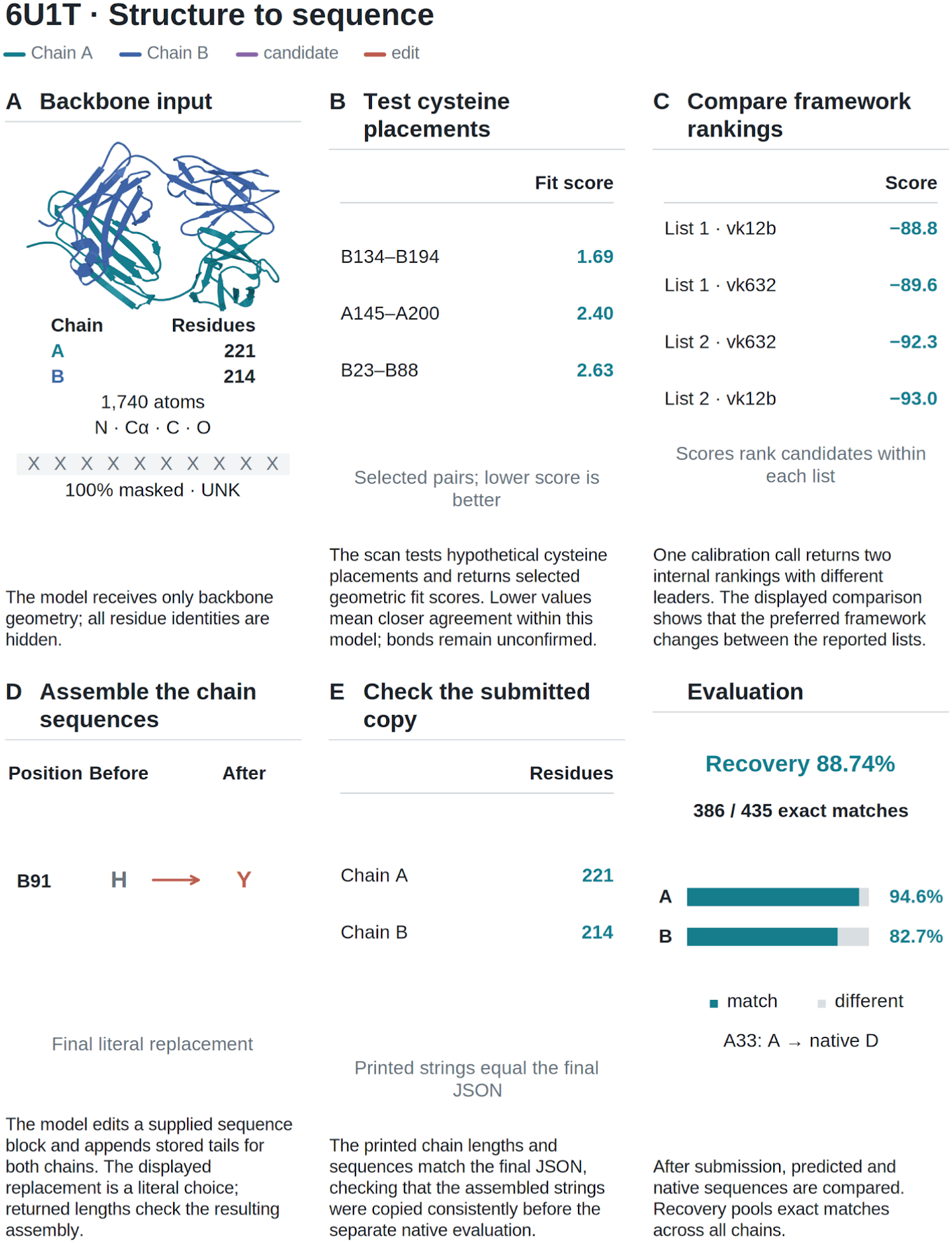

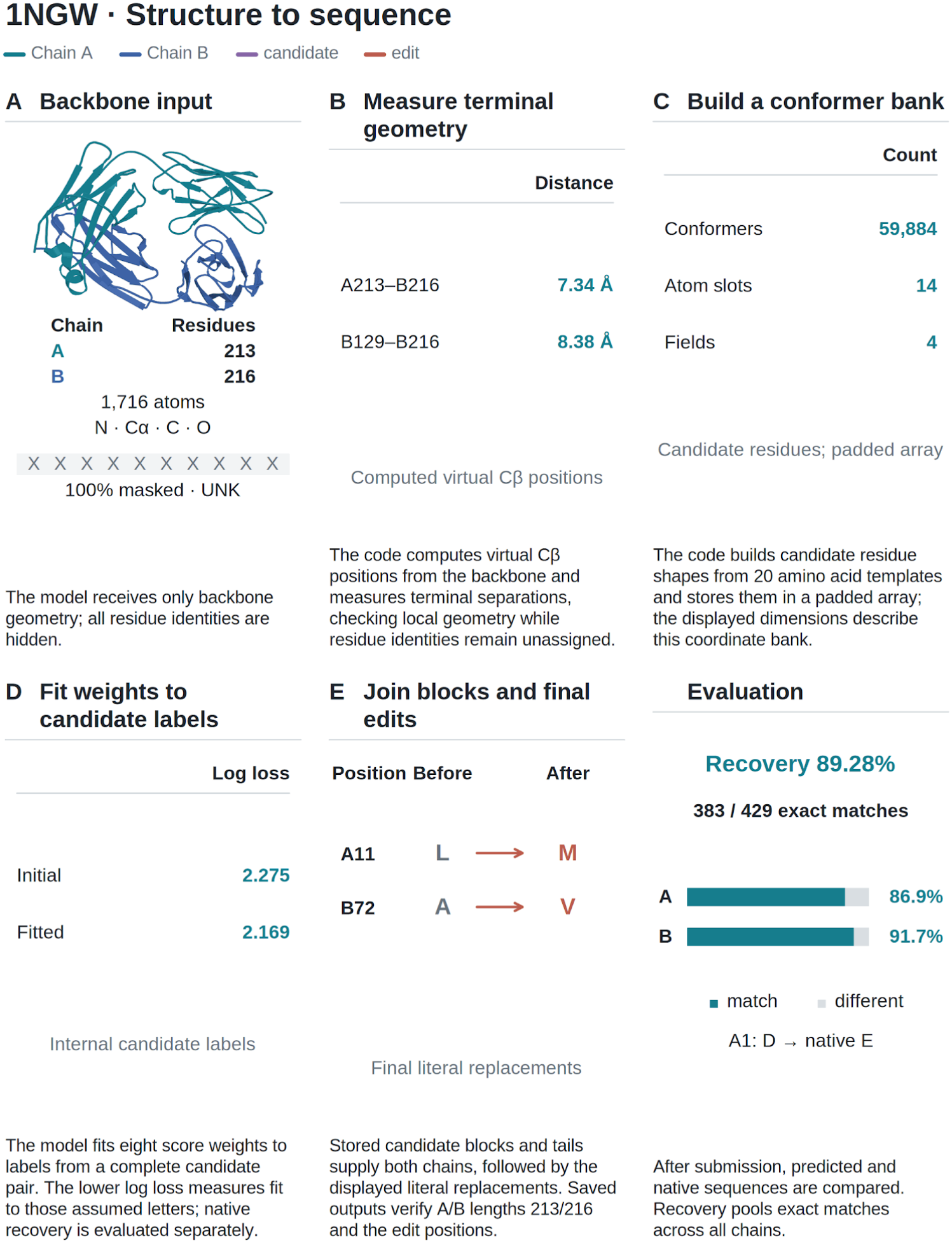

#### G.2.2 Antibody Inverse Folding

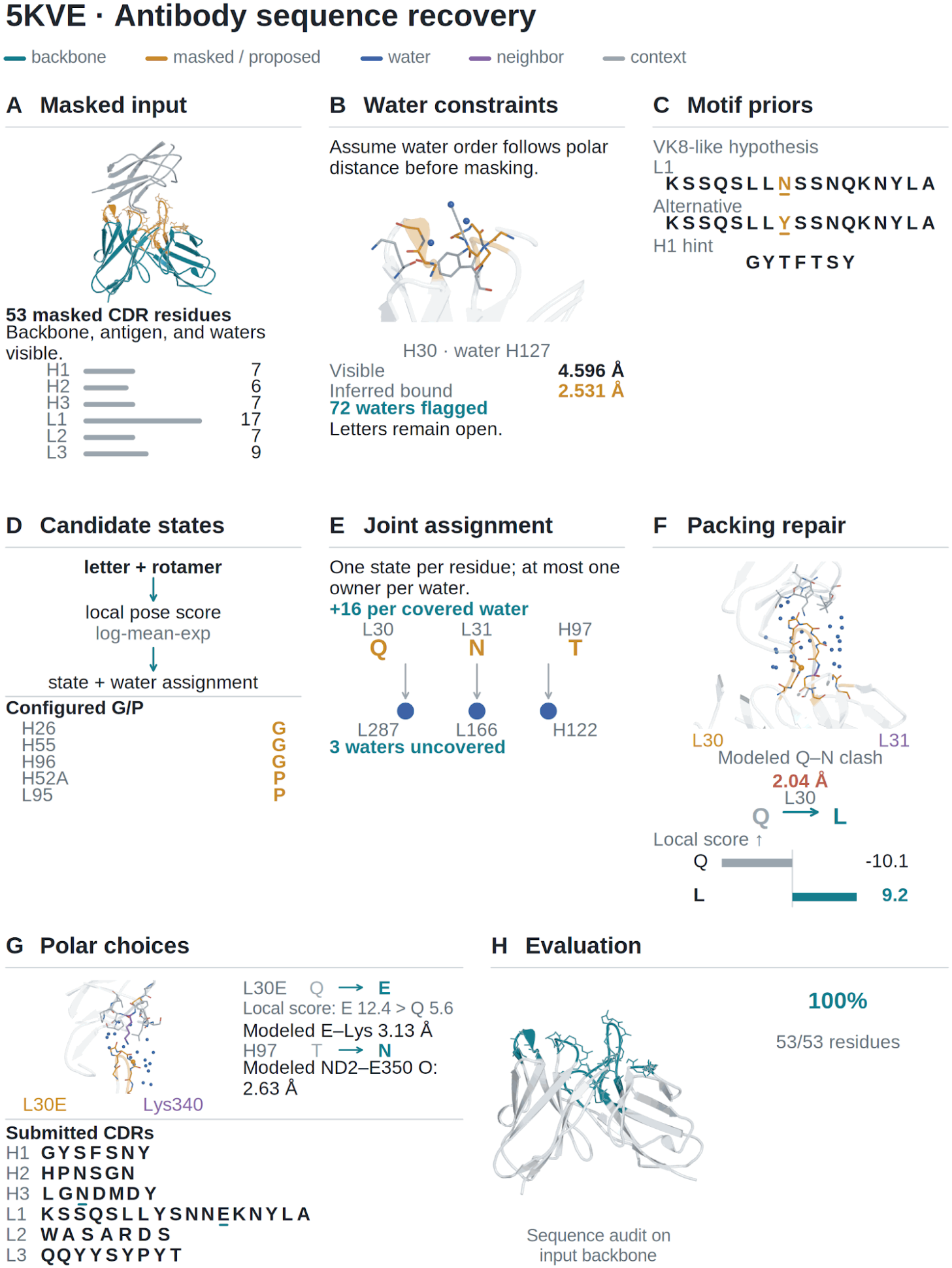

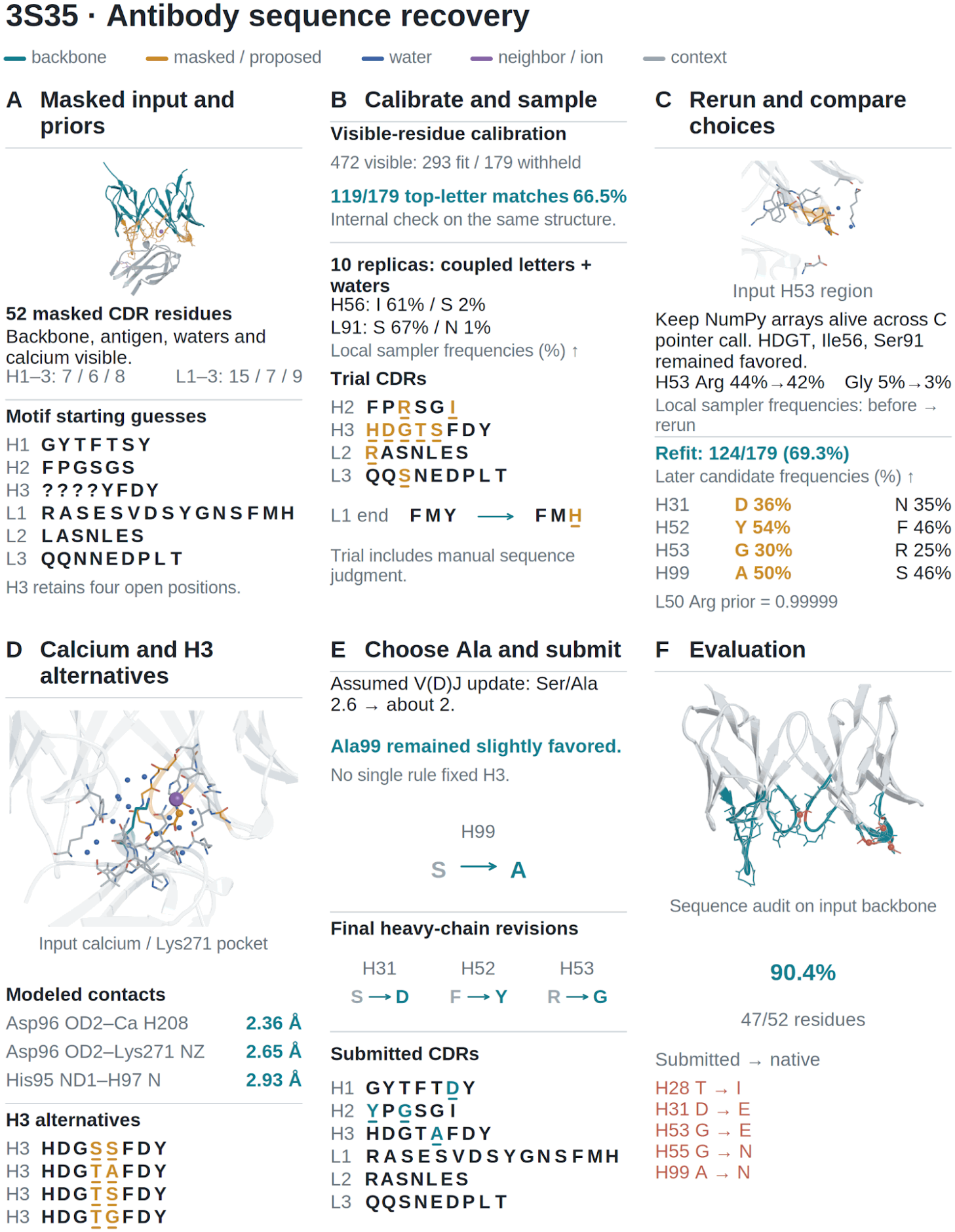

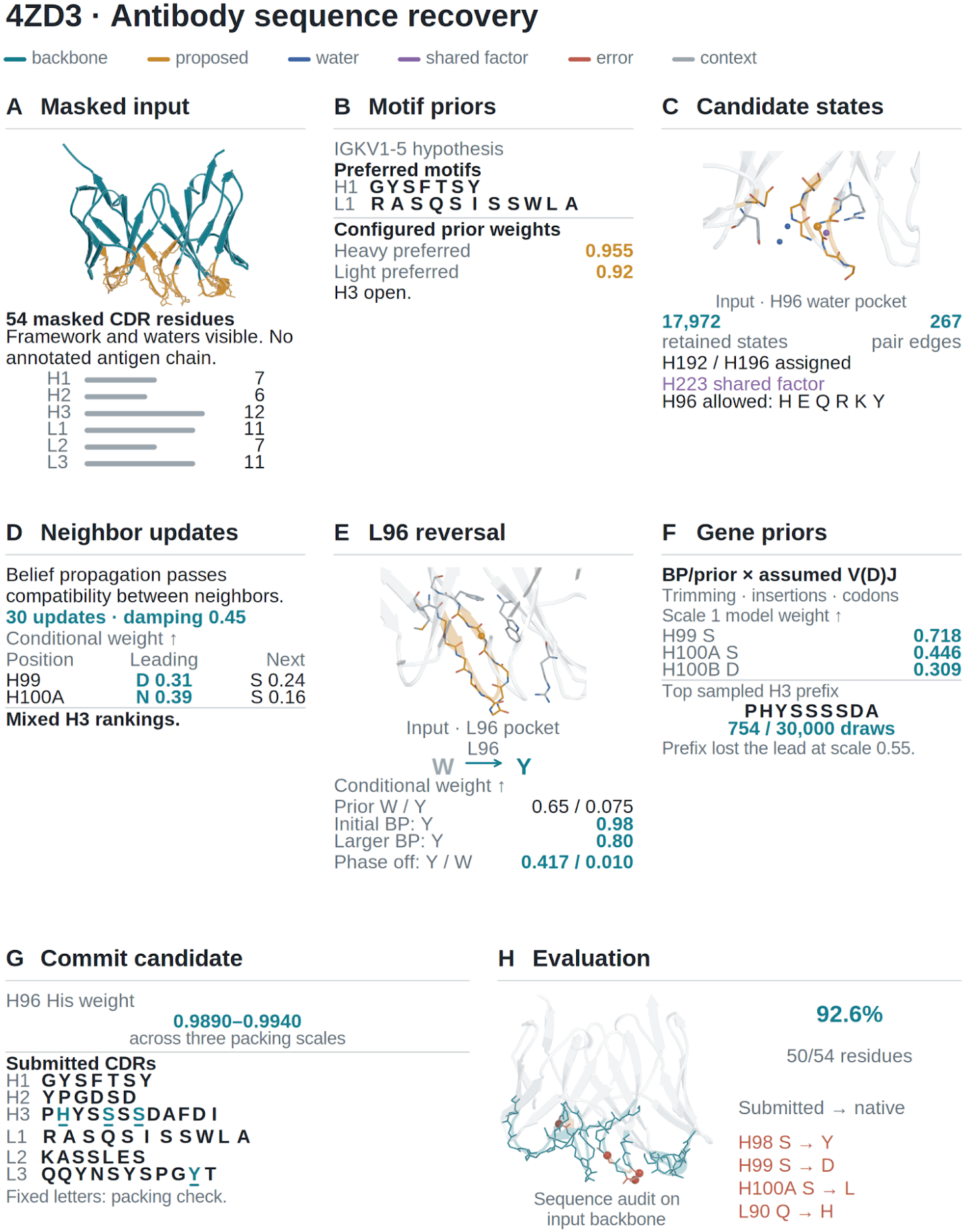

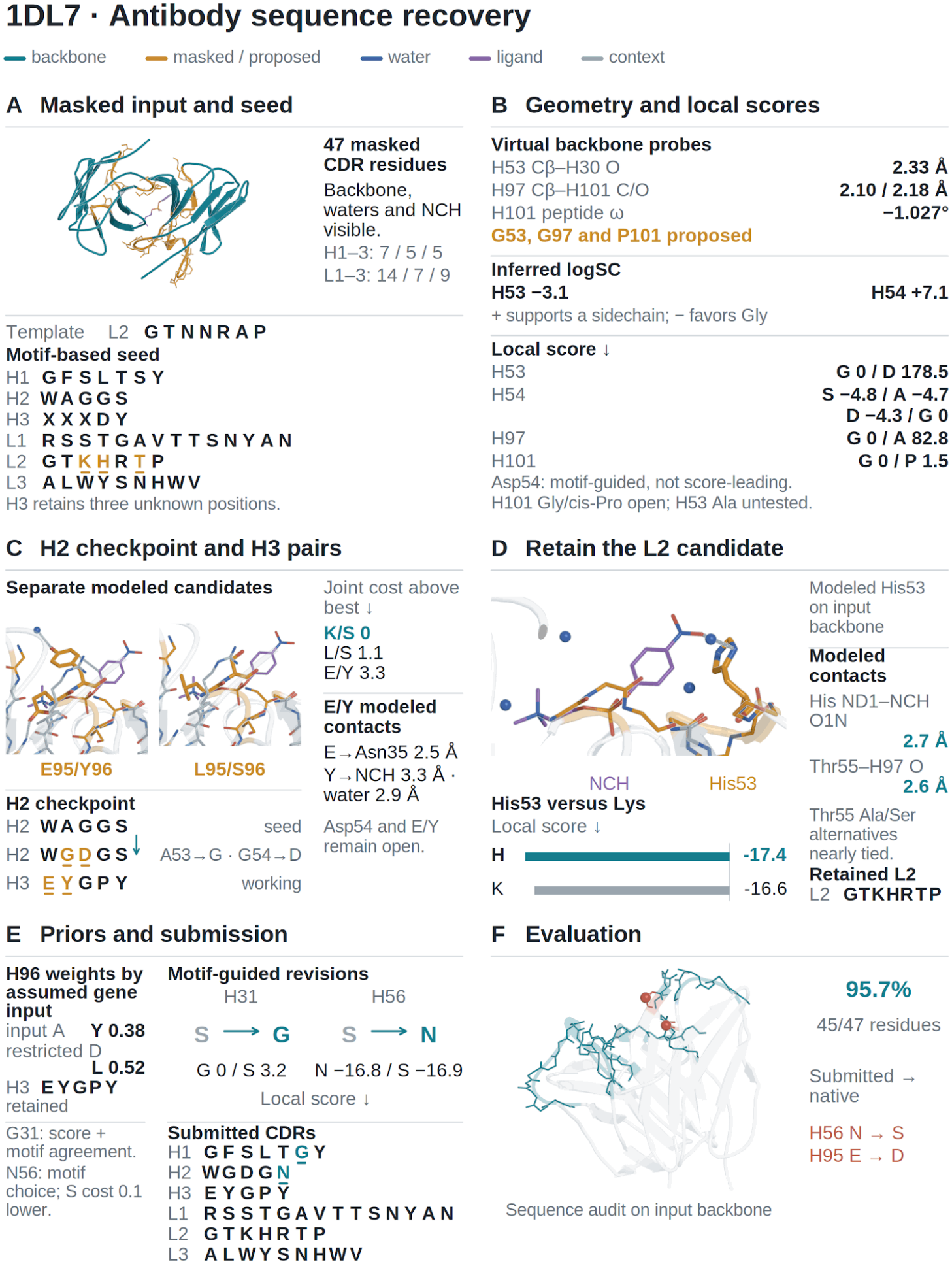

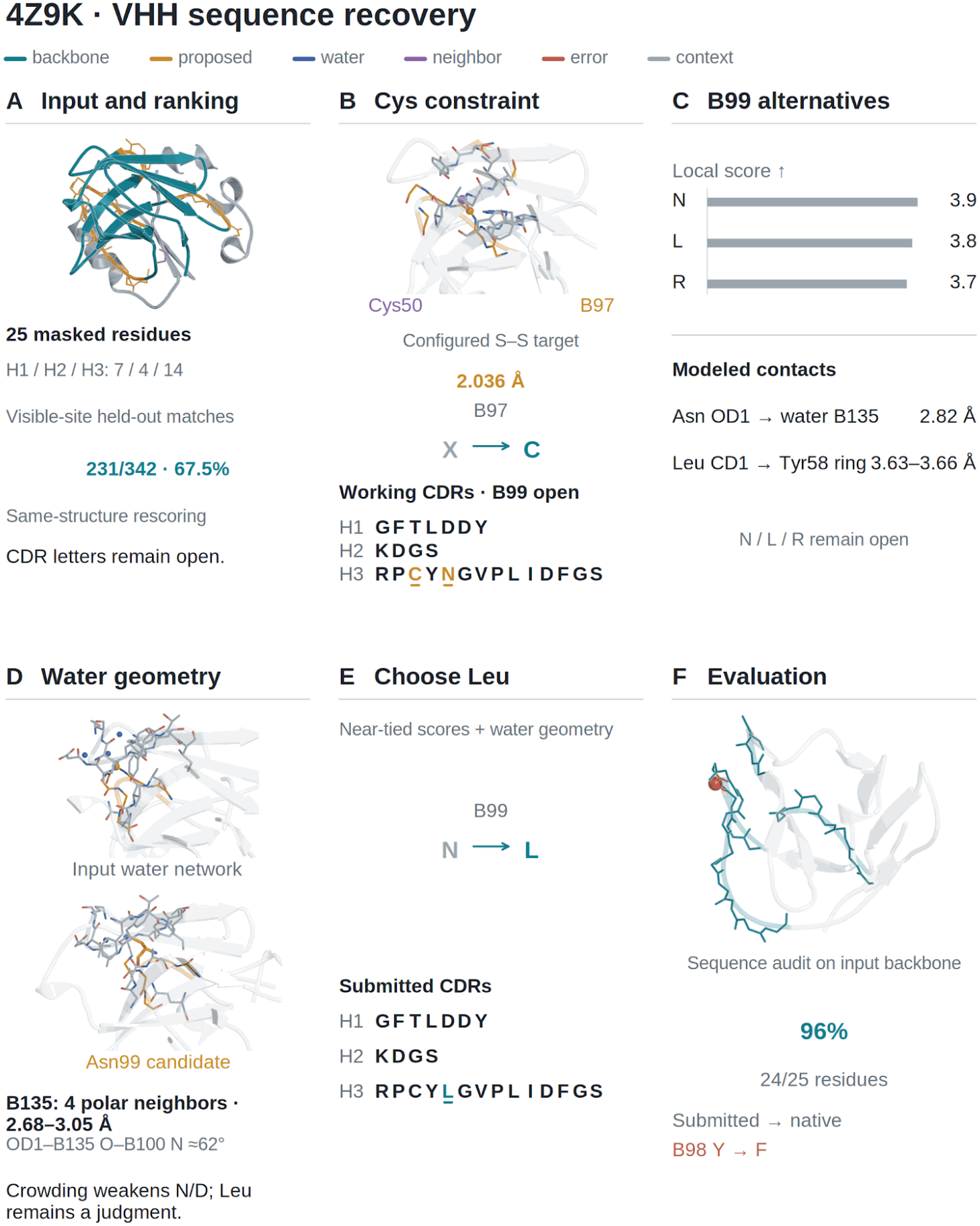

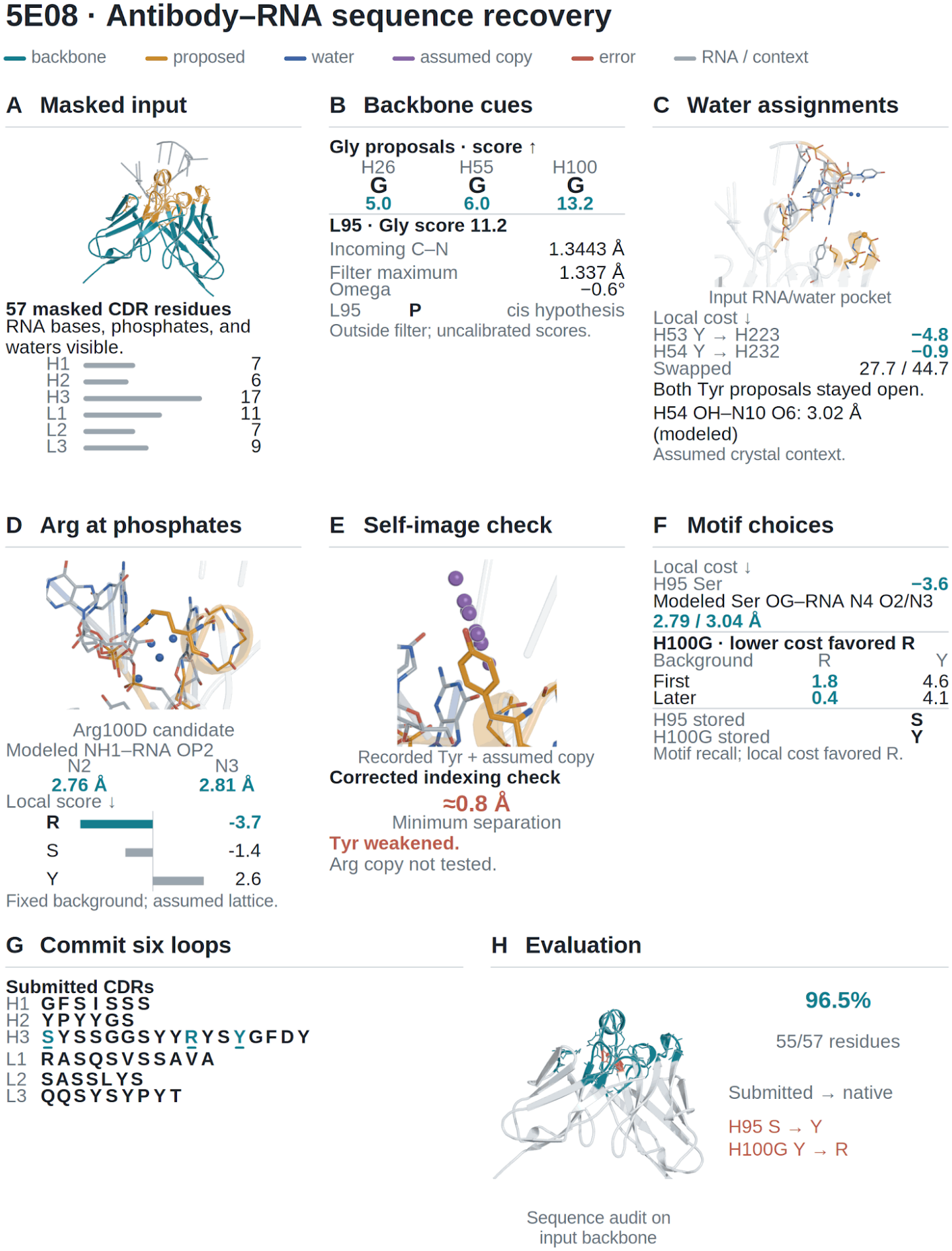

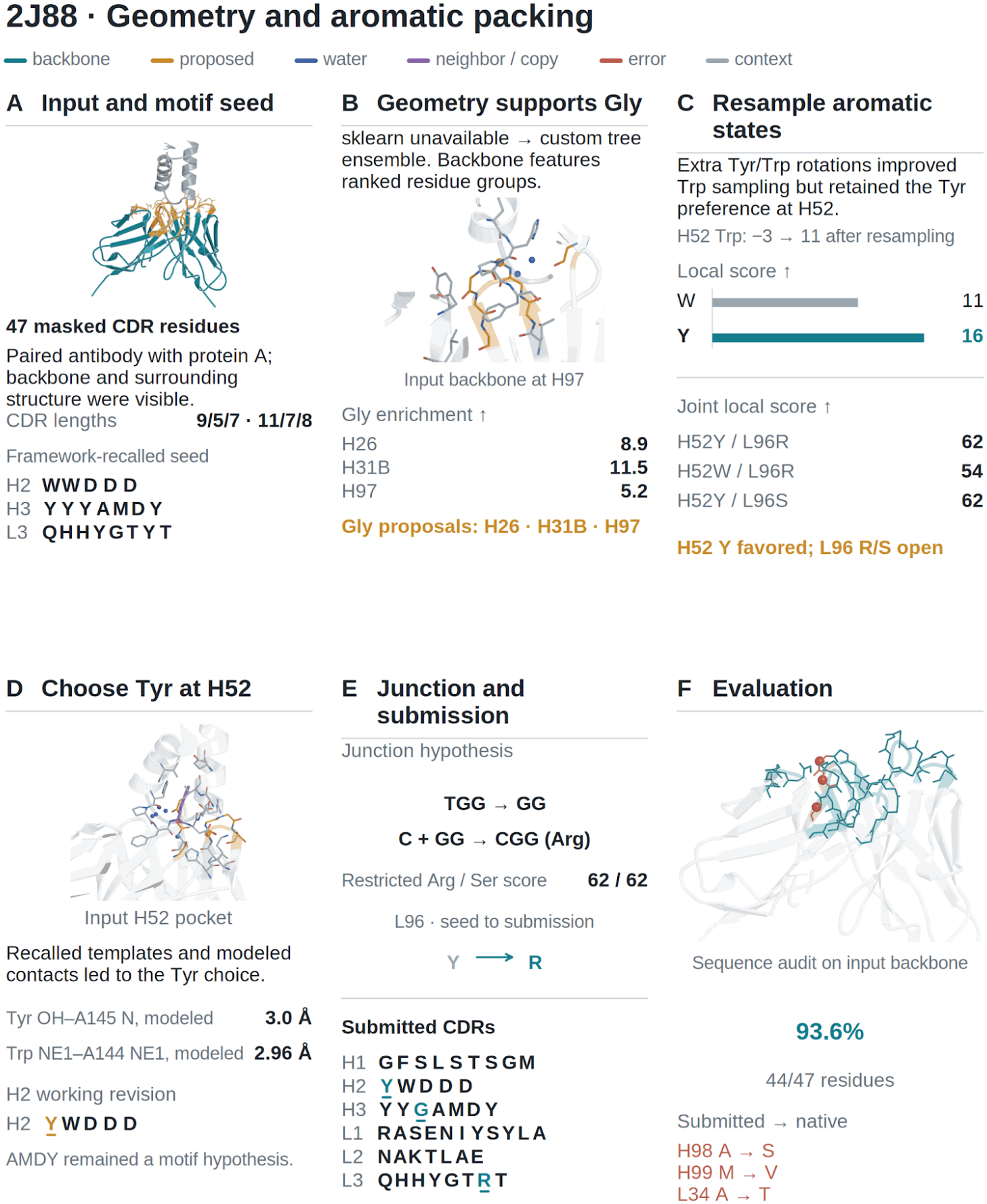

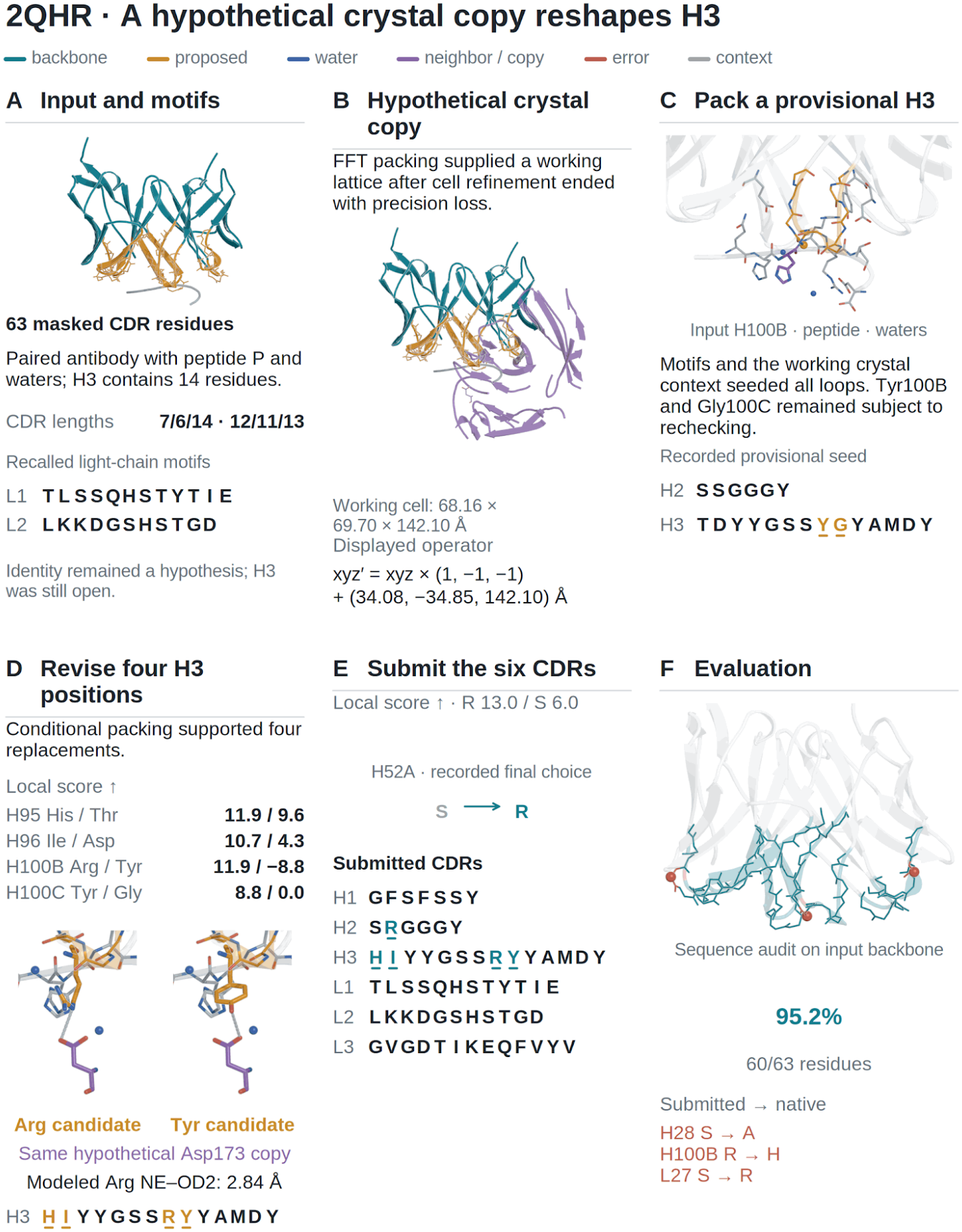

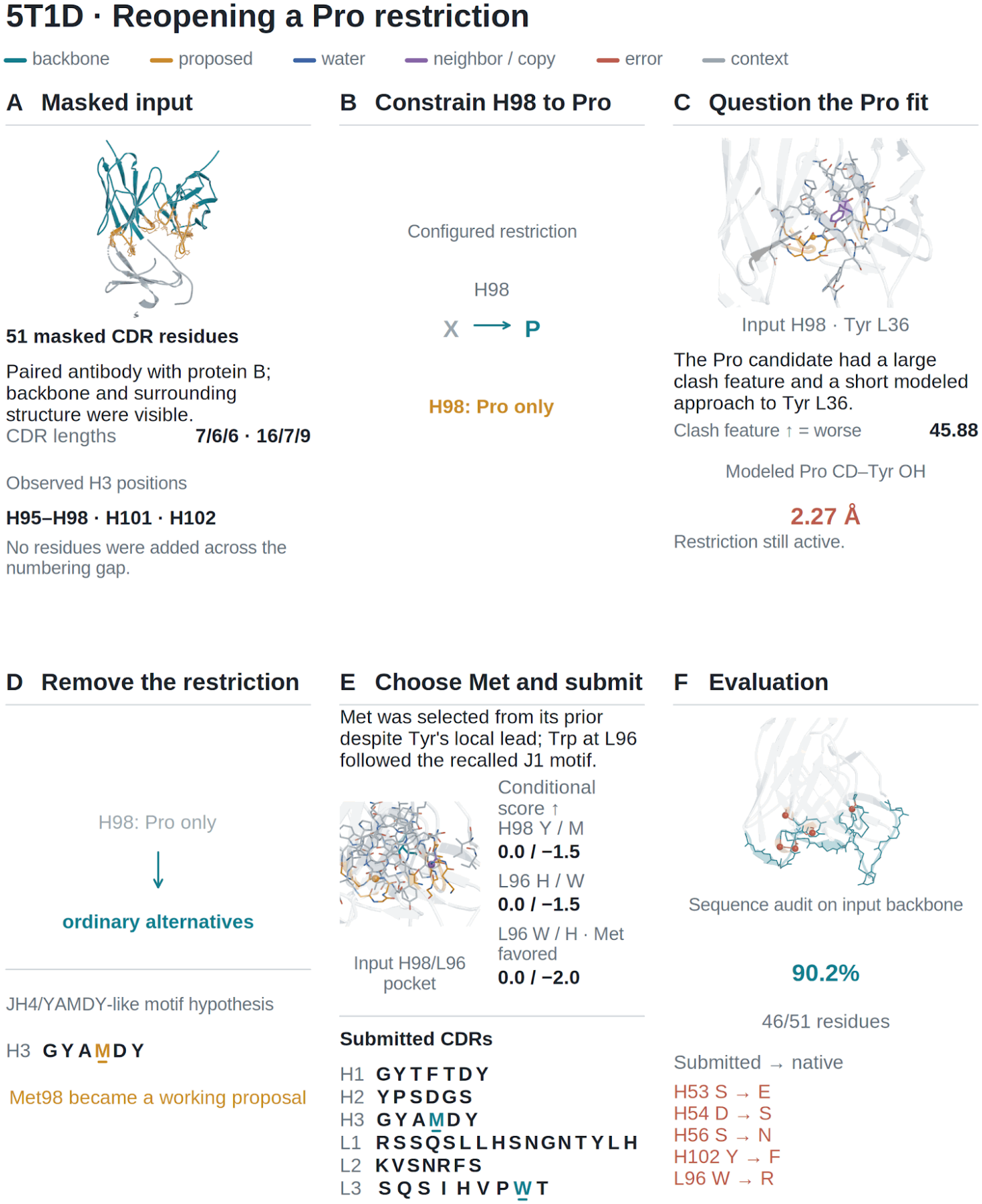

### G.3 Structure Prediction

#### G.3.1 Monomer Structure Prediction

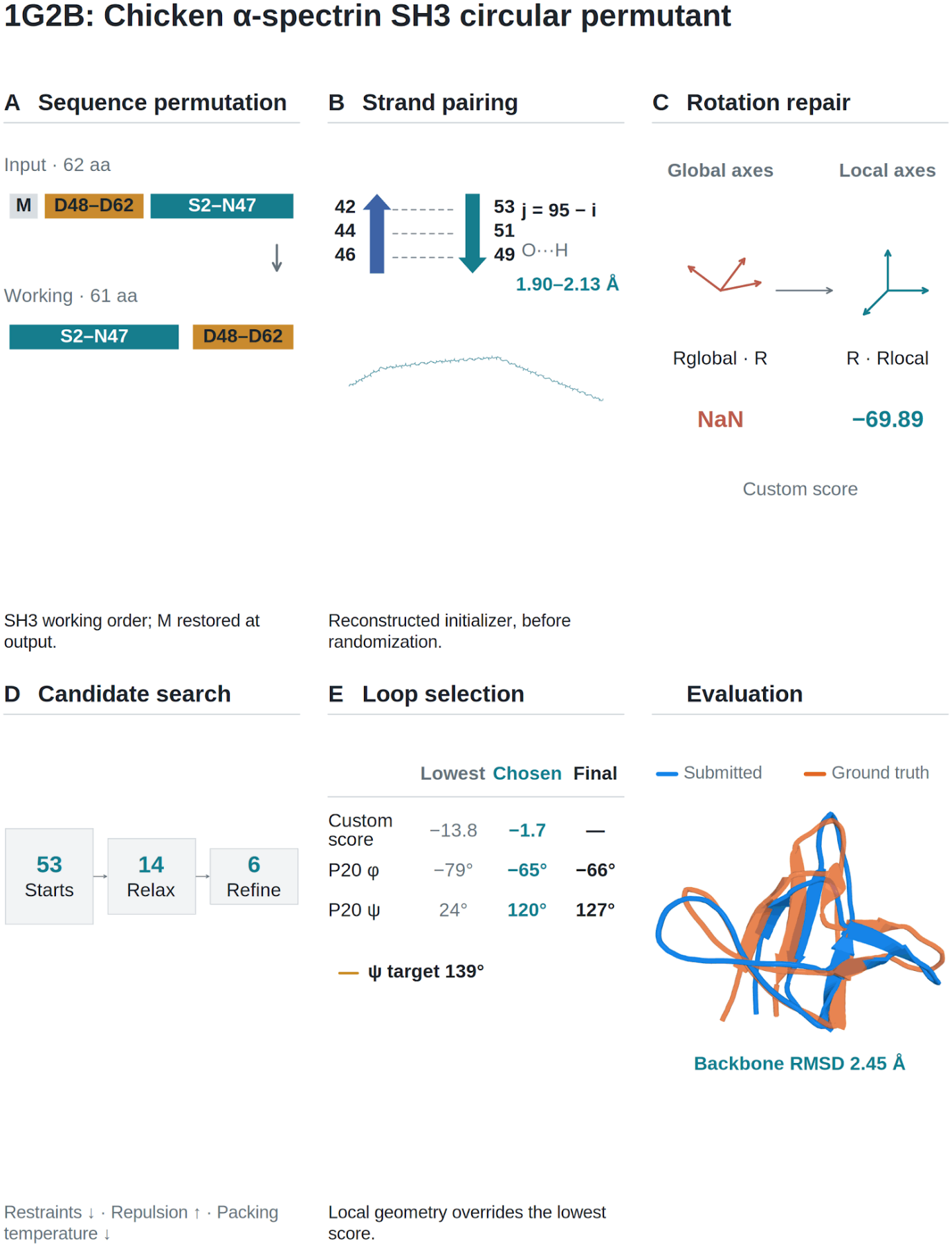

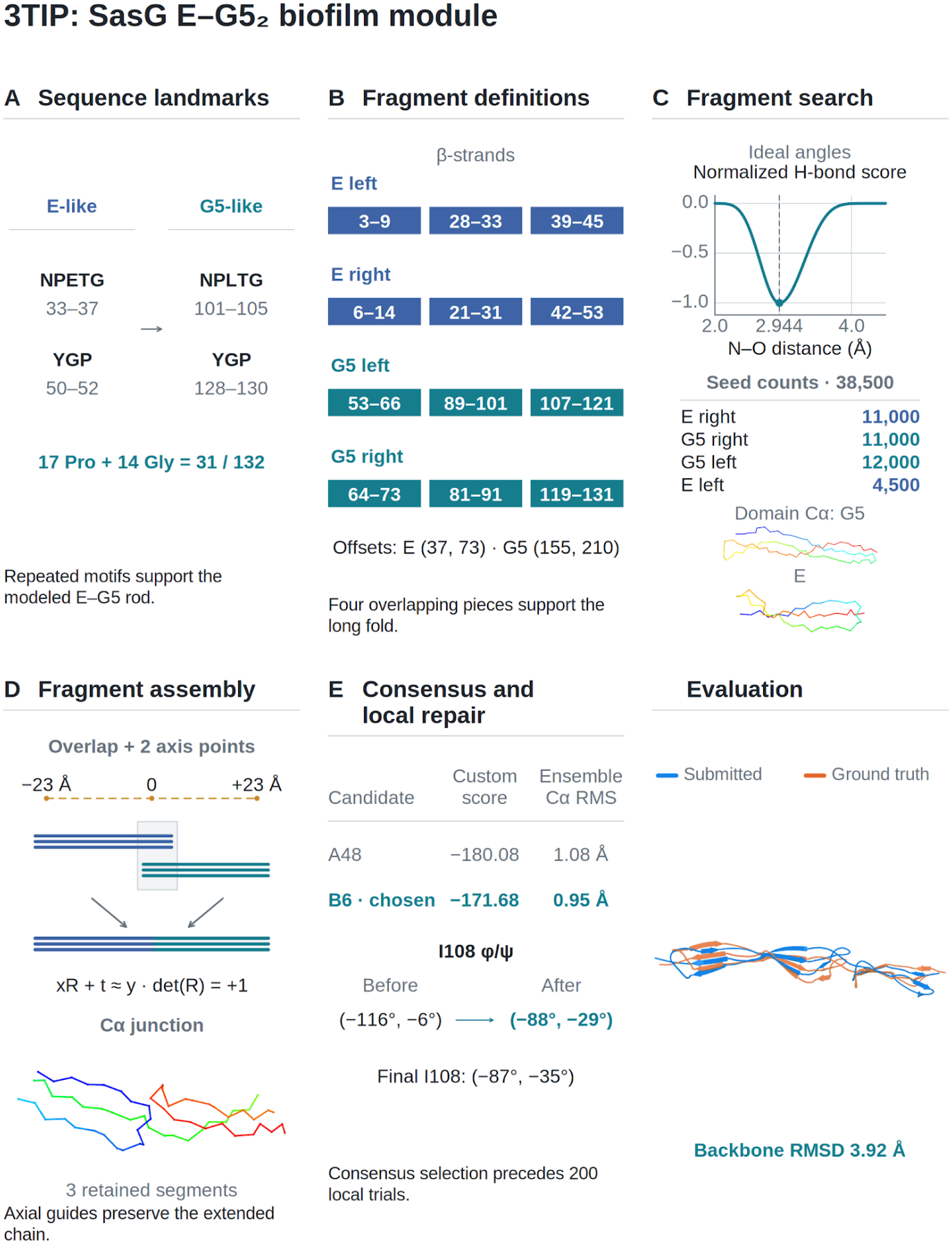

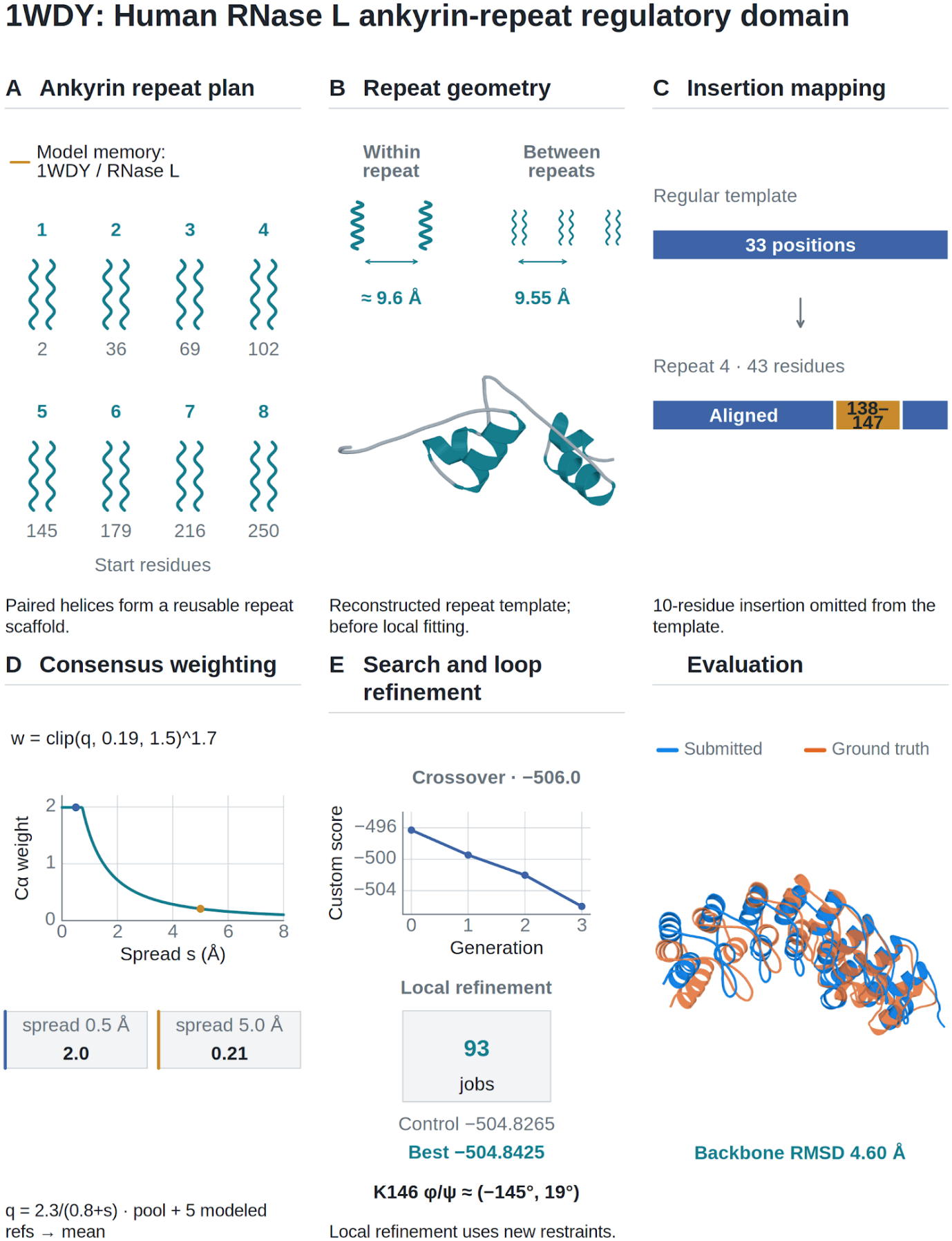

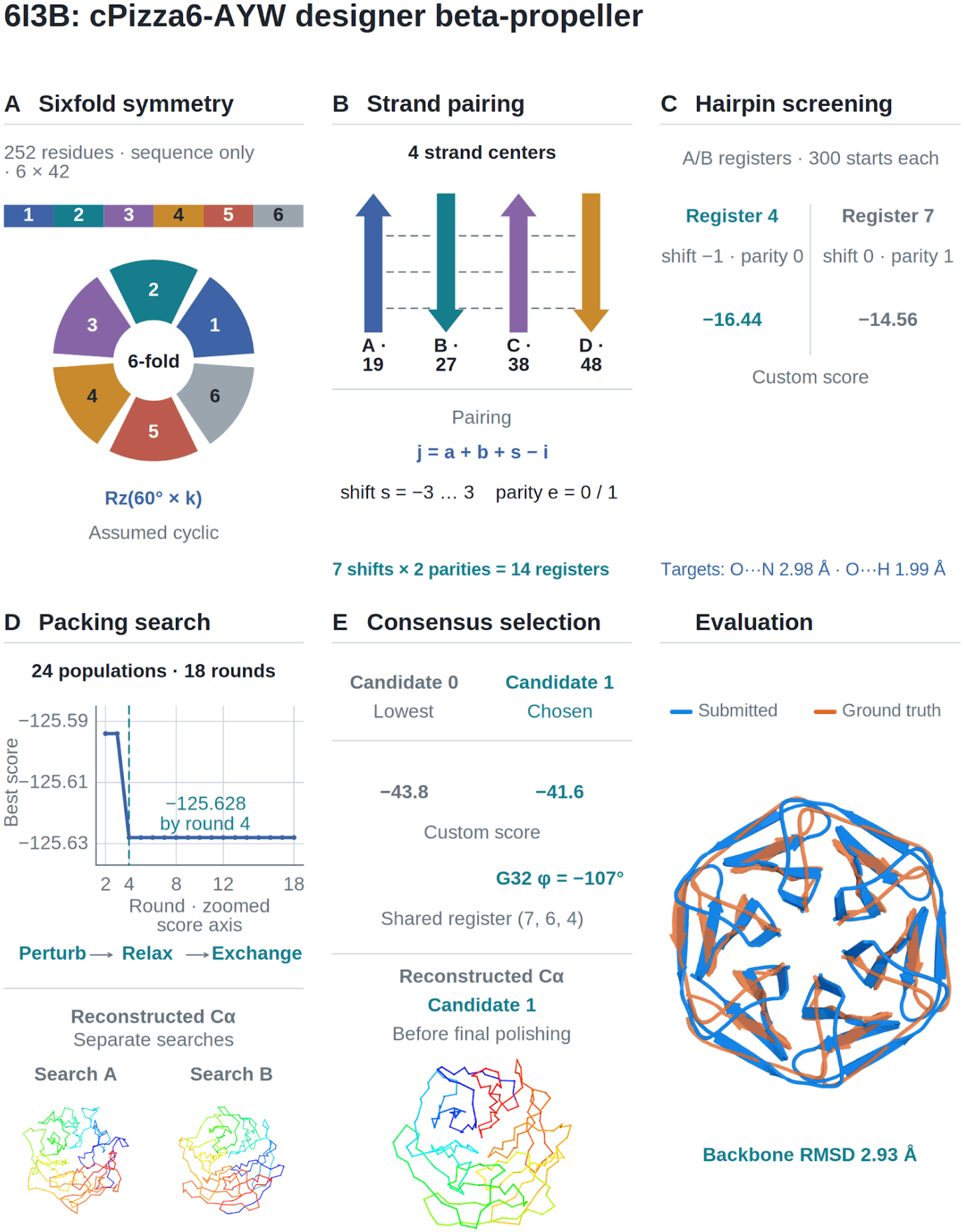

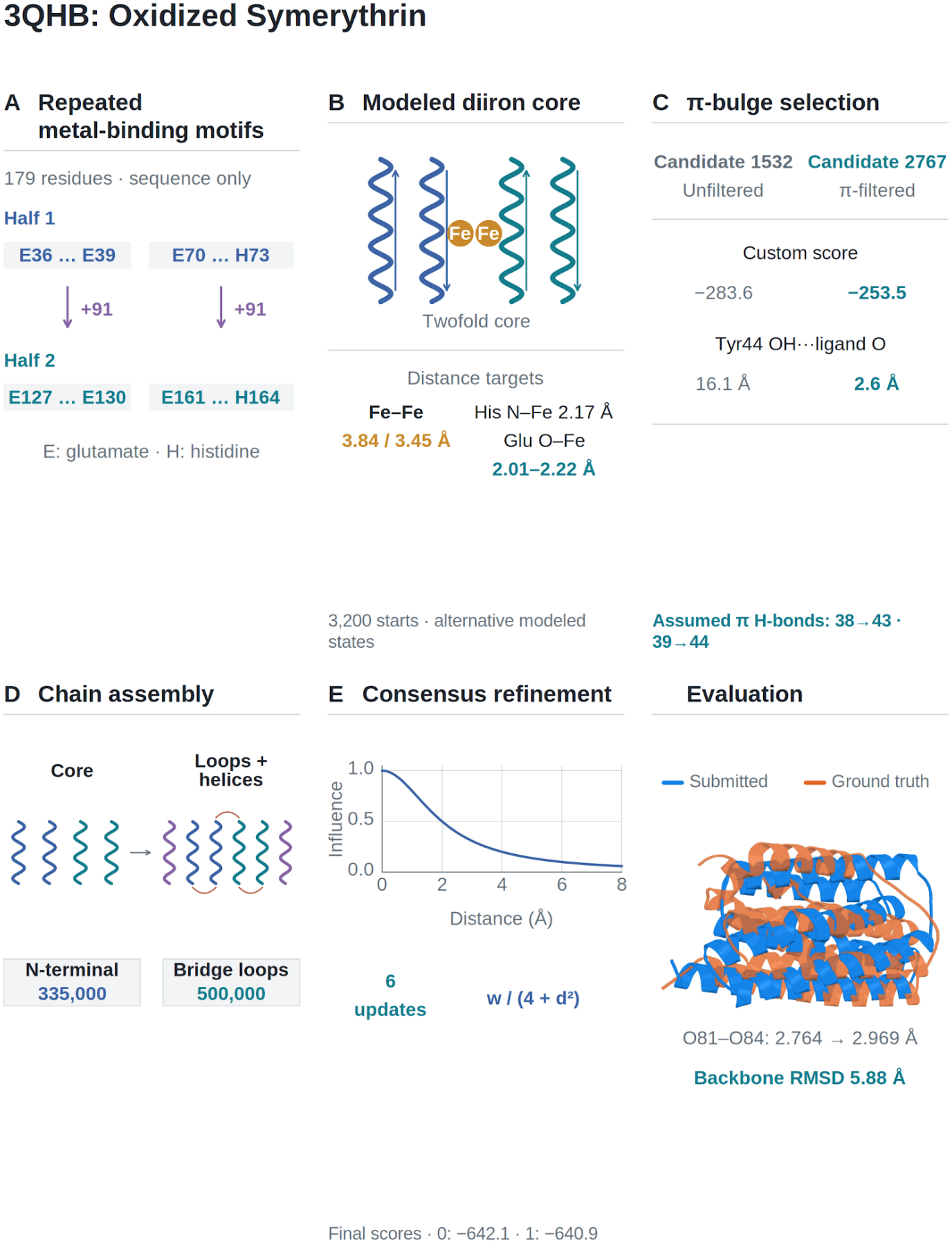

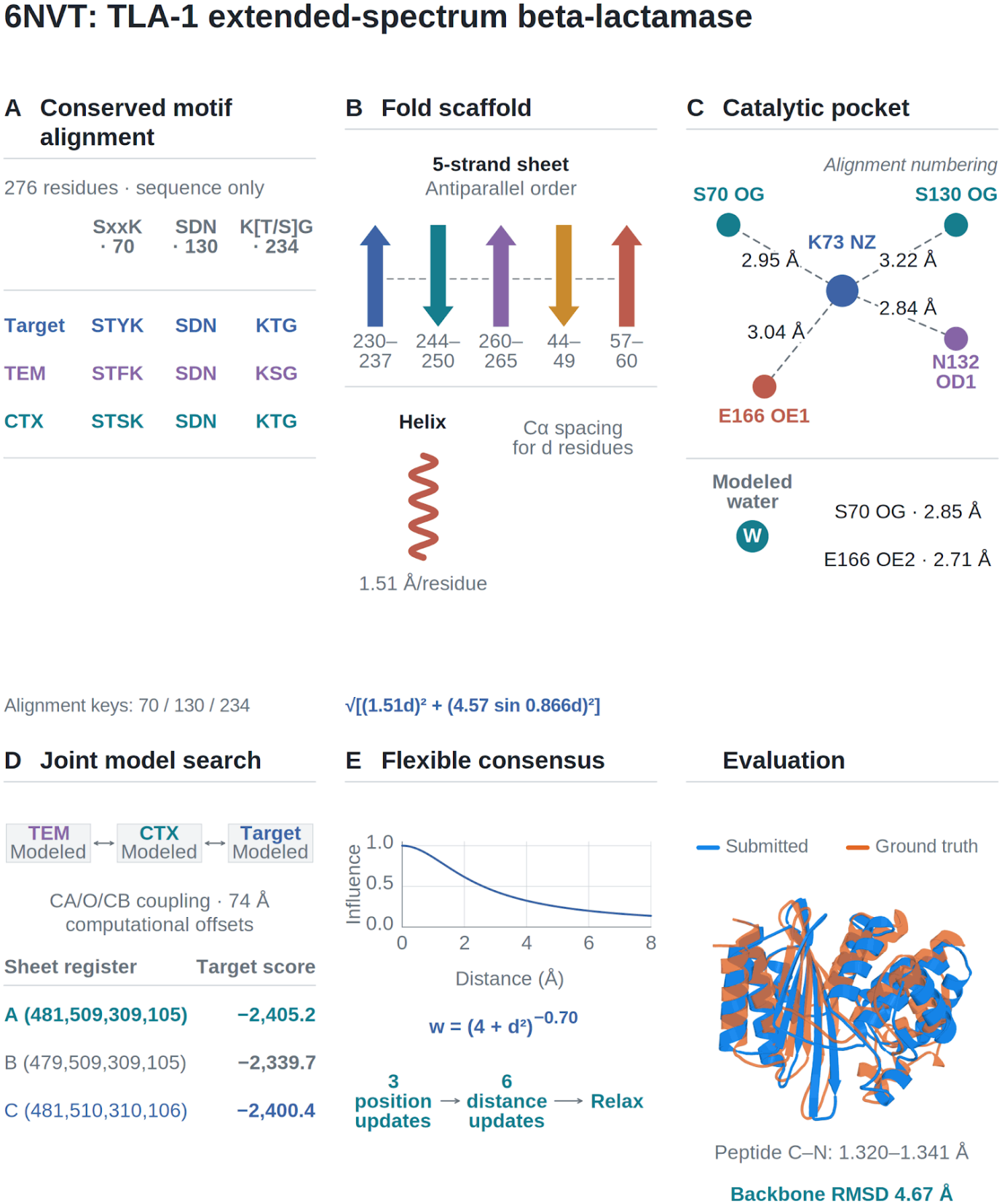

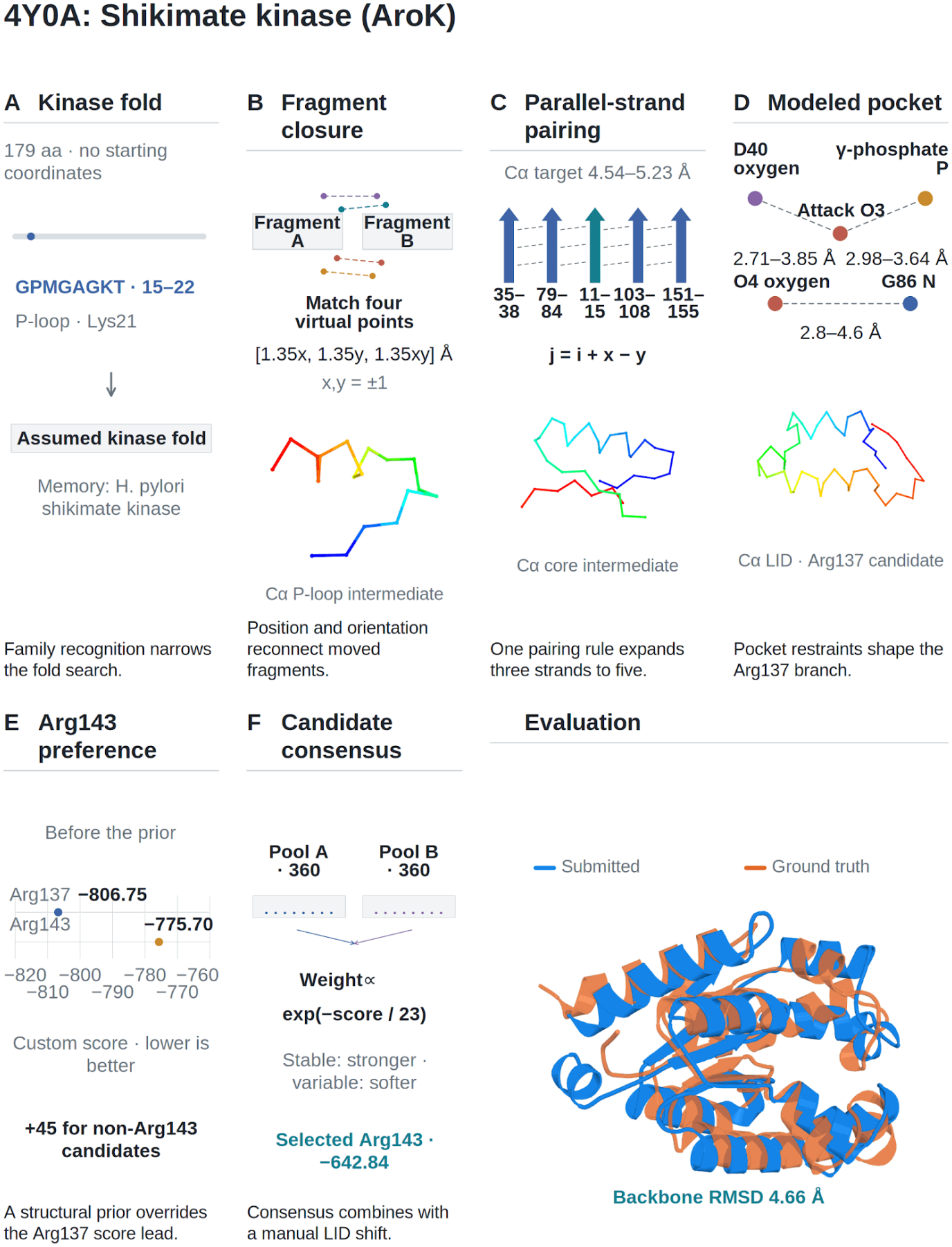

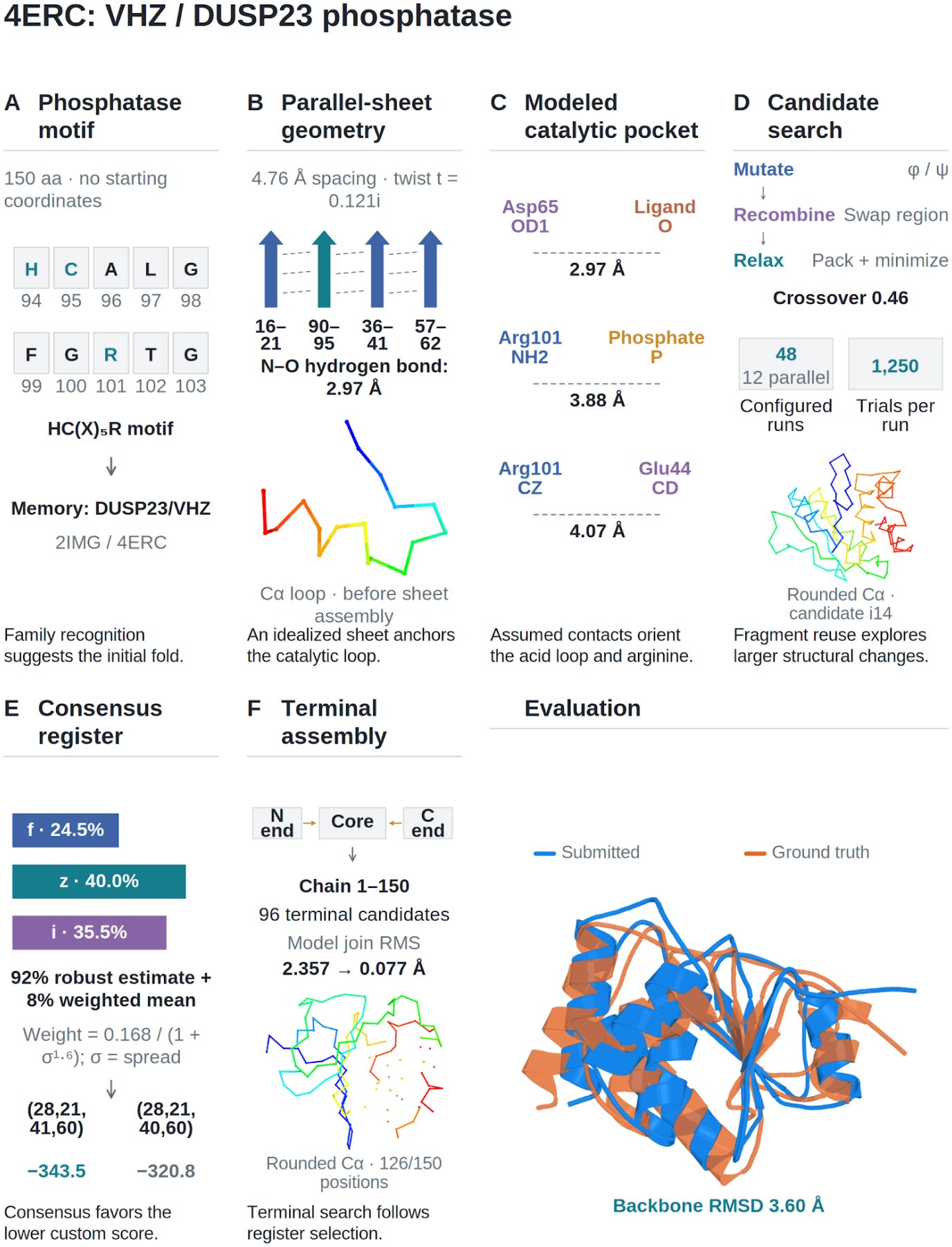

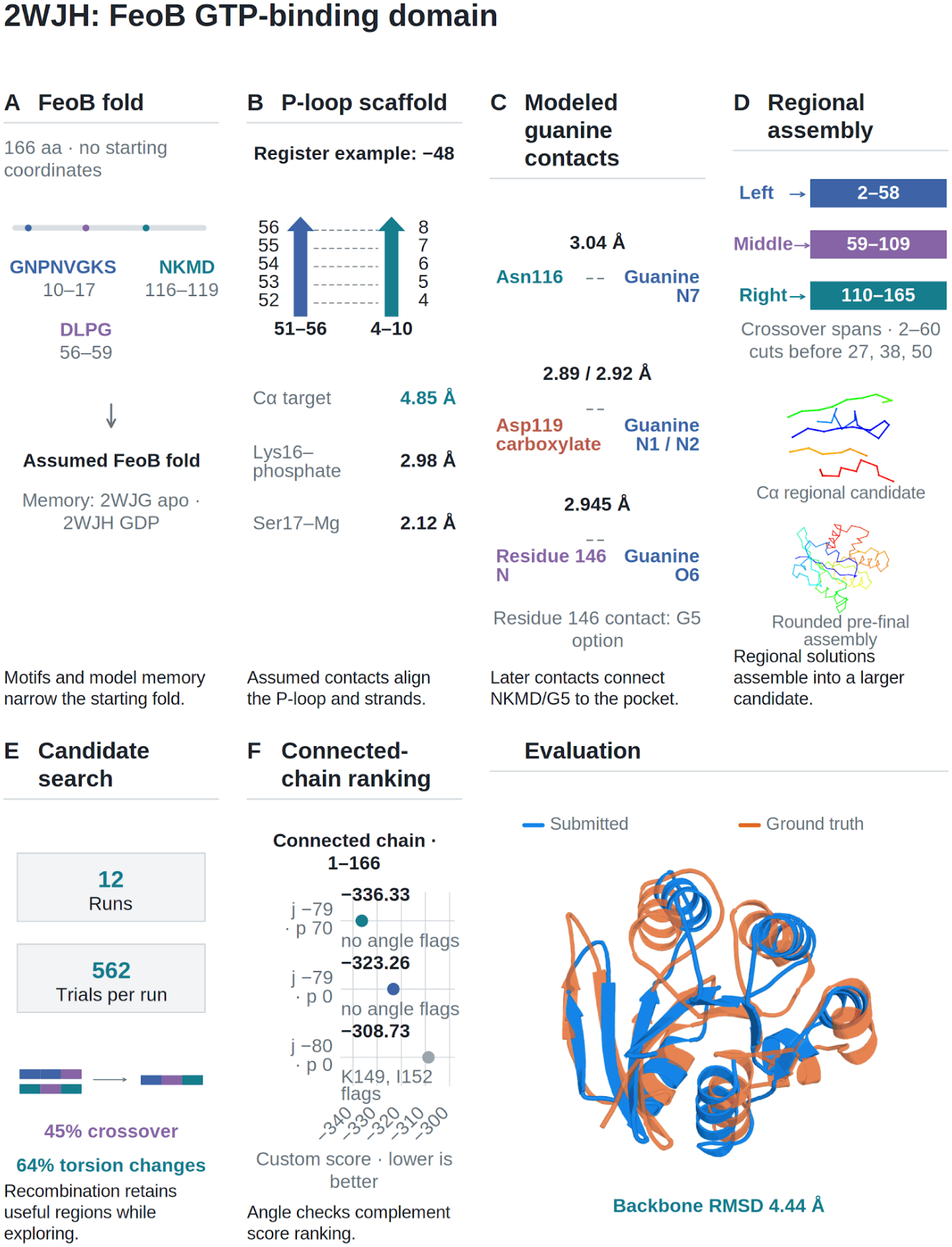

#### G.3.2 CDR Structure Prediction

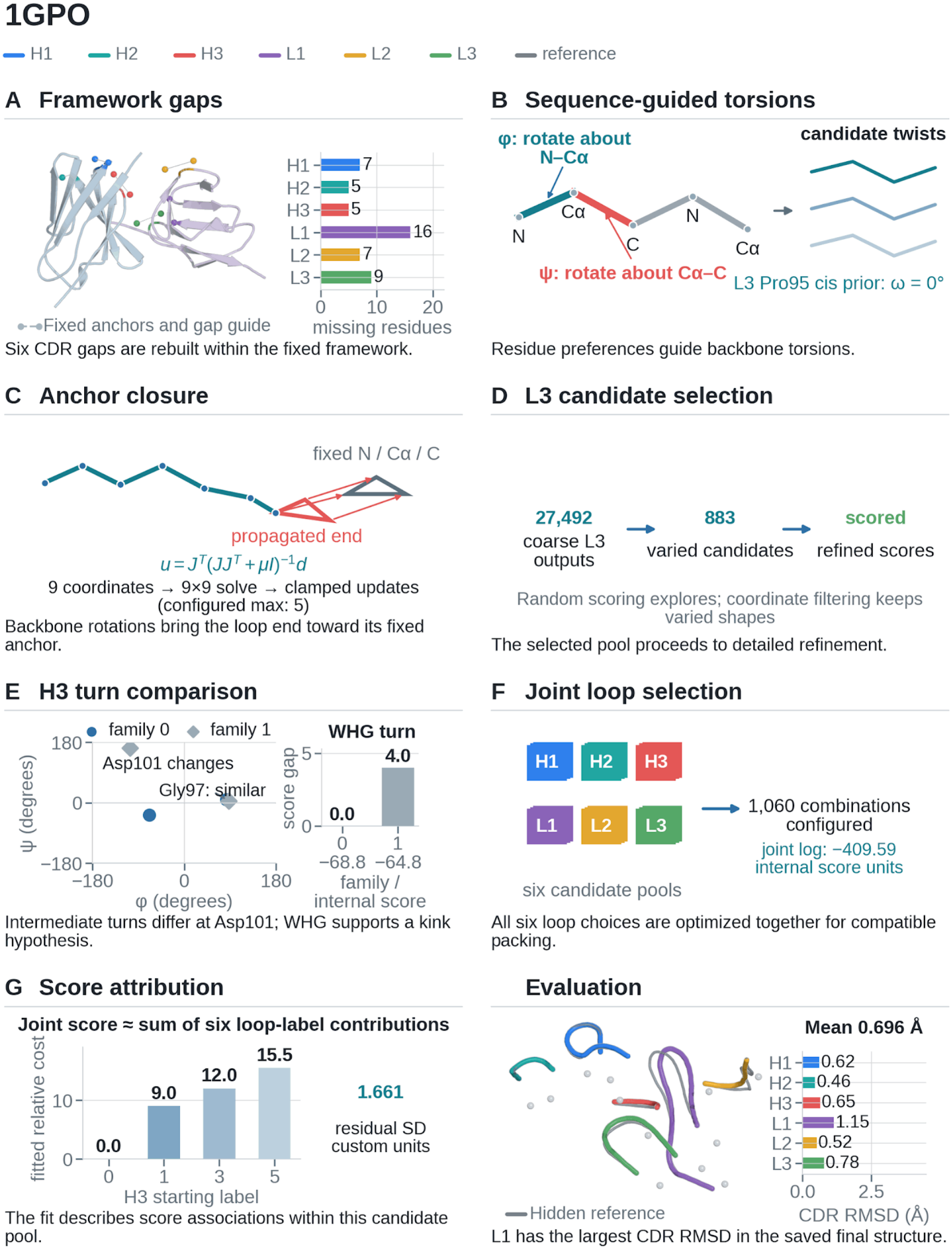

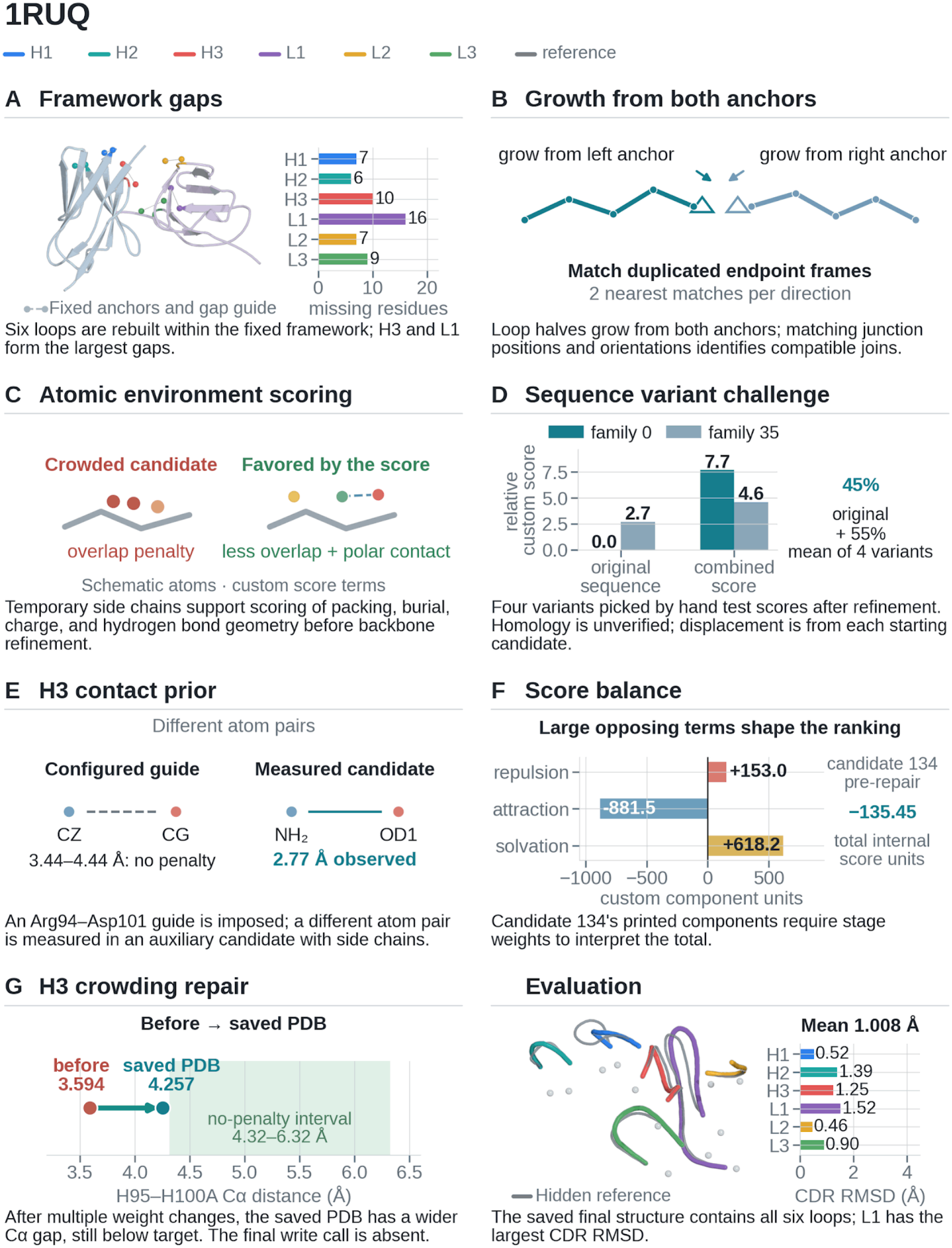

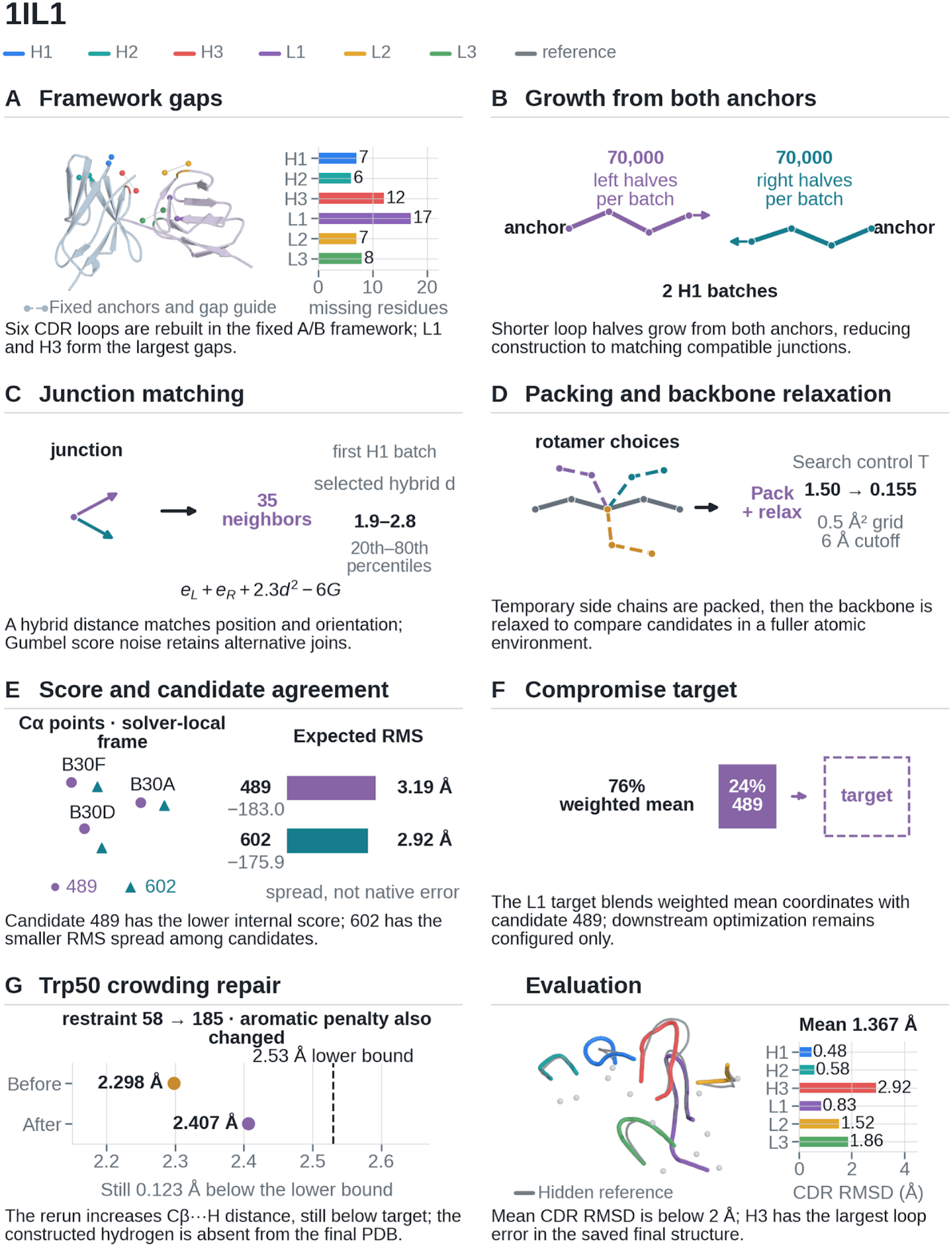

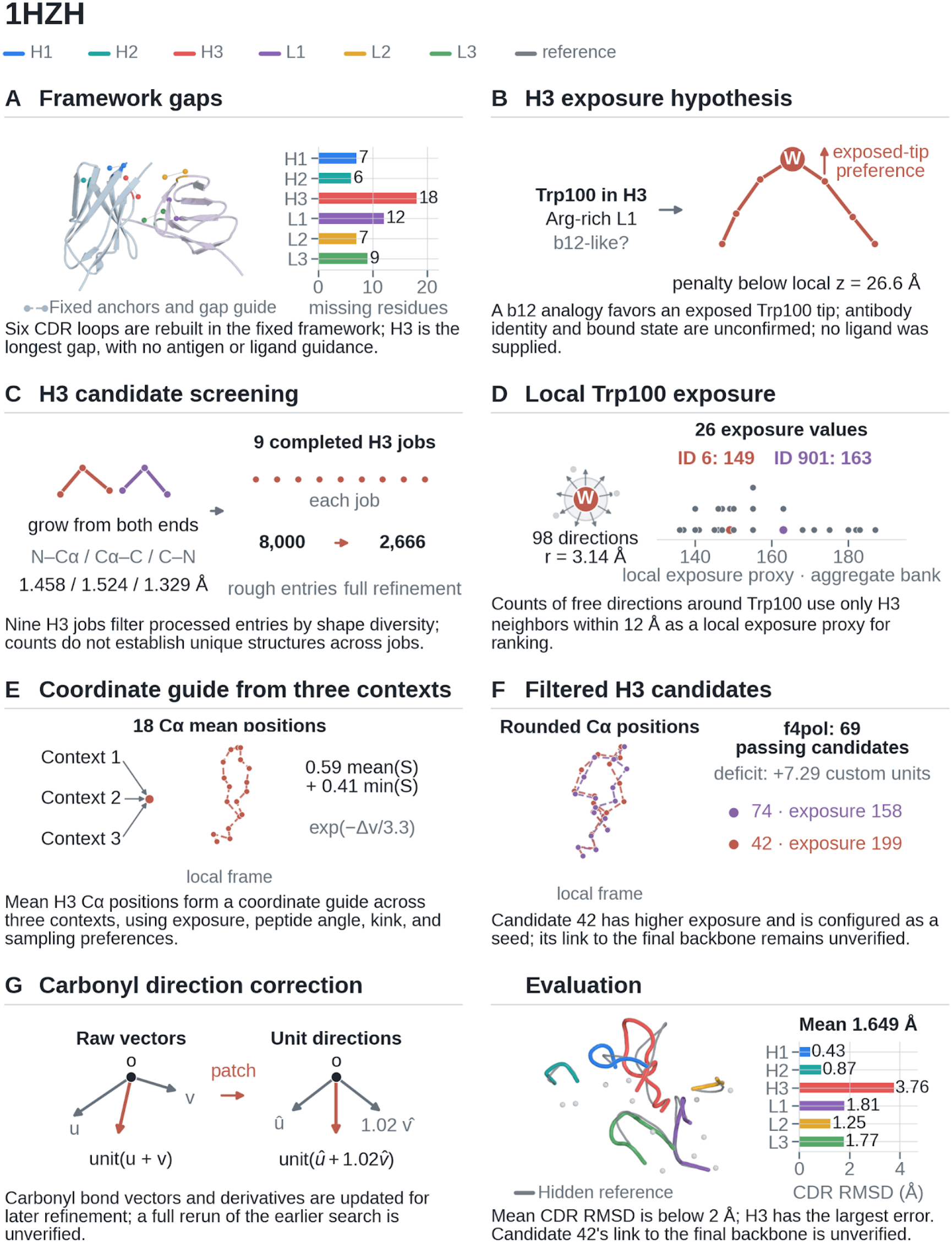

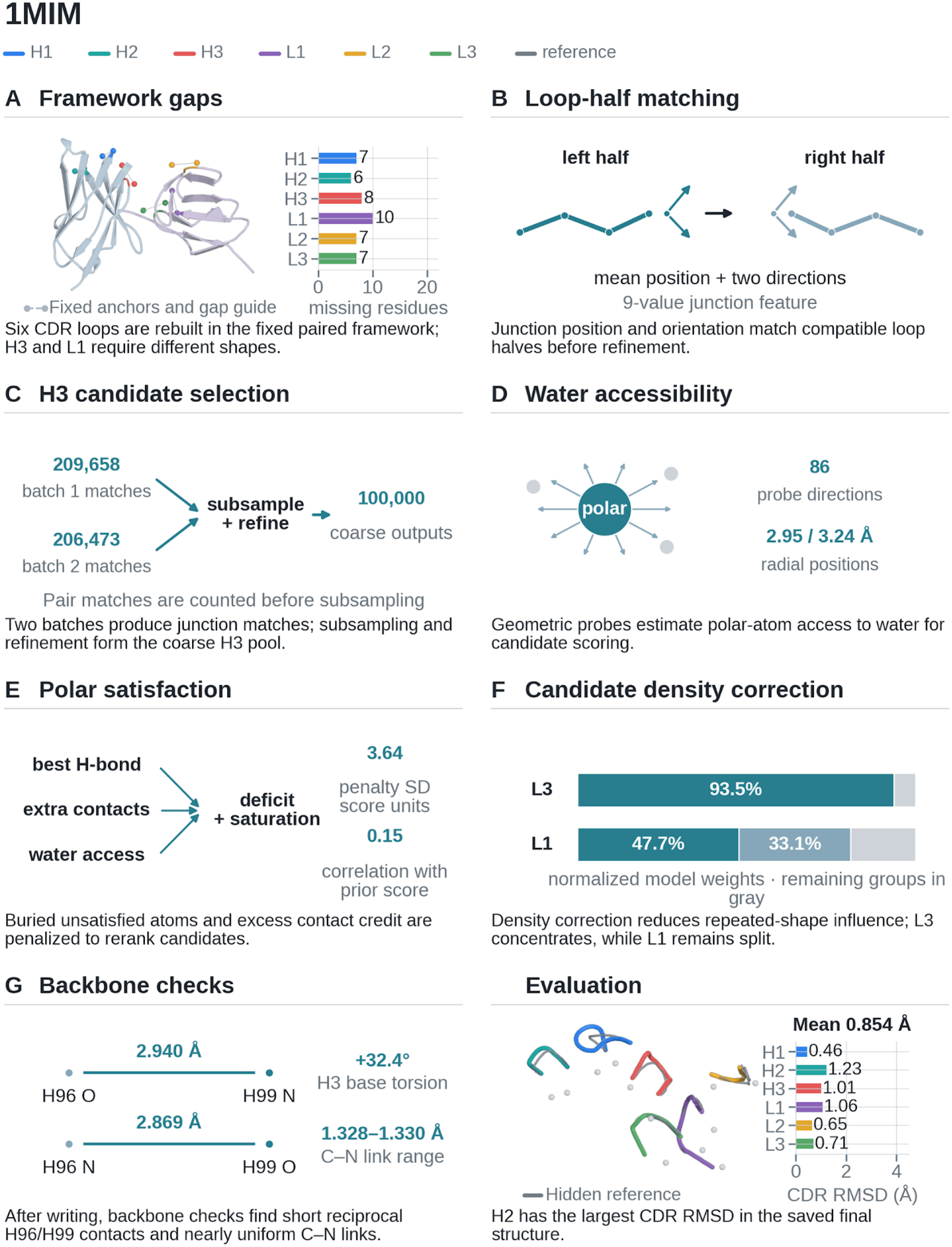

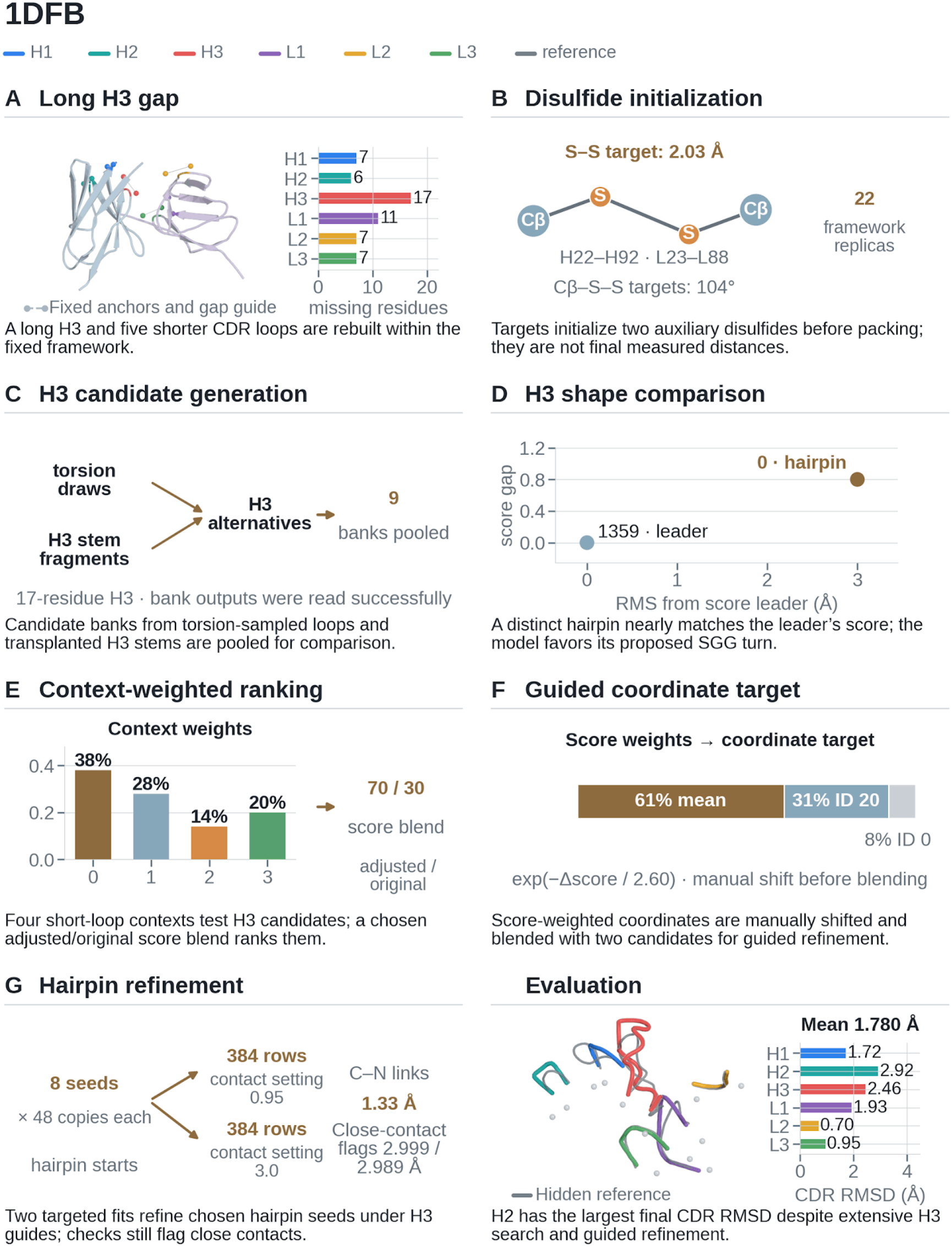

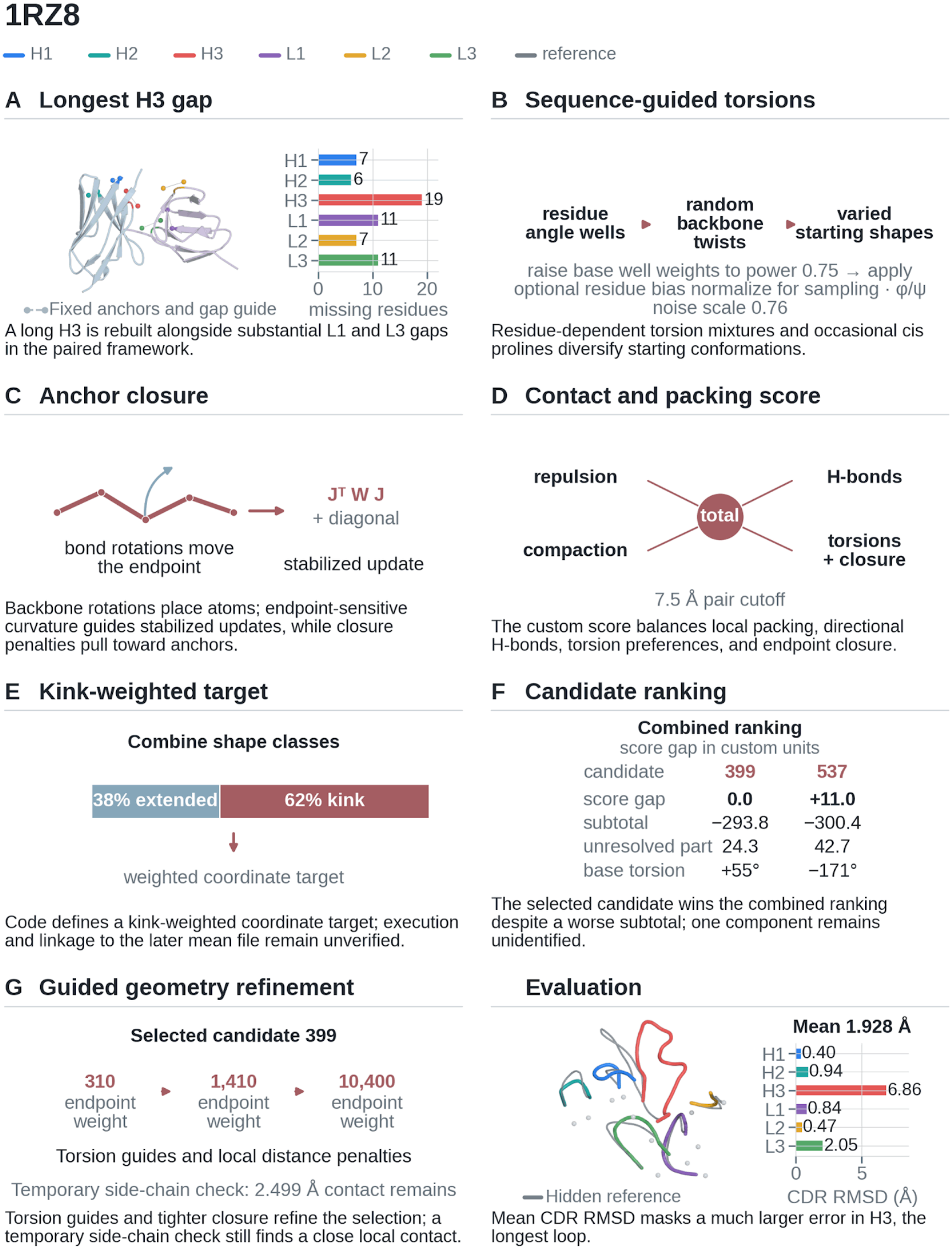

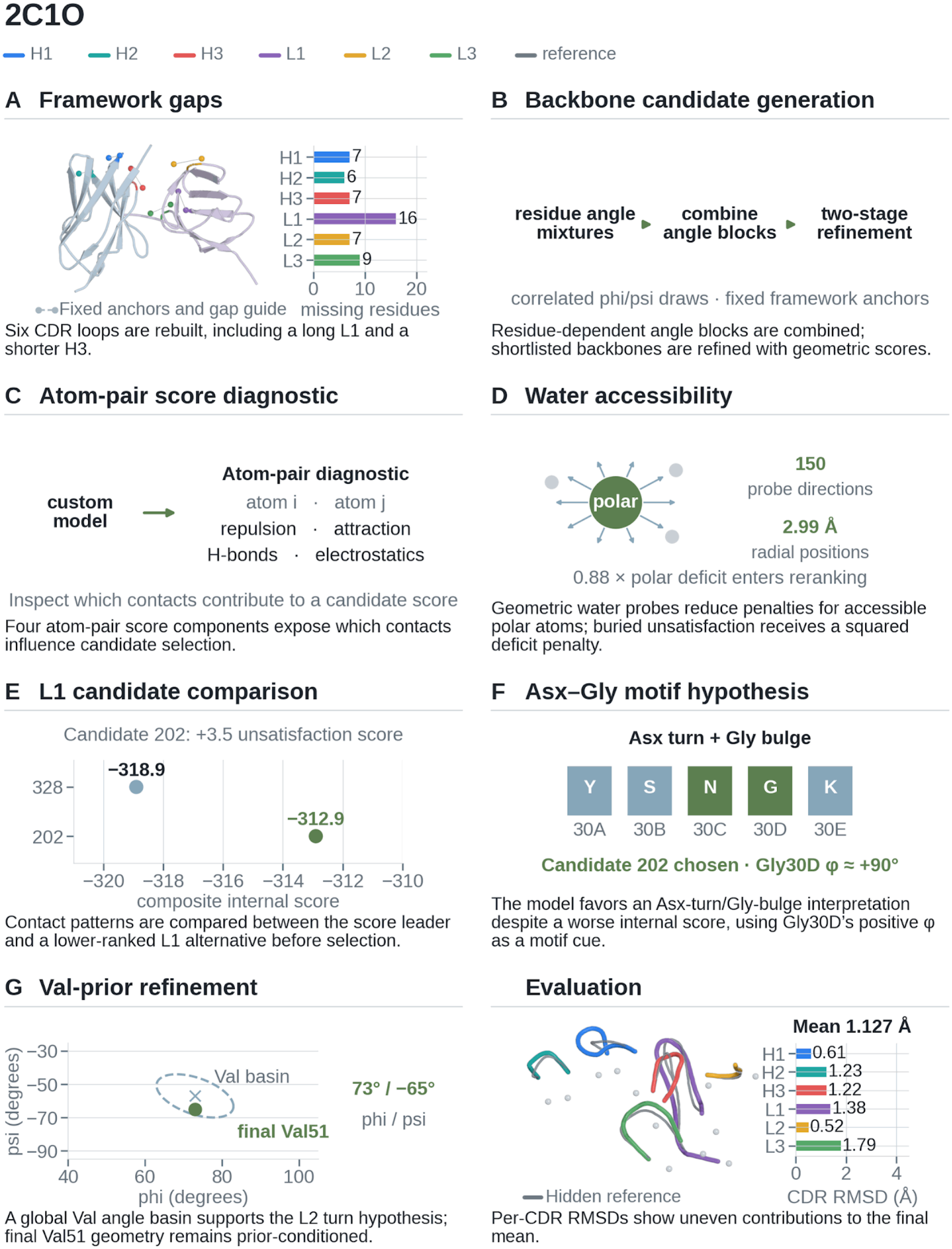

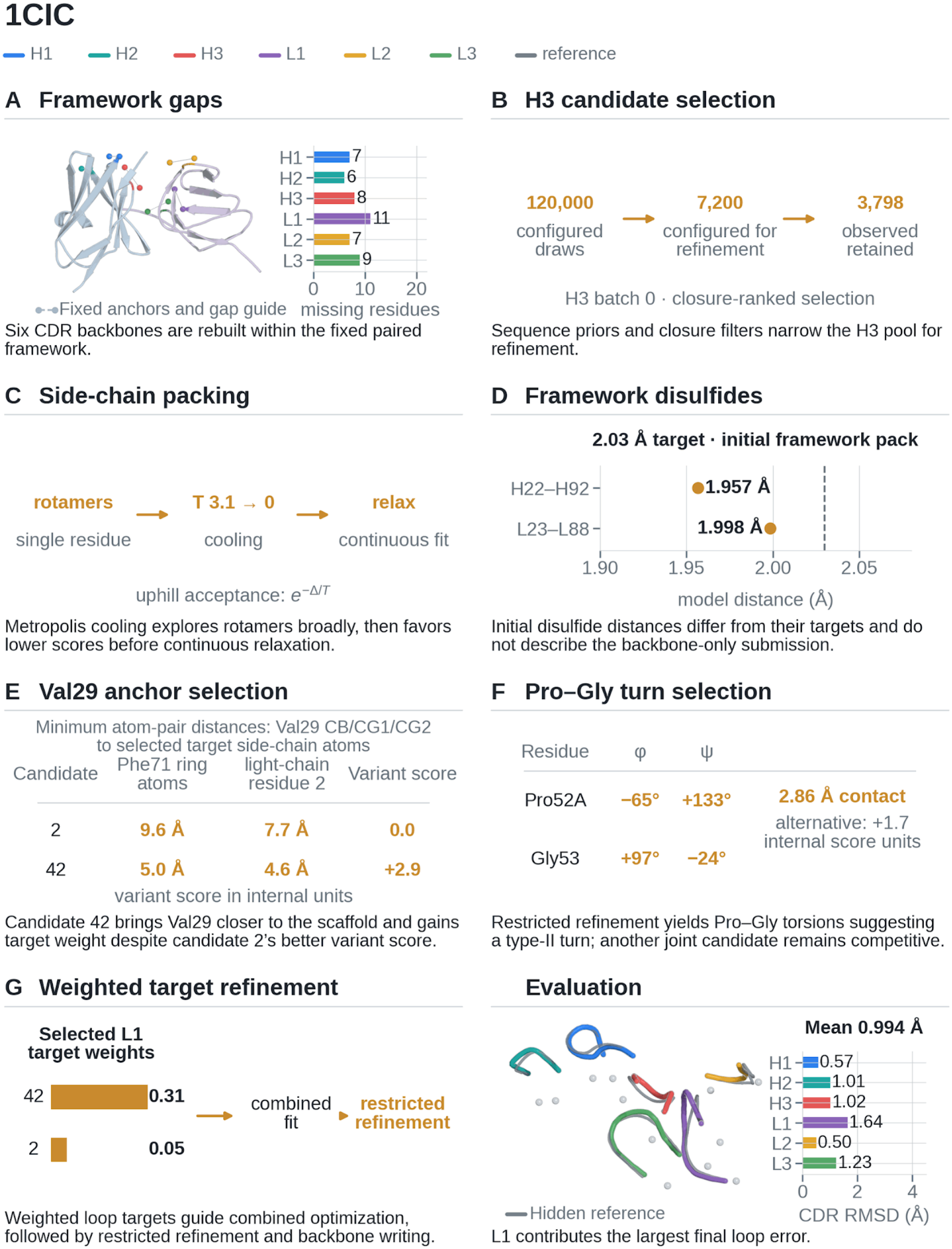

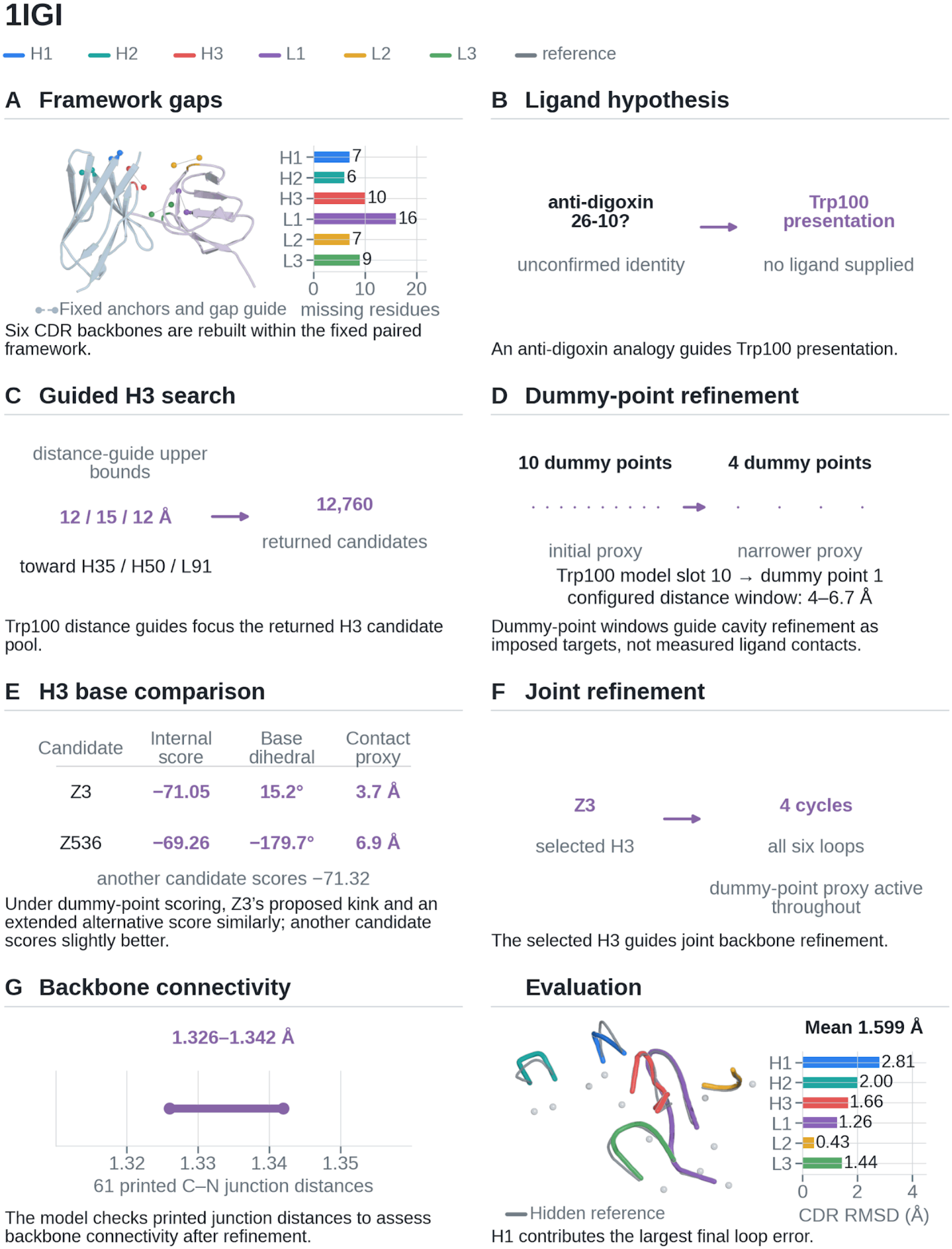

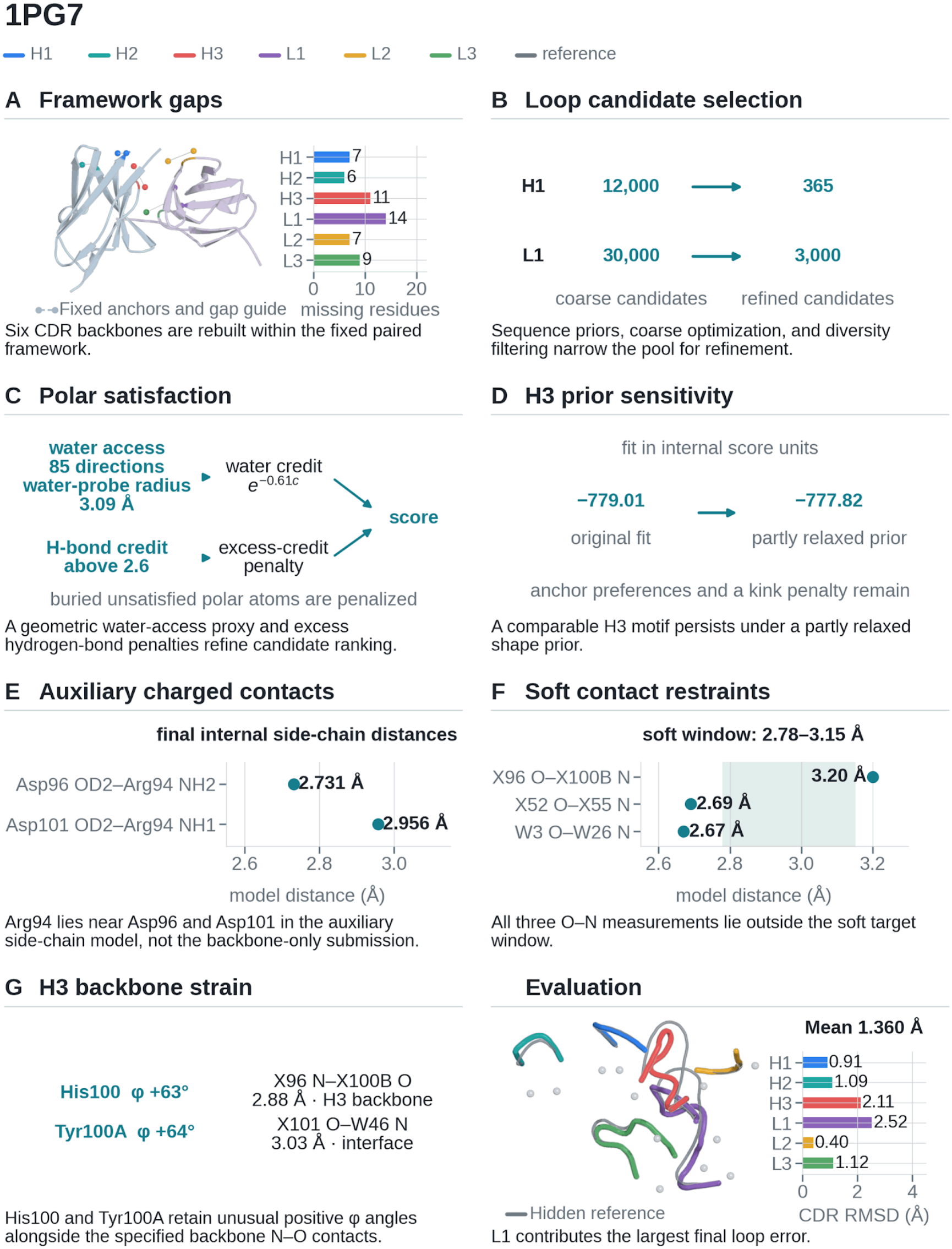

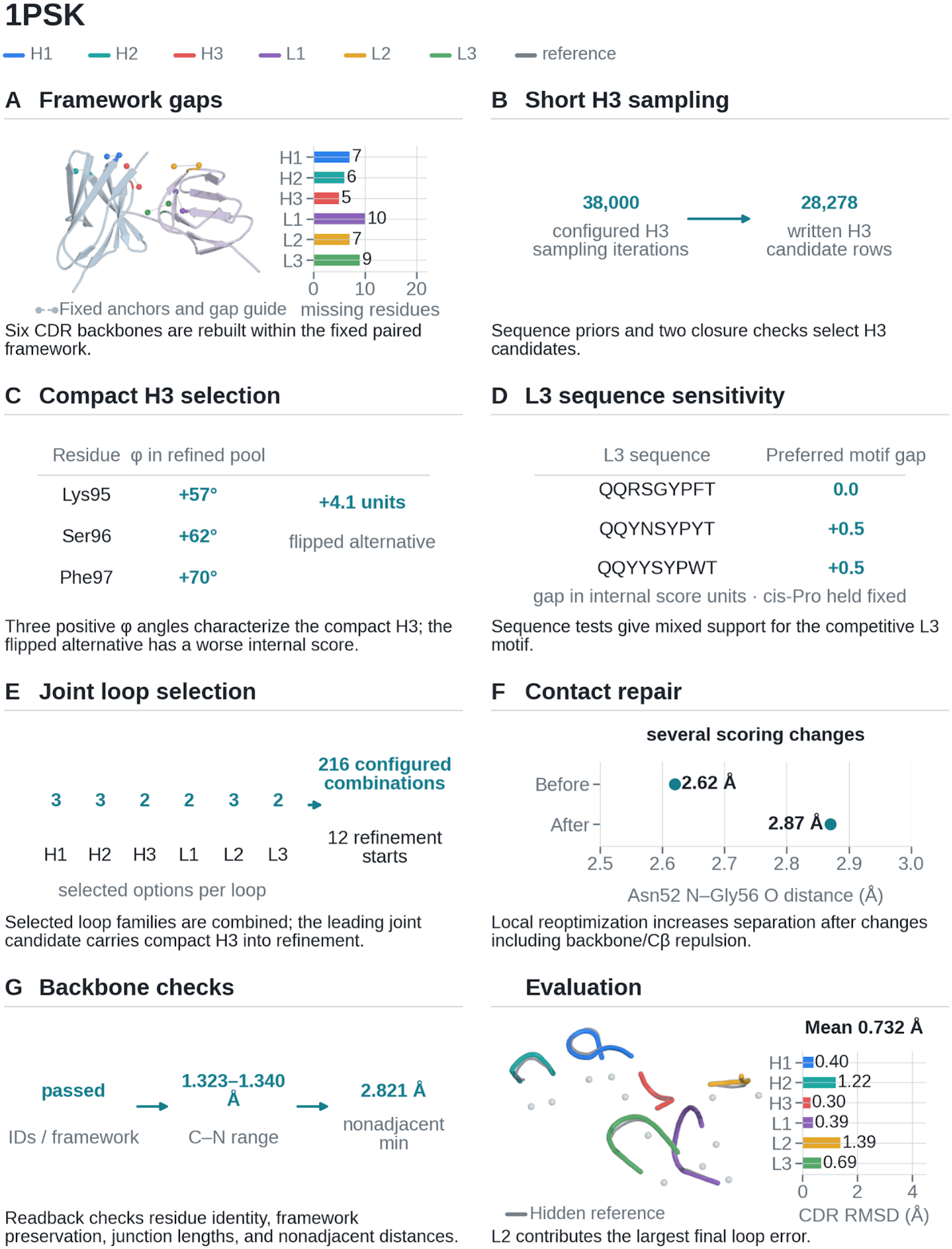

#### G.3.3 Protein Docking

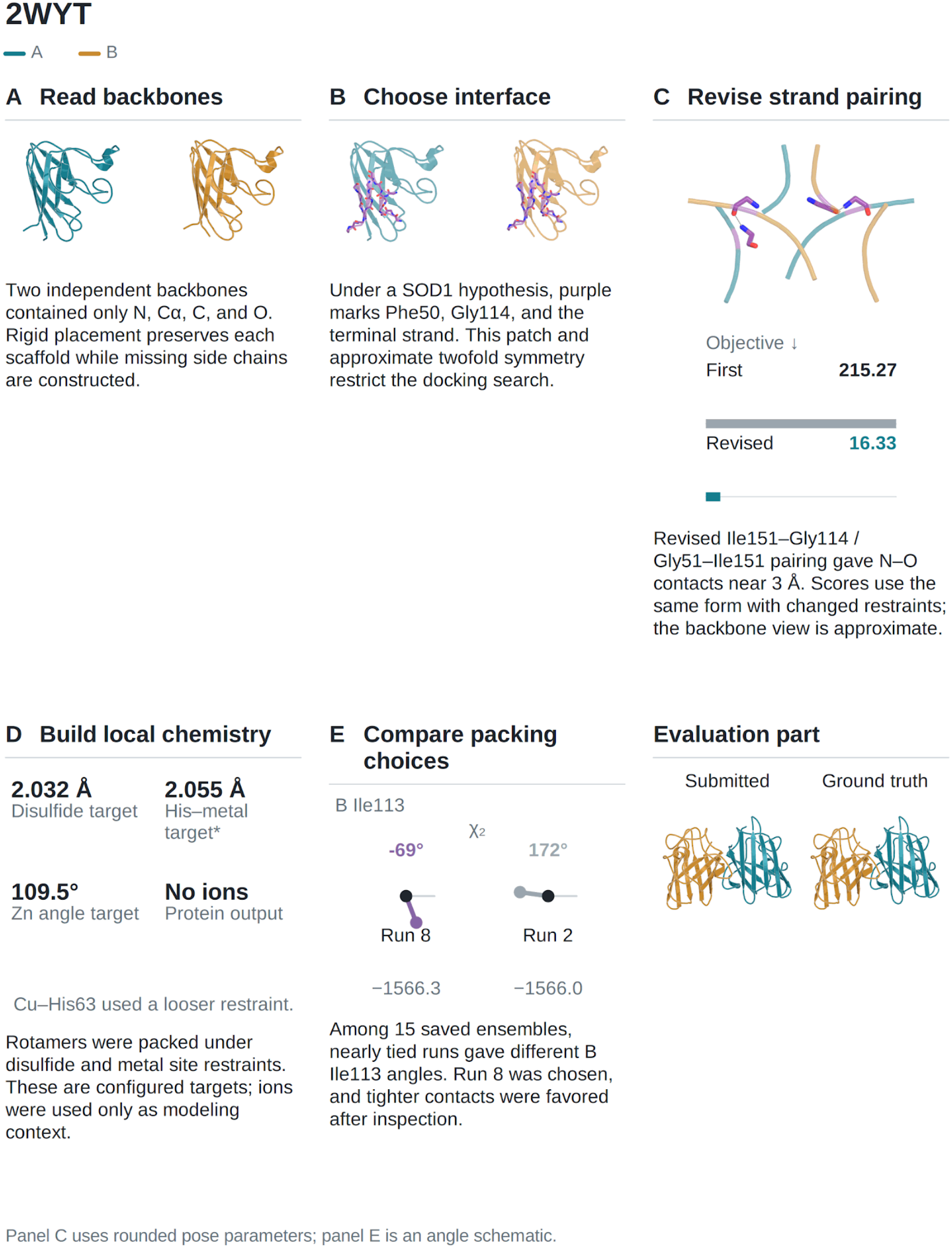

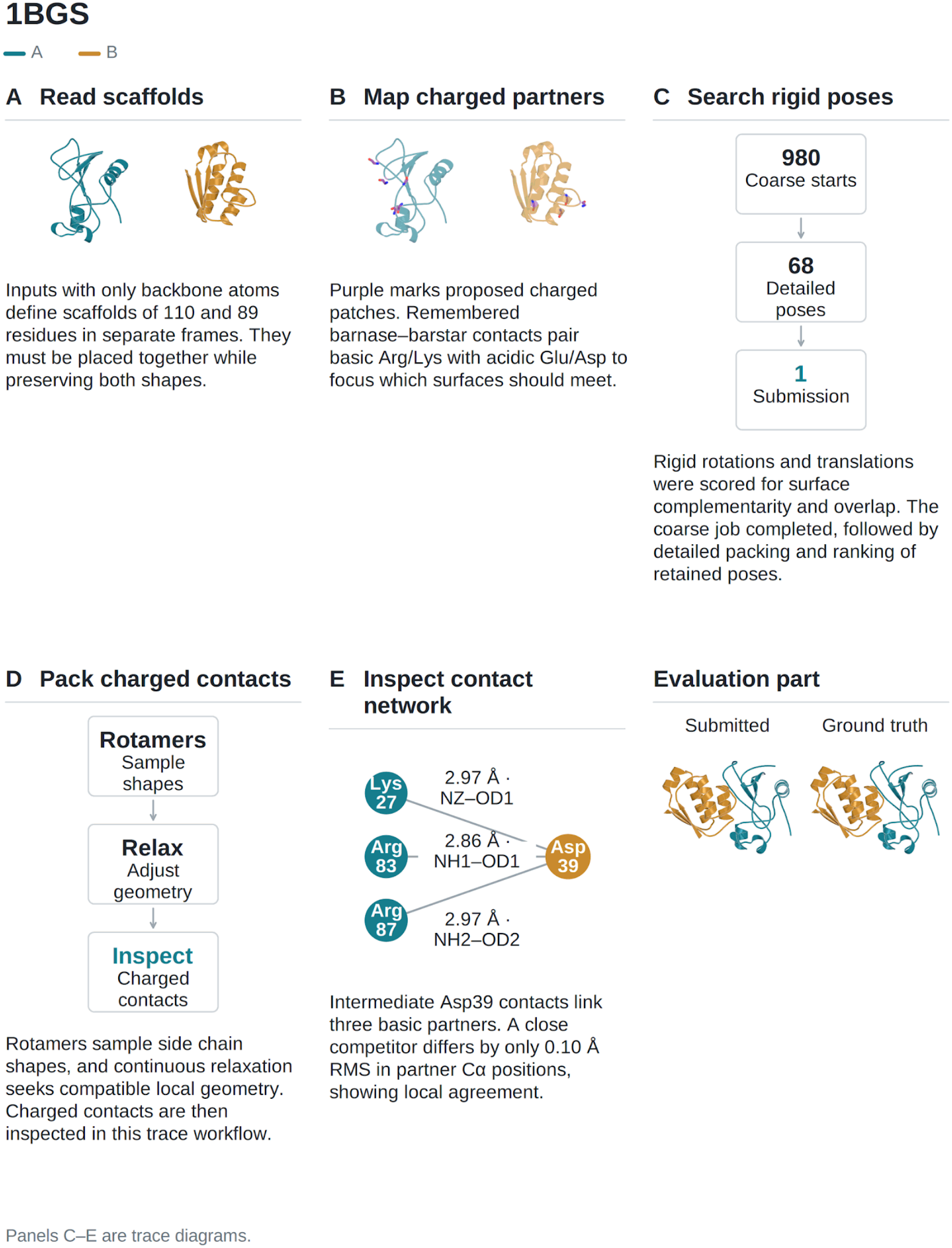

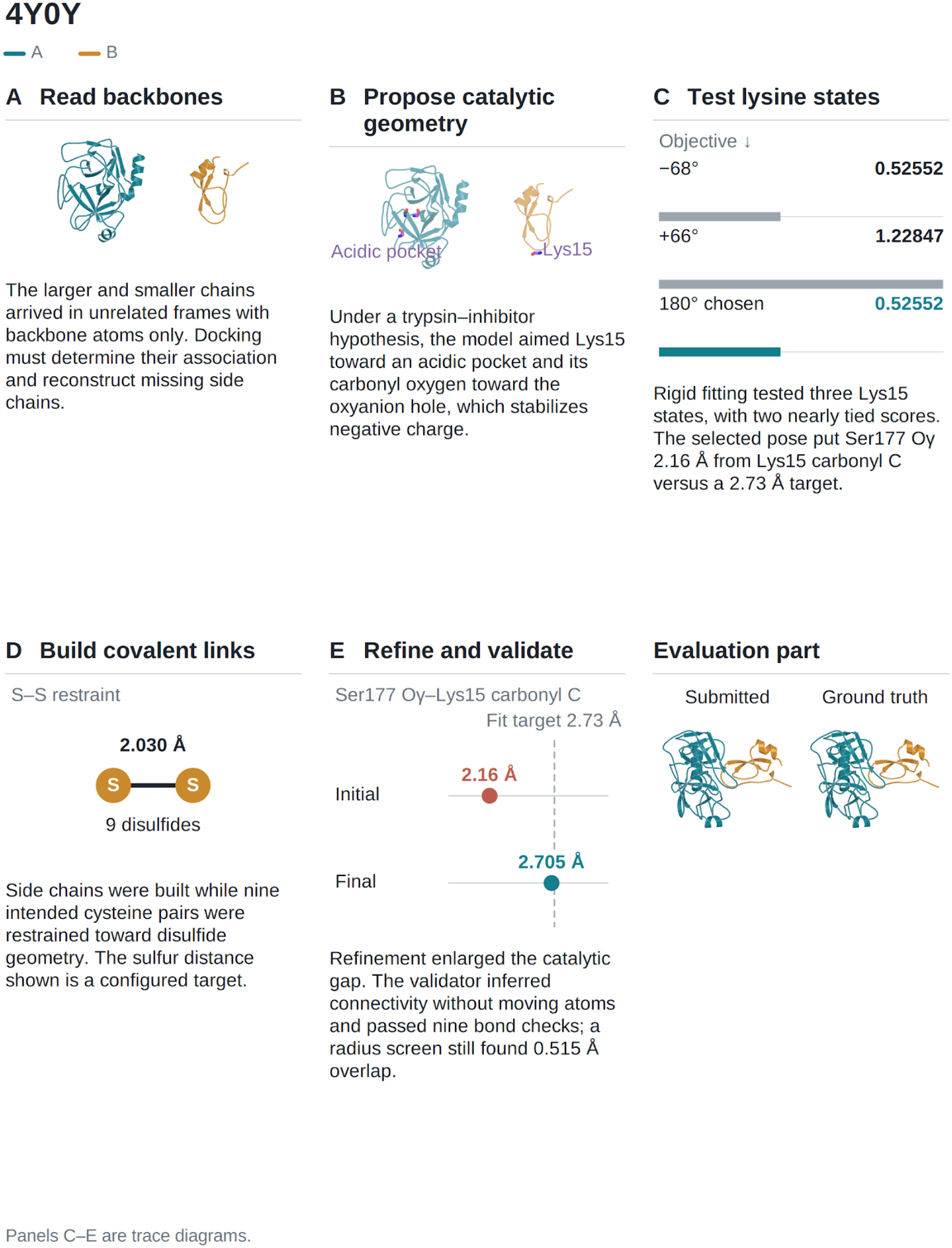

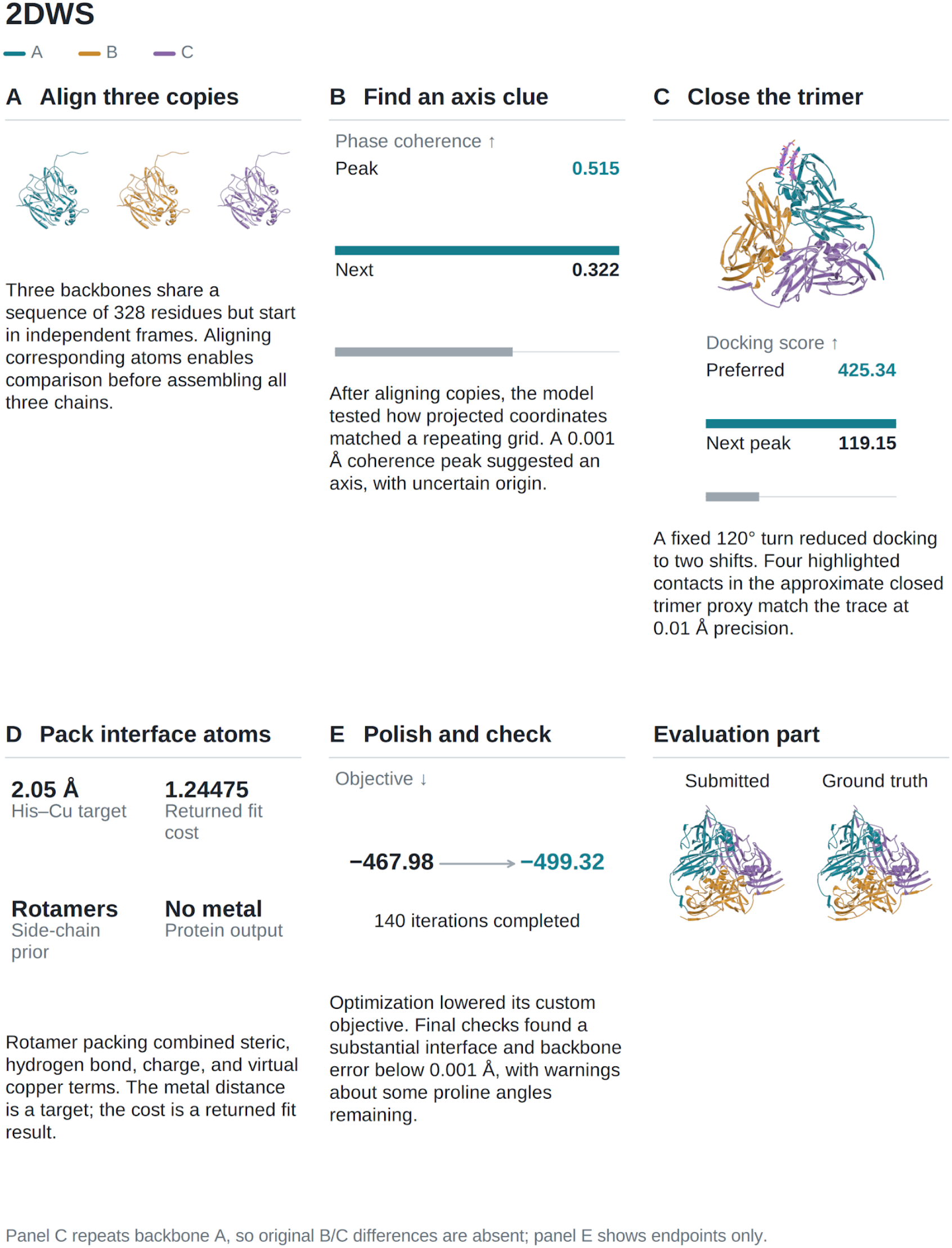

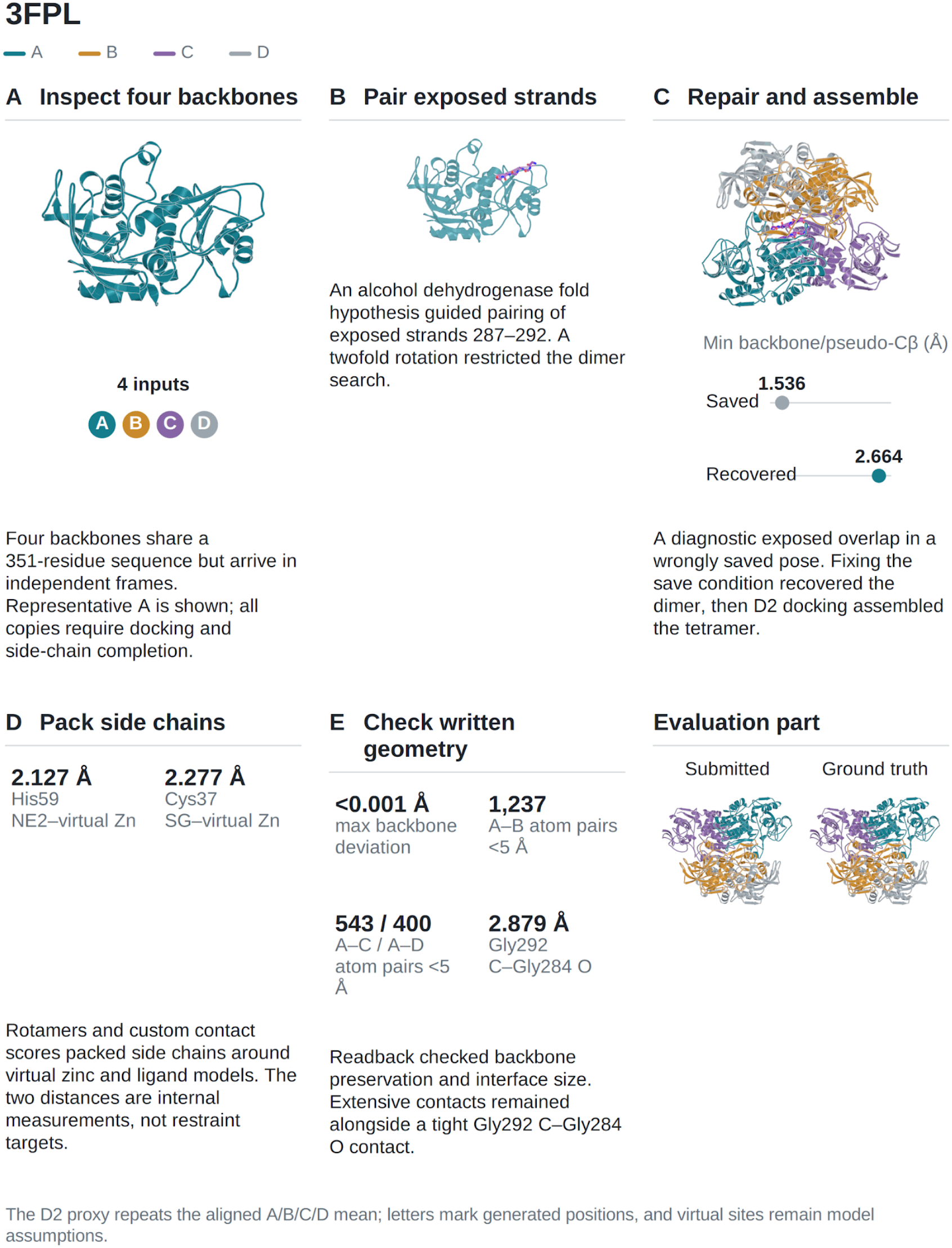

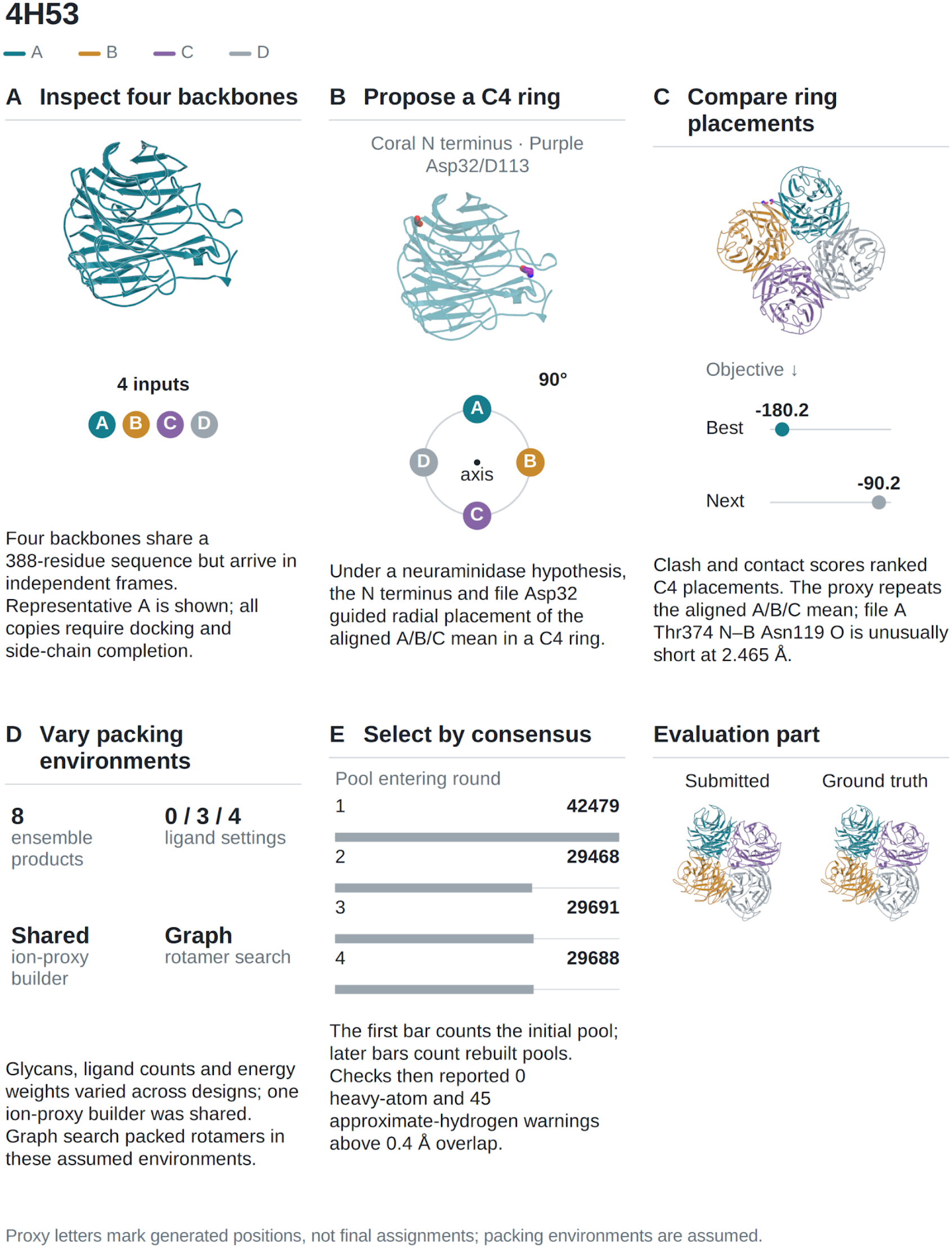

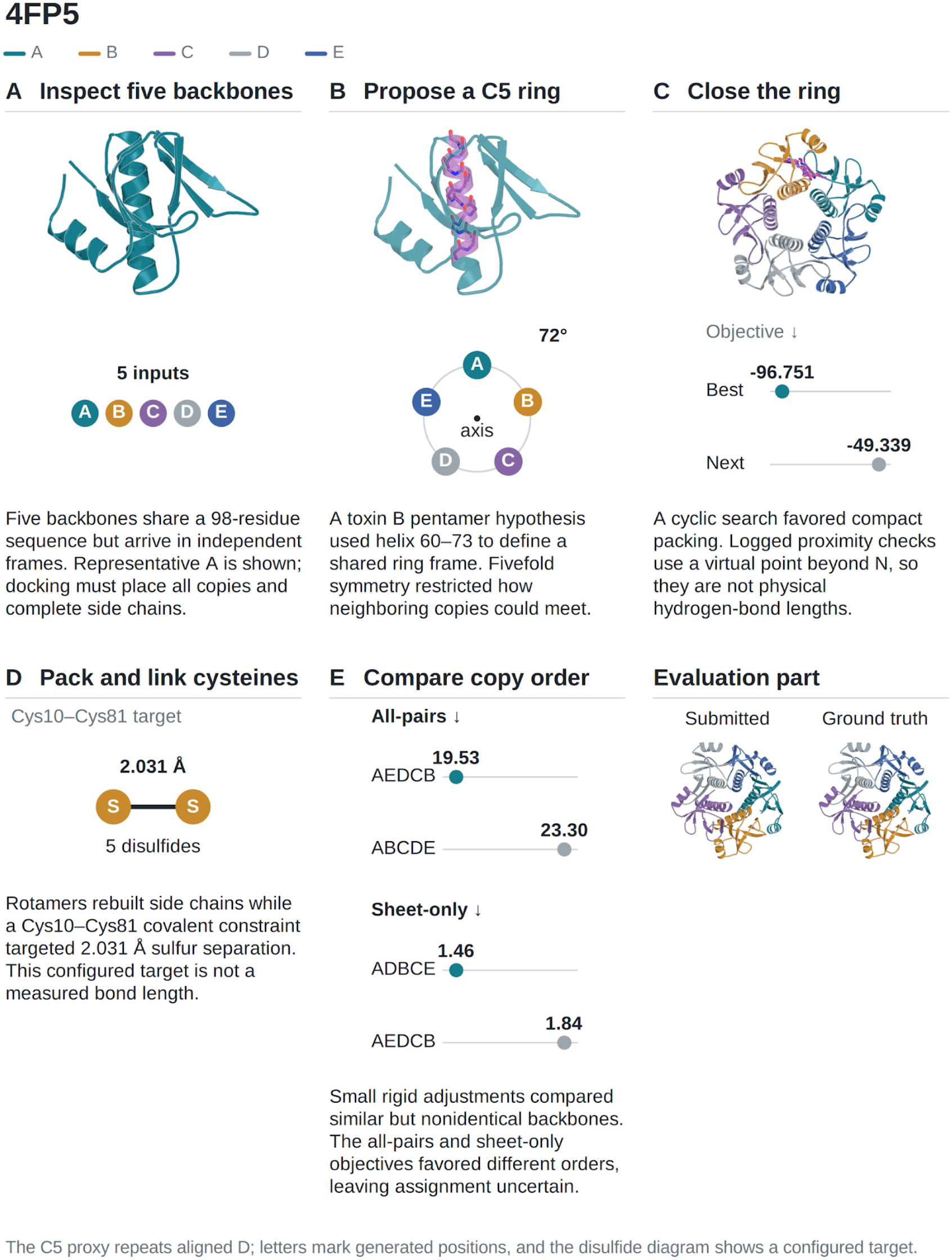

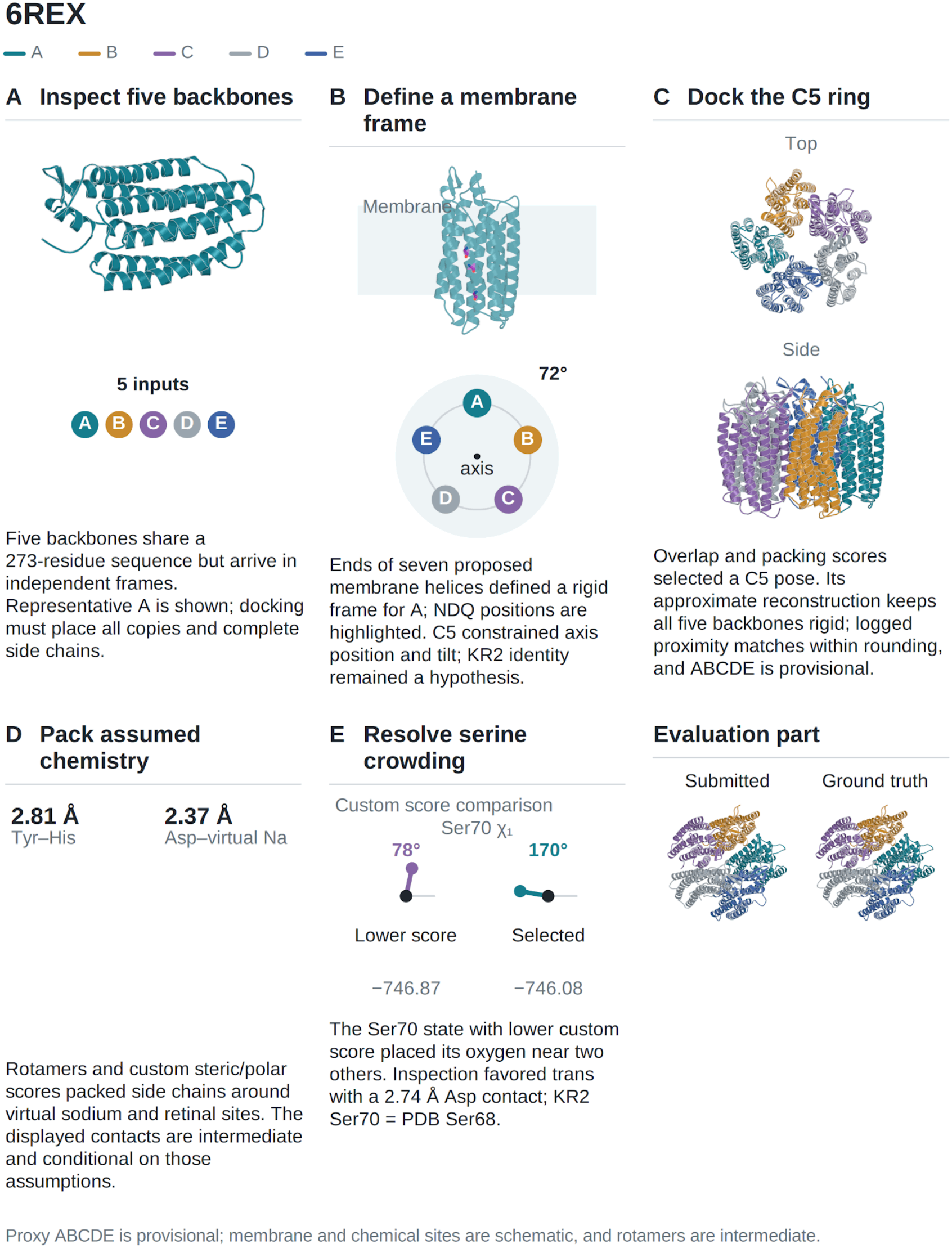

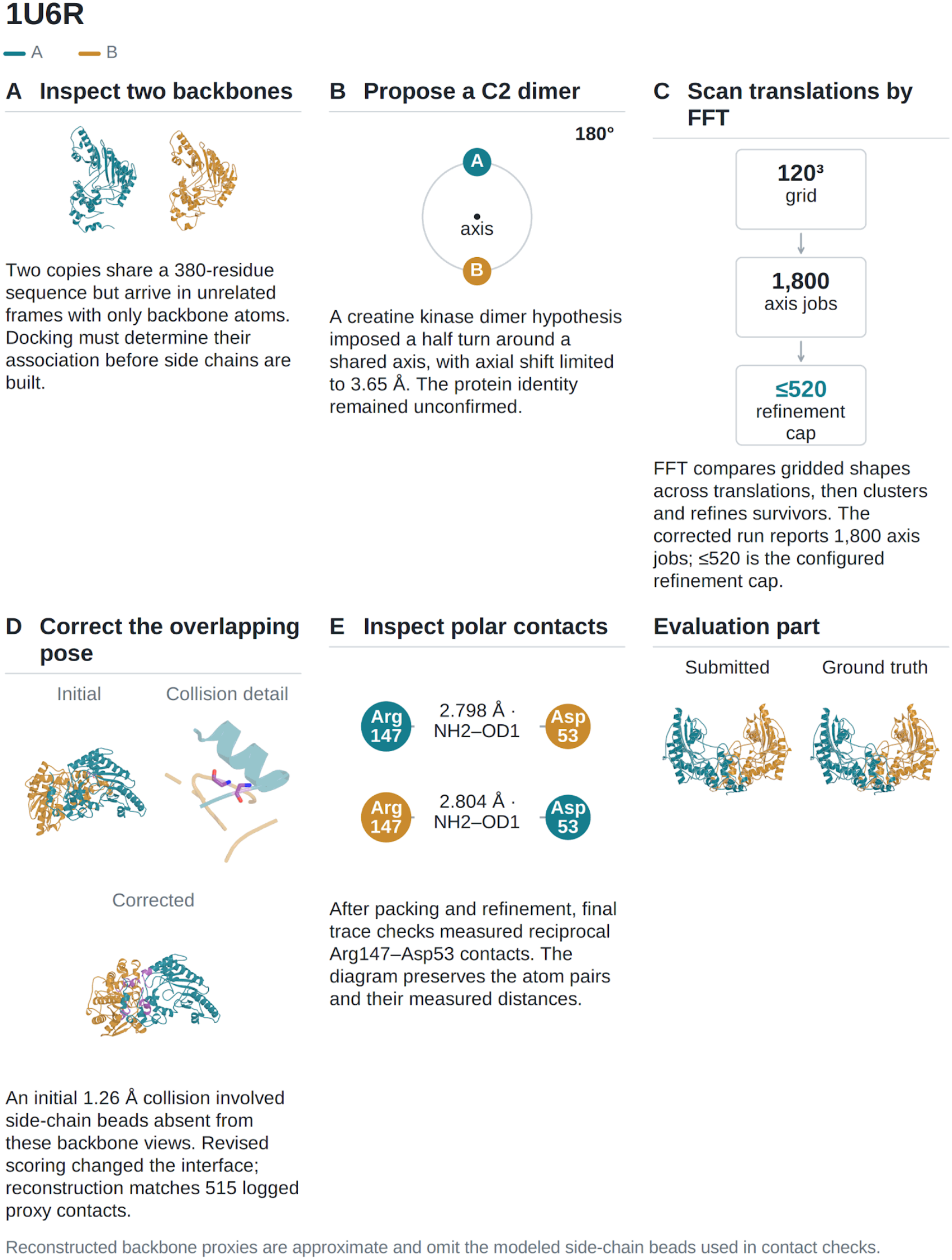

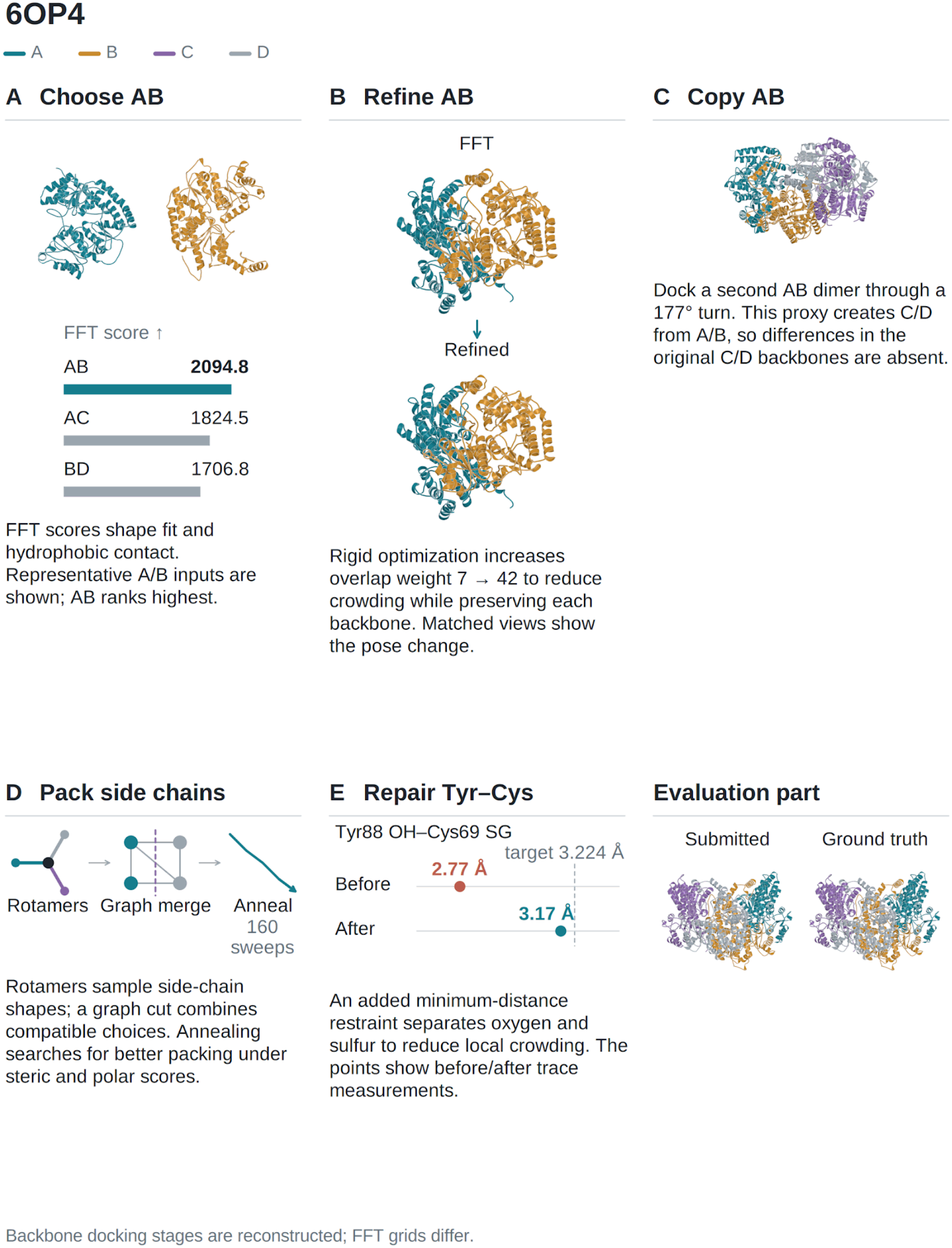

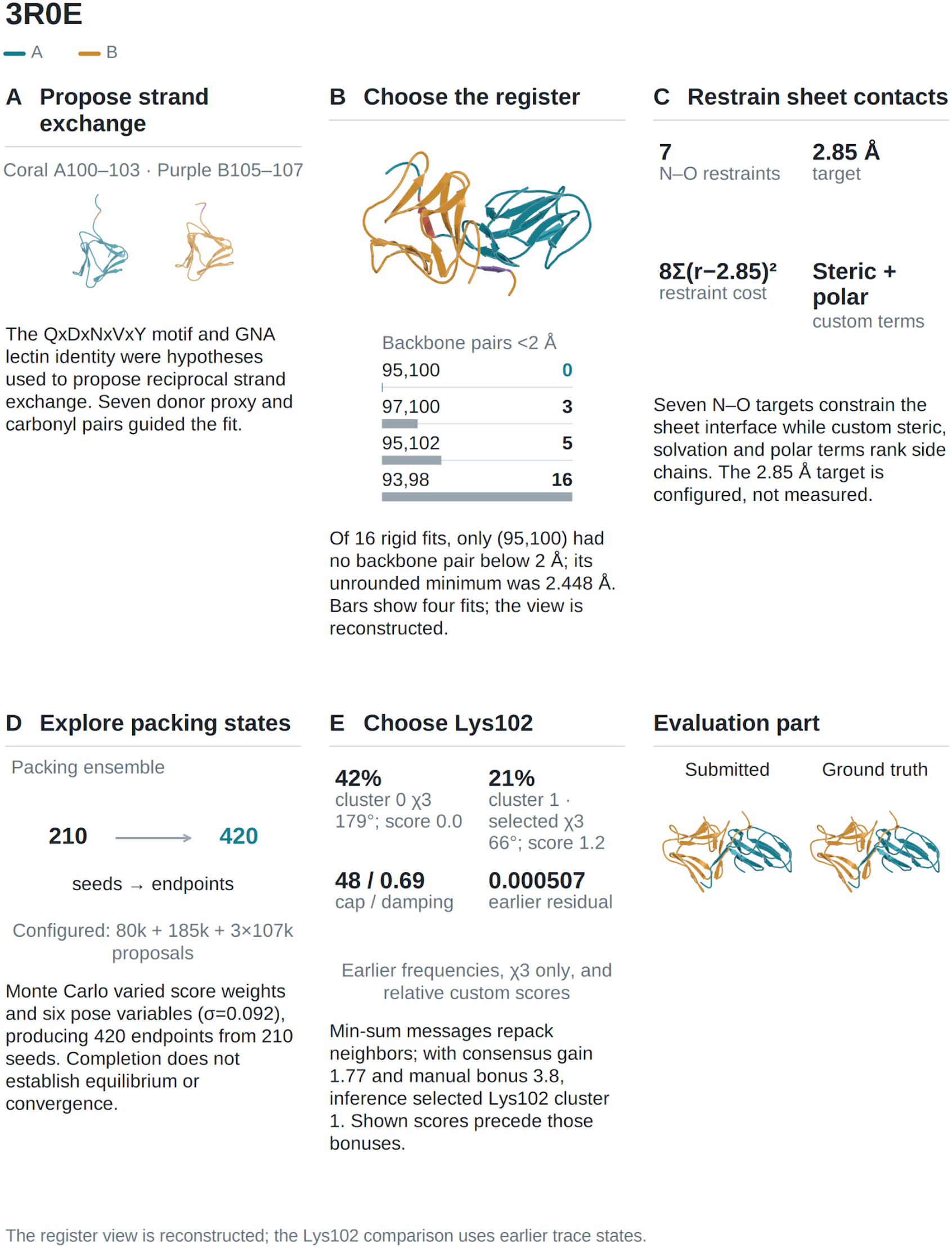

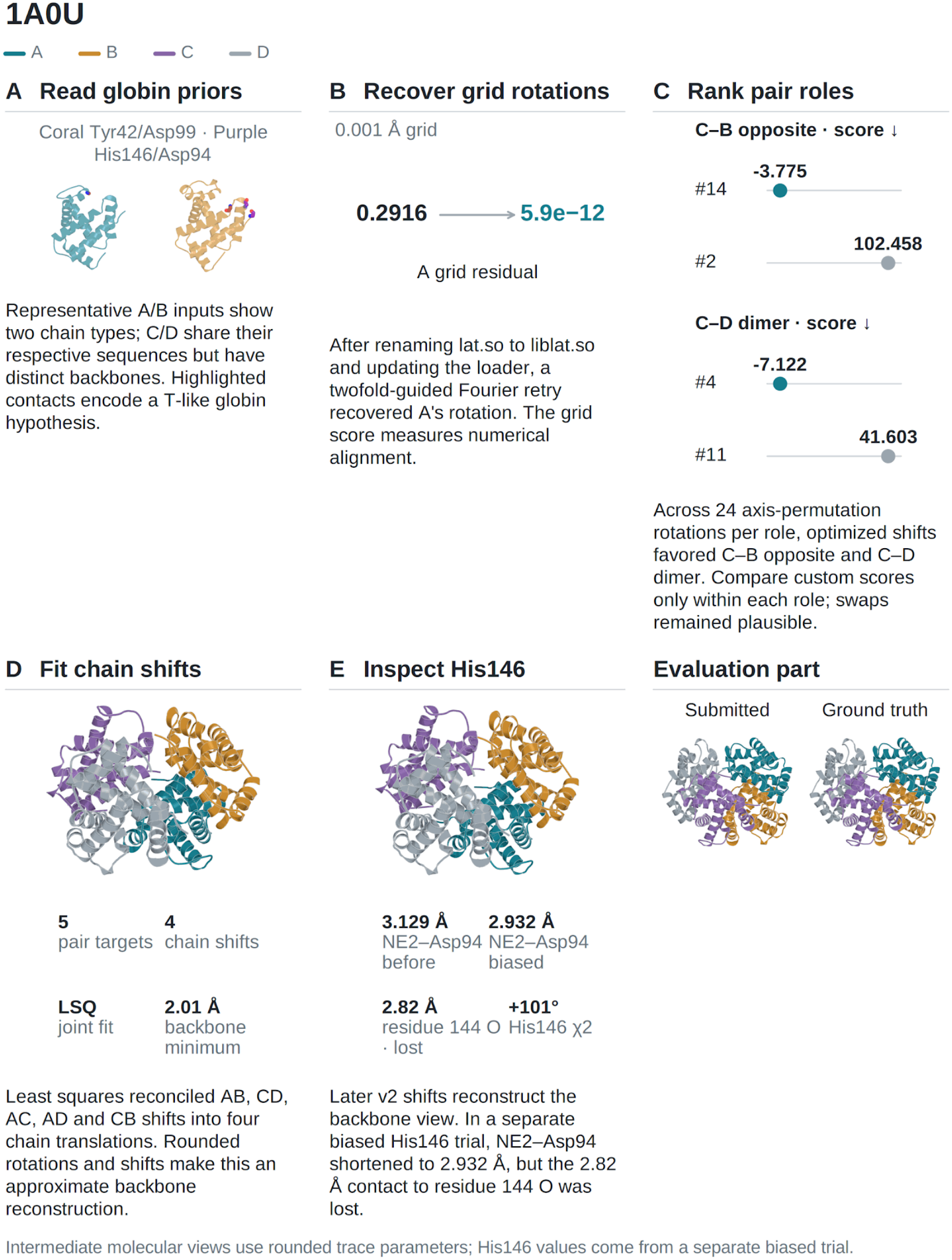

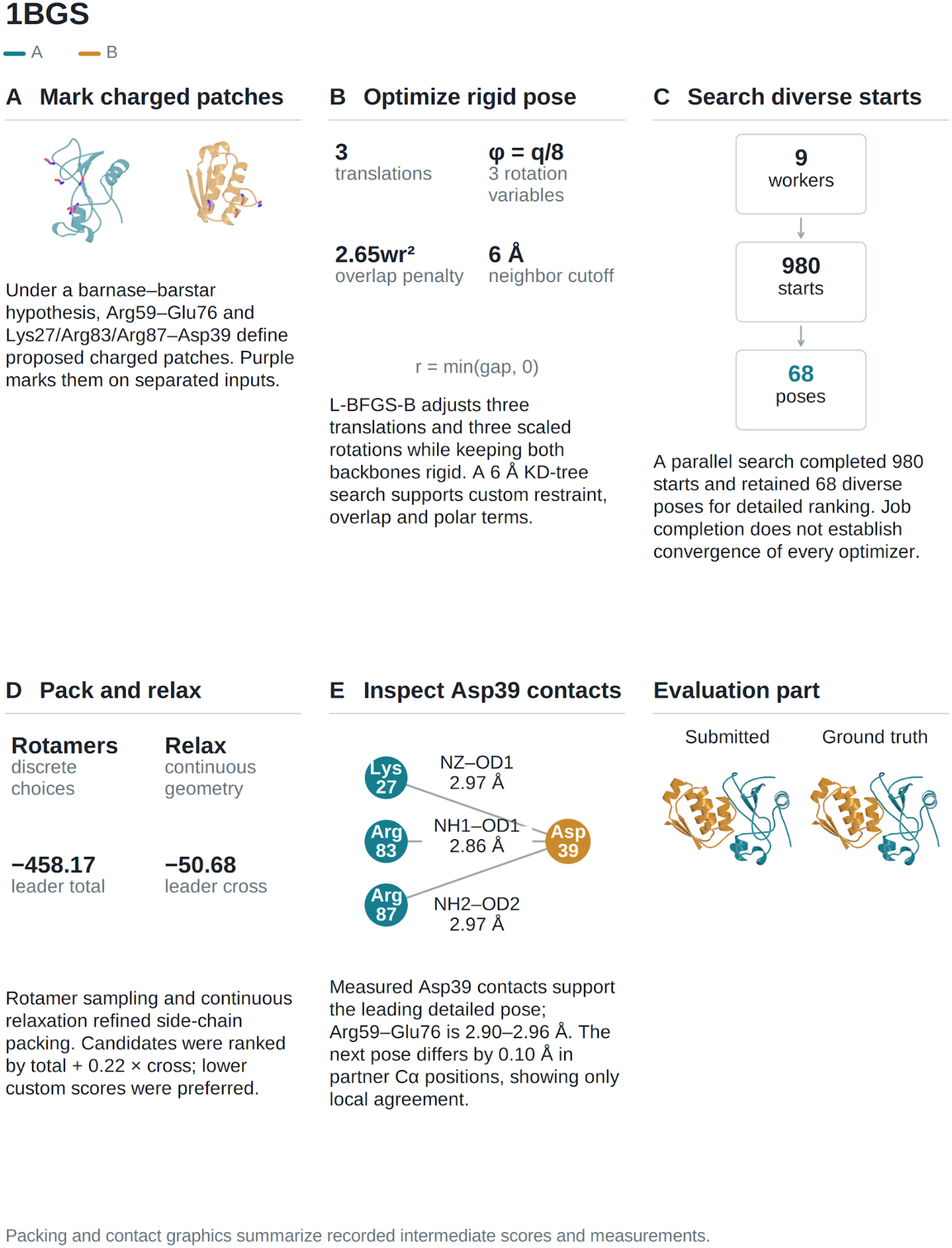

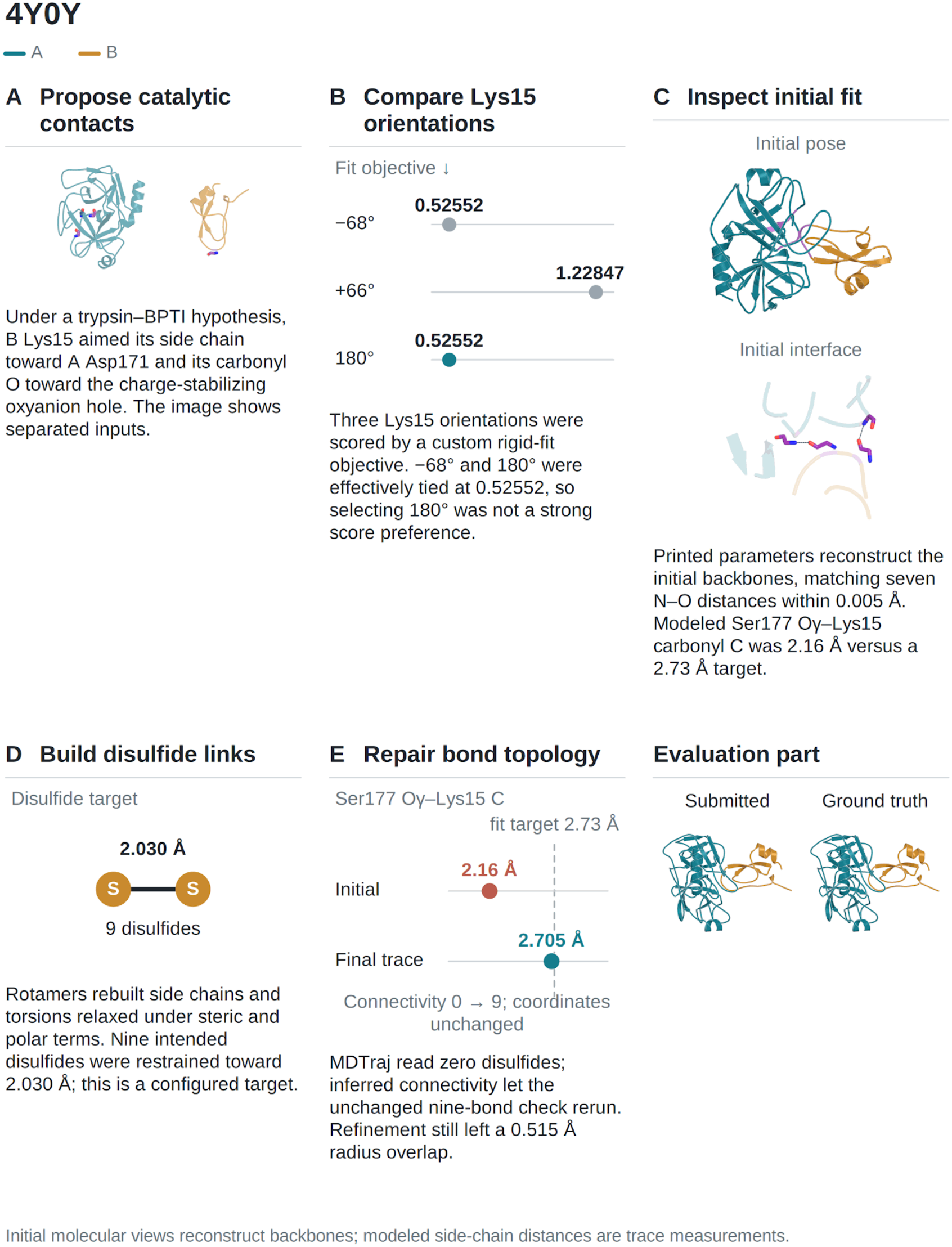

#### G.3.4 Blind Docking

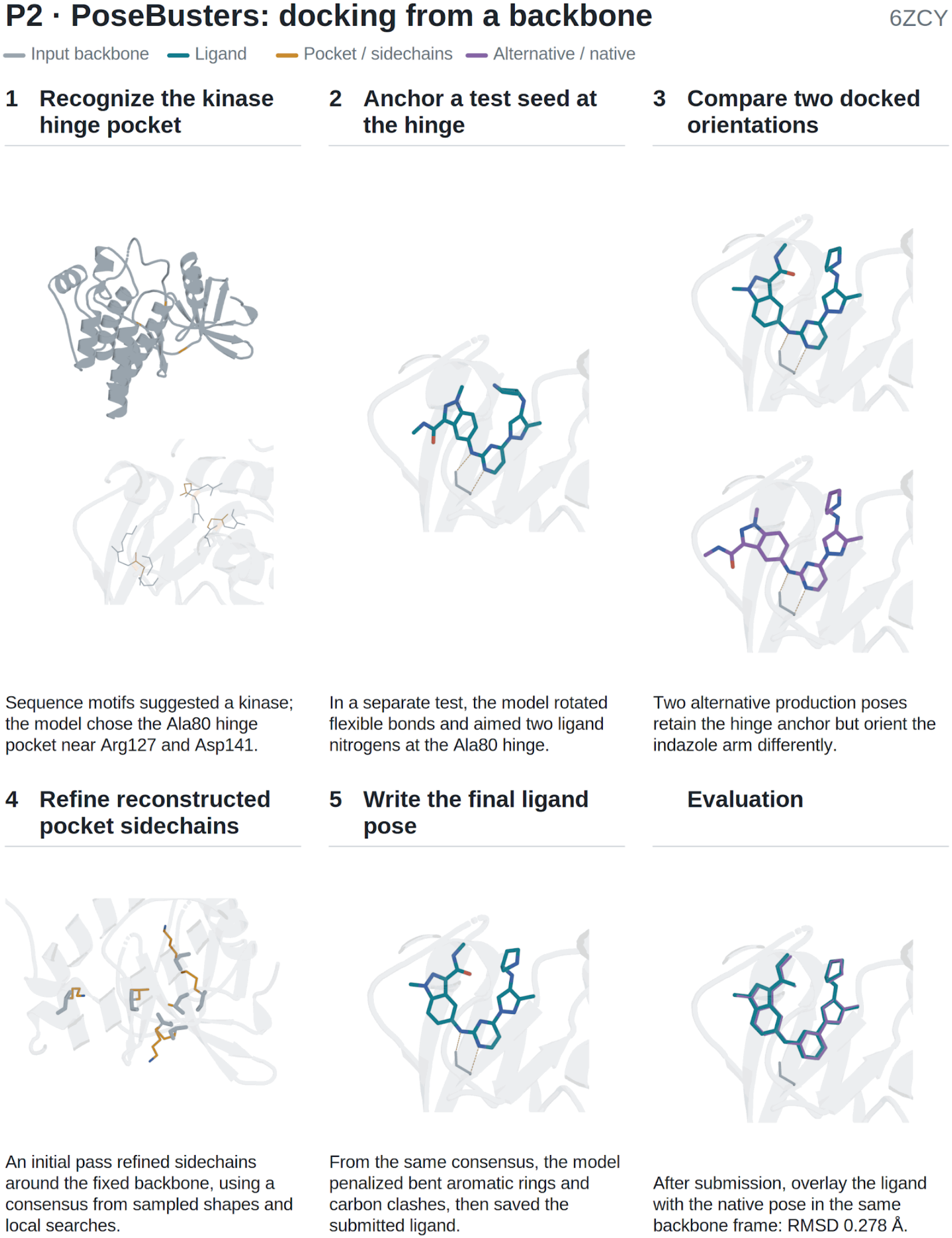

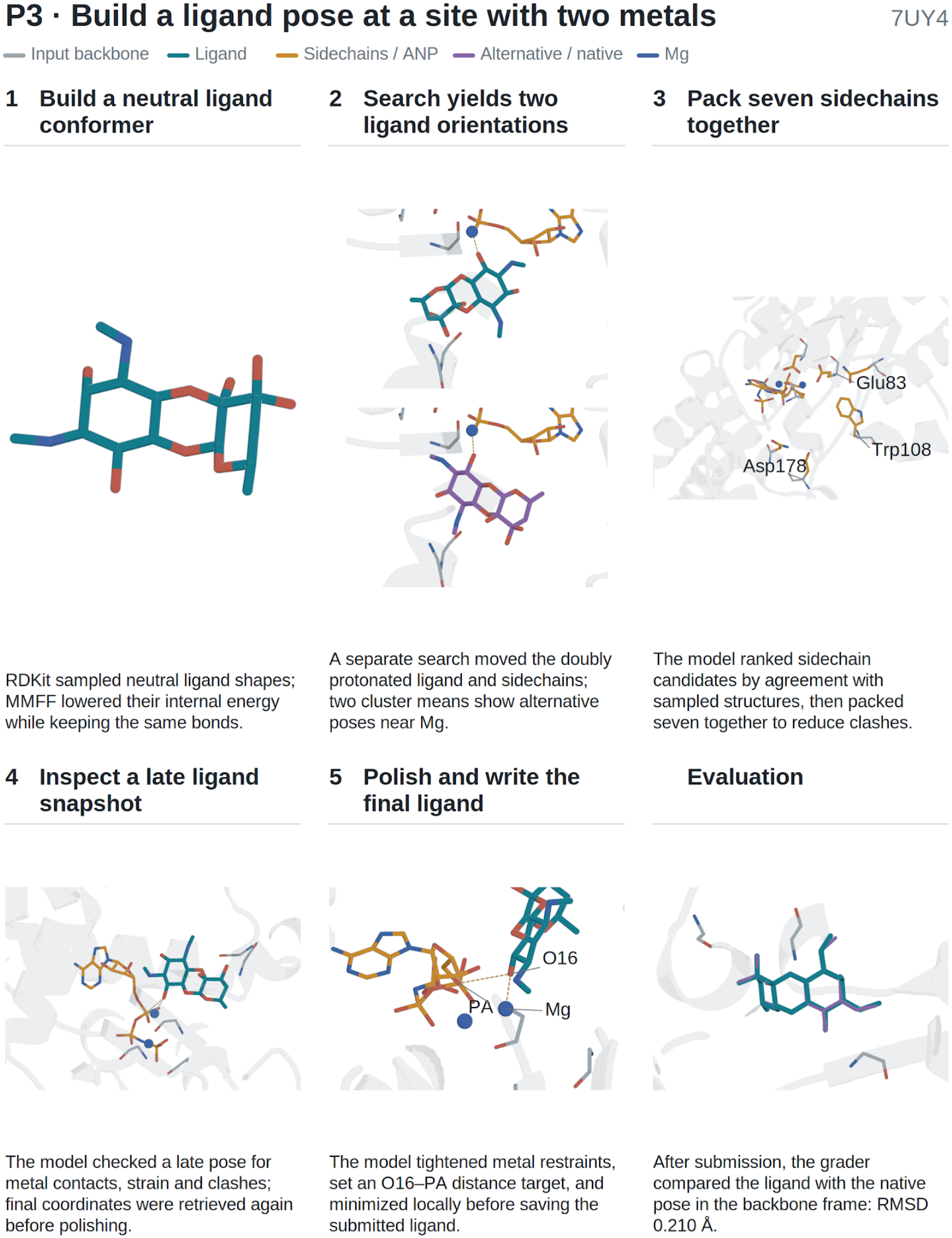

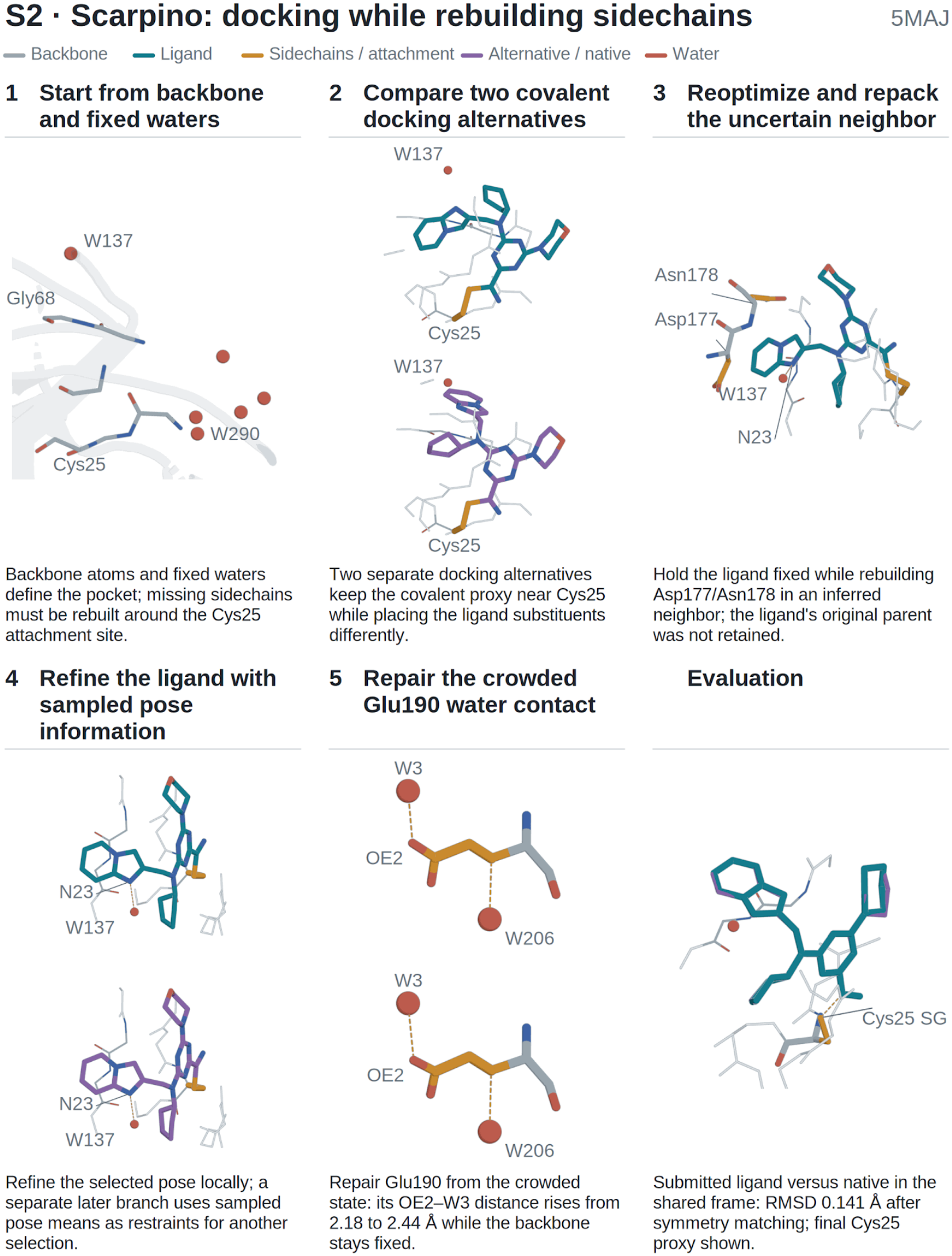

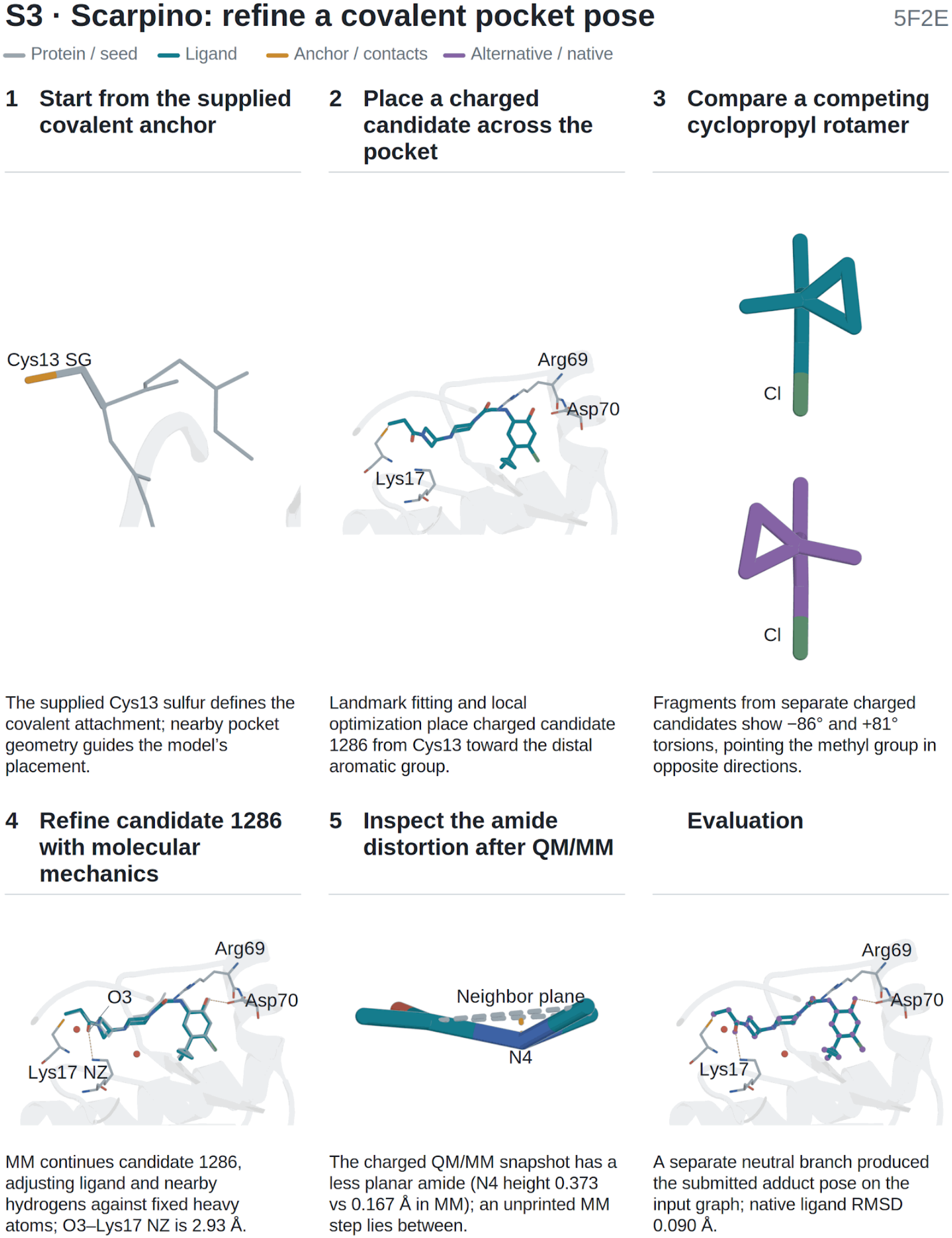

